# Telomere-to-telomere assemblies of ruminant sex chromosomes uncover dynamic evolution of Y ampliconic regions

**DOI:** 10.64898/2026.12.25.776780

**Authors:** Byung June Ko, Sergey Koren, Jessica M. Storer, Prajna Hebbar, Magda Kmiecik, Marie Kratka, T. Quinn Smith, Huiqing Zeng, Sarah E. Fumagalli, Sergei L. Kosakovsky Pond, Gabrielle A. Hartley, Arang Rhie, Temitayo A. Olagunju, Kristen L. Kuhn, Benedict Paten, Anton Nekrutenko, Adam M. Phillippy, Wansheng Liu, Zachary A. Szpiech, Stephanie D. McKay, Brenda M. Murdoch, Timothy P. L. Smith, Rachel O’Neill, Benjamin D. Rosen, Kateryna D. Makova

## Abstract

In mammals, the male-specific Y chromosome does not recombine with the X over most of its length. Its genes, many of which are important for spermatogenesis, are maintained in part by intrachromosomal recombination and gene conversion in ampliconic regions—large, nearly identical duplications arranged in tandem and palindromic arrays. These regions, also present on the X, resist assembly and remain understudied outside primates. Here, we generated telomere-to-telomere X and Y assemblies for six agriculturally important bovids—taurine cattle, indicine cattle, bison, water buffalo, sheep, and goat—and red deer (outgroup), resolving ampliconic regions and centromeres. X chromosomes spanned 146–181 Mb, whereas Y chromosomes varied 3.4-fold (21–73 Mb), largely owing to ampliconic regions. Analyzing these data, we found that, first, ampliconic organization differed among lineages on the X and especially the Y, where palindromic array sequences likely existed in the common ancestor of these ruminants and have repeatedly expanded and degenerated. Second, gene conversion homogenized Y-linked multicopy gene families equally well, on average, in tandem and palindromic arrays. Unlike in tandem arrays, homogenization in palindromic arrays did not decline with distance, suggesting exchange between distant palindrome arms. Third, Y array architectures had distinct epigenetic environments differing between testis and somatic tissues and paralleling gene expression. In taurine cattle and goat, testis maturation involved upregulation of most Y-linked and several X-linked multicopy protein-coding families and X-linked lncRNAs. Several X-linked reproduction-related genes showed signatures of positive selection across and within species. Thus, ampliconic architecture affects how Y-linked multicopy genes are maintained and regulated in mammals, with implications for understanding sex chromosome evolution and male fertility, including in livestock.

## INTRODUCTION

Therian sex chromosomes (X and Y) originated from a pair of autosomes after therians diverged from monotremes approximately 170 million years (MY) ago ^1^. Across eutherians, the X chromosome has remained relatively conserved in gene content and size, whereas the Y chromosome has varied widely in both and experienced lineage-specific gene loss and transposable element (TE) accumulation ^2,3^. Stepwise inversions on the Y progressively suppressed recombination with the X, establishing distinct evolutionary strata and driving this degeneration ^4,5^. Additionally, because it is transmitted only through the male germline, the Y has a high mutation rate ^6^, contributing to gene loss via pseudogenization. Nevertheless, the Y has retained genes important for male sex determination and spermatogenesis. These genes can evolve under purifying selection and often form multi-copy gene families located in palindromes or tandem arrays ^7–10^. Such structures enable intrachromosomal recombination and subsequent gene conversion, which can homogenize gene copies, counteracting the accumulation of deleterious mutations and preserving functional copies ^11^. Large palindromes and tandem arrays harboring testis-expressed gene families also occur on the X, where gene conversion and natural selection affect them as well ^12–14^. Resolving the complete sequences of these repetitive structures is needed to elucidate how sex chromosomes evolve and function across mammals.

Sex chromosome regions with high self-similarity—ampliconic regions comprising palindromes and tandem arrays ^7^—have been notoriously difficult to investigate. Previous studies relied on fluorescence *in situ* hybridization to map the chromosomal distributions of ampliconic gene families (e.g., ^15,16^) and PCR-based assays to estimate their copy numbers ^16,17^. In early assemblies, ampliconic regions were frequently collapsed (e.g., ^18^) or incompletely resolved ^7^. Because these approaches could not reconstruct the complete sequences and order of individual repeat units, their homogenization dynamics and evolutionary histories remained undeciphered.

Combining highly accurate long reads with ultra-long reads now enables telomere-to-telomere (T2T) gapless chromosome assemblies ^19–21^. T2T assemblies determine the complete architecture of ampliconic regions and multi-copy gene families, improve variant calling for population genetics studies, support direct base-level comparisons across species (reviewed in ^21,22^), and can resolve centromeres ^23^.

On the human sex chromosomes, T2T assemblies added >30 Mb of previously unassembled Y chromosome sequence and completed X and Y multi-copy gene arrays ^24,25^. Extending T2T sex chromosome assemblies to apes revealed lineage-specific expansions of Y-linked ampliconic regions and gene families, as well as the full extent of the structural conservation of the X chromosome ^8^. In apes, single palindromes and tandem arrays homogenize Y-linked gene copies equally well ^26^. Outside primates, however, T2T X and Y chromosome assemblies exist only for a handful of mammalian species ^27–30^. Whether evolutionary patterns established in primates hold across other mammalian orders is currently unknown. Without comparative analyses of T2T sex chromosomes in multiple closely related non-primate species, rapid intrachromosomal processes such as repeat expansion and homogenization cannot be accurately evaluated.

Ruminants, many of which are agriculturally important, offer an opportunity to investigate how large-scale gene amplification and structural rearrangements shape sex chromosome evolution. Previous studies showed that the taurine cattle Y chromosome differs substantially from the primate Y in structure, gene content, and gene density, and carries extensively amplified testis-specific *TSPY*, *HSFY*, and *ZNF280BY* gene families, with copy-number variation linked to male reproductive traits ^31–33^. A subsequent BAC-based taurine cattle Y assembly showed that these families reside in highly similar ampliconic sequences spanning the long arm ^9^. Some of these ampliconic sequences appear to be organized into palindrome-like repeats located in arrays ^32^. On the taurine cattle X, *HSFX*, the homolog of *HSFY*, is likewise amplified, pointing to an intragenomic arms race between X- and Y-linked multi-copy gene families ^9^. Thus, ampliconic architecture has been central to taurine cattle sex chromosomes.

Recent single-species T2T assemblies showed that the taurine cattle X carries a neocentromere dominated by high-identity inverted repeats rather than the satellites typical of bovine autosomal centromeres ^28^, whereas the goat X centromere retains autosomal satellite arrays ^30^. Initial T2T assemblies of ruminant Y chromosomes established substantial interspecific variation in structure and gene content, with extensive amplification of protein-coding genes in taurine cattle and a high proportion of pseudogenes in sheep ^29^, and *TSPY*- and *HSFY*-containing arrays in goat ^30^. However, across ruminants, how X- and Y-linked repeat structures originated and how their organization relates to the retention and expression of individual gene copies remain largely unexplored. Answering these questions requires reconstructing the evolutionary histories of repeat structures and multi-copy gene families across species, together with analyses of epigenetic states and gene expression.

Here, we generated and analyzed T2T assemblies of the X and Y chromosomes from seven ruminant species spanning Bovini, Caprini, and Cervidae. We (1) resolved interspecific variation in chromosome structure and gene content; (2) divided ampliconic regions into structural subcategories and, further, into individual repeat units and examined their evolutionary dynamics; and (3) assessed how repeat architecture relates to sequence evolution, epigenetic state, and expression of gene families. We find that, across ruminants studied, Y chromosomes carry palindromic arrays whose arms offer many potential partners for gene conversion. We show that tandem and palindromic arrays both maintain highly similar gene copies but differ in the spatial scale of homogenization and in the genes they amplify. Repeat architecture, and not copy number alone, is thus associated with how Y-linked genes evolve.

## RESULTS

### Ruminant sex chromosome assemblies

To study sex-chromosome architecture and evolution in agriculturally important ruminants, we generated T2T X and Y chromosome assemblies for seven species—taurine cattle, indicine cattle, bison, and water buffalo (representing Bovini), as well as sheep and goat (representing Caprini), and red deer (Cervidae) as an outgroup (**Fig. 1a**). Divergence times across these species range from ∼0.22 MY (between taurine and indicine cattle) to ∼20 MY (divergence to red deer; **Fig. 1a**) (^34,35^), allowing us to study sex chromosome evolution at multiple timescales.

**Figure 1.**
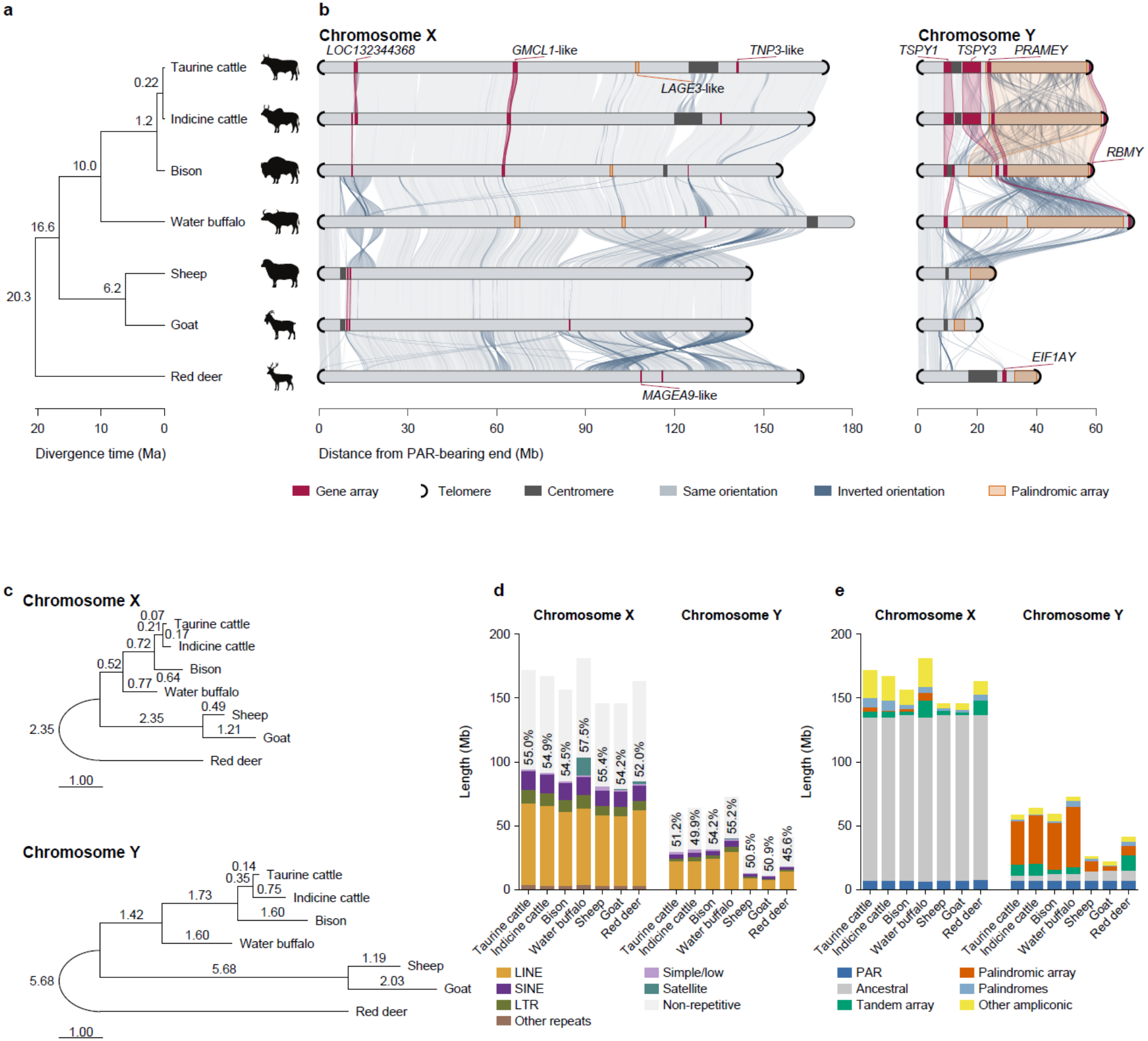
Architecture and sequence divergence of ruminant sex chromosomes. **a**, Phylogenetic relationship among the seven ruminant species studied. Numbers indicate estimated divergence times in millions of years (Ma). **b**, Chromosome organization and sequence alignments between species. Chromosomes are oriented with the pseudoautosomal region (PAR)-bearing end on the left. Ribbons connect aligned regions in the same (light grey-blue) or inverted (dark blue) orientation. Representative gene-containing arrays on both X and Y chromosomes are labeled. Gene arrays are marked in burgundy, palindromic arrays in light orange, centromeres in dark grey, and telomeres in black. **c**, Phylogenetic trees inferred from X (top) and Y (bottom) chromosome multi-species sequence alignments, with branch lengths indicated. Scale bars represent one substitution per 100 sites. **d**, Sequence lengths assigned to transposable elements and other repetitive sequences: long interspersed nuclear elements (LINEs), short interspersed nuclear elements (SINEs), long terminal repeat (LTR) elements, simple repeats, low-complexity sequence, satellites, and others. The length of non-repetitive sequence is also shown in the bar. **e**, Sequence lengths assigned to PAR, ancestral, tandem array, palindromic array (arrays of repeated palindrome arms), palindromes, and other ampliconic classes.

We assembled sex chromosomes using Verkko ^36^ from 158–270 Gbp Pacific Biosciences (PacBio) HiFi reads (56–93× sequencing depth) and 592–1,121 Gbp (191–392×) ultra-long Oxford Nanopore Technologies (ONT) reads per species (**Table S1**). We detected no major assembly errors (**Fig. S1; Table S2;** see Methods) except for two false segmental duplications ^37,38^ (one in the taurine cattle Y and another in the water buffalo X), which were resolved by reassembling these chromosomes with the latest versions of Verkko (**Note S1**). Nine of the 14 resulting ruminant sex chromosomes were resolved as single gapless T2T contigs, while four (bison X and Y, sheep Y, and goat X) formed chromosome scaffolds containing one to four gaps (5–155 kb; **Table S1**). We assembled the water buffalo X chromosome as a single contig lacking the 5’ telomere (**Table S1**). A *k*-mer-based quality evaluation with Merqury ^39^ showed high consensus accuracy across all chromosome assemblies (QV > 64; **Table S1**).

In four species previously lacking assembled T2T sex chromosomes (indicine cattle, bison, water buffalo, and red deer), our new T2T X chromosomes differed in length from corresponding pre-T2T assemblies ^40–42^ by only 0.9- to 1.3-fold (length difference of 0.04–37.5 Mb), reflecting assembly improvements and intraspecific variation (**Table S3**). In contrast, the new T2T Y chromosomes were 1.6- to 10.2-fold longer (24.1–42.2 Mb of added sequence; **Table S3**) than corresponding pre-T2T assemblies ^43–45^. This pattern is consistent with other studies in which substantial portions of the Y chromosome were missing from pre-T2T assemblies because of high repetitive and ampliconic sequence content ^8,25,29,46^.

In the remaining three species, our X and Y assemblies differed from published T2T assemblies of other breeds by only 0.8–2.6% in length (**Table S3**), consistent with interbreed variation. Indeed, length differences remained low for our Ayrshire vs. previous Wagyu assemblies for taurine cattle (1.1% for X, 1.6% for Y)^28,29^, our Friesian/Churro vs. previous East Friesian/Hu assemblies for sheep (1.0% for X, 2.6% for Y)^47,48^, and our Boer/Spanish vs. previous Inner Mongolia cashmere assemblies for goat (0.8% for X, 1.9% for Y)^30^.

### Higher variation across Y than X chromosomes

Across our assemblies, Y chromosomes displayed greater interspecific length variation than X chromosomes (**Fig. 1b**). Y chromosome length differed across species up to 3.4-fold (21.4 to 72.6 Mb), whereas X chromosomes differed only up to 1.2-fold (145.9 to 180.7 Mb; **Table S1**), with goat and water buffalo carrying the smallest and largest sex chromosomes, respectively. Pairwise whole-chromosome alignments (see Methods) showed that X chromosomes were more conserved and had fewer structural rearrangements than Y chromosomes (**Fig. 1b; Fig. S2**). For example, 76.5–96.3% of the taurine cattle X chromosome aligned to other assembled X chromosomes, compared with only 14.4–70.5% of the Y chromosome aligned to other assembled Y chromosomes (**Fig. S3**).

Phylogenetic analysis recovered the expected species topology on both X and Y chromosomes (**Fig. 1c**). Substitution rates were higher on the Y than on the X across all branches (**Fig. 1c, Table S4**), consistent with male mutation bias observed across mammals (reviewed in ^49,50^). Caprines showed significantly higher substitution rates than bovines on both sex chromosomes, exceeding bovines by 22.7–62.2% on the X and by 20.3–53.9% on the Y (see **Table S5** for *P* values). This difference may be explained by the generation time effect ^51,52^, as caprines have shorter generation times than bovines ^53^.

Comparing nucleotide substitution spectra between the two sex chromosomes, we found that C>G and T>A substitutions were significantly more abundant on the Y than on the X (Bonferroni-corrected *P* = 0.0111 and *P* < 0.0001, respectively, two-sample *t*-tests; **Fig. S4 and Table S6**). Conversely, C>T substitutions were significantly more abundant on the X than on the Y (Bonferroni-corrected *P* < 0.001, two-sample *t*-test). These patterns appear to reflect sex-specific *de novo* mutational processes ^54^.

### Repeats

We annotated repetitive elements with RepeatMasker ^55^, using existing repeat libraries from taurine cattle (for cattle, bison and water buffalo), sheep, and Père David’s deer (for red deer), and curating TEs for goat (see Methods). The additional models added 3.67 Mb and 1.28 Mb of repeat annotations to the goat X and Y, respectively. Overall, repetitive element content was similar between the X and Y, with X being slightly more repetitive than Y across all species (Bonferroni-adjusted *P* = 0.007, *t*-test; **Fig. 1d; Table S7**). Average repetitive element content was 55.0% on the X (ranging from 52.5% in red deer to 59.0% in water buffalo) and 51.3% on the Y (from 46.0% in red deer to 55.3% in water buffalo). Notably, while LTR and SINE content reflected chromosome-wide trends (**Table S7**), DNA transposon content was 2.7-fold higher on the X than on the Y (average 1.99% vs. 0.73%). LINE content was broadly similar between the X and Y but showed substantial lineage-specific variation (**Table S7**), with particularly elevated content on the Y in bison and water buffalo, which are ∼40% LINEs. Average satellite content was higher on the X (1.66%) than on the Y (0.14%), largely driven by water buffalo, which had the highest satellite content on both chromosomes and an ∼10-fold enrichment on the X vs. Y (8.67% and 0.84%, respectively), consistent with a prior cytogenetic study ^56^. Average simple-repeat content was higher on the Y (ranging from 1.81% in sheep to 4.64% in indicine cattle) than on the X (from 0.92% in water buffalo to 1% in goat).

Ruminant Y chromosomes showed overall enrichment in non-canonical (non-B) DNA motifs relative to X chromosomes. These motifs—A-phased repeats (APR), direct repeats (DR), G-quadruplexes (G4), inverted repeats (IR), mirror repeats (TRI), short tandem repeats (STR), and Z-DNA (Z)—can form non-B DNA structures that affect genome architecture, stability, and function (reviewed in ^57,58^). We found that non-B DNA motifs generally had higher coverage on the Y (5.4–8.2% across species) than on the X (5.4–5.6%; *P* = 0.016, two-sided paired Wilcoxon test). Most motif types (TRI, Z, DR, STR, and G4) were more prevalent on the Y, while IR motifs were more frequent on the X, and APR motifs had similar coverage on both chromosomes (**Fig. S5**; **Table S8**). Examining the chromosomal distribution, we found a large non-B DNA-rich block on the cattle and bison Y chromosomes (**Fig. S5c**). This block contains a CA/TG STR able to form Z-DNA and is interspersed with TEs and gene arrays. Combined, these results show that both chromosome identity (X vs. Y) and species variation shape repetitive element and non-B DNA motif content across ruminant sex chromosomes.

### Sequence classes

Using alignment- and read-depth-based methods (see Methods), we identified pseudoautosomal regions (PARs) that still recombine between the X and Y. We found a single PAR on each sex chromosome across all species (**Table S9)**, with a conserved length (6.7–7.3 Mb). Outside PARs, we annotated ancestral (single-copy) and ampliconic (two or more copies) regions ^7,8^ using a sequence-class module within the new *k*-mer-based sex chromosome analysis software AMPLICOVER ^59^. X chromosomes in all species (**Figs. 1e, 2**; **Table S10**) were mostly composed of ancestral regions (128.0–130.6 Mb; 70.9–89.3% of the chromosomal length across species) but also included substantial ampliconic regions (8.7–45.8 Mb; 5.9–25.4%). In contrast, Y ancestral regions were short (4.2–7.8 Mb; 6.6–36.4%) and mainly located adjacent to the PAR. Y chromosomes had extensive ampliconic regions (6.7–60.3 Mb; 31.2–83.2%; **Figs. 1e, 2**; **Table S10**), which were shortest in goat and longest in water buffalo. Longer ampliconic regions were generally present in species with longer Y chromosomes, such as bovines, where they comprised ≥79% of each Y chromosome (≥46.9 Mb). Thus, variation in Y chromosome length largely reflected differences in ampliconic region size, whereas the relatively conserved length of the X chromosome reflected conservation of its ancestral region.

**Figure 2.**
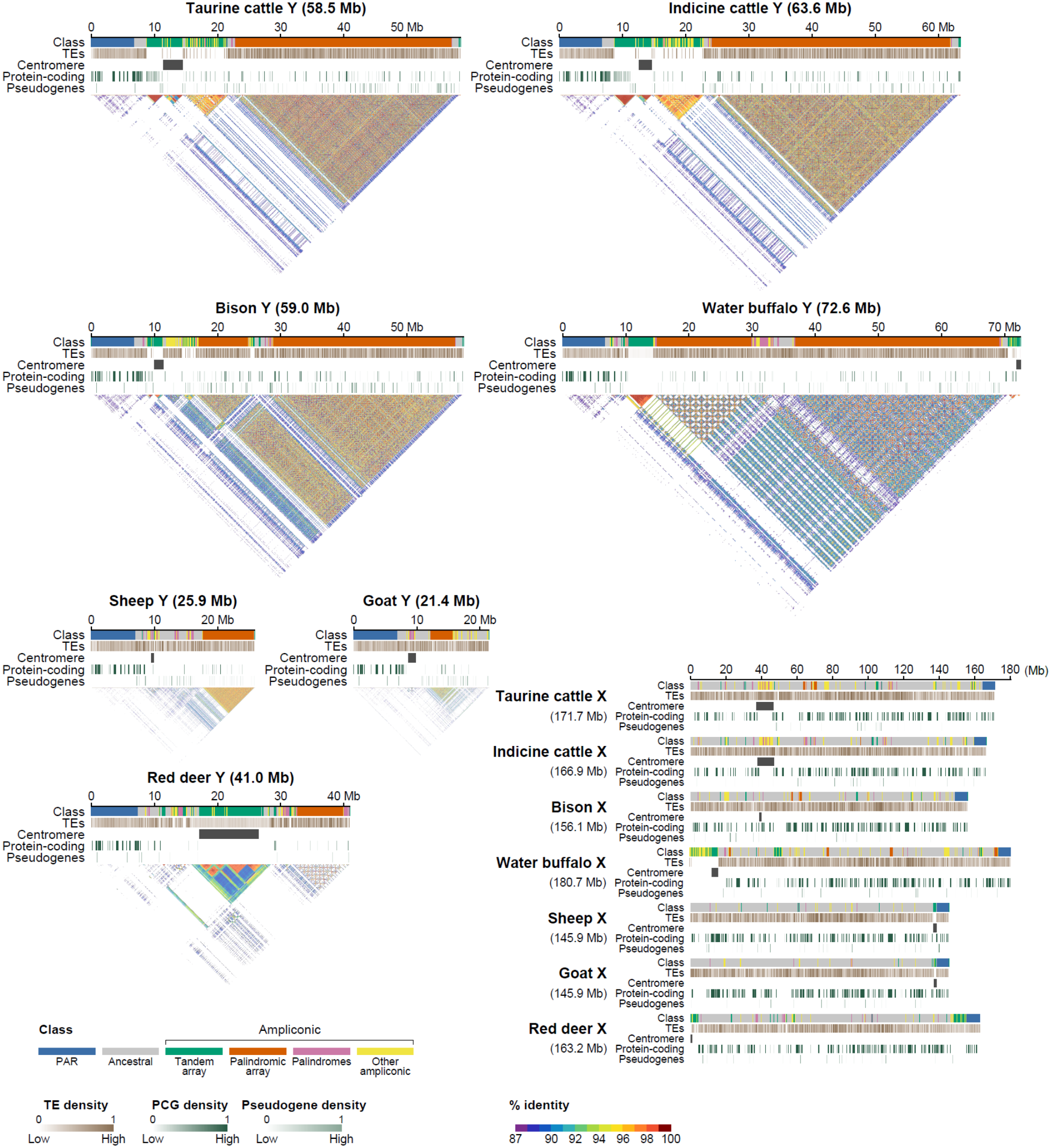
Structural organization of ruminant X and Y chromosomes. Dot plots show intrachromosomal sequence similarity across the Y chromosomes of taurine cattle, indicine cattle, bison, water buffalo, sheep, goat, and red deer. Colors indicate percent identity. Tracks above each dot plot show sequence class (PAR, ancestral, tandem array, palindromic array, palindromes, and other ampliconic), transposable element (TE) density, centromere position, protein-coding gene (PCG) density, and pseudogene density. Density tracks were calculated as the proportion of each 10-kbp window spanned by the corresponding features. Feature tracks for the X chromosomes are shown on the right. Coordinates are in Megabases (Mb).

Using the array modules of AMPLICOVER ^59^, we further divided ampliconic regions into tandem arrays, palindromic arrays (i.e., tandemly repeated palindromes), palindromes outside of arrays, and other ampliconic (i.e., dispersed multi-copy) regions (see Methods; **Fig. 2**), and characterized repetitive elements across these classes, the PAR, and the X and Y ancestral regions (**Fig. S6; Table S7D**). Y ancestral regions were more repeat-rich than X ancestral regions in all species but red deer (this was marginally significant, Wilcoxon signed-rank *P* = 0.078; **Table S7D**), consistent with repeat accumulation due to lack of interchromosomal recombination on the Y ^5^. Both Y and X ancestral regions had higher repeat content than PARs (higher in 7/7 species on each chromosome, Wilcoxon signed-rank *P* = 0.016 for each; **Table S7D**).

Among non-PAR regions, Y tandem arrays had the lowest repetitive element content across all sequence classes studied (sheep 4.52 % to red deer 28.6%). Non-B DNA motif content was enriched at Y tandem repeats in most species (except water buffalo and red deer), driven by DR, STR, and G4 motifs across species, as well as by Z-DNA in cattle and bison and TRI motifs in goat (15-fold; **Fig. S5, Table S8**). Overall, repeat composition and non-B DNA content were relatively conserved across ancestral and palindromic regions but were more variable across tandem arrays and other ampliconic regions, particularly on the Y.

The X ampliconic region included 9–42 tandem gene-containing arrays per species, spanning 0.45–3.88 Mb (**Data S1**). The longest included *GMCL1* (germ cell-less protein-like 1; 1.41 Mb, 86 units in taurine cattle), *TNP3*-like (spermatid nuclear transition protein 3-like; 0.40 Mb, 92 units in taurine cattle), and *MAGEA9*-like (melanoma-associated antigen 9-like; 0.40 Mb, 44 units in red deer) gene families. LncRNA-containing arrays accounted for 14–44% of all arrays and 8–80% of total array length in six species except red deer (**Data S1**). None were annotated in red deer, but BLAST hits suggest incomplete annotation (**Note S2**). The most abundant lncRNA gene, *LOC132344368*, formed two to four arrays per species across five species (15.1–196.7 kb, 2–52 repeat units per array) and was absent from the water buffalo tandem array.

Palindromic arrays were found on all bovine X chromosomes (1–4 per species, total length 0.46–5.94 Mb, shortest in indicine cattle and longest in water buffalo; **Table S11**) but were absent from the other species. Each array consisted of 4–9 arms of 52–265 kb. Two arrays were located in syntenic intervals and expanded in bovines: (1) a *LAGE3*-like-containing array between *SYTL4* and *PWWP3B* genes (1.48–2.40 Mb long), and (2) a *GMCL1*-containing array between *EDA2R* and *CHST7* (1.28–1.99 Mb), which formed a palindromic array in water buffalo but a tandem array in the other bovines. Other palindromic arrays were lineage-specific, including an *H2B*-containing array in taurine cattle and a *CLDN34*-containing array in water buffalo; homologs of both genes have been implicated in mammalian reproduction ^60,61^. The single indicine cattle palindromic array contained only pseudogenes. Thus, X-linked ampliconic regions exhibited extensive lineage-specific variation in tandem and palindromic array organization, with particularly pronounced expansions in bovines.

### Y ampliconic region evolution

Ruminant Y chromosomes amplify genes in two repeat architectures (**Figs. 2,3**). In tandem arrays, units typically containing copies of the same gene family are repeated head-to-tail. In palindromic arrays, inverted arms carrying a cassette with several genes are repeated many times. We asked whether these architectures also differ in how their units evolve.

**Figure 3.**
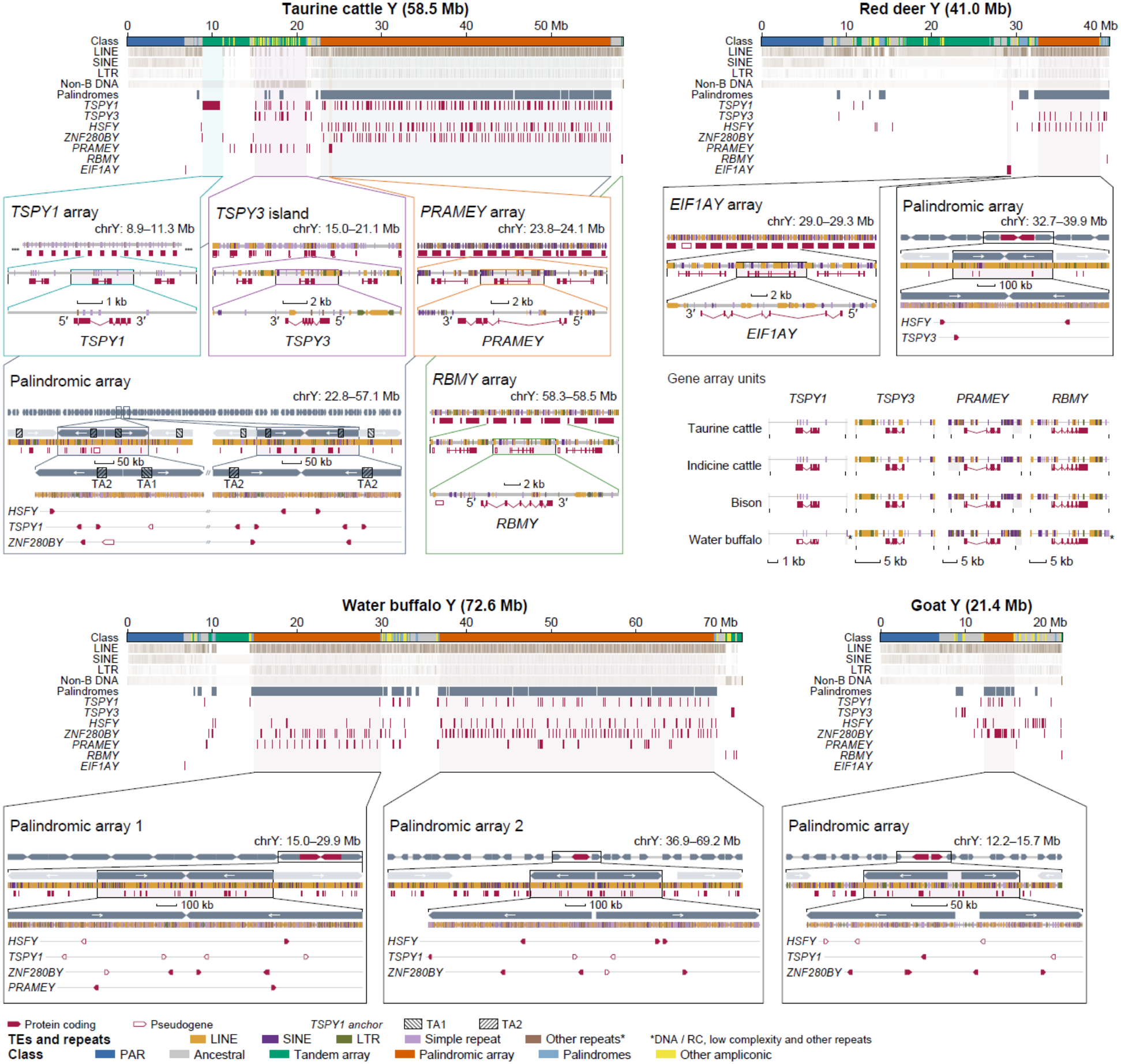
Tandem repeats and palindromic repeats on ruminant Y chromosomes. Chromosome tracks show sequence classes, LINE, SINE and LTR densities, non-B DNA density, palindromes, and the positions of seven gene families in taurine cattle, red deer, water buffalo and goat. Densities represent the proportion of each 10-kbp window covered by the corresponding features. Enlarged views show units for selected tandem and palindromic arrays, their repeat composition and gene organization. Arrows indicate palindrome-arm orientation. Filled and open rectangles indicate protein-coding genes and pseudogenes, respectively. Detailed gene models show exons connected by introns. The comparison of gene-array units shows representative *TSPY1*, *TSPY3*, *PRAMEY,* and *RBMY* regions in taurine cattle, indicine cattle, bison, and water buffalo. Asterisks mark water buffalo regions for *TSPY1* outside tandem arrays. Black-outlined boxes with backward- and forward-sloping hatching indicate *TSPY1* anchor lineages TA1 and TA2 (**Fig. S15**), respectively.

All seven species carried palindromic arrays, but their size differed (**Figs. 2**, **3; Table S11**). Each bovine species carried one large palindromic array on Yq (28.8–37.8 Mb, 29–127 palindrome arms, 137–813 kb arm length), and bison and water buffalo carried a second, smaller palindromic array (7.9 Mb and 14.9 Mb; **Fig. S9a,b**). Palindromic arrays were smaller in sheep (8.1 Mb), goat (3.5 Mb), and red deer (7.2 Mb). All bovine arrays carried *HSFY*, *ZNF280BY,* and *TSPY1*, with *PRAMEY* also present in palindromic arrays of all four bovine species. Palindromic arrays in caprines contained *HSFY* and *ZNF280BY*, with *TSPY1* also present in goat, whereas the red deer array contained *HSFY* and *TSPY3*.

Reconstruction of ancestral arms recovered sequences homologous to *HSFY* and *TSPY1* in the common ancestor of the six bovids (one 67.5-kb fragment) and in their common ancestor with red deer (four fragments, 42.8 kb in total; **Fig. S13**). Thus, the sequence that gave rise to palindrome arms predates the bovid–cervid divergence, although our data do not establish whether it was already organized in an array. Palindrome arms also aligned to short, scattered segments of bovine Y-ancestral regions, but rarely to the gametolog-rich region adjacent to the PAR (**Fig. S11**). The large palindromic array expanded later, but before taurine cattle, indicine cattle, and bison diverged. In all three species, Y-ancestral sequences flanking the array aligned to adjacent segments of the same palindrome arm, indicating a shared expansion breakpoint (**Fig. S11a–c**). We did not detect this breakpoint in water buffalo (**Fig. S11d**), suggesting an independent expansion of related sequence (**Fig. S12b**).

Most taurine cattle, indicine cattle, and bison arms fell into two major clades, each containing arms from all three species (**Fig. S12d**). In 290 of 331 arms, clade membership coincided with *TSPY1* anchor lineages TA1 and TA2 (**Figs. S12d and S15**). Therefore, two arm types arose before cattle and bison diverged and have been maintained in each species since. The two arm types did not diverge uniformly along their length. We compared two conserved arm segments, one surrounding *HSFY* and the other overlapping *TSPY1* (**Fig. S9c**). The two *TSPY1* anchor lineages (TA1 and TA2) differed by ∼5%, but the major *HSFY* sublineages differed by only ∼1% (**Fig. S14**); sequences clustered predominantly by species within each sublineage (**Fig. S15**). Whole-arm duplication alone cannot readily explain this divergence difference between *TSPY1* and *HSFY*, because it would leave both segments with the same evolutionary history. Instead, gene conversion appears to have homogenized the *HSFY* segment more than the *TSPY1* segment. Homogenization also extended over long distances: sequence divergence was almost independent of the physical distance between arms, for both the *HSFY* segment (Spearman’s ρ = 0.04–0.09) and the *TSPY1* segment (ρ = 0.01–0.04; **Fig. S7b**).

Tandem arrays were present in all species but were particularly long in bovines. Depending on species, these included 1-2 *TSPY1* arrays (total length: 0.7–3.2 Mb, absent in water buffalo), 1–8 *TSPY3* arrays (0.24–0.73 Mb), 1–4 *PRAMEY* arrays (0.05–0.48 Mb), and one *RBMY* array (0.12–0.24 Mb, absent in water buffalo). Each tandem array contained 7–500 repeated units. Tandem arrays were short in goat and sheep (2.1–17.8 kb and 2.7–94.0 kb, respectively), whereas red deer carried a tandem 0.36-Mb *EIF1AY* array composed of 14 units (**Fig. 3**).

We next asked whether tandem array units were homogenized in the same way as palindromic arms, focusing on *TSPY1* arrays, the largest in bovines. In contrast to palindromic arms, divergence among *TSPY1* tandem units increased with physical distance in taurine cattle (319 units), indicine cattle (423 units), and bison (71 units; ρ = 0.32–0.57, *P* < 0.001; **Fig. S7a**), as observed within ape tandem arrays ^26^. The most similar units were concentrated near the center of the array in taurine cattle and bison, and near its centromere-proximal end in indicine cattle, pointing towards compartmentalized homogenization (**Fig. S8**). These patterns are consistent with local expansion and/or more efficient gene conversion between neighboring units ^62–64^.

To summarize, tandem and palindromic arrays expanded massively on ruminant Y chromosomes, particularly in bovines, and their units evolved differently. In tandem arrays we tested, similarity is strongest among neighboring units, whereas in palindromic arrays it extends across distant arms but varies among segments of the same arm. Repeat architecture is thus associated with how repeat units evolve.

### Gene densities and single-copy genes

The number of protein-coding genes ranged from 816 to 1,211 on the X and from 103 to 680 on the Y across species (**Fig. 4a; Table S12**). Gene and pseudogene densities differed among sequence classes (**Fig. 4b; Fig. S16; Tables S13, S14**). The PAR carried 37–40 genes (5.16-5.87 genes/Mb; **Fig. 4b; Table S13**), in agreement with a recent report for the taurine cattle X ^28^, and had low pseudogene density (0.29 to 1.43 genes/Mb; **Table S14**). In ancestral regions, the Y had lower gene density (2.37–4.74 vs. 5.56–5.91 genes/Mb) but higher pseudogene density (3.28–11.74 vs. 2.13–2.48 genes/Mb) than the X in all seven species, consistent with gene loss and pseudogenization in the absence of X-Y recombination ^5^. Tandem arrays in cattle and bison had the highest gene density of any sequence class (46.3–54.7 genes/Mb on the X and 24.2–31.4 genes/Mb on the Y), exceeding that of palindromic arrays in the same species (0–8.8 and 8.5–9.4 genes/Mb, respectively; Bonferroni-corrected *P* < 0.05, two-sided exact binomial tests). Y palindromic arrays were richer in pseudogenes in sheep and goat (17.85 and 18.68 genes/Mb) than in the other species (0.14–8.79 genes/Mb), in agreement with a recent sheep–cattle comparison ^29^.

**Figure 4.**
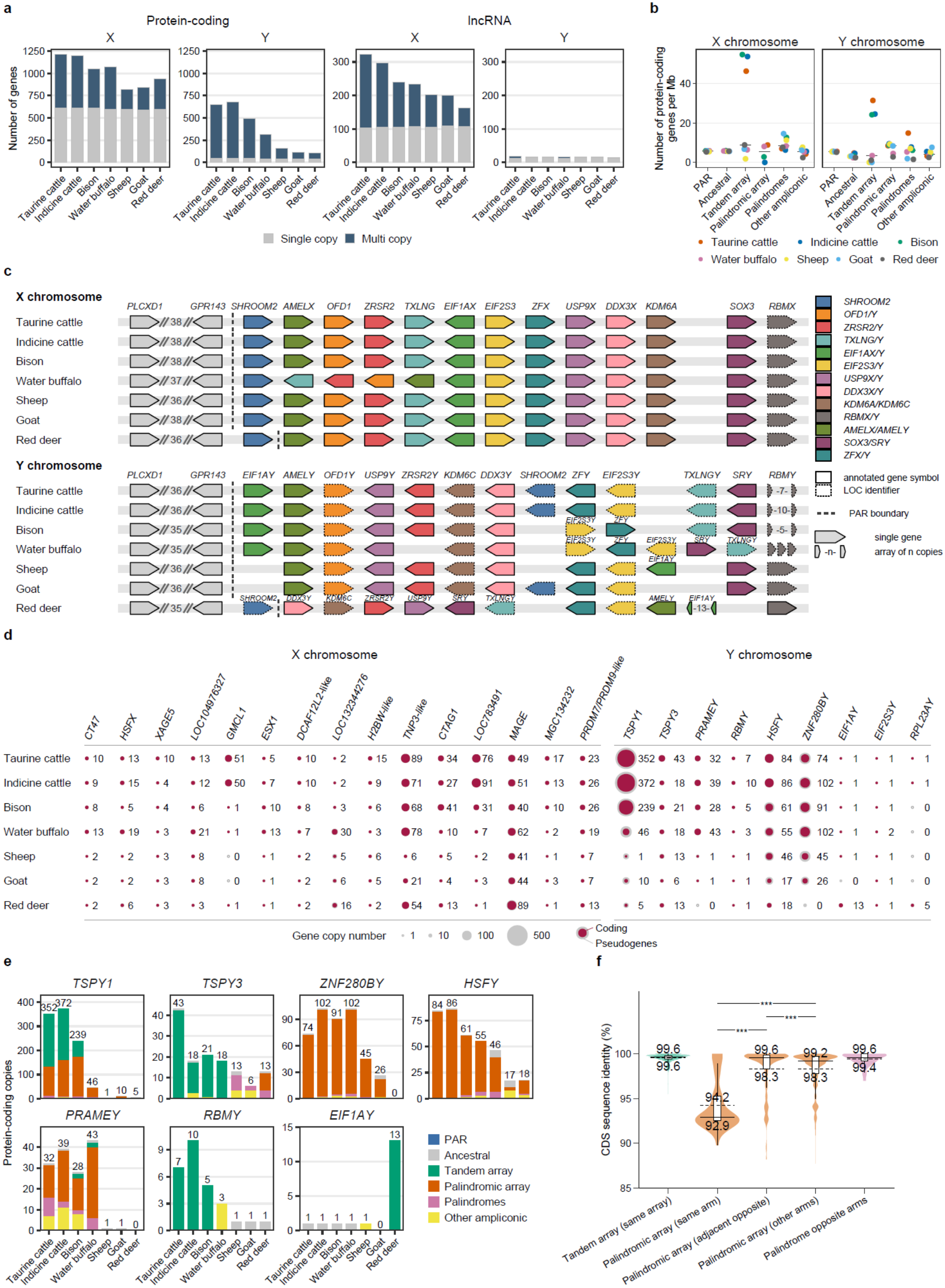
Gene content and organization of ruminant sex chromosomes. **a**, Numbers of single-copy and multi-copy protein-coding genes and lncRNAs on the X and Y chromosomes. **b**, Protein-coding gene density by sequence class. Each point is one species. Each bar represents the median density across species. **c**, Conservation and rearrangement of X-Y gametolog order across ruminant sex chromosomes. **d**, Copy-number composition of X- and Y-linked protein-coding gene families. **e,** Distribution of Y-linked ampliconic gene families across sequence classes. Numbers above bars indicate protein-coding gene copy numbers. **f,** Pairwise coding sequence identity within Y-linked gene families and species, pooled across seven species by repeat architecture. Each comparison comprises two gene copies from the same family within a species. Medians and means are indicated by solid and dashed lines, respectively. “Adjacent opposite” denotes neighboring palindrome arms in opposite orientations. “Other arms” denotes all remaining pairs of distinct palindrome arms within the same palindromic array. Asterisks indicate adjusted *P* < 0.05 (*) or *P* < 0.001 (***), two-sided dyadic-robust Wald tests. For *TSPY1*, comparisons were restricted to copies within the same clade. “Palindrome opposite arms” denotes pairs of gene copies on opposite arms of the same palindrome outside palindromic arrays.

On the X, more than half of protein-coding genes were single-copy (50.4–73.4%), whereas on the Y most belonged to 7–9 multi-copy families (63.1–93.5%), which were particularly expanded in bovines. The pattern was the opposite for lncRNAs, which were mostly single-copy on the Y (68.4–87.5%) but frequently multi-copy on the X (33.7–68.0%). Of the PAR genes, 33 were single-copy in all species and had the same order on all sex chromosomes analyzed (**Table S15**). PAR boundary gene content was broadly conserved across species except red deer (**Note S3**). Across species, 9–12 single-copy Y-ancestral genes formed one-to-one gametolog pairs with their X-linked counterparts, reflecting their shared autosomal ancestry (**Table S16**). Notably, *DDX3X*/*Y*, *USP9X*/*Y,* and *KDM6A*/*KDM6C* gametologs were present in all seven species analyzed (**Fig. 4c**). Among the one-to-one X-Y gametologs, gene order was highly conserved on the X (with an inversion of the *AMELX-OFD1*-*ZRSR2*-*TXLNG* block in water buffalo as the only exception), but the Y showed extensive lineage-specific reorganization (**Fig. 4c; Fig. S17)**.

Synonymous divergence (*d_S_*) between gametologs was consistent with evolutionary strata shared with primates ^4^. It was highest for *SOX3/SRY* (3.96–6.02; **Note S4**), followed by *RBMX/Y* (1.12–1.19) and *EIF1AX/Y* (0.97–1.31), and lower (0.12–0.70) for *KDM6A/C*, *DDX3X/Y*, *USP9X/Y*, *ZFX/Y*, *EIF2S3/EIF2SY*, *ZRSR2/ZRSR2Y*, *TXLNG/TXLNGY*, *OFD1/OFD1Y*, *SHROOM2*, and *AMELX/Y*, the last two usually being the least diverged (0.12–0.27; **Fig. S17**). These genes were scrambled on the Y but largely ordered on the X by decreasing *d_S_* toward the PAR, except *EIF1AX*. As in primates ^4^, *SOX3/SRY* and *RBMX/Y* formed one stratum (primate stratum 1), and *KDM6A/C* (*UTX/UTY*), *DDX3X/Y* (*DBX/Y*), and *USP9X/Y* (*DFFRX/Y*) formed another (primate stratum 3), whereas stratum 2 gametologous pairs appear to be lost in ruminants. *AMELX/Y*, which belongs to primate stratum 4 ^4^ and lies at an ancient PAR boundary ^65^, and *SHROOM2*, assigned to stratum 3 in humans ^66^, may have differentiated only recently in ruminants; *SHROOM2* had low divergence in cattle and goat and was pseudoautosomal in red deer. The ruminant Y also retained *EIF2S3Y*, *ZRSR2Y*, *TXLNGY*, and *OFD1Y*, which were lost in primates. Together, these patterns demonstrate conservation and lineage-specific evolution of the Y-ancestral region.

### Multi-copy genes

Across the seven species, 23 protein-coding and lncRNA gene families carried ≥10 copies on at least one X chromosome (**Fig. 4d**). These included spermatogenesis-associated (*GMCL1*, *CT47*, and *ESX1*) ^67–69^, cancer/testis antigen (*MAGE*, *XAGE5*, and *CTAG1*) ^70^, and other gene families expressed in testis (*HSFX*, *TNP3*-like, and *H2BW*-like) ^9,71,72^. Copy numbers varied widely among species, e.g., *GMCL1* was highly amplified only in taurine and indicine cattle (51 and 50 copies, respectively; **Fig. S18a**) and the lncRNA family *LOC132344289* expanded only in cattle and bison (23–25 copies per species), compared with one copy in each of the other species. About half of the copies in these 23 families (49%) were located in tandem arrays, compared with only 4.6% in palindromic arrays (**Table S11; Data S4**). Phylogenetic analysis revealed *MAGE* paralogous lineages shared across species, consistent with ancient diversification ^73^, and more recent, lineage-specific expansion and/or homogenization, for *TNP3*-like and *LOC132344368* (**Fig. S18**). Thus, tandem arrays were the main engine of X-linked gene family expansion.

On the Y, nine gene families were multi-copy in at least one species (**Fig. 4d; Data S3**), and we validated copy numbers for two families with droplet digital PCR (**Table S17**). *HSFY* was multi-copy in all species (17–86 copies). *TSPY1*, *ZNF280BY*, and *PRAMEY* were most expanded in bovines (46-372, 74-102, and 28-43 copies, respectively), whereas *EIF1AY* and *RPL23AY* were multi-copy only in red deer (13 and 5 copies). Families differed in genomic organization: *HSFY* and *ZNF280BY* were located predominantly in palindromic arrays, *TSPY1* in tandem and palindromic arrays in cattle and bison, *PRAMEY* mainly in palindromic arrays and other ampliconic regions, and *TSPY3* in tandem arrays in bovines but outside them in caprines and red deer (**Fig. 4e; Data S4**).

Phylogenies of these families reflected array architecture. *TSPY1* coding sequences formed six clades (A–F) in two major lineages that diverged after the red deer split (**Fig. S20**). In the first lineage, full-length *TSPY1* copies expanded in cattle and bison in tandem arrays (clade A) and palindromic arrays (clade B), with clade B comprising the B1 and B2 sublineages (**Fig. S21**) corresponding to TA2 and TA1 anchor clades described above, respectively (**Figs. S9c, S14, S15**). In the second lineage, full-length copies expanded outside the palindromic arrays in cattle and bison (clade E) but within them in water buffalo (clade F), and truncated copies formed clades C (cattle and bison) and D (water buffalo). Because clade C copies share palindrome arms with clade B copies, a truncated *TSPY1* likely inserted into an ancestral arm and was subsequently amplified. *HSFY* copies clustered primarily by species (**Fig. S22e**), consistent with the relationships among the surrounding palindrome arms (**Fig. S15**), and consistent with species-specific homogenization. *TSPY3*, *PRAMEY*, *RBMY*, and red deer *EIF1AY* also showed species-specific homogenization, which was weaker for *PRAMEY*, whereas *ZNF280BY* did not cluster clearly by species (**Fig. S22**). Taurine and indicine cattle generally lacked species-specific clusters, likely because they diverged only 0.22 MY ago ^34^.

To evaluate which architecture most efficiently homogenizes multi-copy gene families, we then compared pairwise coding sequence identity across families (**Fig. 4f)**. Copies within tandem arrays, on opposite (adjacent) arms of single palindromes, and on opposite (adjacent) arms on the same palindromes within palindrome arrays had high median sequence identities—all of 99.6%. Copies located within homologous non-adjacent arms on the same palindromic array also had a high sequence identity of 99.2% (albeit it being significantly lower than that for adjacent arms within the same palindromic array; adjusted *P* < 0.001, two-sided dyadic-robust Wald tests), suggesting homogenization over long physical distance. Copies located on the same palindrome arm had lower identity within palindrome arrays than copies on adjacent opposite or homologous non-adjacent arms (92.9%; both adjusted *P* < 0.001, two-sided dyadic-robust Wald tests). Thus, homogenization among multi-copy gene families on the Y chromosome occurs across multiple architectures, with highly efficient homogenization in both tandem and palindromic arrays.

We identified only three potential gene families with co-amplification of genes on the X and Y chromosomes ^9^. Only *HSFX* and *HSFY* were multi-copy in all seven species (2-19 and 17–86 copies, respectively), with the highest copy numbers in bovines. *PRAME* was multi-copy on both chromosomes only in indicine cattle and water buffalo, and *TSPX* remained single-copy in all species despite the expansion of *TSPY* on the Y (14–395 copies of *TSPY1* and *TSPY3* combined; **Table S18**). X-linked *TSPY*-transposed sequences, located near the PAR in all bovids, were consistent with a single ancestral Y-to-X transfer (**Fig. S19**). Thus, of the three amplified X-Y homolog pairs, only *HSFX* and *HSFY* were co-amplified across the studied ruminants.

### Selection

Because many sex chromosome genes are important for reproduction (reviewed in ^74^), we tested for interspecific selection on their coding sequences by computing the non-synonymous-to-synonymous rate ratios (*d_N_*/*d_S_*; see Methods). Of the 33 single-copy PAR genes (**Table S15**), 21 evolved under purifying selection (*d_N_*/*d_S_* significantly below one; **Table S19**), consistent with their functions in both sexes ^75^. Most gametologs (except the Y-linked *TXLNGY*, *OFD1Y*, and *RBMY*) also evolved under purifying selection, which was usually weaker on the Y than on the X: *d_N_*/*d_S_* was significantly higher in Y- than X-linked copies for 11 of the 13 gametolog pairs (difference of 0.146–0.755, all adjusted *P* < 0.05, likelihood-ratio tests; **Fig. S23; Table S20**). Purifying selection was also prevalent at single-copy genes outside the PAR and gametolog pairs. *PRSSLY*, the only Y-linked gene in this category, was present in all seven species and evolved under purifying selection (**Table S19; Note S5**); it has been implicated in offspring sex-ratio regulation in mice ^76^. On the X, 426 of 517 genes (82.4%) evolved under purifying selection, whereas four—*GCNA*, *SCML1*, *BEND2,* and *KIAA1210*—evolved under positive selection (*d_N_*/*d_S_* significantly above one; **Table S19**). These four genes have been linked to sperm biology, protection against DNA damage, meiotic regulation, and spermatid development ^77–79^, and adaptive evolution of *SCML1* has been reported in primates ^80^. Therefore, purifying selection likely preserves important functions of many single-copy genes, while some X-linked genes may have undergone reproduction-related adaptive evolution.

Because gene copies within ampliconic families are often almost identical (**Figs. S18, S20, and S22**), we clustered them into clades based on pairwise sequence identity and tested selection on one representative copy from each sublineage, analyzing divergent paralogous clades separately (see Methods; **Data S5**). On the X, we tested 24 clades from 15 protein-coding multi-copy families (excluding eight lncRNA families): 11 showed purifying selection, and 13 did not differ significantly from neutrality (**Table S21**). Despite its overall signature of purifying selection, the *PRDM7*/*PRDM9*-like clade (**Fig. S18e**) showed evidence of positive selection in its zinc-finger domain (**Note S5**); *PRDM9,* which specifies meiotic recombination hotspots ^81^, evolves under positive selection in rodents and primates ^82,83^. On the Y, *PRAMEY*, *HSFY*-*S*, *TSPY3*, and *TSPY1* showed signatures of purifying selection, whereas evolution of *HSFY*-*L*, *RBMY*, and *ZNF280BY* did not significantly differ from neutral expectations (**Table S21**). Thus, multi-copy families on both chromosomes evolved mostly under purifying selection or neutrally, with limited evidence of adaptive diversification in a single X-linked family (**Note S5**).

We scanned the X chromosome for intraspecific positive selection using site-frequency- and haplotype-based statistics (we excluded the Y because it is small and mostly non-recombining). We mapped short reads from 121 X chromosomes of the seven species (**Table S22**) to our T2T assemblies, which improve read mapping and variant calling ^8,19^, and computed Tajima’s D ^8,84,85^, unphased iHS (selscan) ^86–89^, and saltiLASSI’s Λ ^90^ in 100-kb windows (see Methods). Of the 333 candidate genes in the 1% outlier windows of each statistic (**Table S23**), 15 were shared by at least two species (and none by all seven), and 14 were supported by at least two statistics, including six genes supported by all three statistics (**Fig. S24**). These recurrent candidates included *AR*, whose knockout halts spermatogenesis ^91,92^, *TRO*, whose protein product is important for germ-cell proliferation and sperm motility ^93,94^, and *GPC3*, which regulates organismal growth ^95,96^. Additionally, *CYLC1*, a selection candidate according to Tajima’s D in indicine cattle, encodes a protein in the sperm head cytoskeleton and directly contributes to male fertility ^97,98^.

We also applied the McDonald-Kreitman test ^99^ to single-copy X-linked genes. It detected lineage-specific adaptive protein evolution in *AKAP4* in indicine cattle and *CFAP47* in red deer (adjusted *P* = 0.031 and 0.030, respectively), both involved in sperm flagellar structure and motility ^100,101^. Thus, several reproduction-related genes on the ruminant X were targets of intraspecific and lineage-specific selection.

### Expression in testis

Using publicly available data for taurine cattle and goat ^102,103^, we examined X and Y gene expression in testis, where many sex-linked genes are active (**Data S6**). In mature testis of taurine cattle, 60% of single-copy genes and 75% of multi-copy gene families on the X were expressed, compared with 41% and 73%, respectively, on the Y. Corresponding values in goat were 59% and 80% for the X and 41% and 44% for the Y. By contrast, only 20–27% of PAR genes were expressed in mature testis.

Among single-copy genes, on the X, *EIF1AX* showed the highest expression in taurine cattle (715 TPM), and *FATE1* in goat (507 TPM), with the latter also highly expressed in taurine cattle (464 TPM). Overexpression of *EIF1AX* promotes proliferation in a mouse Leydig cell line ^104^, and *FATE1* is linked to early testicular differentiation in humans ^105^. On the Y, *DDX3Y* showed the highest expression in both species (44 and 48 TPM, respectively). *DDX3Y* is involved in male germ-cell development and spermatogenesis ^106^. *EIF2S3Y* ranked third among expressed Y-linked genes in both taurine cattle and goat, and has been shown to promote spermatogonial stem-cell proliferation in goat ^107^. Thus, several highly expressed single-copy genes on the X and Y chromosomes encode proteins with functions in spermatogenesis.

Multi-copy protein-coding and lncRNA gene families on both sex chromosomes were also highly expressed in mature testis. Summed across copies, median expression levels were higher for multi-copy gene families than for single-copy genes on taurine cattle X (11.15 vs. 1.94 TPM, *P* < 0.001, Wilcoxon test; **Fig. S25**) and Y (36.35 vs. 0.16, *P* < 0.05, Wilcoxon test), as well as goat X (12.38 vs. 2.03, *P* < 0.001, Wilcoxon test), whereas the difference on goat Y was not significant (*P* = 0.905, Wilcoxon test). Gene family copy number was positively correlated with expression in mature testis, more strongly on the Y (Spearman’s ρ = 0.79 and 0.72, *P* = 0.004 and 0.027 in taurine cattle and goat, respectively) than on the X (ρ = 0.21 and 0.26, *P* = 0.028 and 0.019; **Fig. 5a**), even though copy number and expression data came from different individuals. On the X, the most highly expressed families were the *TNP3*-like family (3,125 in taurine cattle and 2,170 TPM in goat), associated with chromatin remodeling during spermiogenesis ^108^, and the high-copy lncRNA family *LOC132344368* (3,575 and 3,241 TPM; **Fig. 5a**; **Data S3, S7**). On the Y, *HSFY* had the highest expression among multi-copy families in both species (578 TPM in taurine cattle and 95 TPM in goat), followed by *ZNF280BY* in taurine cattle (551 TPM), and *TSPY3* in goat (49 TPM). *TSPY3* was also highly expressed in taurine cattle (163 TPM). *TSPY1* was the exception: despite having the highest copy number in taurine cattle (**Fig. 4d; Table S16**), it was expressed at only 4.3 TPM, in agreement with another study ^29^, and its expression was not detected in goat, where it is also multi-copy. Thus, for most multi-copy gene families on the sex chromosomes, copy number expansions corresponded to elevated transcript abundance in mature testis, particularly on the Y.

**Figure 5.**
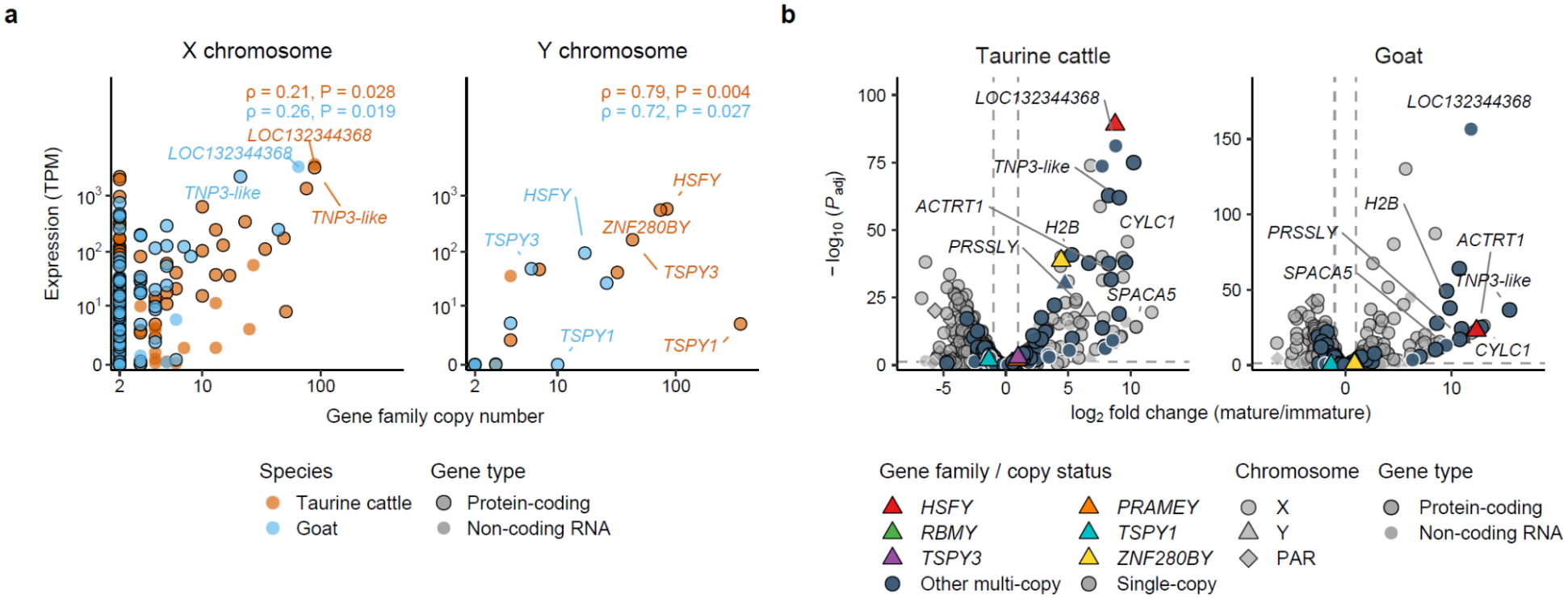
Gene expression on ruminant sex chromosomes. **a,** Correlation between copy number and testis expression of gene families in taurine cattle and goat. Spearman’s correlation coefficients and *P* values are shown. We summed expression across copies within each gene family, in order to reduce the effects of ambiguous read assignment for copies with high sequence identity. **b**, Differential expression between mature and immature testis. Colors indicate gene families and copy status: circles, triangles, and diamonds indicate X, Y, and PAR, respectively. Vertical dashed lines mark log₂ fold changes in expression levels of −1 and +1. The horizontal dashed line marks adjusted *P* = 0.05.

Testis maturation was accompanied by increased expression of most Y multi-copy families (5 of 6 in taurine cattle and 3 of 4 in goat; **Fig. 5b; Data S7**). *HSFY* showed the largest increases (434-fold in taurine cattle and 5,233-fold in goat). *ZNF280BY*, *PRAMEY* (single-copy in goat), and *TSPY3* increased more modestly (22-, 1.9-, and 2.0-fold in taurine cattle, and 1.8-, 6.2-, and 1.9-fold in goat, respectively), all significant (adjusted *P* < 0.05, Wald test) except for *ZNF280BY* in goat (adjusted *P* = 0.111), whereas *TSPY1* decreased 2.6-fold in taurine cattle (adjusted *P* < 0.05, Wald test). These results extend to goat, and to individual gene families, an earlier report that most transcribed Y sequences are upregulated during bovine testis development ^32^. On the X (**Data S7**), expression of the *TNP3*-like and of two *H2B* subfamilies increased 39- to 45,537-fold (all adjusted *P* < 0.001, Wald test; **Data S7**). Expression of X-linked lncRNAs also increased with testis maturation, most notably for the multi-copy *LOC132344368* family (450-fold in taurine cattle and 3,700-fold in goat; both adjusted *P* < 0.001, Wald test; **Data S7**). In contrast, among single-copy protein-coding genes, significant expression decreases outnumbered increases on both chromosomes in taurine cattle (282 vs. 86 on the X and 14 vs. 2 on the Y) and goat (332 vs. 60 and 16 vs. 3). Exceptions included the sperm-associated X-linked gene *CYLC1* ^97^, which increased 8,600-fold in goat, and the Y-linked *PRSSLY*, which increased 95-fold in taurine cattle and 2,070-fold in goat. No PAR genes were significantly upregulated with maturation (**Data S7**). Thus, testis maturation was characterized by upregulation of multi-copy families, particularly on the Y, and predominantly decreased expression of single-copy genes.

### DNA and histone methylation

We next asked whether sex-linked gene expression in taurine cattle testis was associated with promoter epigenetic marks, using publicly available testis 5mC DNA methylation data from three individuals ^109^ and histone methylation data from testis germ cells of one bull (pachytene spermatocytes and round spermatids ^110^). For PAR and X-linked single- and multi-copy genes, expression was negatively correlated with promoter DNA methylation (Spearman’s ρ = -0.41, -0.42, and -0.26, respectively; **Fig. S26a**) and positively correlated with promoter H3K4me3 levels (ρ = 0.44, 0.53, and 0.36; **Fig. S26b**), as expected for active genes ^111,112^. Y-linked genes outside the PAR showed no significant correlations (**Fig. S26**), possibly because of their small number. In testis, promoters of expressed genes were less methylated than their gene bodies on both the X and the Y, as is typical of active genes ^111^, whereas in blood (from the Ayrshire individual sequenced here) this difference was significant only on the X (**Fig. S27a, Note S6**). These patterns are consistent with the expression of many X- and Y-linked genes in testis.

We then compared DNA methylation among sequence classes (**Figs. S28a and S29a**). In taurine cattle testis, tandem arrays were less methylated than ancestral sequence on both the X (0.56–0.65 vs. 0.77–0.79) and the Y (0.39–0.60 vs. 0.54–0.62; all adjusted *P* < 0.001, Wilcoxon tests; **Fig. S28a; Table S24**). Y palindromic arrays were also hypomethylated in testis (0.40-0.47; **Fig. S28a**). In blood, by contrast, tandem arrays were highly methylated (X: 0.88; Y: 0.90; **Table S25**). Thus, tandem arrays were hypomethylated in testis but highly methylated in blood, although the two datasets came from different individuals.

To place these patterns in a broader evolutionary context, we characterized 5mC DNA methylation from ONT reads derived from blood, lung, and other tissues across seven ruminant species with our T2T sex chromosomes. In somatic tissues from all seven species (**Table S1**), the Y was less methylated than the X outside the PAR (all adjusted *P* < 0.001, Wilcoxon test; **Fig. S28b; Table S25**), as in apes and other mammals ^8,113^. DNA methylation levels in the PAR were close to those in the non-PAR X (0.010 lower to 0.056 higher depending on species; **Table S25**). Palindromic arrays were generally less methylated than ancestral sequences, except in indicine cattle X and sheep Y, whereas methylation of tandem arrays varied among species and was particularly high among non-PAR sequences in cattle and bison (**Fig. S28c**). Nevertheless, gene promoters in both array types were generally hypermethylated (**Fig. S29b**), consistent with the lack of expression of these genes in somatic tissues ^9,114^.

Histone marks, available only for taurine cattle, also differed between array types, and these differences depended on the tissue. In testis (pachytene spermatocytes and round spermatids ^110^), Y palindromic and tandem arrays showed contrasting promoter chromatin. The active promoter mark H3K4me3 was highest in Y palindromic arrays (2.31 vs. 1.49 in tandem arrays, adjusted *P* < 0.001, and 1.64 in ancestral sequence, adjusted *P* = 0.013, Wilcoxon tests; **Fig. S30; Table S26**). In the same cells, the facultative heterochromatin mark H3K27me3 was highest in Y tandem arrays (1.68 vs. 1.15 in palindromic arrays and 0.92 in ancestral sequence; both adjusted *P* < 0.001; **Fig. S30; Table S26**). In somatic cells (fibroblasts ^115^), H3K9me3, the constitutive heterochromatin mark, was elevated at promoters in Y tandem arrays and X palindromic arrays (**Fig. S30; Table S26**). Thus, promoters in Y palindromic arrays had active chromatin in testis, whereas those in Y tandem arrays carried a different repressive mark in each tissue: facultative heterochromatin in testis and constitutive heterochromatin in fibroblasts.

### Centromeres

Single candidate centromeres for each chromosome were delineated (**Fig. 6**) by integrating new repeat annotations (see above), previously published candidate centromeric and satellite sequences ^28,29,116^, signatures of higher order repeats (HORs; see Methods), gene density, synteny, and cytological chromosome morphology (acrocentric vs metacentric; see Methods). In the two species with available live cells—sheep and goat—we performed anti-CENP-A CUT&Tag (Methods) to map CENP-A nucleosome occupancy. Across all species, we screened blocks of satellite arrays for possible centromere dip regions (CDRs), a drop in 5mC DNA methylation typically coincident with CENP-A nucleosome enrichment ^117^, that could further validate candidate centromeres.

**Figure 6.**
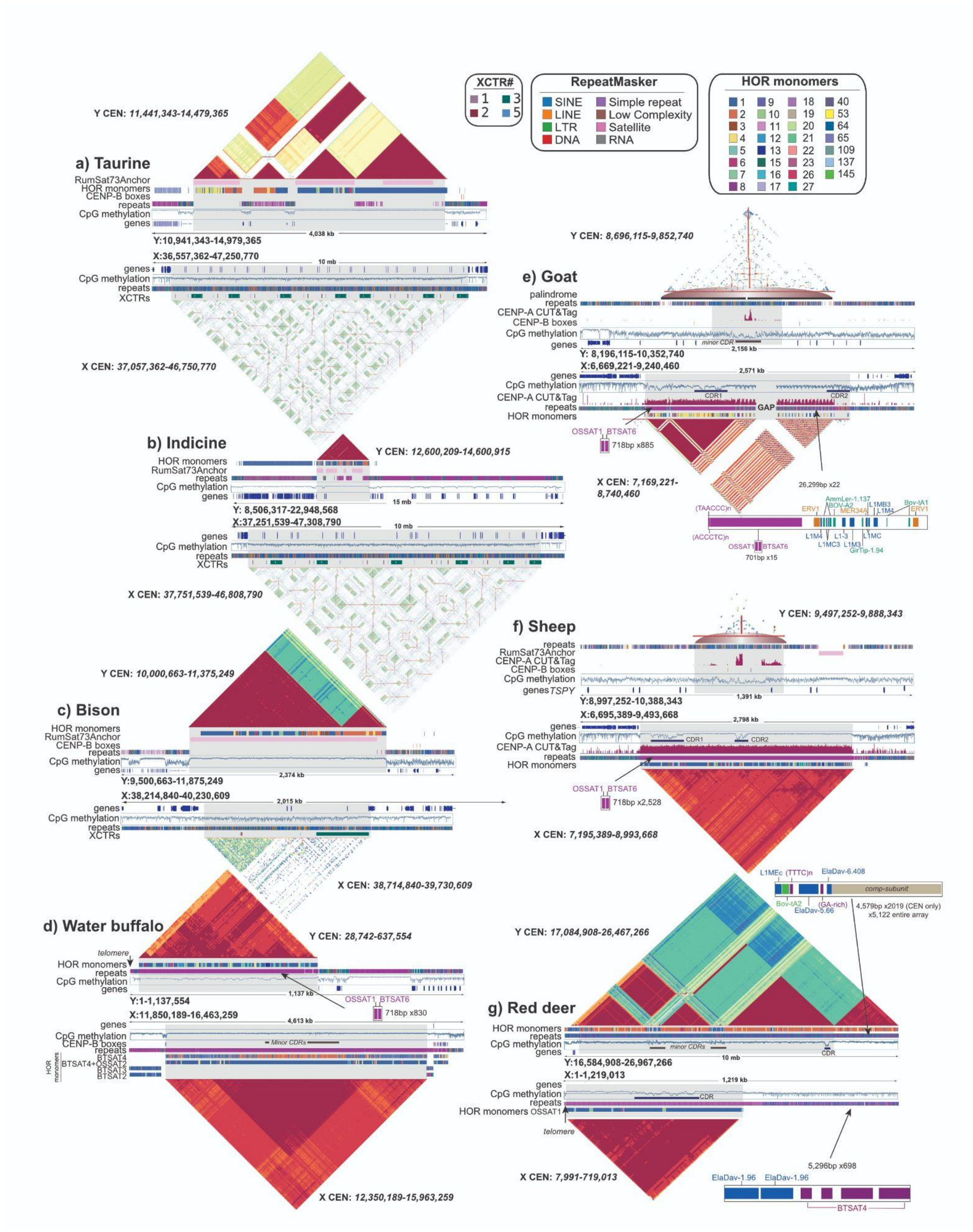
Diversity of centromeres in ruminants. Centromere identification for X and Y chromosomes for **(a)** taurine, **(b)** indicine, **(c)** bison, **(d)** water buffalo, **(e)** goat, **(f)** sheep, and **(g)** red deer. For each panel, top is the Y centromere, and the bottom is the X centromeres. Moddotplots show sequence identity within centromere arrays. Next to moddotplots are the active centromere coordinates (italicized). Shaded regions denote the active array. Tracks corresponding to sequence annotations are below (Ycen) or above (Xcen) the respective sequence identity plots. Tracks include: SAT, new satellite annotations generated in this study, HOR monomers, colors represent HOR copy number as per the key, CENP-B boxes (no tracks indicates that no CENP-B boxes were within the region); Repeats, colors are different repeat classes, pink (satellite or simple repeat), blue (LINE), green (SINE), orange (LTR), brown (DNA), grey (Unknown), CpG methylation (0-100%), genes, and known XCTR annotations. X and Y coordinates within each panel denote the entire region depicted (centromere ± 500 kb), with the centromere coordinates shown next to each Moddotplot. The palindrome in the goat Y centromere is indicated.

Across all species, the X centromere was larger (0.71-9.69 Mb) than that of the Y centromere (0.39-9.38 Mb). We detected shared X chromosome centromeric tandem repeats (XCTRs) ^28^ in taurine and indicine cattle and bison (**Fig. 6a-c**). None of these species exhibited the CDRs found in primates ^19,117,118^, supporting previous observations that the taurine cattle X lacks a CDR ^28^. The water buffalo X centromere contains a satellite repeat dimer, BTSAT4-OSSAT2 (1,404bp, 2,451 copies), and BTSAT4 monomers (953 bp, 2,449 copies) that form a HOR structure (**Fig. 6d**). In goat, sheep, and red deer, we find that X centromeres are seeded at highly homogenized satellite arrays that carry CDRs (**Fig. 6d-g**). Goat and sheep X centromeres (**Fig. 6e,f)**, defined by CENP-A CUT&Tag, consist of a 718-bp BTSAT6-OSSAT1 dimer (goat: 885 copies; sheep: 2,528 copies). In goat, this dimer maintains a largely tetrameric HOR structure, whereas in sheep, the BTSAT6-OSSAT1 dimer is mostly monomeric and interspersed with larger HORs. In the goat X centromere, 22 copies of a 26,299-bp complex composite unit make up the rest of the CENP-A domain, which is absent in sheep. Lastly, we found that the red deer X centromere comprises 1,039 copies of a 683-bp OSSAT1 repeat. Flanking the active array are 698 copies of a 5,296-bp composite array composed of LINE1 and BTSAT4 units. Together, these findings indicate that overall X centromere structure is shared within phylogenetic groups (e.g., Caprinae), but not among different groups. While the water buffalo X carries signal of a slight drop in methylation (termed minor CDR), red deer, goat, and sheep Xs each carry at least one CDR.

Like X centromeres, Y centromeres displayed significant lineage-specific structural variation. In taurine cattle, indicine cattle, and bison, Y centromeres share the same 3,356-bp complex repeat that we termed RumSat73Anchor, which contains the 73-mer previously identified in *Bos taurus* ^29^, and forms an HOR (**Fig. 6a-c**). Taurine and indicine Y centromeres overlap genes (*TSPY* paralogs) and contain TE islands that lack any HOR structure, yet lie within the active array. Although they lack HORs, goat and sheep Y centromeres share a palindromic structure of large, complex composite repeats surrounding the Y centromere (**Fig. 6e,f)**. In both caprine species, our CENP-A CUT&Tag data show the strongest signal in the center of these palindromes, flanked by CENP-B boxes. Although the goat Y centromere maintains a distinct palindromic structure (92.6% similarity between arms), the sheep Y centromere shows evidence of a degraded palindrome of the same complex composite (52.5% between arms), which overlaps a *TSPY* paralog that lies within a CENP-A peak. The only Y centromere we identified that consists of a satellite array is in the water buffalo; similar to caprine X chromosomes, the water buffalo Y centromere is composed of a 718-bp BTSAT6-OSSAT1 dimer (830 copies) and a diverse HOR profile (**Fig. 6d**). The red deer Y centromere carries a 4,579-bp composite repeat (2,019 copies) containing LINE1, SINE, and simple repeats and in largely dimeric HORs interspersed with monomeric islands.

Across all ruminant Y centromeres studied herein, only two carried CDRs: goat with a minor CDR underneath a single CENP-A peak, and red deer, with one clear CDR and two minor CDRs (**Fig. 6g**). Collectively, these data show that across these ruminant species, centromeres on both sex chromosomes diverged rapidly not only in repeat composition and higher-order structure, but also in epigenetic specification via consistent CDR-CENP-A correlation. Additionally, we hypothesize that CDR specification of centromere positions has diverged in a chromosome-dependent manner, even within the same lineage.

## DISCUSSION

The T2T assemblies of the X and Y chromosomes generated here for seven ruminant species, spanning 0.22–20 MY of divergence, reveal contrasting evolutionary trajectories for the two sex chromosomes. The X was largely conserved in length and sequence class composition, whereas the Y chromosome varied up to 3.4-fold in length, almost entirely due to lineage-specific expansion of ampliconic regions. Because recently assembled T2T ape sex chromosomes span similar divergence, 1–20 MY ^8^, their evolution can be directly compared to that in ruminants. Features shared between these two orders include X conservation, higher substitution rates and distinct substitution spectra on the Y vs. the X, gametologs in ancestral regions (*SRY*, *RBMY*, *KDM6C*, *DDX3Y*, *USP9Y*, and their X homologs), and several genes amplified in both orders (**Table S27**). Other features differ, including Y gametologs retained in ruminants but lost in primates (e.g., *EIF2S3Y*, *ZRSR2Y*, *TXLNGY*, and *OFD1Y*) and ruminant-specific gene family expansions on the Y (e.g., *PRAMEY* and *ZNF280BY*).

### Repeat architecture and homogenization and stepwise amplification of the Y

Perhaps the largest difference between ruminant and ape sex chromosomes is the scale of palindromic arrays in the former, which reach up to 38 Mb on the bovine Y. Such arrays were described on bovine Y*q* more than a decade ago ^32^ and evolved independently on the mouse X and Y ^9,10,119^. Palindromic arrays on ape Y chromosomes are much smaller, particularly in human ^59^, and have been understudied. By resolving individual repeat units across seven species, we show that palindromic arrays are present on all ruminant Y chromosomes studied and expanded most strongly in bovines, where they also occur on the X.

Tandem and palindromic arrays both maintain highly similar gene copies, but on different spatial scales. In apes, tandem arrays and single palindromes homogenize Y-ampliconic gene copies equally well, yet identity declines with distance within tandem arrays and is lower between copies on different palindromes ^26^. We observed the same distance effect in *TSPY1* tandem arrays of cattle and bison. In contrast, copies on different palindromes within a ruminant palindromic array remained nearly as similar as those on adjacent arms (**Fig. 4f**), and divergence between arms was almost independent of distance, for segments containing either *HSFY* or *TSPY1* (**Fig. S7b**). Thus, the suggestion that gene conversion in cattle is not constrained by physical distance ^9^ applies to palindromic arrays but not necessarily to *TSPY1* tandem arrays. One possible explanation is that each arm in a palindromic array has many potential partners for gene conversion, whereas recombination in tandem arrays, through unequal crossing over ^120^ or gene conversion ^121^, occurs mainly between neighboring units.

Homogenization was not uniform along palindrome arms. Cattle and bison share two arm types that differ by ∼5% near *TSPY1* but by only ∼1% near *HSFY*. We propose that a rearrangement near *TSPY1* locally restricted gene conversion between arm types (**Fig. S31**), as suggested for human palindrome P8 ^122^, while conversion continued elsewhere on the arm. Because both arm types occur in taurine cattle, indicine cattle, and bison, they likely arose in the common ancestor of cattle and bison. Clustering of sequences by species within each type suggests that homogenization continued after speciation, although turnover of arms through duplication and loss may also have contributed. Taurine and indicine cattle did not form separate clusters, likely because they diverged only ∼0.22 MYA, similar to the intermingling of copies between closely related ape species ^8,26^.

Palindromic arrays appear to have been built in steps from older Y sequences. Sequence homologous to palindrome arms, including *HSFY* and *TSPY1*, was present in the common ancestor of bovids and red deer (**Fig. S13**), but the large array expanded much later, in the common ancestor of cattle and bison, as indicated by its shared breakpoint (**Fig. S11**). The homologous sequence apparently expanded independently in water buffalo. Without this large array, the cattle and bison Y chromosomes would be close in length to those of sheep and goat. Palindrome arms also shared short, scattered stretches of similarity with Y-ancestral intervals between ampliconic regions (**Fig. S11**), which may be degenerated remnants of earlier amplified sequence. In contrast, the PAR and the adjacent gametolog-rich region had almost no similarity with palindrome arms, which may reflect ongoing or recent X-Y recombination and/or selection against amplifying dosage-sensitive genes in these regions.

### Dosage sensitivity

In therian mammals, several ancestral X-Y gene pairs encode broadly expressed, dosage-sensitive regulators whose overexpression could reduce fitness ^3,123^. As Y-linked ampliconic regions expanded, purifying selection may have removed duplications of dosage-sensitive genes, leaving these regions enriched for genes that tolerate higher copy numbers, particularly those involved in spermatogenesis. Our data suggest how this tolerance is achieved. Promoters in tandem and palindromic arrays were hypermethylated in blood and lung, and tandem arrays carried the constitutive heterochromatin mark H3K9me3 in fibroblasts, whereas in testis, both array types were hypomethylated on the Y, and Y palindromic arrays were enriched for the active promoter mark H3K4me3. Amplified families are thus likely to be largely silenced in somatic tissues, restricting the effects of extra copies to the testis, where Y-linked expression increased with copy number.

This constraint is not absolute, however. *EIF1AY* expanded to 13 copies in red deer, *EIF2S3Y* was duplicated in water buffalo, and *RPL23AY* formed a five-copy family in red deer. Because *EIF1AY* is among the proposed dosage-sensitive regulators ^3^, these lineage-specific expansions suggest that dosage tolerance can change, for example, if extra copies are silenced or become testis-restricted. Expression data from red deer and water buffalo would distinguish these possibilities in future studies.

### Copy number, chromatin, and expression

Across sex-linked multi-copy gene families in cattle and goat, copy number was positively correlated with total family expression in mature testis, especially for the Y, as in human Y ampliconic families ^124^. Consistent with this relationship, the high-copy X-linked lncRNA family *LOC132344368* had higher total expression in mature testis than any sex-linked protein-coding family in either species and might contribute to spermatogenesis, as the X-linked lncRNA *Tsx* does in mice ^125^. High copy number is not required for a strong effect, however: among single-copy X-linked genes, the largest expression increase with testis maturation was for *CYLC1* in goat (8,600-fold), which encodes a component of the sperm head cytoskeleton ^97^ and is a candidate for intraspecific positive selection (see below).

On the taurine cattle Y, promoter chromatin in testis paralleled the expression of the main gene families in each array type. Palindromic arrays, which carry the highly expressed *HSFY* and *ZNF280BY* families, were enriched for the active mark H3K4me3. In contrast, tandem arrays, in which *TSPY1* accounts for most gene copies, were enriched for the repressive mark H3K27me3 (**Fig. S30; Table S26**). The *TSPY* paralogs illustrate how copy number and expression can be decoupled. *TSPY1*, the highest-copy Y-linked family in taurine cattle, was expressed at low levels ^29^ (**Fig. 5a**) that declined with testis maturation. Yet Y tandem arrays were hypomethylated in testis (**Fig. S28a**), suggesting that loss of DNA methylation alone is not sufficient for high expression. In contrast, *TSPY3*, despite having far fewer copies, was already highly expressed in immature testis, consistent with prior reports ^126,127^, and its expression increased further with maturation. Together with its shorter branches in a phylogeny rooted with human *TSPY* ^128^, this makes *TSPY3* the stronger candidate for a conserved role in mammalian spermatogenesis.

### Coamplification and arms race

Amplification of homologous gene families on both sex chromosomes raises the possibility of an X-Y arms race. In mice, the co-amplified X-linked *Slx*/*Slxl1* and Y-linked *Sly* families, which arose from the same ancestral gene, likely compete over transmission because knockdown of *Slx*/*Slxl1* produced male-biased litters, and additional knockdown of *Sly* restored an even offspring sex ratio ^129^. In cattle, Hughes and colleagues ^9^ proposed an arms race between *HSFX* and *HSFY* based on their co-amplification without testing whether either family biases sex chromosome transmission. Our comparisons extend this pattern across ruminants: *HSFX* and *HSFY* were multi-copy in all seven species, and both reached their highest copy numbers in bovines. In contrast, the larger expansions of *TSPY* (up to 395 copies for *TSPY1* and *TSPY3* combined) and *PRAMEY* (up to 43 copies in bovines) were not matched by their X-linked homologs: *TSPX* remained single-copy in all species, and *PRAME* was multi-copy on the X only in indicine cattle and water buffalo (3–4 copies). *TSPY1* is also an unlikely post-meiotic driver given its declining expression with testis maturation (**Fig. 5b**). Thus, *HSFX*/*HSFY* is the only homologous pair co-amplified across ruminants.

### Selection

Sex chromosomes are often excluded from genome-wide selection scans in livestock, and dedicated X-chromosome scans have relied on SNP arrays or incomplete assemblies (e.g., ^130,131^). Using T2T assemblies as references, we identified X-linked candidates for intraspecific and lineage-specific positive selection, including *AR*, *TRO*, *CYLC1*, *AKAP4,* and *CFAP47*, which are important for spermatogenesis or male fertility ^91,93,94,98,100,101^(**Fig. S24**, **Table S23**). Across species, most single-copy X-linked genes evolved under purifying selection, but *GCNA*, *SCML1*, *BEND2*, and *KIAA1210*, linked to meiosis and spermatid development ^77–79,132^, showed signatures of positive selection. Reproduction-related adaptation has thus affected the ruminant X over both recent and deep timescales, potentially accelerated by faster X evolution ^133^.

Y-linked gametologs evolved under weaker purifying selection than their X-linked partners, as expected for a non-recombining chromosome ^5^. Selection regimes on Y ampliconic families differed between ruminants and apes. In ruminants, *RBMY* and *HSFY-L* did not depart from neutrality, whereas *HSFY-S*, *TSPY1*, and *TSPY3* evolved under purifying selection. In apes, conversely, *TSPY* does not show evidence of selection, whereas *HSFY* and *RBMY* are under purifying selection ^8,26^. *TSPY* paralogs were present in many more copies in ruminants than in apes, and stronger constraint on *TSPY3* in ruminants suggests lineage-specific functional importance, while purifying selection on *TSPY1* implies function despite its low expression, for example, a role in early male embryonic development ^134^.

### Centromeres

Centromeres are essential structures defined by the histone H3 variant CENP-A that facilitate proper chromosome segregation during cell division. Here, we identified candidate centromeres in T2T X and Y chromosomes for taurine cattle, indicine cattle, bison, water buffalo, goat, sheep, and red deer. Deviating from the canonical centromere satellite structure observed in most mammals, all three Bovinae species carry X chromosome centromeres containing complex arrays of XCTRs and lack detectable CDRs (**Fig. 6a-c**). Recent studies classified the taurine X centromere as a neocentromere ^28,29^. Our finding that the cattle X shares sequence and structure homology with bison suggests the cattle X centromere is not lineage-specific, but rather is an evolutionary new centromere (ENC) shared within Bovina. The water buffalo X centromere carries OSSAT1-BSAT4 dimers, while the sheep, goat, and red deer X centromeres are based on OSSAT1-BTSAT6 dimers and/or monomers of OSSAT1, each species with species-specific HOR structures therein (**Fig. 6d-g**). It is possible that BTSAT4 and BTSAT6 are derived from the same satellite repeat and have lost sequence identity since these four species last shared a common ancestor but still remain in the dimer structure. The monomeric composition of the OSSAT1 satellite array in red deer may represent a more ancient centromere form, and BTSAT6/BTSAT4 monomers and dimers with OSSAT1 accumulated during the divergence of bovids from caprines and cervids.

In Bovina Y centromeres, we classified a new ∼3-kb composite HOR monomer unit, RumSat73Anchor, containing the previously classified 73-mer ^29^ and contributing to variation in lineage-specific HORs and overall length. Similarly, the water buffalo exhibits lineage-specific variation and does not share the same Y centromere sequences found in either Bovina or Caprinae. Instead, the water buffalo Y centromere harbors an array of OSSAT1/BTSAT6 dimers, similar to that found on both caprid Xs. Combined, these data indicate shared ancestry of centromeric arrays that diverged rapidly in a lineage-specific manner.

Our findings in sheep contradict previous studies of the sheep Y centromere ^29^ which posited that the active array is composed of composite repeats (spanning 9 Mb). By pairing our analyses with CENP-A CUT&Tag, we revealed that both caprid Y centromeres instead reside within a palindrome (**Fig. 6e,f**). We hypothesize that the intact palindrome is derived from an inverted duplication, a feature found along the Y chromosome in mammals.

Complex composite repeats comprise the red deer Y centromere, the largest Y centromere investigated in this study. This repeat, composed of LINEs, SINEs, simple repeats, and a complex subunit, extends ∼3 MB into the pericentromere, suggesting a putative role in the stabilization of the array itself. Across all 14 centromeres annotated here, we identified only four that carried clearly detectable CDRs—goat and sheep X’s and the X and Y of red deer—despite different satellite repeat compositions in red deer. The unexpected lack of detectable CDRs in the water buffalo X and Y, and the three Bovina Ys, each consisting of different satellite HOR arrays, may indicate that specific array forms or sequences are not compatible with CDRs or that there is CDR loss in a tissue-specific manner. Overall, the lack of CDRs may point to alternative methylation profiles for autosomes in these species. Further investigation of the epigenome paired with CENP-A data for all these species will aid in narrowing down the exact boundaries of the active centromere arrays.

### Limitations and future directions

High sequence identity among ampliconic copies decreases short-read mapping quality, which may have affected the assignment of expression and epigenetic signals to individual loci, as well as recent selection signals in multi-copy gene families, and can be alleviated in future studies using long reads. Copy number and expression were measured in different individuals. Because copy number varies substantially among individuals of the same species and breed ^9,16,33^, this likely added noise, and the true association may be stronger than observed. Because testis is a mixture of somatic and germ cells at different stages, and the X and Y chromosomes undergo meiotic sex chromosome inactivation ^135^, the bulk expression measurements are averages over cell types. This also applies to the histone data, which came from meiotic and post-meiotic cells of a single bull. Matched sequence, transcriptomic, and chromatin data from defined germ-cell stages would test how structural variation changes the number and identity of expressed copies. Gene annotations projected from taurine cattle may undercount lineage-specific genes in more distant species, particularly red deer. Multiple resolved haplotypes per species would help distinguish duplication histories from subsequent homogenization. Centromere annotations in cattle, bison, water buffalo, and red deer were restricted to inferences based on prior research (taurine cattle, ^28,29^), or a combination of features found in centromeres of other species, such as repeat architecture, CDRs, CpG methylation, and computational predictions. CENP-A CUT&Tag or DiMeLo-seq (long-read-based histone mapping ^136^) would confirm these predictions.

Our assemblies provide a reference for testing whether variation in ampliconic array structure and gene copy number is associated with male fertility in livestock. Combined with ape sex chromosome T2T assemblies ^8^, they establish a framework for distinguishing general principles of mammalian sex chromosome evolution from lineage-specific innovations as T2T assemblies expand across additional mammalian orders.

## METHODS

### DNA extractions

High-molecular-weight DNA was isolated either from whole blood using the UHMW Blood extraction protocol (Circulomics) or from tissue utilizing a standard Phenol:Chloroform protocol. DNA was extracted from whole blood for the Ayrshire, Gyr, water buffalo, and Red Deer × Wapiti cross. DNA was extracted from tissues for the two Bison crosses (lung), the Navajo Churro × East Friesian cross (lung), Spanish x Boer (liver, muscle, and lung), and Wapiti x Red Deer (lung) crosses.

### PacBio sequencing

HiFi libraries were generated for all samples. All DNA was sheared using a Diagenode Megaruptor 3–20 kb mode size. At each step, DNA quantity was checked on a Qubit Fluorometer with a dsDNA BR Assay kit (Thermo Fisher), and sizes were examined on a Fragment Analyzer (Agilent Technologies). SMRTbell libraries were then prepared for sequencing according to ‘Procedure-checklist-Preparing-whole-genome-and-metagenome-libraries-using-SMRTbell-prep-kit-3.0’. The libraries were then size-selected on the Blue Pippin using the BLF-7510 cassette under the 0.75% DF Marker S1 high-pass 15-20 kb protocol (Sage Science) to remove fragments below 15 kb in size. The selected library fractions were bound with either the Sequel II Polymerase Kit (Ayrshire, Bison crosses, Navajo Churro × East Friesian, Spanish × Boer and water buffalo) or the Revio Polymerase Kit (Ayrshire, Gyr, Spanish × Boer, Wapiti × Red Deer, Red Deer × Wapiti) and sequenced on either a Sequel II instrument or a Revio instrument (PacBio) with 30 h movie time. PacBio subread bam files from the Sequel II were converted to HiFi reads using DeepConsensus (v1.2) (https://doi.org/10.1038/s41587-022-01435-7).

### Oxford Nanopore sequencing

For all species, templates for long-read sequencing on the PromethION instrument were prepared using one or both of the Modified Ligation Sequencing Kits (LSK-110, LSK-112 and LSK-114) and/or the Ultra-Long DNA Sequencing Kit ULK-114 (Oxford Nanopore Technologies, Oxford, UK) (supplemental table). For the ligation sequencing kits, we used modified DNA handling and cleanup procedures (https://community.nanoporetech.com/posts/rocky-mountain-adventures). 10 μg of DNA was extracted from blood or tissue, cleaned, and concentrated by adding 1 volume of AMPureXP bead solution. After collecting the beads by magnet, the beads were washed 2 times with 0.5 mL 80% ethanol and dried for 1 min. The beads were suspended in 51 μL elution buffer (EB), and DNA was eluted at 37°C for 15 min. The sheared, eluted DNA was then processed by ligation to the ligation adapter (LA) as recommended by the manufacturer’s instructions, apart from an increase in the room-temperature incubation of the ligation reaction to 60 minutes. Libraries were sequenced on a PromethION instrument using R9.4 (LSK-110) or R10.4.1 (LSK-112 and LSK-114) flow cells. Ultra-Long DNA Sequencing Kit V14 (ULK-114) libraries were prepared from either blood or tissue, following manufacturer protocols (Oxford Nanopore Technologies, Oxford, UK) and run on PromethION v10.4.1 flow cells. The number and type of flow cells and kits along with the basecalling models used can be found in **Table S1**. In addition to the standard simplex reads, duplex reads were also called for Ayrshire, Gyr, and SxB using Dorado duplex. RDxW had a subset of reads (>Q15 and >60kb) error-corrected with HERRO ^137^.

### Illumina sequencing

DNA from the F1, sires and dams (cows or does) from both Bison crosses, the Navajo Churro × East Friesian cross and the Spanish × Boer cross was processed into short-read libraries using the Illumina TruSeq DNA PCR-Free Kit as recommended by the manufacturer (Illumina Inc., San Diego, CA) and sequenced on an Illumina NextSeq2000 platform using paired-end 151-bp reads to a minimum of 30 coverage.

### Hi-C

To assess haplotype phasing and genome spatial organization for scaffolding, we generated Dovetail Omni-C Hi-C libraries by cross-linking approximately 1 ml of whole blood for Ayrshire and Gyr. The Dovetail Omni-C Hi-C libraries were made following the Dovetail Omni-C Protocol v2.0 (Dovetail Genomics, Scotts Valley, CA). The libraries were sequenced on an Illumina NextSeq2000 sequencer with paired-end 151-bp reads.

### Genome assembly and curation

The bison and red deer X and Y chromosomes were assembled using reciprocal F1 hybrids generated from crosses between bison and taurine cattle, and between red deer and wapiti, respectively. Genome assembly was performed using Verkko ^36^ with long accurate reads (HiFi alone or in combination with duplex or errorcorrected ONT), ONT reads, and parental hapmers or Hi-C for phasing (**Table S1**). To curate tangles manually, we aligned the ONT reads to the Verkko graph using GraphAligner ^138^.

### Assembly validation

We mapped HiFi and ONT reads from each individual to the corresponding diploid genome assembly with WINNOWMAPv2.03 ^139^, using repetitive 15-mers identified with MERYL ^39^. BAM files were processed with SAMTOOLS ^140^ and SAMBAMBA ^141^ throughout this study. Assembly errors were assessed independently with NucFlag v1.0.0 ^142,143^ using HiFi alignments and HMMFLAGGER v1.2.0 ^144^ using ONT alignments. Base-level accuracy was estimated with MERQURYv1.3 ^39^ using HiFi reads. We also examined read depth and sequence-composition tracks, and re-examined regions with anomalous validation signals in the assembly graphs and manually curated them (**Note S1**).

### Ampliconic gene copy number validation with droplet digital ddPCR

For each ampliconic gene family, genomic sequences of annotated protein-coding gene copies were extracted from the Cactus whole-genome alignment used for gene annotation to identify conserved regions for ddPCR primer design. The ddPCR assays were performed using Bio-Rad QX200 Droplet Digital PCR System and QX200 Droplet Reader according to the manufacturer’s manual. The PCR protocol was described in ^145^. The primers, which were designed using Geneious Prime software, and PCR profiles are listed in Table S17. Primers were ideally designed to have a GC content of 50–60% and a melting temperature of 50–65 °C, with an optimal amplicon length of 80–120 bp. Melting temperatures were calculated using the nearest-neighbour thermodynamic parameters and salt correction of ^146^, assuming concentrations of 3.8 mM divalent cations, 50 mM monovalent cations, 0.8 mM dNTPs and 100 nM oligonucleotides. Where possible, secondary structures, homopolymeric runs of more than three G or C residues, and 3′ complementarity between primers were avoided, and a 3′ GC clamp was preferred. To assess primer specificity, we performed *in silico* PCR against the corresponding diploid genome assemblies using EMBOSS primersearch (v.6.6.0.0)^147^, allowing up to 20% mismatches per primer. Predicted amplicons shorter than 5 kb were retained to assess potential off-target amplification.

### Gene annotation

We used PROGRESSIVE CACTUS ^148^ to construct two 8-way species alignments, one each for the X and the Y chromosomes. This includes the 7 species assembled in this study along with the cattle reference X and Y (ARS-UCD2.0; GCA_002263795.4) to use for gene annotation. We used MashTree v1.4.6 ^149^ with default arguments to compute the guide trees for the alignments. The cactus (v2.9.8) command used to construct the alignments was:

`cactus ./js ./aln.seqfile ./t2t-ruminants-X.hal --batchSystem slurm`

`--caching=false --maxLocalJobs 12000 --consCores 64 --slurmTime 300:0:0`

`--configFile ./config-slurm.xml --logFile t2t-ruminants-X.hal.log`

`--doubleMem true --maxMemory 1.4Ti`

We then used the COMPARATIVE ANNOTATION TOOLKIT 2 (https://github.com/ph09/CAT2_smk, an improved version of CAT ^150^ to annotate all 14 sex chromosomes in the two cactus alignments, projecting the RefSeq annotations on ARS-UCD2.0 (GCF_002263795.3) through the HAL ^151^.

Transcripts were mapped with transMap and comparative Augustus. CAT2 was given Iso-Seq FLNC data to provide extrinsic hints to the Augustus PB (PacBio) module, which performs *ab initio* prediction of coding isoforms. CAT2 then combined these *ab initio* prediction sets with the various gene projection sets to produce the final gene sets used in this project.

Iso-Seq reads were aligned using MINIMAP2 ^152^ using the following command:

`minimap2 -ax splice:hq -uf --sam-hit-only --secondary=no --eqx -t 4 mmdb/0.mmi isoseq_data/0_0.fasta`

To reconcile differences in PAR gene content between the independently annotated X and Y chromosomes, we used Liftoff v1.6.3 ^153^ to project Y-linked PAR gene models onto the X chromosome of the same species and selected genes whose names were absent from the original X annotation.

Because *AMELX* and *SOX3* were absent from the cattle reference X chromosome annotation, we recovered their gene models using Liftoff with default parameters and species-specific RefSeq annotations, except that the cattle *AMELX* model was used for bison and the cattle alternative-haplotype *SOX3* model (*LOC781679*) for taurine cattle and bison. Coding and protein sequences were extracted using GFFREAD v0.12.9 ^154^. Representative transcripts without internal stop codons were selected based on reference protein identity, followed by protein length.

In the main text, figures, and tables, selected LOC identifiers were assigned gene or gene-family names based on existing annotations and sequence clustering, while retaining the original identifiers in the underlying annotation (**Table S28**).

### Repeat annotations

A curated, species-specific repeat library had already existed for *Bos taurus* and *Ovis aries.* Therefore, we used these libraries to annotate repeats for sheep, bison, water buffalo, taurine cattle, and indicine cattle, but not for goat. To curate goat-specific TEs, we used a CACTUS-based approach. A PROGRESSIVE CACTUS alignment ^148^ was built from sheep, bison, water buffalo, taurine cattle, indicine cattle, goat, and red deer whole-genome, haploid assemblies. Species-specific DNA was extracted using HALTOOLS’ halAlignedExtract --complement ^151^. As CACTUS output can be somewhat fragmented, bedtools’ mergedBed ^155^ was used to merge fragments ≤20 bp. The fasta sequences were extracted via fastaFromBed and subsequently used as input for REPEATMODELER2 ^156^. The models predicted by REPEATMODELER2 were manually curated to eliminate inter- and intra-library redundancy. We identified 16 goat-specific models: 5 ERV1, 8 ERVK, 1 LINE/L1, and 2 unknown repeat types (i.e., REP; **Data S8**). These additional models added 3.67 Mb and 1.28 Mb of chrX and chrY repeat annotation, respectively.

To annotate repeats for the species associated with the aforementioned species, RepeatMasker4.1.7-p1 ^55^ was completed (-s -pa 14 -lib) using a *Bos taurus* library for buffalo, taurine cattle, indicine cattle and bison, an *Ovis aries* library for sheep, an *Elaphurus davidianus* library for red deer, and an Artiodactyla + new models for goat annotation.

### Non-B DNA annotation

Motifs associated with non-B DNA formation were identified using the tools and filtering steps previously described in Smeds et al. ^157^. Briefly, we annotated G-quadruplex motifs using the G4DISCOVERY pipeline ^158^ with default settings. Z-DNA was annotated using the Z-DNA HUNTER ^159^ “model 2” algorithm implemented as a script provided on GitHub (https://github.com/makovalab-psu/T2T_bird_nonB). We annotated A-phased repeats, direct repeats, inverted repeats, short tandem repeats, and mirror triplex motifs with GFA ^160^ and then filtered them further. We included direct repeats with motif length ≤50 bp and spacer length ≤5 bp. We included inverted repeats with ≤30 bp motif length and ≤10 bp spacer length. We included mirror repeat motifs if they consisted exclusively of purine or pyrimidine bases, with spacer length <10 bp. The tool selection and filtering thresholds used here yield a conservative subset of motifs likely to form non-B DNA structures, based on previously reported experimental data ^157^. We merged overlapping motifs of each type with bedtools v2.31.1 ^155^, and calculated coverage for each motif as the proportion of bp covered by the merged motifs. Motif coverage on X and Y chromosomes was compared using two-sided paired Wilcoxon tests with Benjamini-Hochberg correction across the motif types. Fold enrichment of non-B motifs was calculated as the motif density in a sex chromosome sequence class (motif bp/total class bp) divided by motif density of the combined X and Y chromosomes of the same species, with PARs included.

### PAR identification

We identified PAR boundaries from two lines of evidence: X-Y sequence alignment following Makova et al. ^8^ and read mapping following Olagunju et al. ^29^. Softmasked X and Y chromosomes were aligned with LASTZ v1.04.52 ^161^ using the human_chimp.v2.q substitution scoring matrix ^162^; KEGALIGNv0.1.2.9 ^163^ was used for red deer because its number of anchors exceeded the LASTZ limit. HiFi reads were independently mapped to the X-bearing and Y-bearing haplotypes with minimap2 v2.28 ^152^. PAR boundaries were manually identified in IGV ^164^ from coincident drops in X-Y sequence identity and read depth, increased read clipping, and loss of heterozygous variant calls.

### Genome alignment

We surveyed initial whole-chromosome relationships among the 14 X and Y chromosomes using pairwise MASHMAP ^165^ alignments. Cross-species homologous X-X and Y-Y alignments were generated with MINIMAP2 v2.30 ^152^, and alignment proportion was calculated as the fraction of each reference chromosome covered by merged non-redundant alignment blocks.

Intrachromosomal repeat structure was visualized with MODDOTPLOTv0.9.8 ^166^. Multispecies X and Y alignments were generated separately with CACTUS v3.1.4 ^148^ in HAL format and used for downstream phylogenetic and substitution analyses.

### Phylogenetic analysis

Divergence times were taken from published estimates: 20.33 MY for the Cervidae-Bovidae split, 16.60 MY for Bovinae-Caprinae, 9.98 MY for Bovina-Bubalina, and 6.15 MY for sheep-goat ^35^. The cattle-bison and taurine-indicine cattle splits were set to 1.18 and 0.22 MY, respectively ^34^. HAL alignment files were converted separately to MAF with `hal2maf` using taurine cattle as the reference and excluding PAR intervals in taurine cattle. Alignments were filtered with

`--noAncestors` and `--onlyOrthologs` to exclude reconstructed ancestral sequences and restrict paralog inclusion, and blocks containing exactly one sequence from each of the seven species were concatenated with StitchOrthologs.py (https://github.com/makovalab-psu/T2T_primate_XY)^8^.

Maximum-likelihood X and Y phylogenies were inferred separately, using red deer as the outgroup, with IQ-TREE v3.0.1 ^167^, utilizing MODELFINDER ^168^(-m MFP) with 10,000 ultrafast bootstrap replicates ^169^.

### Substitution frequency analysis and male mutation bias

PAR-excluded alignments were filtered with MAFDUPLICATEFILTER ^170^ and maf_filter_to_species_set.py (https://github.com/makovalab-psu/T2T_primate_XY)^8^ to retain one sequence from each of the seven species per block. Substitution models were fitted separately to X and Y with phyloFit from PHAST v1.9.7 ^171^ under the REV model ^172^ with four rate categories and a fixed species topology, with branch lengths estimated freely. For each of the 15 pairwise comparisons among the six ingroup species, the closest outgroup species of the pair was identified on the species tree with branch lengths estimated by phyloFit. The substitution count of each lineage was estimated as the path length from that outgroup to the tip multiplied by the number of gap-free aligned columns, and the two lineages were compared using the relative-rate test as in Moorjani et al. ^8,173^. Male mutation bias was estimated from the same path lengths. For each combination of a species and a closest outgroup used above, *R* was calculated as the ratio of the Y to the X outgroup-to-tip path length, and the male-to-female mutation-rate ratio, alpha, as 2*R*/(3 - *R*) ^174^.

### X and Y substitution spectrum analysis

Substitution spectra were estimated from CACTUS ^148^ alignments retaining reconstructed ancestral sequences, which added six sequences for the X and, separately, for the Y. Alignment blocks overlapping PARs in any of the seven species or lacking any of the seven extant and six ancestral sequences were removed ^8^. A trinucleotide position was analyzed only when the focal and flanking positions contained no gaps across all 13 sequences (seven species and six sequences at ancestral nodes), and both flanking bases were invariant. Branch-specific substitutions were classified into 192 strand-explicit trinucleotide categories, merged into 96 complementary categories and then into six mutation classes. The two root-descending branches (leading to red deer and the common ancestor of the remaining six species) were excluded from X-Y comparisons. The proportions of the six mutation classes on each branch were compared between X and Y using two-sample *t*-tests with Bonferroni correction across the six classes.

### Identification of sequence classes, tandem arrays and palindromic arrays

Sequence classes and repeat structures were identified with AMPLICOVER v0.4.4-alpha ^59^ using default parameters and *k* = 21 unless otherwise specified. Sequence-class annotation was performed in both X-to-Y and Y-to-X directions for each species to obtain an initial classification of ancestral and ampliconic regions, which was refined into six mutually exclusive sequence classes as described below. Tandem arrays and their unit boundaries were identified independently on each X and Y chromosome with the Tandem Array module of AMPLICOVER. Before identifying palindromic arrays, we subtracted tandem arrays of at least 500 kb from the ampliconic intervals. Remaining regions shorter than 500 kb or covered at least 50% by tandem arrays were excluded. Palindromic arrays in the retained regions were identified with the Palindromic Array module of AMPLICOVER. Regions containing at least four palindrome arms with a combined length covering at least 50% of the region were retained, and array boundaries were defined by the first and last arms. Palindromic sequences were also independently identified with Palindrover (https://github.com/makovalab-psu/T2T_primate_XY/tree/main/palindrover_maf_align)^8^ from LASTZ chromosome self-alignments using genomes soft-masked for RepeatMasker annotations and additional tandem repeats identified in annotation-free regions (https://github.com/gabriellehartley/subsat). Candidates were excluded when more than 80% of an arm overlapped satellite, low-complexity, simple-repeat annotations ^8^, or the additional tandem repeats. Both X and Y chromosomes were then partitioned into six mutually exclusive sequence classes as follows. First, PAR intervals were assigned. Second, palindromic arrays, tandem arrays, and palindrome arms were assigned in that order of priority, with overlapping intervals assigned to the higher-priority class and excluded from the others. Third, remaining ampliconic intervals were classified as ‘other ampliconic’ regions. Finally, all remaining sequence was classified as ancestral.

*TSPY1* array units were aligned separately for taurine cattle, indicine cattle, and bison with MAFFT v7.525 ^175^, excluding the partial terminal unit of each array. Pairwise p-distances were calculated with ape v5.8 ^176^, and haplotype networks were constructed using statistical parsimony with the haploNet function in PEGAS v1.4 ^177^ after removing alignment columns corresponding to gaps of four or more consecutive positions and collapsing identical units. Associations between pairwise sequence divergence and physical distance were assessed using Spearman’s rank correlations. Palindrome-arm similarity within and between species was assessed by all-versus-all MINIMAP2 alignment ^152^, retaining alignments covering more than 5% of the query arm. Homologous sequence blocks among palindrome arms were identified using SIBELIAZ ^178^ and MAF2SYNTENY ^179^ within the AMPICOVER pipeline ^59^.

### Gene family identification and gene tree inference

For each X- and Y-linked protein-coding gene, the transcript with the longest CDS was selected, and pseudogenes were excluded. To identify gene families, we performed all-against-all BLASTP v2.14.1 ^180^ using protein sequences. For lncRNAs, we selected the transcript with the longest total exon length for each gene and performed all-against-all BLASTN v2.14.1 ^180^. Reciprocal hits with identity ≥50%, query coverage ≥50%, and E-value ≤1×10^-3^ were retained, and connected components were defined as gene families. A family was classified as multicopy when at least one species had more than one member on the same chromosome. Families were aligned with MAFFT v7.520 ^175^, and those containing at least four sequences were used to infer maximum-likelihood trees with IQ-TREE v3.0.1 ^167^. Gene arrays were assigned to families from their constituent genes; an array was classified as a gene array when at least 50% of its units overlapped an annotated gene.

### Single-copy gene validation and gametolog identification

Genes initially classified as single-copy were searched back against the corresponding chromosome using the same identity and coverage thresholds used for gene-family clustering. Protein-coding genes were searched with MINIPROT v0.13 ^181^ and lncRNAs with BLASTN v2.14.1 ^180^. Genes with an additional genomic match outside their annotated locus that met these identity and coverage thresholds were excluded from the single-copy set. Initial gametolog candidates were families containing exactly one X and one Y gene in a species. Each X gene was searched against the Y chromosome, and vice versa, and a pair was accepted only when the best reciprocal cross-chromosome matches overlapped the corresponding annotated loci. Families were retained if a one-to-one X-Y pair was supported by reciprocal best hits in at least one species. Multicopy members of these families were also included, with all X-Y copy combinations analyzed within each species. *ZFX-ZFY* pairs were manually included after distinguishing *ZFX* from its ancient paralog *ZNF711* ^182^ within the same gene-family cluster. Protein-coding gene density was calculated as the number of genes per megabase in each sequence class. Densities were compared using two-sided exact binomial tests, with expected gene counts proportional to region lengths and Bonferroni correction across 120 comparisons.

### Test for evolutionary strata

Evolutionary strata were tested using synonymous divergence (*d_S_*) computed between the protein-coding X-Y gametologs identified above. CDS sequences were aligned with MACSE v2.07 ^183^ and masked with HMMCLEANER ^184^ to remove low-quality alignment regions. Masked regions were removed separately for each X-Y pair when amino-acid sequence identity within the region was below 0.70. Pairwise *d_S_* was estimated with HYPHY FitMG94 ^185,186^ from the synonymous length separating the two sequences. For X-linked genes with multiple Y-linked counterparts, the median pairwise *d_S_* was used. Ancestral non-PAR *d_S_* values, excluding saturated *SOX3*-*SRY* estimates, were pooled across species and partitioned by one-dimensional optimal *k*-means clustering with CKMEANS.1d.dp ^187^, with one to six clusters compared by BIC.

### Selection analysis using nonsynonymous-to-synonymous ratio

Selection analyses used MACSE codon alignments and HNNCLEANER masking as above, except that all masked codons were removed without identity-based rescue. An analysis unit was a gene family on one chromosome (X or Y) in the per-chromosome analysis, a gene family with its X and Y copies in the gametolog analysis, and a gene family or clade on the X or Y in the ampliconic analysis. For selection analyses, near-identical copies were grouped within each family, species, and chromosome into sublineages by complete-linkage clustering of maximum-likelihood distances, with a maximum within-sublineage distance of 0.03. Copies containing internal stop codons or frameshifts were excluded. For single-copy genes, intact copies shorter than 70% of the median sequence length among intact copies in the same gene family were also excluded. For multicopy genes, this threshold was applied within each sublineage. For per-chromosome and ampliconic analyses, units containing fewer than four species were excluded.

For per-chromosome analysis, gene families that were single-copy in every chromosome on which they occurred were analyzed with BUSTED, FitMG94, aBSREL and MEME in HYPHY v2.5.100 ^185^. FitMG94 provided a global *d_N_*/*d_S_* ratio (ω) and a likelihood-ratio test against ω = 1; aBSREL and MEME were used to detect episodic branch- and site-specific selection, respectively.

For gametologs, ancestral non-PAR X and Y copies were analyzed together using a tree separating the X and Y clades and their connecting stem. For multicopy gametologs, one representative copy with an intact ORF was retained from each sublineage by selecting the copy with the smallest summed maximum-likelihood distance to the other eligible copies. FitMG94 was fitted under a partitioned model estimating ω_X_, ω_Y_ and ω_STEM_ for the X clade, Y clade and connecting stem, respectively, and under a constrained model in which ω_X_ = ω_Y_. The models were compared by a likelihood-ratio test with one degree of freedom. BUSTED and aBSREL were applied to Y branches, whereas MEME was applied to all branches.

For X ampliconic families, *MAGE* was manually divided into nine monophyletic clades based on gene-tree topology, and *PRDM7*/*PRDM9*-like and *ZNF75D* copies were separated into two monophyletic clades based on gene-tree topology and product annotations (**Data S5**). Other X families were analyzed as single units. For Y ampliconic families, truncated *TSPY1*, *TSPY3,* and *ZNF280BY* copies shorter than 85% of the full-length CDS were excluded. Short *HSFY* copies representing the distinct single-exon lineage were analyzed separately. For both X and Y ampliconic families, one representative copy per sublineage was selected using the same criteria as for multicopy gametologs. Family-specific IQ-TREE topologies were pruned to these representatives. FitMG94 as implemented in HYPHY ^185^ was fitted with global and branch-specific ω models, which were compared by likelihood-ratio test and AICc; branch-specific tests against ω = 1 were Holm-corrected within each analysis unit. The global model provided the unit-level ω and its likelihood-ratio test against ω = 1. BUSTED, aBSREL and MEME were additionally applied as above.

Unit-level *P* values from BUSTED, FitMG94 tests against ω = 1, and the gametolog ω_X_ versus ω_Y_ test were corrected across units separately for each analysis and test using the Benjamini-Hochberg procedure. aBSREL branch *P* values were Holm-corrected within each analysis unit. MEME site *P* values were Benjamini-Hochberg corrected within each alignment.

### Selection analysis using population data

We acquired short-read whole-genome sequencing data for the seven ruminant species. We collected all samples from the same breed within each species. We used 121 X chromosomes in total: 8 (4 females) *Bison bison bison* ^188^, 16 (16 males) *Bos taurus* ^189^, 20 (10 females) *Capra hircus* ^190^, 20 (10 females) *Ovis aries* ^191^, 20 (10 females) *Bubalus bubalis* ^192^, 20 (10 females) *Bos taurus* ^193^, and 17 (11 male/3 female) *Cervus elaphus* ^194^. Variants were called using GATK ^195^ best practices with hard filters across all samples within each species: ReadPosRankSum < -8.0, MQRankSum < -12.5, MQ < 40.0, FS > 60, SOR > 3.0, QUAL < 30.0, QD < 2.0, GQ < 20, and depth of 4x. We used only biallelic sites, and we dropped sites with more than 50% of their genotypes missing. All samples had <30% missing genotypes. We calculated iHS with selscan ^86–89^ Tajima’s D (computed in 100 kb sliding window with a 20 kb step using a sample-size-corrected site-frequency spectrum ^8,85^), and saltiLASSI’s Λ statistic (101-SNP sliding window with a 51-SNP step ^90^). With iHS and Λ, we cannot mix both female and male samples because phase is unknown for female samples but implicit for male samples. For species with female samples, we used the `--unphased` flag to collapse unphased calls into multi-locus genotypes. For *Bos taurus* and *Cervus elaphus*, iHS and the Λ statistic were calculated only on the male samples, in this case the `--unphased` flag collapses the diploid X calls into phased haploid haplotypes. We did not calculate iHS and the Λ statistic on the bison samples due to the small sample size. We identified the 100-kb windows present in the chromosome-wide 1% outlier tails of each statistic and annotated protein-coding and lncRNA genes within them, based on human orthologs using GO ^196^ and KEGG ^197^.

We used the McDonald-Kreitman test ^99^ to assess adaptive protein-sequence evolution of single-copy non-PAR X-linked genes. Population SNPs from the VCFs described above were projected onto the codon alignments used for the *d_N_*/*d_S_* analyses, retaining the same alignment masks. Water buffalo was used as the outgroup for taurine cattle, indicine cattle, and bison; bison for water buffalo; goat and sheep for each other; and sheep for red deer. Nonsynonymous and synonymous polymorphisms within each species and fixed differences from the outgroup were counted using MKado v0.5.0 ^198^, which uses parsimony to minimize nonsynonymous changes when codons differ at multiple positions. Genes with at least three polymorphic sites were tested using two-sided Fisher’s exact tests, with Benjamini-Hochberg correction across tested genes within each species.

### DNA methylation

CpG methylation was obtained from ONT reads from the assemblies basecalled with a 5mC/5hmC model. Reads were aligned with DORADO v1.0.2 (https://github.com/nanoporetech/dorado) to a reference comprising all contigs other than the X and Y from the haplotype assembly with the higher contig N50, together with the X and Y chromosomes. Methylation was summarized with MODKIT v0.6.2 (https://github.com/nanoporetech/modkit). CpG methylation was defined as the fraction of valid calls classified as 5mC, retaining sites with valid coverage of at least 10. Testis methylation of three cattle individuals was obtained from PacBio HiFi reads carrying 5mC calls ^109^, which were aligned to the same cattle reference with PBMM2 v26.2.99 (https://github.com/PacificBiosciences/pbmm2) and summarized with the same MODKIT procedure. The minimum valid coverage was lowered from 10 to 3 because of low sequencing depth.

Gene-level analyses separately considered the transcription start site (TSS) +/- 500-bp core and the remaining gene body. Promoter and gene-body methylation within the same genes were compared using two-sided paired Wilcoxon tests, whereas gene-body-minus-promoter differences were compared between testis-expression groups using two-sided Wilcoxon tests. These *P* values were Benjamini–Hochberg corrected across eight and four comparisons, respectively (**Fig. S27**).

Methylation was summarized at the chromosome level (PAR, X non-PAR and Y non-PAR), at the sequence-class level (PAR, ancestral, tandem array, palindromic array, palindromes and other ampliconic), and for genes. Comparisons among PAR, non-PAR X and non-PAR Y, and among the six sequence classes were based on 10-kb bins. Methylation levels were compared using two-sided Wilcoxon tests, with

Benjamini-Hochberg correction applied separately to each set of comparisons shown in **Fig. S28**. Mean DNA methylation profiles across genes were generated with DEEPTOOLS v3.5.6 ^199^ using 3-kb flanks, gene bodies scaled to 10 kb and 50-bp bins.

### Histone modifications

We analyzed publicly available cattle fibroblast CUT&Tag data for H3K4me3, H3K9me3, and H3K27me3 ^115^ and testis ChIP-seq data for H3K4me3 and H3K27me3 ^110^. Reads were adapter-trimmed and quality-filtered with FASTPv1.3.6 ^200^ and mapped to the cattle reference used for the methylation analysis with BWA-MEM2 v2.3 ^201^. No MAPQ filter was applied, so low-MAPQ alignments from reads that could not be uniquely assigned among ampliconic copies were retained. Duplicates were not removed. Reads overlapping the TSS +/- 500-bp promoter were counted with BEDTOOLS v2.31.1 ^155^.

Testis ChIP-seq enrichment at the sex chromosomes was normalized to the corresponding input controls using autosomal mapped-read totals as library-size factors. Counts from pachytene spermatocytes and round spermatids were pooled within each histone modification and control before enrichment was calculated. Because the fibroblast IgG library was insufficient for normalization, we calculated fibroblast CUT&Tag enrichment as promoter read density relative to autosomal read density within the same library. CUT&Tag and ChIP-seq enrichment values were analyzed separately. We compared promoter histone enrichment among sequence classes using two-sided Wilcoxon tests, with Benjamini-Hochberg correction across 150 comparisons. The proportions of promoters with detectable H3K4me3 were compared between tandem arrays and ancestral regions using two-sided Fisher’s exact tests, with Benjamini-Hochberg correction across the X and Y comparisons.

### Gene expression

Public RNA-seq data included mature and immature testis samples from taurine cattle ^102^ and goat ^103^, with three individuals per species for each developmental group. Transcript abundance was estimated with SALMON v2.3.4 ^202^. In case of equally good mapping, SALMON assigned reads to transcripts based on probabilities estimated using its variational Bayesian expectation-maximization algorithm.

Expression levels were summarized as mean transcripts per million (TPM) across the three samples in each group, and genes (or gene copies) with a mean TPM ≥1 in mature testis were considered expressed. The index combined the X- and Y-linked transcripts annotated here with autosomal RefSeq transcripts from ARS-UCD2.0 for taurine cattle or ARS1.2 for goat (GCF_001704415.2), with the corresponding genomic sequences included as decoys. The index was built with `--keepDuplicates`, and reads were quantified with `--maxReadOcc 500`. Transcript estimates were summarized to genes with Tximport v1.34.0 ^203^. Differential expression was tested separately for taurine cattle and goat with DESEQ2 v1.46.0 ^204^, fitting all tissue and developmental groups of each species in a single model. We compared expression in mature vs. immature testes. We also included available liver samples (BioProject PRJNA522422, runs SRR8614444, SRR8614597 and SRR8614806) in the taurine cattle model to inform dispersion estimation, but did not include them in this comparison. For gene-expression analyses, gene copies from the same family were grouped separately using single-linkage clustering with a common distance threshold calibrated from Y-linked multi-copy families. To reduce effects of ambiguous assignment among near-identical ampliconic copies, a second analysis aggregated transcripts within these sublineages. Genes or sublineage units with

Benjamini-Hochberg adjusted *P* < 0.05 were considered differentially expressed. Reads were additionally aligned with STAR v2.7.11a ^205^ to examine splice junctions and read depth. We allowed up to 500 mapping loci, so reads originating from multicopy ampliconic families were retained. Expression distributions were compared using two-sided Wilcoxon tests. We assessed associations between expression and gene copy number, promoter DNA methylation, and promoter histone enrichment using Spearman’s rank correlations. Within each sublineage, we calculated promoter DNA methylation by summing methylated and valid CpG calls, counting overlapping regions once, and averaging across three testis samples. Histone enrichment was the median across gene promoters.

### Centromere identification

#### Repeat Gap Annotation

Gaps in the repeat track were annotated with subsat (https://github.com/gabriellehartley/subsat) using default parameters. Except for the Water Buffalo X chromosome, which was lowered to >16 kb gap length. Chromosomes X and Y for each species, as well as the chromosome size file were generated using Samtools v1.21 ^140^. The curated repeat track, gene annotation track, individual chromosome fasta files, and chromosome size file was used as input.

#### CENP-A CUT&Tag

The CUT&Tag Assay Kit (#77552) from Cell Signaling was used to identify CENPA-DNA interactions from whole blood in male specimens of Oberhasli Goat (*Capra hircus*) and Texel Sheep (*Ovis aries*). 2 mls of fresh blood was mixed with 2 mls of 2% FBS/PBS. The blood-PBS mixture was gently pipetted on top of 3 mls of ficoll-paque. This solution was centrifuged at 400 × g for 30 minutes with deceleration set to 0. The leukocyte concentrate was isolated, and cells were counted to reach 100,000 cells per condition. Cells were spun at 600 × g for 3 minutes and carried into CUT&Tag following standard protocol for cells. CENP-A antibody from GeneTex (#GTX13939). For CENP-A target, the antibody was diluted 2 uL in 50 uL following the standard cell protocol for the kit. Library preparation was done with CUT&Tag Dual Index Primers and PCR Master Mix for Illumina Systems Kit (#47415) from Cell Signaling according to manufacturers instructions. The libraries were sequenced on MiSeq i100. Read quality assessment and mapping was performed using CUT&RUN nextflow pipeline (https://zenodo.org/records/10606804). Multimapping was performed by trimming reads with TrimGalore v0.6.10 ^206^ and aligning them to respective species genome fasta files with Bowtie2 v2.5.4 ^207^ using default parameters and ‘-k 100’. Resulting bam files were sorted with Samtools v1.21 ^140^ and duplicates removed with Picard v3.1.1 (https://broadinstitute.github.io/picard). Multimapping reads were extracted from bam files, and bedgraphs were generated with Bedtools genomecov v2.31.1 ^155^ for visualization.

#### Centromere Annotation

Centromere annotation was performed by manual curation using custom repeat annotations, methylation data, and CENP-A data where available. Previously identified YHOR in Cattle ^29^ and Cattle X centromere array ^28^ were mapped against all other respective X and Y chromosomes using Minimap2 v2.28 ^152^. CUT&Tag data generated in this study were used to identify centromere regions for goat and Sheep. X and Y chromosome morphology, methylation patterns, sequence identity, and genic abundance were used primarily for identification of centromeres without CUT&Tag data or confident mapping hits with known centromere sequences. CENP-B boxes were identified with motif search in IGV v2.19.8 ^164^.

#### Monomer composition

A subset of chromosomes had distinct repeat monomers that could be quantified using SOS-DNA (https://github.com/ARChE-Team/SOS-DNA). Monomers were identified from manual curation and visualization in IGV v2.19.8 ^164^. Individual fasta files for each monomer were generated with Samtools v.1.21 ^140^ and used as input into SOS-DNA following the standard pipeline of SOSmonomers, SOSdistmat, SOSdiag, SOSgraph and SOSannotation. The output from SOSannotation was used to generate tracks resembling copy numbers using a custom script.

## CODE AVAILABILITY

The code used to generate the results presented in this study is available on GitHub (https://github.com/makovalab-psu/T2T_ruminant_XY).

## ACKNOWLEDGMENTS

K.D.M. was supported by National Institutes of Health (NIH) grants R35GM151945 and R03HG014804. Z.A.S. and T.Q.S. were supported by NIH grant R35GM146926. B.D.R. and S.E.F. were supported by U.S. Department of Agriculture Agricultural Research Service (USDA-ARS) project CRIS 8042-31000-001-000-D, and T.P.L.S. and K.L.K. by USDA-ARS project CRIS 3040-31000-104-00D. B.M.M. was supported by U.S. Department of Agriculture National Institute of Food and Agriculture grant 2021-67016-33416.

Computational resources were provided by the Roar Core Facility at The Pennsylvania State University’s Institute for Computational and Data Sciences (RRID:SCR_026424), Delta at the National Center for Supercomputing Applications, University of Illinois Urbana-Champaign (NSF award 2005572), the ACES cluster at Texas A&M High Performance Research Computing (NSF award 2112356), Expanse at the San Diego Supercomputer Center, University of California San Diego (NSF award 1928224), Jetstream2 at Indiana University (NSF award 2005506), and the Open Storage Network (OSN). Access to Delta, ACES, Expanse, Jetstream2, and OSN was provided through allocation AGR260010 from the Advanced Cyberinfrastructure Coordination Ecosystem: Services & Support (ACCESS) program, supported by NSF grants 2138259, 2138286, 2138307, 2137603, and 2138296.

## REFERENCES

1. Veyrunes, F. et al. Bird-like sex chromosomes of platypus imply recent origin of mammal sex chromosomes. Genome Res. 18, 965–973 (2008).

2. Hughes, J. F. & Page, D. C. The biology and evolution of mammalian Y chromosomes. Annu. Rev. Genet. 49, 507–527 (2015).

3. Bellott, D. W. et al. Mammalian Y chromosomes retain widely expressed dosage-sensitive regulators. Nature 508, 494–499 (2014).

4. Lahn, B. T. & Page, D. C. Four evolutionary strata on the human X chromosome. Science 286, 964–967 (1999).

5. Charlesworth, B. & Charlesworth, D. The degeneration of Y chromosomes. Philos. Trans. R. Soc. Lond. B Biol. Sci. 355, 1563–1572 (2000).

6. Makova, K. D. & Li, W.-H. Strong male-driven evolution of DNA sequences in humans and apes. Nature 416, 624–626 (2002).

7. Skaletsky, H. et al. The male-specific region of the human Y chromosome is a mosaic of discrete sequence classes. Nature 423, 825–837 (2003).

8. Makova, K. D. et al. The complete sequence and comparative analysis of ape sex chromosomes. Nature 630, 401–411 (2024).

9. Hughes, J. F. et al. Sequence analysis in Bos taurus reveals pervasiveness of X-Y arms races in mammalian lineages. Genome Res. 30, 1716–1726 (2020).

10. Soh, Y. Q. S. et al. Sequencing the mouse Y chromosome reveals convergent gene acquisition and amplification on both sex chromosomes. Cell 159, 800–813 (2014).

11. Rozen, S. et al. Abundant gene conversion between arms of palindromes in human and ape Y chromosomes. Nature 423, 873–876 (2003).

12. Warburton, P. E., Giordano, J., Cheung, F., Gelfand, Y. & Benson, G. Inverted repeat structure of the human genome: the X-chromosome contains a preponderance of large, highly homologous inverted repeats that contain testes genes. Genome Res. 14, 1861–1869 (2004).

13. Ross, M. T. et al. The DNA sequence of the human X chromosome. Nature 434, 325–337 (2005).

14. Jackson, E. K. et al. Large palindromes on the primate X Chromosome are preserved by natural selection. Genome Res. 31, 1337–1352 (2021).

15. Gläser, B. et al. Simian Y chromosomes: species-specific rearrangements of DAZ, RBM, and TSPY versus contiguity of PAR and SRY. Mamm. Genome 9, 226–231 (1998).

16. Hamilton, C. K. et al. Copy number variation of testis-specific protein, Y-encoded (TSPY) in 14 different breeds of cattle (Bos taurus). Sex Dev. 3, 205–213 (2009).

17. Vegesna, R. et al. Ampliconic genes on the great ape Y chromosomes: Rapid evolution of copy number but conservation of expression levels. Genome Biol. Evol. 12, 842–859 (2020).

18. Cechova, M. et al. Dynamic evolution of great ape Y chromosomes. Proc. Natl. Acad. Sci. U. S. A. 117, 26273–26280 (2020).

19. Yoo, D. et al. Complete sequencing of ape genomes. Nature 641, 401–418 (2025).

20. Nurk, S. et al. The complete sequence of a human genome. Science 376, 44–53 (2022).

21. Li, H. & Durbin, R. Genome assembly in the telomere-to-telomere era. Nat. Rev. Genet. 25, 658–670 (2024).

22. Miga, K. H. & Eichler, E. E. Envisioning a new era: Complete genetic information from routine, telomere-to-telomere genomes. Am. J. Hum. Genet. 110, 1832–1840 (2023).

23. Altemose, N. et al. Complete genomic and epigenetic maps of human centromeres. Science 376, eabl4178 (2022).

24. Miga, K. H. et al. Telomere-to-telomere assembly of a complete human X chromosome. Nature 585, 79–84 (2020).

25. Rhie, A. et al. The complete sequence of a human Y chromosome. Nature 621, 344–354 (2023).

26. Pal, K. et al. How and why ampliconic genes survive on the human Y chromosome. bioRxivorg 2024.04.02.587783 Preprint at 10.1101/2024.04.02.587783 (2026).

27. Luo, Y.-B. et al. Telomere-to-telomere genome assembly of a male pig provides insight into population structure and selection for body stature. Nat. Genet. 58, 195–205 (2026).

28. Pineda, P. S. et al. Insights into natural neocentromere evolution from a cattle T2T X chromosome. Nat. Commun. 16, 10745 (2025).

29. Olagunju, T. A. et al. Telomere-to-telomere assemblies of cattle and sheep Y-chromosomes uncover divergent structure and gene content. Nat. Commun. 15, 8277 (2024).

30. Wu, H. et al. Telomere-to-telomere genome assembly of a male goat reveals variants associated with cashmere traits. Nat. Commun. 15, 10041 (2024).

31. Hamilton, C. K., Verduzco-Gómez, A. R., Favetta, L. A., Blondin, P. & King, W. A. Testis-specific protein Y-encoded copy number is correlated to its expression and the field fertility of Canadian Holstein bulls. Sex Dev. 6, 231–239 (2012).

32. Chang, T.-C., Yang, Y., Retzel, E. F. & Liu, W.-S. Male-specific region of the bovine Y chromosome is gene rich with a high transcriptomic activity in testis development. Proc. Natl. Acad. Sci. U. S. A. 110, 12373–12378 (2013).

33. Yue, X.-P. et al. Copy number variations of the extensively amplified Y-linked genes, HSFY and ZNF280BY, in cattle and their association with male reproductive traits in Holstein bulls. BMC Genomics 15, 113 (2014).

34. Wu, D.-D. et al. Pervasive introgression facilitated domestication and adaptation in the Bos species complex. *Nat*. Ecol. Evol. 2, 1139–1145 (2018).

35. Chen, L. et al. Large-scale ruminant genome sequencing provides insights into their evolution and distinct traits. Science 364, eaav6202 (2019).

36. Rautiainen, M. et al. Telomere-to-telomere assembly of diploid chromosomes with Verkko. Nat. Biotechnol. 41, 1474–1482 (2023).

37. Kelley, D. R. & Salzberg, S. L. Detection and correction of false segmental duplications caused by genome mis-assembly. Genome Biol. 11, R28 (2010).

38. Ko, B. J. et al. Widespread false gene gains caused by duplication errors in genome assemblies. Genome Biol. 23, 205 (2022).

39. Rhie, A., Walenz, B. P., Koren, S. & Phillippy, A. M. Merqury: reference-free quality, completeness, and phasing assessment for genome assemblies. Genome Biol. 21, 245 (2020).

40. Stroupe, S. et al. Chromosome-level reference genome for North American bison (Bison bison) and variant database aids in identifying albino mutation. G3 (Bethesda) 13, jkad156 (2023).

41. Ananthasayanam, S. et al. First near complete haplotype phased genome assembly of River buffalo (*Bubalus bubalis*). bioRxiv Preprint at 10.1101/618785 (2019).

42. Pemberton, J. et al. The genome sequence of the red deer, Cervus elaphus Linnaeus 1758. Wellcome Open Res. 336 Preprint at 10.12688/wellcomeopenres.17493.1 (2021).

43. Bana, N. Á. et al. The red deer Cervus elaphus genome CerEla1.0: sequencing, annotating, genes, and chromosomes. Mol. Genet. Genomics 293, 665–684 (2018).

44. Oppenheimer, J. et al. A Reference Genome Assembly of American Bison, Bison bison bison. J. Hered. 112, 174–183 (2021).

45. Canavez, F. C. et al. Genome sequence and assembly of Bos indicus. J. Hered. 103, 342–348 (2012).

46. Hallast, P. et al. Population-scale Y chromosome assemblies reveal recurrent remodeling within constrained architectures. bioRxivorg Preprint at 10.64898/2026.06.03.729890 (2026).

47. You, X. et al. Author Correction: A near complete genome assembly of the East Friesian sheep genome. Sci. Data 11, 947 (2024).

48. Luo, L.-Y. et al. Telomere-to-telomere sheep genome assembly identifies variants associated with wool fineness. Nat. Genet. 57, 218–230 (2025).

49. Bergeron, L. A. et al. Evolution of the germline mutation rate across vertebrates. Nature 615, 285–291 (2023).

50. Wilson Sayres, M. A. & Makova, K. D. Genome analyses substantiate male mutation bias in many species. Bioessays 33, 938–945 (2011).

51. Laird, C. D., McConaughy, B. L. & McCarthy, B. J. Rate of fixation of nucleotide substitutions in evolution. Nature 224, 149–154 (1969).

52. Lewin, L. & Eyre-Walker, A. Estimates of the mutation rate per year can explain why the molecular clock depends on generation time. Mol. Biol. Evol. 42, msaf069 (2025).

53. Soria, C. D., Pacifici, M., Di Marco, M., Stephen, S. M. & Rondinini, C. COMBINE: a coalesced mammal database of intrinsic and extrinsic traits. Ecology 102, e03344 (2021).

54. Agarwal, I. & Przeworski, M. Signatures of replication timing, recombination, and sex in the spectrum of rare variants on the human X chromosome and autosomes. Proc. Natl. Acad. Sci. U. S. A. 116, 17916–17924 (2019).

55. Smit, A. F. A., Hubley, R. & Green, P. RepeatMasker Open-4.0. (2013).

56. Tanaka, K. et al. Characterization and chromosomal distribution of satellite DNA sequences of the water buffalo (Bubalus bubalis). J. Hered. 90, 418–422 (1999).

57. Wang, G. & Vasquez, K. M. Dynamic alternative DNA structures in biology and disease. Nat. Rev. Genet. 24, 211–234 (2023).

58. Makova, K. D., Mohanty, S., Smeds, L., Sieg, J. & Lahnsteiner, A. Unraveling non-B DNA structures in the era of telomere-to-telomere genomes. Annu. Rev. Genomics Hum. Genet. 27, 73–101 (2026).

59. Ko, B. J. & Makova, K. D. AMPLICOVER: k-mer-based annotation of sequence classes and tandem and palindromic arrays on sex chromosomes. bioRxiv Preprint at 10.64898/2026.12.21.775858 (2026).

60. Montellier, E. et al. Chromatin-to-nucleoprotamine transition is controlled by the histone H2B variant TH2B. Genes Dev. 27, 1680–1692 (2013).

61. Karlsson, M. et al. A single-cell type transcriptomics map of human tissues. Sci. Adv. 7, eabh2169 (2021).

62. Grondin, K., Papadopoulou, B. & Ouellette, M. Homologous recombination between direct repeat sequences yields P-glycoprotein containing amplicons in arsenite resistant Leishmania. Nucleic Acids Res. 21, 1895–1901 (1993).

63. Xue, Y. & Tyler-Smith, C. An exceptional gene: Evolution of the TSPY gene family in humans and other great apes. Genes (Basel) 2, 36–47 (2011).

64. Bzymek, M. & Lovett, S. T. Instability of repetitive DNA sequences: the role of replication in multiple mechanisms. Proc. Natl. Acad. Sci. U. S. A. 98, 8319–8325 (2001).

65. Iwase, M. et al. The amelogenin loci span an ancient pseudoautosomal boundary in diverse mammalian species. Proc. Natl. Acad. Sci. U. S. A. 100, 5258–5263 (2003).

66. Van Laere, A.-S., Coppieters, W. & Georges, M. Characterization of the bovine pseudoautosomal boundary: Documenting the evolutionary history of mammalian sex chromosomes. Genome Res. 18, 1884–1895 (2008).

67. Kimura, T. et al. Mouse germ cell-less as an essential component for nuclear integrity. Mol. Cell. Biol. 23, 1304–1315 (2003).

68. Li, C. et al. Human-specific gene CT47 blocks PRMT5 degradation to lead to meiosis arrest. Cell Death Discov. 8, 345 (2022).

69. Pansa, A. et al. ESX1 mRNA expression in seminal fluid is an indicator of residual spermatogenesis in non-obstructive azoospermic men. Hum. Reprod. 29, 2620–2627 (2014).

70. Mei, A. H.-C. et al. MAGE-A inhibit apoptosis and promote proliferation in multiple myeloma through regulation of BIM and p21Cip1. Oncotarget 11, 727–739 (2020).

71. Akama, K., Oka, S., Tobita, T. & Hayashi, H. The amino acid sequence of a boar transition protein 3. J. Biochem. 115, 58–65 (1994).

72. Churikov, D. et al. Novel human testis-specific histone H2B encoded by the interrupted gene on the X chromosome. Genomics 84, 745–756 (2004).

73. Katsura, Y. & Satta, Y. Evolutionary history of the cancer immunity antigen MAGE gene family. PLoS One 6, e20365 (2011).

74. Graves, J. A. & Delbridge, M. L. The X--a sexy chromosome. Bioessays 23, 1091–1094 (2001).

75. Raudsepp, T. & Chowdhary, B. P. The eutherian pseudoautosomal region. Cytogenet. Genome Res. 147, 81–94 (2015).

76. Hughes, J. F. et al. A gene deriving from the ancestral sex chromosomes was lost from the X and retained on the Y chromosome in eutherian mammals. BMC Biol. 20, 133 (2022).

77. Ma, L. et al. Identification and characterization of BEND2 as a key regulator of meiosis during mouse spermatogenesis. Sci. Adv. 8, eabn1606 (2022).

78. Bhargava, V. et al. GCNA preserves genome integrity and fertility across species. Dev. Cell 52, 38–52.e10 (2020).

79. Iwamori, T., Iwamori, N., Matsumoto, M., Ono, E. & Matzuk, M. M. Identification of KIAA1210 as a novel X-chromosome-linked protein that localizes to the acrosome and associates with the ectoplasmic specialization in testes. Biol. Reprod. 96, 469–477 (2017).

80. Wu, H.-H. & Su, B. Adaptive evolution of SCML1 in primates, a gene involved in male reproduction. BMC Evol. Biol. 8, 192 (2008).

81. Baudat, F. et al. PRDM9 is a major determinant of meiotic recombination hotspots in humans and mice. Science 327, 836–840 (2010).

82. Oliver, P. L. et al. Accelerated evolution of the Prdm9 speciation gene across diverse metazoan taxa. PLoS Genet. 5, e1000753 (2009).

83. Schwartz, J. J., Roach, D. J., Thomas, J. H. & Shendure, J. Primate evolution of the recombination regulator PRDM9. Nat. Commun. 5, 4370 (2014).

84. Tajima, F. Statistical method for testing the neutral mutation hypothesis by DNA polymorphism. Genetics 123, 585–595 (1989).

85. Szpiech, Z. A. divstats. Zenodo 10.5281/ZENODO.24692415 (2026).

86. Szpiech, Z. A. & Hernandez, R. D. selscan: an efficient multithreaded program to perform EHH-based scans for positive selection. Mol. Biol. Evol. 31, 2824–2827 (2014).

87. Szpiech, Z. A. Selscan 2.0: Scanning for sweeps in unphased data. Bioinformatics 40, btae006 (2024).

88. Rahman, A., Smith, T. Q. & Szpiech, Z. A. Fast and memory-efficient dynamic programming approach for large-scale EHH-based selection scans. Mol. Biol. Evol. 42, msaf275 (2025).

89. Rahman, A., Smith, T. Q. & Szpiech, Z. A. Selection scans and downstream analysis with selscan. Hum Popul Genet Genom 6, (2026).

90. DeGiorgio, M. & Szpiech, Z. A. A spatially aware likelihood test to detect sweeps from haplotype distributions. PLoS Genet. 18, e1010134 (2022).

91. De Gendt, K. et al. A Sertoli cell-selective knockout of the androgen receptor causes spermatogenic arrest in meiosis. Proc. Natl. Acad. Sci. U. S. A. 101, 1327–1332 (2004).

92. Willems, A. et al. Selective ablation of the androgen receptor in mouse sertoli cells affects sertoli cell maturation, barrier formation and cytoskeletal development. PLoS One 5, e14168 (2010).

93. Saburi, S. et al. The trophinin gene encodes a novel group of MAGE proteins, magphinins, and regulates cell proliferation during gametogenesis in the mouse. J. Biol. Chem. 276, 49378–49389 (2001).

94. Park, S. K. et al. Enhancement of mouse sperm motility by trophinin-binding peptide. Reprod. Biol. Endocrinol. 10, 101 (2012).

95. Cano-Gauci, D. F. et al. Glypican-3-deficient mice exhibit developmental overgrowth and some of the abnormalities typical of Simpson-Golabi-Behmel syndrome. J. Cell Biol. 146, 255–264 (1999).

96. Pilia, G. et al. Mutations in GPC3, a glypican gene, cause the Simpson-Golabi-Behmel overgrowth syndrome. Nat. Genet. 12, 241–247 (1996).

97. Hess, H., Heid, H. & Franke, W. W. Molecular characterization of mammalian cylicin, a basic protein of the sperm head cytoskeleton. J. Cell Biol. 122, 1043–1052 (1993).

98. Jin, H.-J. et al. Disruption in CYLC1 leads to acrosome detachment, sperm head deformity, and male in/subfertility in humans and mice. Elife 13, RP95054 (2024).

99. McDonald, J. H. & Kreitman, M. Adaptive protein evolution at the Adh locus in Drosophila. Nature 351, 652–654 (1991).

100. Miki, K. et al. Targeted disruption of the Akap4 gene causes defects in sperm flagellum and motility. Dev. Biol. 248, 331–342 (2002).

101. Liu, C. et al. Deleterious variants in X-linked CFAP47 induce asthenoteratozoospermia and primary male infertility. Am. J. Hum. Genet. 108, 309–323 (2021).

102. Gao, Y. et al. Analysis of long non-coding RNA and mRNA expression profiling in immature and mature bovine (Bos taurus) testes. Front. Genet. 10, 646 (2019).

103. Zou, Y. et al. Transcriptomic analysis of the developing testis and spermatogenesis in Qianbei Ma goats. Genes (Basel) 14, 1334 (2023).

104. Yan, T. et al. Single-cell analysis of fetal testis reveals dysfunction of human Leydig cells in Klinefelter syndrome. J. Clin. Invest. 136, (2026).

105. Olesen, C., Larsen, N. J., Byskov, A. G., Harboe, T. L. & Tommerup, N. Human FATE is a novel X-linked gene expressed in fetal and adult testis. Mol. Cell. Endocrinol. 184, 25–32 (2001).

106. Ditton, H. J., Zimmer, J., Kamp, C., Rajpert-De Meyts, E. & Vogt, P. H. The AZFa gene DBY (DDX3Y) is widely transcribed but the protein is limited to the male germ cells by translation control. Hum. Mol. Genet. 13, 2333–2341 (2004).

107. Zhang, M. et al. Eif2s3y promotes the proliferation of spermatogonial stem cells by activating ERK signaling. Stem Cells Int. 2021, 6668658 (2021).

108. Akama, K. et al. Interaction of nucleosome core DNA with transition proteins 1 and 3 from boar late spermatid nuclei. J. Biochem. 119, 448–455 (1996).

109. Mapel, X. M., Leonard, A. S. & Pausch, H. Molecular QTL are enriched for structural variants in a cattle long-read cohort. *Commun*. Biol. 9, (2026).

110. Lesch, B. J., Silber, S. J., McCarrey, J. R. & Page, D. C. Parallel evolution of male germline epigenetic poising and somatic development in animals. Nat. Genet. 48, 888–894 (2016).

111. Ball, M. P. et al. Targeted and genome-scale strategies reveal gene-body methylation signatures in human cells. Nat. Biotechnol. 27, 361–368 (2009).

112. Barski, A. et al. High-resolution profiling of histone methylations in the human genome. Cell 129, 823–837 (2007).

113. Son, D. R. et al. Whole-genome DNA methylomes of tree shrew brains reveal conserved and divergent roles of DNA methylation on sex chromosome regulation. BMC Biol. 22, 277 (2024).

114. Mueller, J. L. et al. Independent specialization of the human and mouse X chromosomes for the male germ line. Nat. Genet. 45, 1083–1087 (2013).

115. Navarro, M., Halstead, M. M., Rincon, G., Mutto, A. A. & Ross, P. J. bESC from cloned embryos do not retain transcriptomic or epigenetic memory from somatic donor cells. Reproduction 164, 243–257 (2022).

116. Vozdova, M. et al. Sequence analysis and FISH mapping of four satellite DNA families among Cervidae. Genes (Basel) 11, E584 (2020).

117. Gershman, A. et al. Epigenetic patterns in a complete human genome. Science 376, eabj5089 (2022).

118. Logsdon, G. A. et al. The structure, function and evolution of a complete human chromosome 8. Nature 593, 101–107 (2021).

119. Mueller, J. L. et al. The mouse X chromosome is enriched for multicopy testis genes showing postmeiotic expression. Nat. Genet. 40, 794–799 (2008).

120. Smith, G. P. Evolution of repeated DNA sequences by unequal crossover. Science 191, 528–535 (1976).

121. Benovoy, D. & Drouin, G. Ectopic gene conversions in the human genome. Genomics 93, 27–32 (2009).

122. Bonito, M. et al. Disclosing complex mutational dynamics at a Y chromosome palindrome evolving through intra- and inter-chromosomal gene conversion. Hum. Mol. Genet. 32, 65–78 (2023).

123. Naqvi, S., Bellott, D. W., Lin, K. S. & Page, D. C. Conserved microRNA targeting reveals preexisting gene dosage sensitivities that shaped amniote sex chromosome evolution. Genome Res. 28, 474–483 (2018).

124. Vegesna, R., Tomaszkiewicz, M., Medvedev, P. & Makova, K. D. Dosage regulation, and variation in gene expression and copy number of human Y chromosome ampliconic genes. PLoS Genet. 15, e1008369 (2019).

125. Chen, Z. et al. Microinjection of antisense oligonucleotides into living mouse testis enables lncRNA function study. Cell Biosci. 11, 213 (2021).

126. Vogel, T. et al. Organization and expression of bovine TSPY. Mamm. Genome 8, 491–496 (1997).

127. Honecker, F. et al. Pathobiological implications of the expression of markers of testicular carcinoma in situ by fetal germ cells. J. Pathol. 203, 849–857 (2004).

128. Wang, X. et al. Telomere-to-telomere cattle genome assembly reveals novel introgressions and selection signatures associated with adaptation and energy metabolism. Research Square Preprint at 10.21203/rs.3.rs-7664711/v1 (2025).

129. Cocquet, J. et al. A genetic basis for a postmeiotic X versus Y chromosome intragenomic conflict in the mouse. PLoS Genet. 8, e1002900 (2012).

130. Chen, Z.-H. et al. Contrasting patterns of genomic diversity reveal accelerated genetic drift but reduced directional selection on X-chromosome in wild and domestic sheep species. Genome Biol. Evol. 10, 1282–1297 (2018).

131. Shihabi, M. et al. Identification of selection signals on the X-chromosome in East Adriatic sheep: A new complementary approach. Front. Genet. 13, 887582 (2022).

132. Papanikos, F. et al. The enigmatic meiotic dense body and its newly discovered component, SCML1, are dispensable for fertility and gametogenesis in mice. Chromosoma 126, 399–415 (2017).

133. Meisel, R. P. & Connallon, T. The faster-X effect: integrating theory and data. Trends Genet. 29, 537–544 (2013).

134. Rho, N.-Y., Mogas, T., King, W. A. & Favetta, L. A. Testis-specific protein Y-encoded (TSPY) is required for male early embryo development in Bos taurus. Int. J. Mol. Sci. 24, 3349 (2023).

135. Turner, J. M. A. Meiotic sex chromosome inactivation. Development 134, 1823–1831 (2007).

136. Altemose, N. et al. DiMeLo-seq: a long-read, single-molecule method for mapping protein-DNA interactions genome wide. Nat. Methods 19, 711–723 (2022).

137. Stanojević, D., Lin, D., Nurk, S., de Sessions, P. F. & Šikić, M. Telomere-to-telomere assembly using HERRO-corrected Nanopore Simplex reads. Nature 655, 158–165 (2026).

138. Rautiainen, M. & Marschall, T. GraphAligner: rapid and versatile sequence-to-graph alignment. Genome Biol. 21, 253 (2020).

139. Jain, C., Rhie, A., Hansen, N. F., Koren, S. & Phillippy, A. M. Long-read mapping to repetitive reference sequences using Winnowmap2. Nat. Methods 19, 705–710 (2022).

140. Danecek, P. et al. Twelve years of SAMtools and BCFtools. Gigascience 10, giab008 (2021).

141. Tarasov, A., Vilella, A. J., Cuppen, E., Nijman, I. J. & Prins, P. Sambamba: fast processing of NGS alignment formats. Bioinformatics 31, 2032–2034 (2015).

142. Gao, S. et al. A global view of human centromere variation and evolution. Nature https://doi.org/10.1038/s41586-026-10841-9 (2026) doi:10.1038/s41586-026-10841-9.

143. Vollger, M. R. et al. Long-read sequence and assembly of segmental duplications. Nat. Methods 16, 88–94 (2019).

144. Asri, M. et al. Evaluating genome assemblies with HMM-Flagger. bioRxivorg Preprint at 10.64898/2026.02.27.708355 (2026).

145. Tomaszkiewicz, M. et al. A time- and cost-effective strategy to sequence mammalian Y Chromosomes: an application to the de novo assembly of gorilla Y. Genome Res. 26, 530–540 (2016).

146. SantaLucia, J., Jr. A unified view of polymer, dumbbell, and oligonucleotide DNA nearest-neighbor thermodynamics. Proc. Natl. Acad. Sci. U. S. A. 95, 1460–1465 (1998).

147. Rice, P., Longden, I. & Bleasby, A. EMBOSS: The European molecular biology open software suite. Trends Genet. 16, 276–277 (2000).

148. Armstrong, J. et al. Progressive Cactus is a multiple-genome aligner for the thousand-genome era. Nature 587, 246–251 (2020).

149. Katz, L. S. et al. Mashtree: a rapid comparison of whole genome sequence files. J. Open Source Softw. 4, 1762 (2019).

150. Fiddes, I. T. et al. Comparative Annotation Toolkit (CAT)-simultaneous clade and personal genome annotation. Genome Res. 28, 1029–1038 (2018).

151. Hickey, G., Paten, B., Earl, D., Zerbino, D. & Haussler, D. HAL: a hierarchical format for storing and analyzing multiple genome alignments. Bioinformatics 29, 1341–1342 (2013).

152. Li, H. Minimap2: pairwise alignment for nucleotide sequences. Bioinformatics 34, 3094–3100 (2018).

153. Shumate, A. & Salzberg, S. L. Liftoff: accurate mapping of gene annotations. Bioinformatics 37, 1639–1643 (2021).

154. Pertea, G. & Pertea, M. GFF utilities: GffRead and GffCompare. F1000Res. 9, 304 (2020).

155. Quinlan, A. R. & Hall, I. M. BEDTools: a flexible suite of utilities for comparing genomic features. Bioinformatics 26, 841–842 (2010).

156. Flynn, J. M. et al. RepeatModeler2 for automated genomic discovery of transposable element families. Proc. Natl. Acad. Sci. U. S. A. 117, 9451–9457 (2020).

157. Smeds, L. et al. Non-canonical DNA in bird telomere-to-telomere genomes. bioRxivorg Preprint at 10.1101/2025.10.17.683159 (2025).

158. Mohanty, S. K., Chiaromonte, F. & Makova, K. D. Evolutionary dynamics of predicted G-quadruplexes in human and other great apes. Genome Biol. 26, 161 (2025).

159. Petrovič, M., et al. Z-DNA Hunter tool for straightforward detection of Z-DNA forming regions and a case study in Drosophila. NAR Genom. Bioinform. 7, lqaf166 (2025).

160. Cer, R. Z. et al. Non-B DB v2.0: a database of predicted non-B DNA-forming motifs and its associated tools. Nucleic Acids Res. 41, D94–D100 (2013).

161. Harris, R. S. Improved pairwise alignment of genomic DNA. (The Pennsylvania State University, 2007).

162. Frith, M. C. & Kawaguchi, R. Split-alignment of genomes finds orthologies more accurately. Genome Biol. 16, 106 (2015).

163. Gulhan, A. B. et al. KegAlign: optimizing pairwise alignments with diagonal partitioning. Genome Biol. 26, 389 (2025).

164. Robinson, J. T. et al. Integrative genomics viewer. Nat. Biotechnol. 29, 24–26 (2011).

165. Jain, C., Koren, S., Dilthey, A., Phillippy, A. M. & Aluru, S. A fast adaptive algorithm for computing whole-genome homology maps. Bioinformatics 34, i748–i756 (2018).

166. Sweeten, A. P., Schatz, M. C. & Phillippy, A. M. ModDotPlot-rapid and interactive visualization of tandem repeats. Bioinformatics 40, btae493 (2024).

167. Wong, T. K. F. et al. IQ-TREE 3: phylogenomic inference software using complex evolutionary models. Mol. Biol. Evol. 43, msag117 (2026).

168. Kalyaanamoorthy, S., Minh, B. Q., Wong, T. K. F., von Haeseler, A. & Jermiin, L. S. ModelFinder: fast model selection for accurate phylogenetic estimates. Nat. Methods 14, 587–589 (2017).

169. Hoang, D. T., Chernomor, O., von Haeseler, A., Minh, B. Q. & Vinh, L. S. UFBoot2: Improving the ultrafast bootstrap approximation. Mol. Biol. Evol. 35, 518–522 (2018).

170. Earl, D. et al. Alignathon: a competitive assessment of whole-genome alignment methods. Genome Res. 24, 2077–2089 (2014).

171. Hubisz, M. J., Pollard, K. S. & Siepel, A. PHAST and RPHAST: phylogenetic analysis with space/time models. Brief. Bioinform. 12, 41–51 (2011).

172. Yang, Z., Goldman, N. & Friday, A. Comparison of models for nucleotide substitution used in maximum-likelihood phylogenetic estimation. Mol. Biol. Evol. 11, 316–324 (1994).

173. Moorjani, P., Amorim, C. E. G., Arndt, P. F. & Przeworski, M. Variation in the molecular clock of primates. Proc. Natl. Acad. Sci. U. S. A. 113, 10607–10612 (2016).

174. Miyata, T., Hayashida, H., Kuma, K., Mitsuyasu, K. & Yasunaga, T. Male-driven molecular evolution: a model and nucleotide sequence analysis. Cold Spring Harb. Symp. Quant. Biol. 52, 863–867 (1987).

175. Katoh, K. & Standley, D. M. MAFFT multiple sequence alignment software version 7: improvements in performance and usability. Mol. Biol. Evol. 30, 772–780 (2013).

176. Paradis, E. & Schliep, K. ape 5.0: an environment for modern phylogenetics and evolutionary analyses in R. Bioinformatics 35, 526–528 (2019).

177. Paradis, E. pegas: an R package for population genetics with an integrated-modular approach. Bioinformatics 26, 419–420 (2010).

178. Minkin, I. & Medvedev, P. Scalable multiple whole-genome alignment and locally collinear block construction with SibeliaZ. Nat. Commun. 11, 6327 (2020).

179. Kolmogorov, M. et al. Chromosome assembly of large and complex genomes using multiple references. Genome Res. 28, 1720–1732 (2018).

180. Camacho, C. et al. BLAST+: architecture and applications. BMC Bioinformatics 10, 421 (2009).

181. Li, H. Protein-to-genome alignment with miniprot. Bioinformatics 39, btad014 (2023).

182. Johnston, C. M., Shimeld, S. M. & Sharpe, P. T. Molecular evolution of the ZFY and ZNF6 gene families. Mol. Biol. Evol. 15, 129–137 (1998).

183. Ranwez, V., Douzery, E. J. P., Cambon, C., Chantret, N. & Delsuc, F. MACSE v2: Toolkit for the alignment of Coding Sequences accounting for frameshifts and stop codons. Mol. Biol. Evol. 35, 2582–2584 (2018).

184. Di Franco, A., Poujol, R., Baurain, D. & Philippe, H. Evaluating the usefulness of alignment filtering methods to reduce the impact of errors on evolutionary inferences. BMC Evol. Biol. 19, 21 (2019).

185. Kosakovsky Pond, S. L., et al. HyPhy 2.5-A customizable platform for evolutionary hypothesis testing using PHYlogenies. Mol. Biol. Evol. 37, 295–299 (2020).

186. Muse, S. V. & Gaut, B. S. A likelihood approach for comparing synonymous and nonsynonymous nucleotide substitution rates, with application to the chloroplast genome. Mol. Biol. Evol. 11, 715–724 (1994).

187. Wang, H. & Song, M. Ckmeans.1d.Dp: Optimal k-means clustering in one dimension by dynamic programming. R J. 3, 29–33 (2011).

188. Yang, T., Miller, M., Forgacs, D., Derr, J. & Stothard, P. Development of SNP-based genomic tools for the Canadian bison industry: Parentage verification and subspecies composition. Front. Genet. 11, 585999 (2020).

189. Stothard, P. et al. A large and diverse collection of bovine genome sequences from the Canadian Cattle Genome Project. Gigascience 4, 49 (2015).

190. Signer-Hasler, H. et al. Runs of homozygosity in Swiss goats reveal genetic changes associated with domestication and modern selection. Genet. Sel. Evol. 54, 6 (2022).

191. Li, X. et al. Whole-genome resequencing of wild and domestic sheep identifies genes associated with morphological and agronomic traits. Nat. Commun. 11, 2815 (2020).

192. Dhakal, A. et al. Whole-genome sequencing reveals genetic structure and adaptive genes in Nepalese buffalo breeds. BMC Genomics 25, 1082 (2024).

193. Kim, K. et al. The mosaic genome of indigenous African cattle as a unique genetic resource for African pastoralism. Nat. Genet. 52, 1099–1110 (2020).

194. de Jong, M. J. et al. Red Deer resequencing reveals the importance of sex chromosomes for reconstructing late Quaternary events. Mol. Biol. Evol. 42, msaf031 (2025).

195. McKenna, A. et al. The Genome Analysis Toolkit: a MapReduce framework for analyzing next-generation DNA sequencing data. Genome Res. 20, 1297–1303 (2010).

196. Gene Ontology Consortium. The Gene Ontology knowledgebase in 2026. Nucleic Acids Res. 54, D1779–D1792 (2026).

197. Kanehisa, M., Furumichi, M., Sato, Y., Matsuura, Y. & Ishiguro-Watanabe, M. KEGG: biological systems database as a model of the real world. Nucleic Acids Res. 53, D672–D677 (2025).

198. Rivera-Colón, A. G., Rehmann, C. T. & Kern, A. D. MKado: a toolkit for McDonald-Kreitman tests of natural selection. G3 (Bethesda) 16, jkag142 (2026).

199. Ramírez, F. et al. deepTools2: a next generation web server for deep-sequencing data analysis. Nucleic Acids Res. 44, W160–5 (2016).

200. Chen, S. fastp 1.0: An ultra-fast all-round tool for FASTQ data quality control and preprocessing. Imeta 4, e70078 (2025).

201. Vasimuddin, M., Misra, S., Li, H. & Aluru, S. Efficient architecture-aware acceleration of BWA-MEM for multicore systems. in 2019 IEEE International Parallel and Distributed Processing Symposium (IPDPS) (IEEE, 2019). doi:10.1109/ipdps.2019.00041.

202. Patro, R., Duggal, G., Love, M. I., Irizarry, R. A. & Kingsford, C. Salmon provides fast and bias-aware quantification of transcript expression. Nat. Methods 14, 417–419 (2017).

203. Soneson, C., Love, M. I. & Robinson, M. D. Differential analyses for RNA-seq: transcript-level estimates improve gene-level inferences. F1000Res. 4, 1521 (2015).

204. Love, M. I., Huber, W. & Anders, S. Moderated estimation of fold change and dispersion for RNA-seq data with DESeq2. Genome Biol. 15, 550 (2014).

205. Dobin, A. et al. STAR: ultrafast universal RNA-seq aligner. Bioinformatics 29, 15–21 (2013).

206. Krueger, F., et al. FelixKrueger/TrimGalore: v0.6.10 - add default decompression path. Zenodo 10.5281/ZENODO.7598955 (2023).

207. Langmead, B. & Salzberg, S. L. Fast gapped-read alignment with Bowtie 2. Nat. Methods 9, 357–359 (2012).

