## Supplemental Information for "Telomere-to-telomere assemblies of ruminant sex chromosomes uncover dynamic evolution of Y ampliconic regions"

### Table of contents



| | |
|---|---|
| **Table of contents** | **1** |
| **SUPPLEMENTARY FIGURES** | **3** |
| Fig. S1. IGV snapshots of assembly-support tracks across the X chromosome (upper) and Y chromosome (lower) in seven ruminant species. | 3 |
| Fig. S2. Pairwise alignment dotplots between sex chromosomes in seven species. | 10 |
| Fig. S3. Pairwise alignment coverage of X and Y chromosomes across seven ruminant species. | 13 |
| Fig. S4. Proportions of six substitution types on the X and Y chromosomes. | 13 |
| Fig. S5. Distribution and enrichment of non-B DNA motifs on ruminant sex chromosomes. | 14 |
| Fig. S6. Repeat proportion by sequence classes. | 16 |
| Fig. S7. Correlations between physical distance and sequence divergence among tandem array units and palindrome arms on the Y chromosome. | 17 |
| Fig. S8. Haplotype networks and pairwise sequence divergence of TSPY1 tandem array units. | 19 |
| Fig. S9. Structure and sequence similarity of palindrome arms in Y-chromosome palindromic arrays. | 21 |
| Fig. S10. Pairwise alignment coverage and nucleotide identity among palindrome arms, ancestral regions, and PARs in seven ruminant species. | 24 |
| Fig. S11. Pairwise alignments between Y-linked palindrome arms and Y-ancestral regions in bovines. | 25 |
| Fig. S12. Pairwise alignments of palindrome arms and phylogeny of Y-linked arms in seven ruminant species. | 27 |
| Fig. S13. Phylogeny-guided reconstruction of ancestral Y-linked palindrome-arm organization. | 32 |
| Fig. S14. Pairwise divergence among TSPY1 and HSFY anchor loci in cattle and bison. | 34 |
| Fig. S15. Maximum-likelihood phylogenies of TSPY1 and HSFY anchor loci in cattle and bison. | 36 |
| Fig. S16. Copy numbers and densities of protein-coding genes and pseudogenes across sex-chromosome sequence classes. | 37 |
| Fig. S17. Evolutionary strata and chromosomal distribution of Y-linked gametologs. | 39 |
| Fig. S18. Maximum-likelihood phylogenies of X-linked multicopy gene families. | 41 |
| Fig. S19. Distribution, phylogenetic relationships and exon structure of Y-transposed TSPY and HSFY sequences on ruminant X chromosomes. | 46 |
| Fig. S20. Maximum-likelihood phylogeny of ruminant TSPY1 copies across Y-chromosome sequence classes. | 48 |
| Fig. S21. Phylogeny of Y-linked TSPY1 copies in taurine cattle, indicine cattle, and bison based on gene-body sequences. | 50 |
| Fig. S22. Maximum-likelihood phylogenies of Y-linked multicopy gene families. | 51 |
| Fig. S23. Selection operating on X- and Y-linked gametologs. | 58 |

| | |
|---|---|
| Fig. S24. Recurrent candidate X-linked genes—i.e., genes identified as candidates by multiple selection statistics or/and across multiple species. | 59 |
| Fig. S25. Expression of single-copy genes and multi-copy families in mature testis in taurine cattle and goat. | 60 |
| Fig. S26. Correlations between testis gene expression and promoter epigenetic marks in taurine cattle. | 62 |
| Fig. S27. Gene-body and promoter DNA methylation differences in blood and testis. | 65 |
| Fig. S28. DNA methylation across ruminant sex chromosomes and sequence classes. | 67 |
| Fig. S29. Mean DNA methylation profiles across genes in testis and somatic tissues | 69 |
| Fig. S30. Histone methylation at gene promoters across sex-chromosome sequence classes. | 70 |
| Fig. S31. Structural differences between palindrome arms carrying distinct TSPY1 anchor lineages in cattle and bison | 71 |
| **SUPPLEMENTARY NOTES** | **74** |
| Note S1. Manual resolution of assembly issues on the water buffalo X chromosome | 74 |
| Note S2. Potential under-annotation of the LOC132344368 lncRNA family in red deer | 75 |
| Note S3. PAR boundary genes | 75 |
| Note S4. Synonymous-site saturation between SOX3 and SRY | 75 |
| Note S5. Additional selection analyses of PRSSLY and PRDM7/PRDM9-like genes | 76 |
| Note S6. Promoter and gene-body DNA methylation in taurine cattle testis and blood. | 76 |
| Note S7. Alignment of HSFY copies for phylogenetic analysis | 77 |
| Note S8. Splice junction in a pseudogenized TSPY1 copy | 80 |
| **REFERENCES** | **81** |

### SUPPLEMENTARY FIGURES

**Fig. S1. IGV snapshots of assembly-support tracks across the X chromosome (upper) and Y chromosome (lower) in seven ruminant species.**
Tracks are shown, from top to bottom, as HiFi sequencing depth, ONT sequencing depth, NucFreq, HmmFlagger annotation, GC content, and GA-TC dinucleotide content. HiFi and ONT sequencing-depth tracks are shown on a 0–100× scale, whereas GC and GA-TC content are shown on a 0–100% scale. Sequencing reads of each individual were mapped to the diploid assembly containing both autosomes and sex chromosomes. **a**, taurine cattle. **b**, indicine cattle. **c**, bison. **d**, water buffalo. **e**, sheep. **f**, goat. **g**, red deer.

**a**

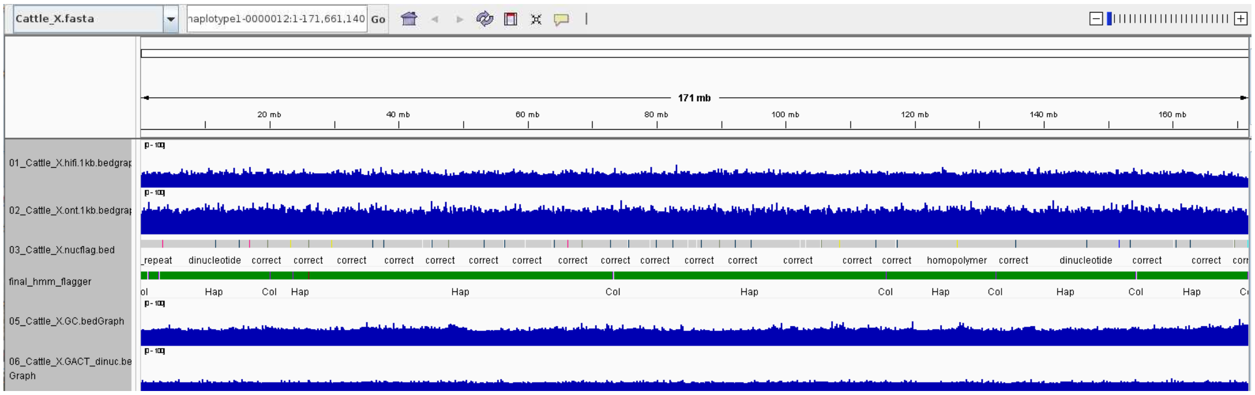


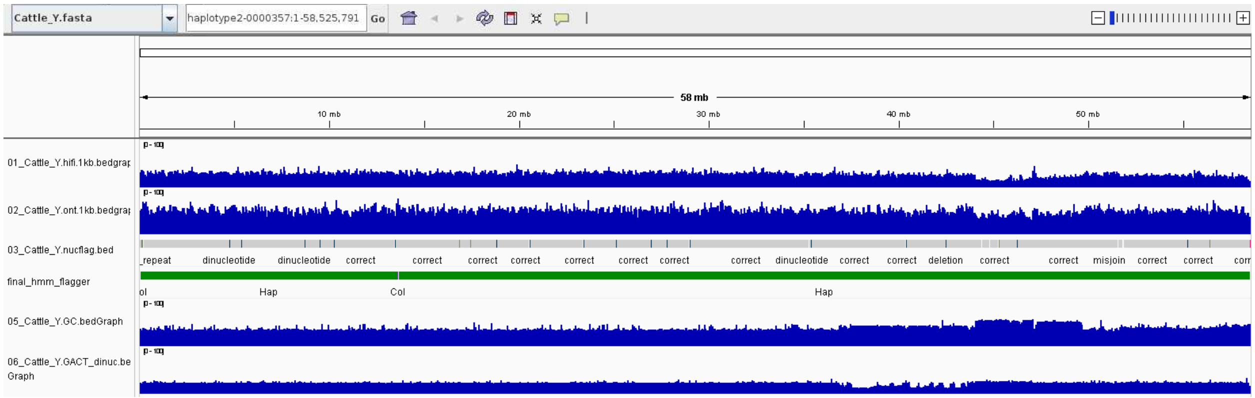

**b**

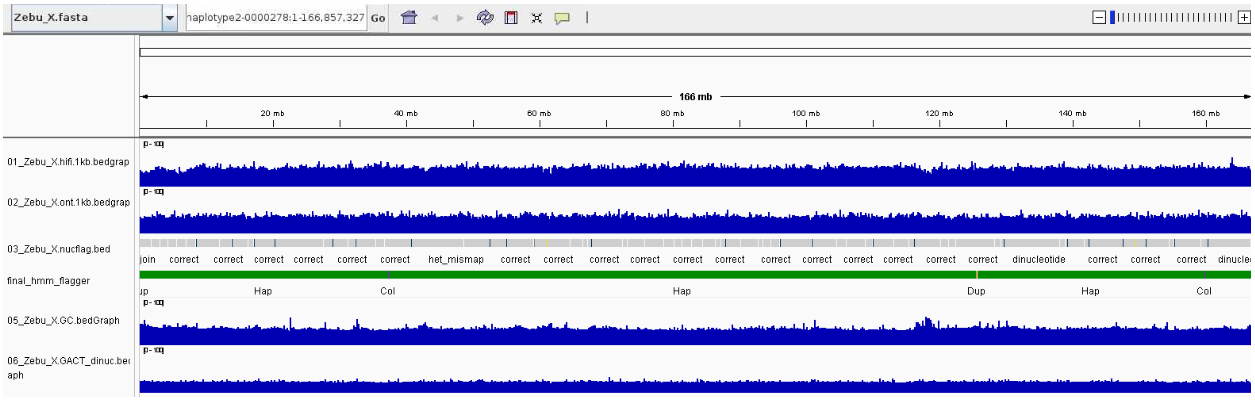

Zebu_X.fasta
haplotype2-0000278:1-166,857,327
Go
166 mb
20 mb
40 mb
60 mb
80 mb
100 mb
120 mb
140 mb
160 mb
01_Zebu_X.hifi.1kb.bedgrap
[0 - 100]
02_Zebu_X.ont.1kb.bedgrap
[0 - 100]
03_Zebu_X.nucflag.bed
join correct correct correct correct correct correct het_mismap correct correct correct correct correct correct correct correct correct correct correct correct dinucleotide correct correct correct dinucle
final_hmm_flagger
up Hap Col Hap Dup Hap Col
05_Zebu_X.GC.bedGraph
[0 - 100]
06_Zebu_X.GACT_dinuc.bedgraph
[0 - 100]


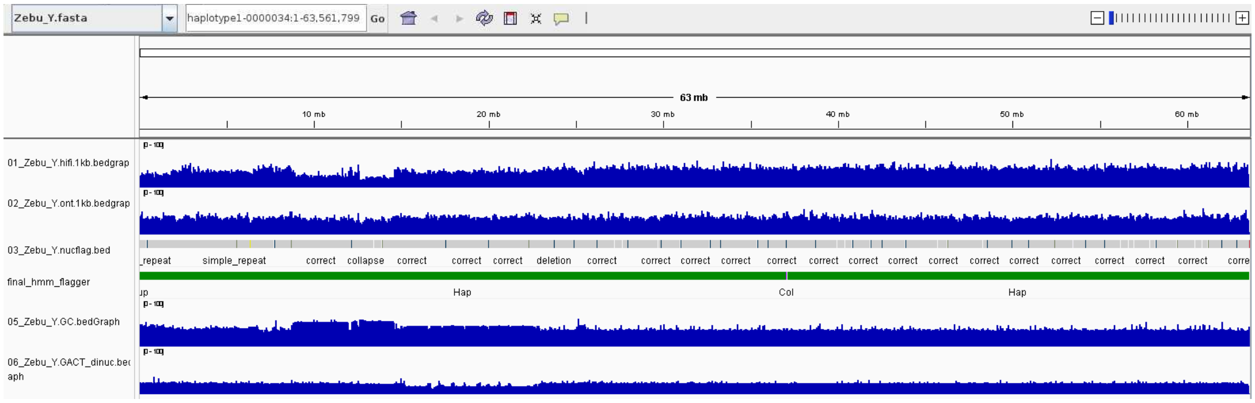

Zebu_Y.fasta
haplotype1-0000034:1-63,561,799
Go
63 mb
10 mb
20 mb
30 mb
40 mb
50 mb
60 mb
01_Zebu_Y.hifi.1kb.bedgrap
[0 - 100]
02_Zebu_Y.ont.1kb.bedgrap
[0 - 100]
03_Zebu_Y.nucflag.bed
_repeat simple_repeat correct collapse correct correct correct deletion correct correct correct correct correct correct correct correct correct correct correct correct correct correct correct corre
final_hmm_flagger
up Hap Col Hap
05_Zebu_Y.GC.bedGraph
[0 - 100]
06_Zebu_Y.GACT_dinuc.bedgraph
[0 - 100]

**c**

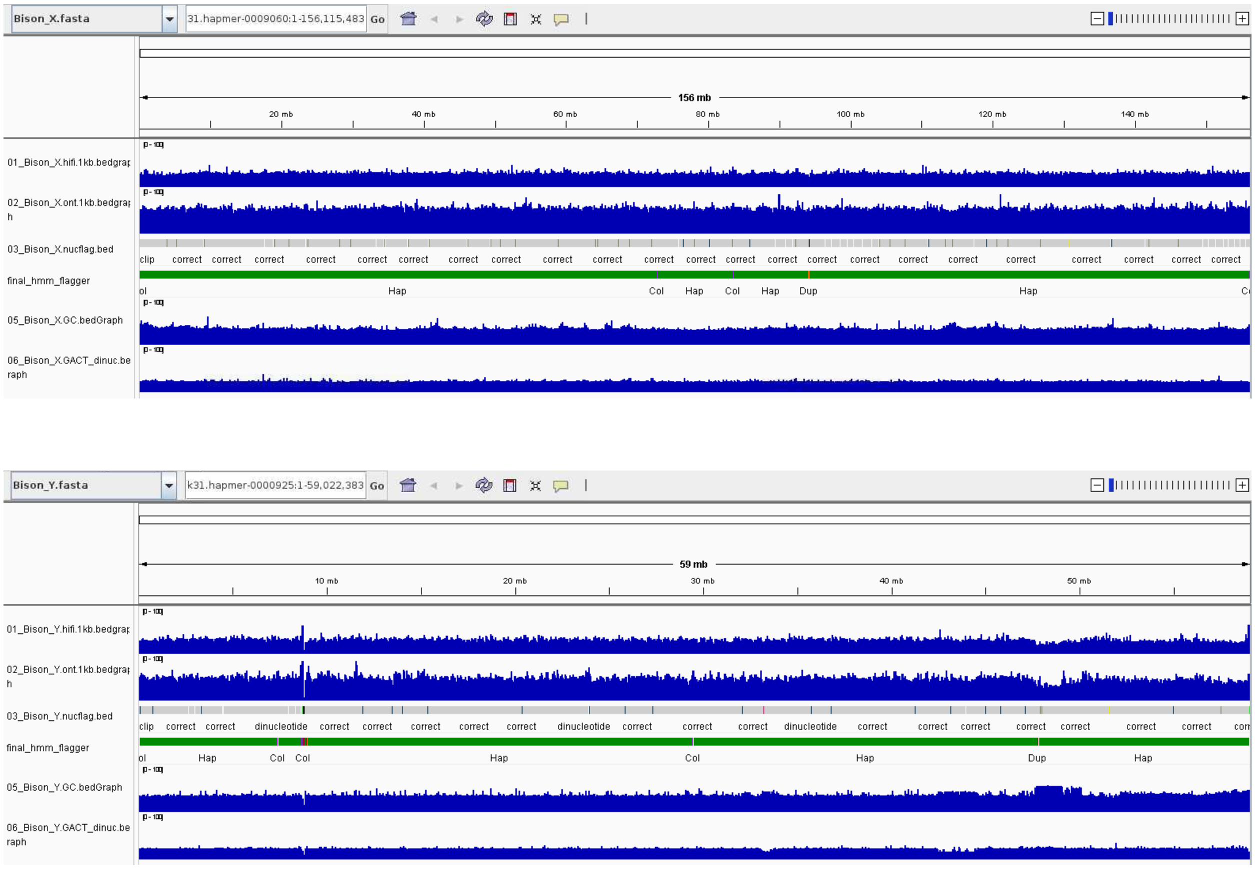

Bison_X.fasta
31.hapmer-0009060:1-156,115,483
Go
156 mb
20 mb
40 mb
60 mb
80 mb
100 mb
120 mb
140 mb
01_Bison_X.hifi.1kb.bedgrap
02_Bison_X.ont.1kb.bedgraph
03_Bison_X.nucflag.bed
clip correct correct correct correct correct correct correct correct correct correct correct correct correct correct correct correct correct correct correct correct correct correct correct
final_hmm_flagger
Hap Col Hap Col Hap Dup Hap
05_Bison_X.GC.bedGraph
06_Bison_X.GACT_dinuc.be
raph
Bison_Y.fasta
k31.hapmer-0000925:1-59,022,383
Go
59 mb
10 mb
20 mb
30 mb
40 mb
50 mb
01_Bison_Y.hifi.1kb.bedgrap
02_Bison_Y.ont.1kb.bedgraph
03_Bison_Y.nucflag.bed
clip correct correct dinucleotide correct correct correct correct correct dinucleotide correct correct correct dinucleotide correct correct correct correct correct correct correct
final_hmm_flagger
Hap Col Col Hap Col Hap Dup Hap
05_Bison_Y.GC.bedGraph
06_Bison_Y.GACT_dinuc.be
raph

**d**

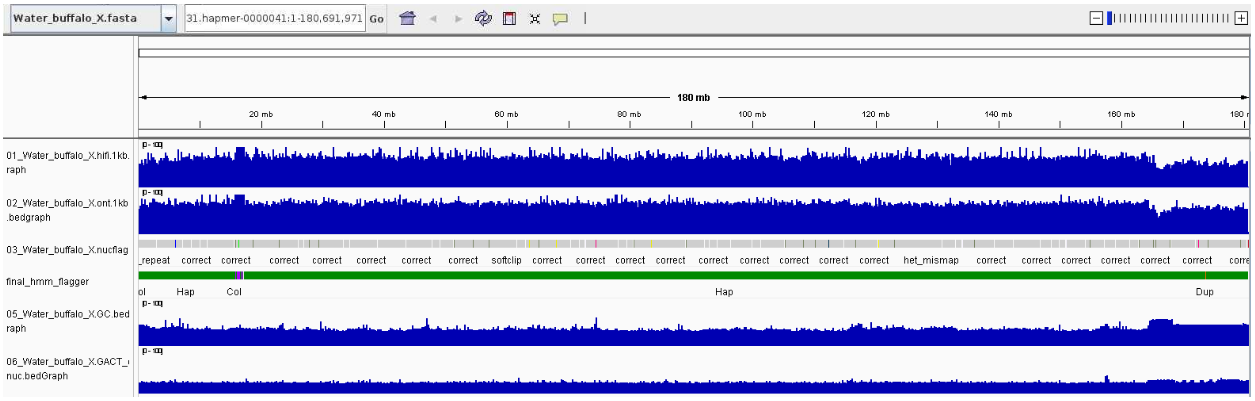

Water_buffalo_X.fasta
31.hapmer-0000041:1-180,691,971
Go
180 mb
20 mb
40 mb
60 mb
80 mb
100 mb
120 mb
140 mb
160 mb
180
01_Water_buffalo_X.hifi.1kb.
raph
02_Water_buffalo_X.ont.1kb
.bedgraph
03_Water_buffalo_X.nucflag
_repeat correct correct correct correct correct correct correct softclip correct correct correct correct correct correct correct correct correct het_mismap correct correct correct correct correct correct corre
final_hmm_flagger
ol Hap Col Hap Dup
05_Water_buffalo_X.GC.bed
raph
06_Water_buffalo_X.GACT_
nuc.bedGraph


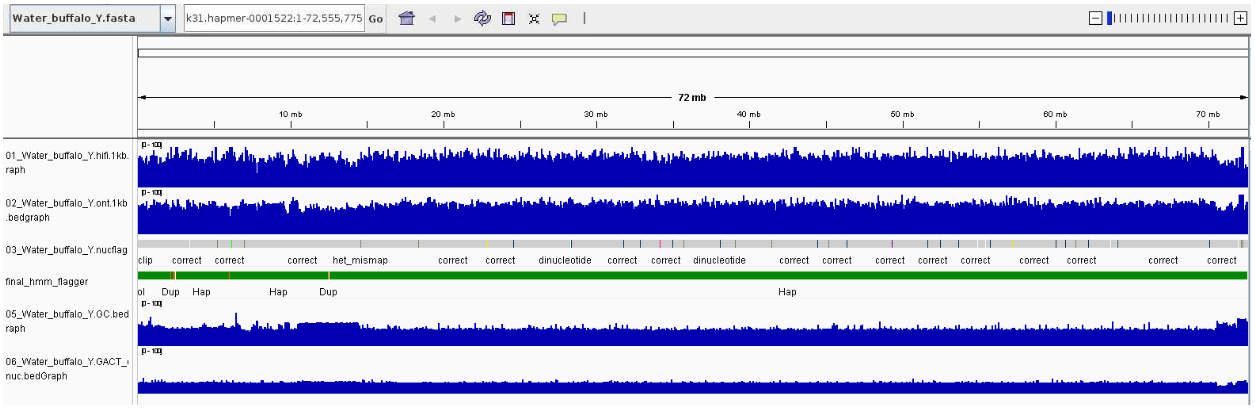

Water_buffalo_Y.fasta
k31.hapmer-0001522:1-72,555,775
Go
72 mb
10 mb
20 mb
30 mb
40 mb
50 mb
60 mb
70 mb
01_Water_buffalo_Y.hifi.1kb.
raph
02_Water_buffalo_Y.ont.1kb
.bedgraph
03_Water_buffalo_Y.nucflag
clip correct correct correct het_mismap correct correct dinucleotide correct correct dinucleotide correct correct correct correct correct correct correct correct correct
final_hmm_flagger
ol Dup Hap Hap Dup Hap
05_Water_buffalo_Y.GC.bed
raph
06_Water_buffalo_Y.GACT_
nuc.bedGraph

**e**

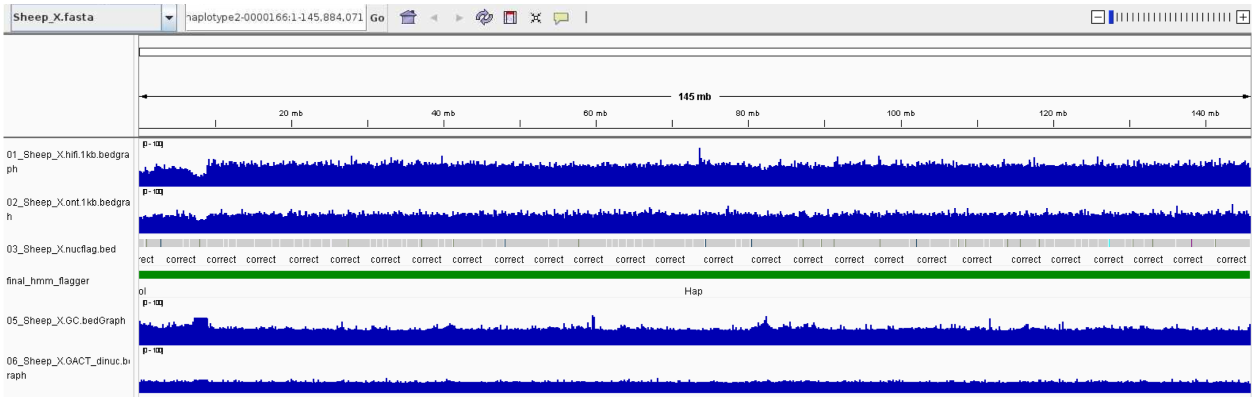

Sheep_X.fasta
haplotype2-0000166:1-145,884,071
Go
145 mb
20 mb
40 mb
60 mb
80 mb
100 mb
120 mb
140 mb
01_Sheep_X.hifi.1kb.bedgraph
02_Sheep_X.ont.1kb.bedgraph
03_Sheep_X.nucflag.bed
correct correct correct correct correct correct correct correct correct correct correct correct correct correct correct correct correct correct correct correct correct correct correct correct correct correct
final_hmm_flagger
Hap
05_Sheep_X.GC.bedGraph
06_Sheep_X.GACT_dinuc.b
raph


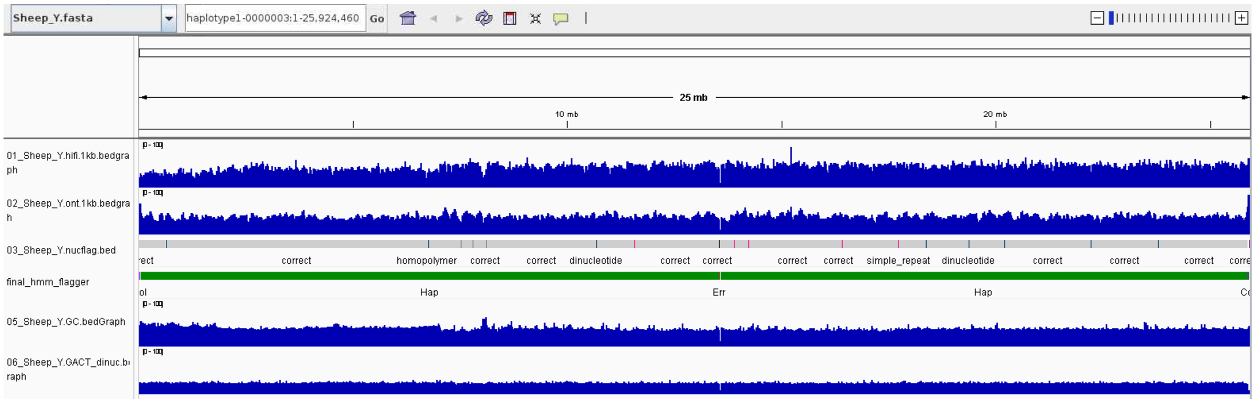

Sheep_Y.fasta
haplotype1-0000003:1-25,924,460
Go
25 mb
10 mb
20 mb
01_Sheep_Y.hifi.1kb.bedgraph
02_Sheep_Y.ont.1kb.bedgraph
03_Sheep_Y.nucflag.bed
correct homopolymer correct correct dinucleotide correct correct correct correct simple_repeat dinucleotide correct correct correct
final_hmm_flagger
Hap Err Hap
05_Sheep_Y.GC.bedGraph
06_Sheep_Y.GACT_dinuc.b
raph

**f**

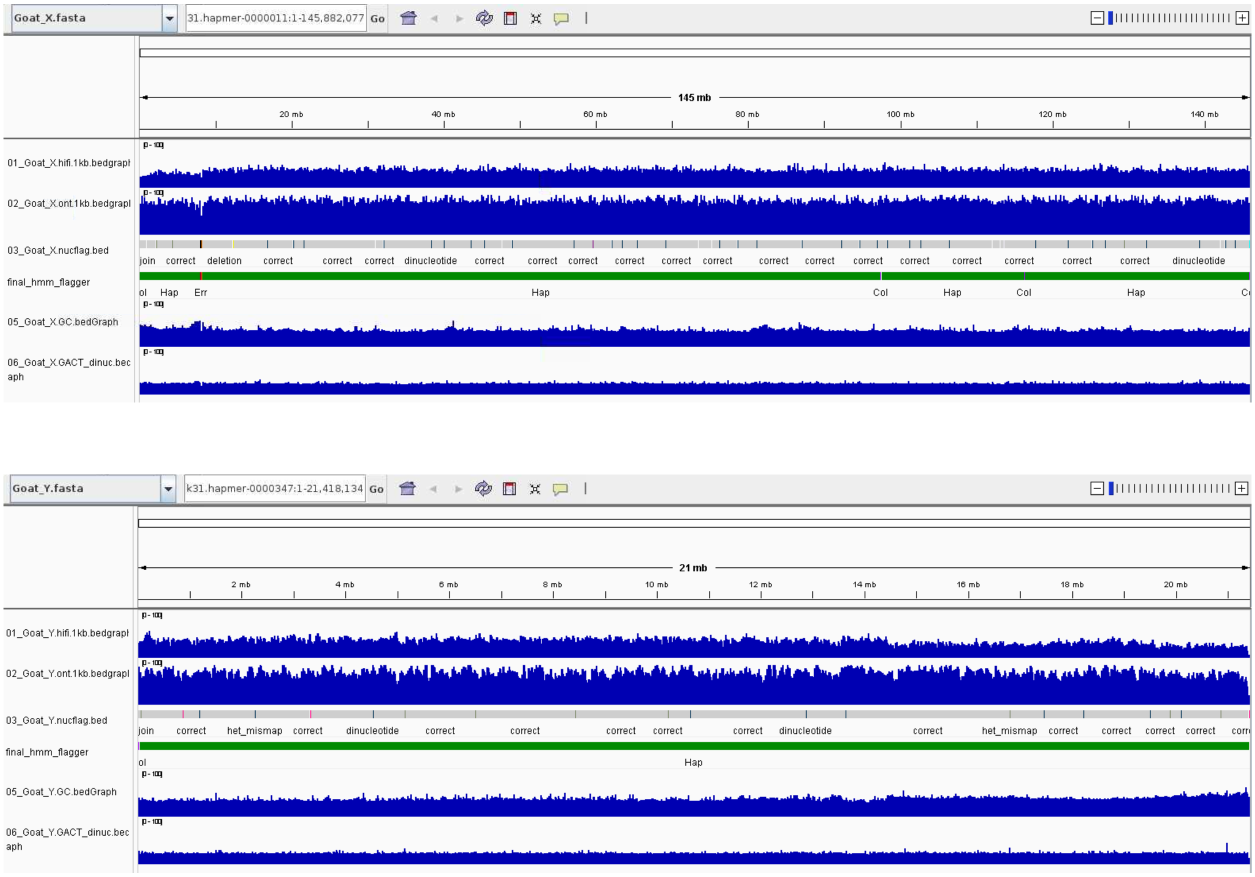

Goat_X.fasta
31.hapmer-0000011:1-145,882,077
Go
145 mb
20 mb
40 mb
60 mb
80 mb
100 mb
120 mb
140 mb
01_Goat_X.hifi.1kb.bedgraph
02_Goat_X.ont.1kb.bedgrapl
03_Goat_X.nucflag.bed
join correct deletion correct correct correct dinucleotide correct correct correct correct correct correct correct correct correct correct correct correct correct correct dinucleotide
final_hmm_flagger
ol Hap Err Hap Col Hap Col Hap
05_Goat_X.GC.bedGraph
06_Goat_X.GACT_dinuc.bec
aph
Goat_Y.fasta
k31.hapmer-0000347:1-21,418,134
Go
21 mb
2 mb
4 mb
6 mb
8 mb
10 mb
12 mb
14 mb
16 mb
18 mb
20 mb
01_Goat_Y.hifi.1kb.bedgraph
02_Goat_Y.ont.1kb.bedgrapl
03_Goat_Y.nucflag.bed
join correct het_mismap correct dinucleotide correct correct correct correct correct dinucleotide correct het_mismap correct correct correct correct corr
final_hmm_flagger
ol Hap
05_Goat_Y.GC.bedGraph
06_Goat_Y.GACT_dinuc.bec
aph

**g**

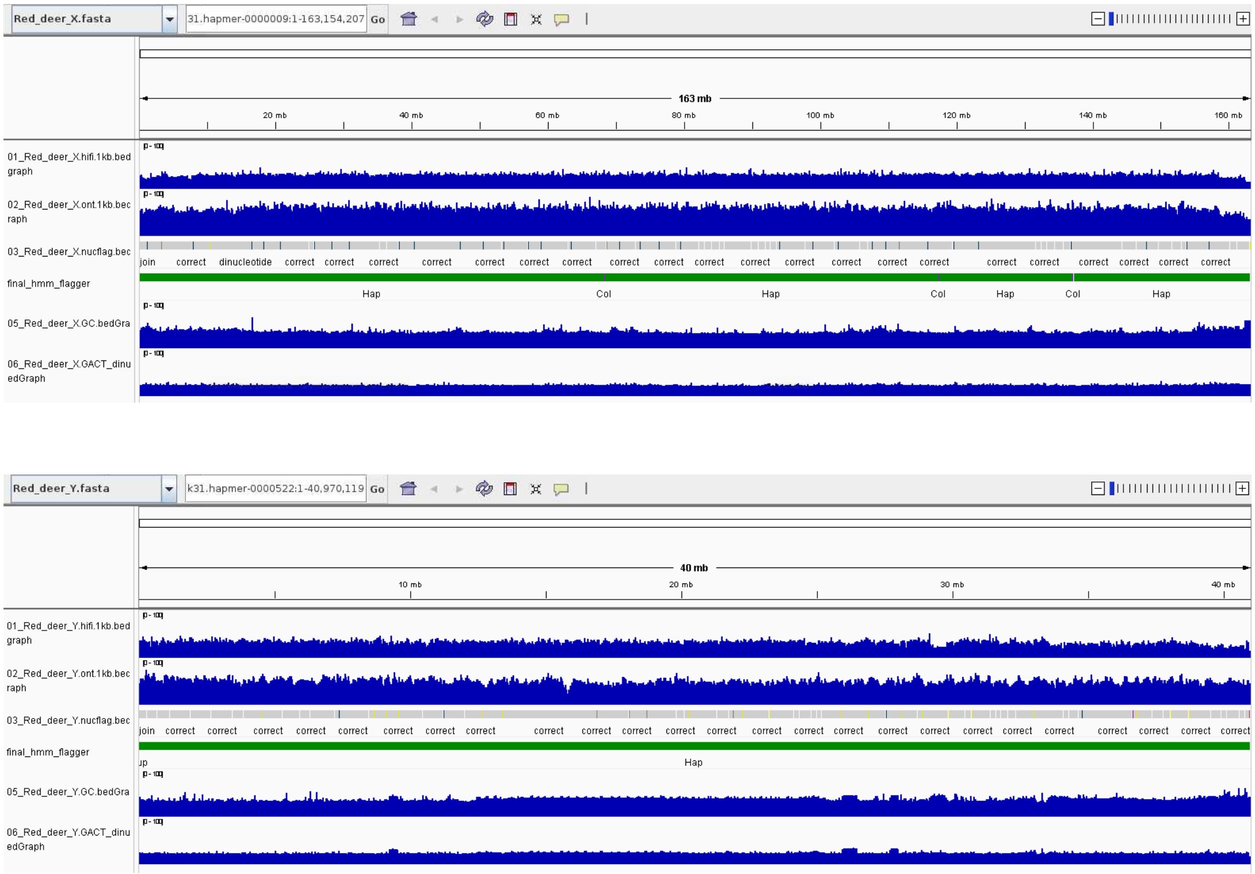

Red_deer_X.fasta
31.hapmer-0000009:1-163,154,207
Go
163 mb
20 mb
40 mb
60 mb
80 mb
100 mb
120 mb
140 mb
160 mb
01_Red_deer_X.hifi.1kb.bedgraph
[0 - 100]
02_Red_deer_X.ont.1kb.becraph
[0 - 100]
03_Red_deer_X.nucflag.bec
join correct dinucleotide correct correct correct correct correct correct correct correct correct correct correct correct correct correct correct correct correct correct correct correct correct
final_hmm_flagger
Hap Col Hap Col Hap Col Hap
05_Red_deer_X.GC.bedGra
[0 - 100]
06_Red_deer_X.GACT_dinuedGraph
[0 - 100]
Red_deer_Y.fasta
k31.hapmer-0000522:1-40,970,119
Go
40 mb
10 mb
20 mb
30 mb
40 mb
01_Red_deer_Y.hifi.1kb.bedgraph
[0 - 100]
02_Red_deer_Y.ont.1kb.becraph
[0 - 100]
03_Red_deer_Y.nucflag.bec
join correct correct correct correct correct correct correct correct correct correct correct correct correct correct correct correct correct correct correct correct correct correct correct correct correct
final_hmm_flagger
up Hap
05_Red_deer_Y.GC.bedGra
[0 - 100]
06_Red_deer_Y.GACT_dinuedGraph
[0 - 100]

**Fig. S2. Pairwise alignment dotplots between sex chromosomes in seven species.**
**a**, X versus X. **b**, X versus Y. **c**, Y versus Y. Pairwise alignments were generated using MashMap with a segment length of 5 kb and a minimum sequence identity of 85%. Blue and red lines indicate forward and reverse alignments, respectively.

**a**

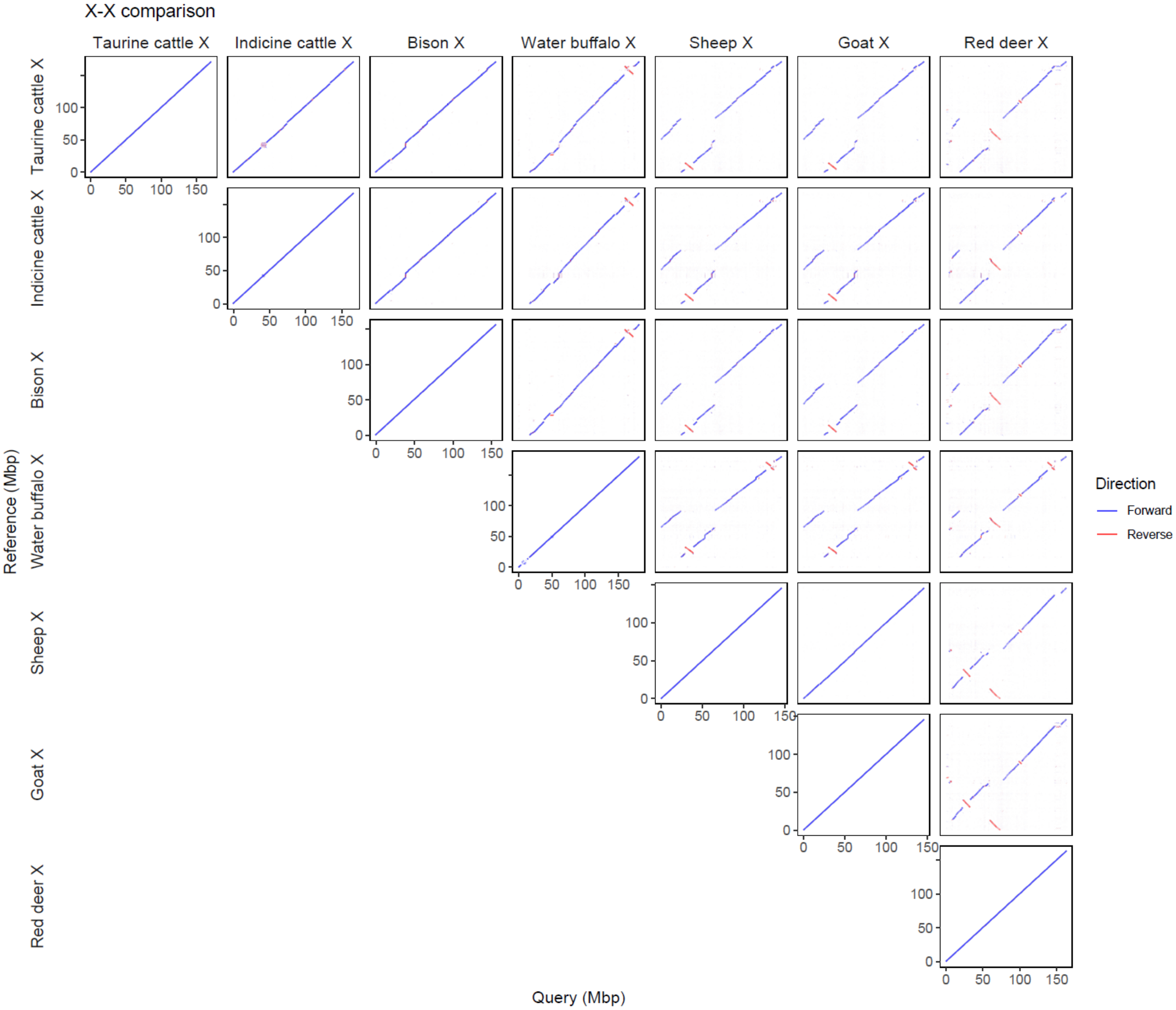

**b**

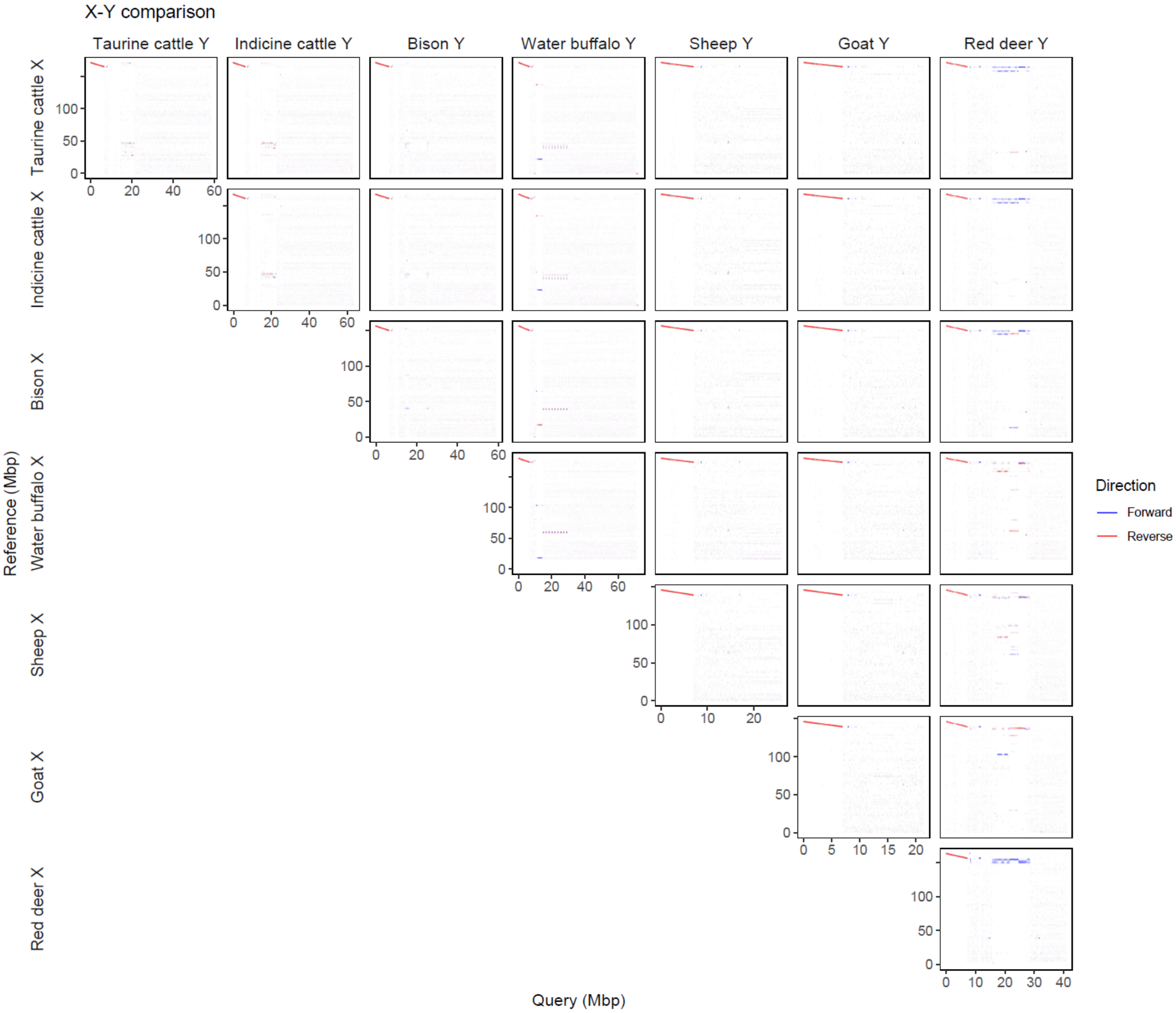

X-Y comparison
Taurine cattle Y
Indicine cattle Y
Bison Y
Water buffalo Y
Sheep Y
Goat Y
Red deer Y
Reference (Mbp)
Taurine cattle X
100
50
0
0 20 40 60
Indicine cattle X
100
50
0
0 20 40 60
Bison X
100
50
0
0 20 40 60
Water buffalo X
100
50
0
0 20 40 60
Sheep X
100
50
0
0 10 20
Goat X
100
50
0
0 5 10 15 20
Red deer X
100
50
0
0 10 20 30 40
Query (Mbp)
Direction
Forward
Reverse

**c**

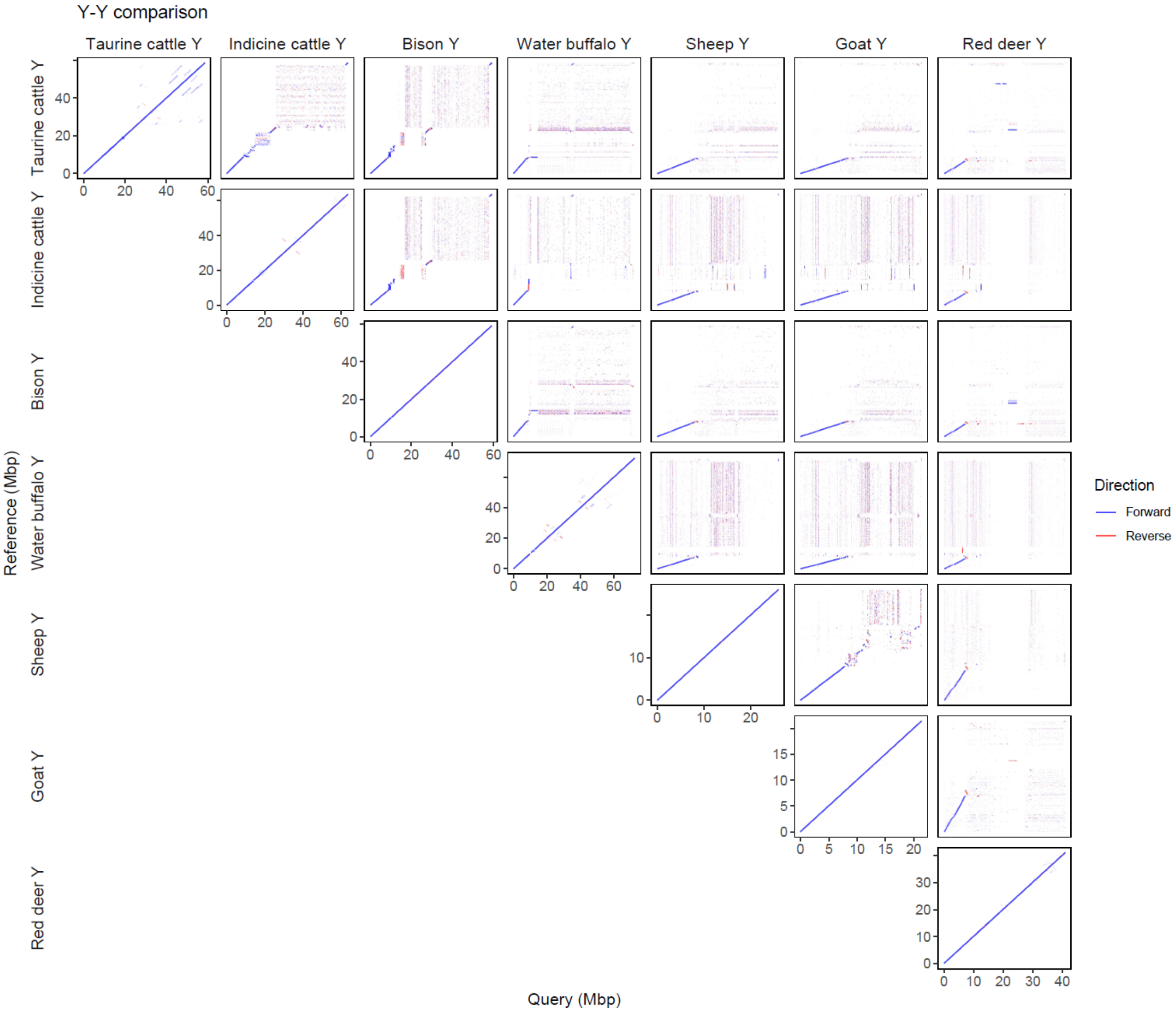

Y-Y comparison
Taurine cattle Y
Indicine cattle Y
Bison Y
Water buffalo Y
Sheep Y
Goat Y
Red deer Y
Reference (Mbp)
Taurine cattle Y
Indicine cattle Y
Bison Y
Water buffalo Y
Sheep Y
Goat Y
Red deer Y
0 20 40
0 20 40 60
0 20 40
0 20 40 60
0 20 40
0 20 40 60
0 20 40
0 20 40 60
0 10
0 10 20
0 5 10 15
0 5 10 15 20
0 10 20 30
0 10 20 30 40
Query (Mbp)
Direction
Forward
Reverse

**Fig. S3. Pairwise alignment coverage of X and Y chromosomes across seven ruminant species.**
Alignments were generated using minimap2, with species in columns as references and species in rows as queries. Each cell shows the percentage of the reference chromosome covered by merged, non-overlapping alignment blocks.

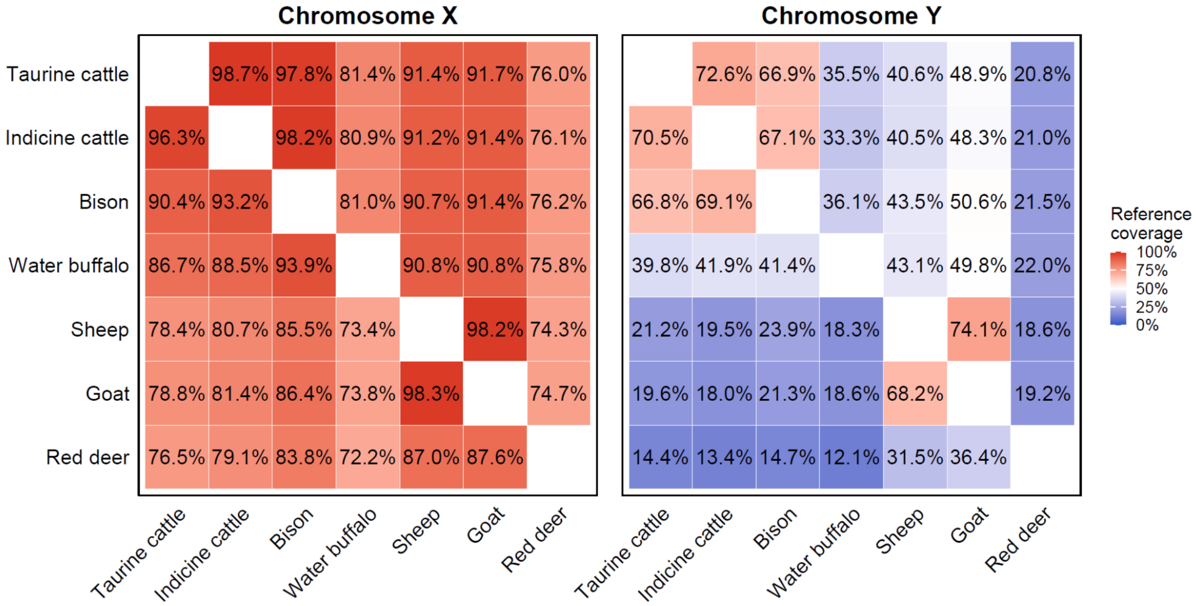


**Fig. S4. Proportions of six substitution types on the X and Y chromosomes.**
Bonferroni-corrected $P$ values from independent t-tests are shown for significant differences ($P < 0.05$).

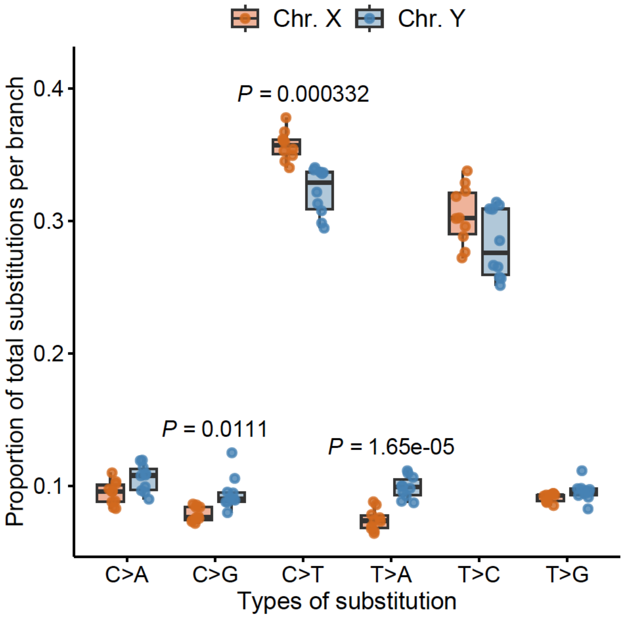

**Fig. S5. Distribution and enrichment of non-B DNA motifs on ruminant sex chromosomes.**
**a**, Coverage of non-B DNA motifs on ruminant sex chromosomes. “All” means all non-B DNA motif types taken together. *$P < 0.05$ paired Wilcoxon test adjusted for multiple testing using the Benjamini-Hochberg correction. Comparisons marked with ‘ns’ are not significant. Note that the scale on the y-axis is different for each panel. The red dashed line shows the mean coverage. **b**, Non-B DNA motif coverage in 1-Mb windows along the sex chromosomes with the corresponding sex chromosomes sequence class. **c**, Feature coverage in 100-kb windows of the non-B DNA-rich block on Y chromosomes of bison, taurine cattle, and indicine cattle with the corresponding sex chromosomes sequence class. **d**, Non-B DNA fold enrichment in sex chromosome sequence classes. Fold enrichment is calculated as motif coverage (motif bp/total bp) in a given sequence class on X or Y chromosome divided by motif coverage on combined sex chromosomes of a given species. Gray cells mark classes with no motifs of that type, blank fields show classes absent or covering <10 kb on a given chromosome.

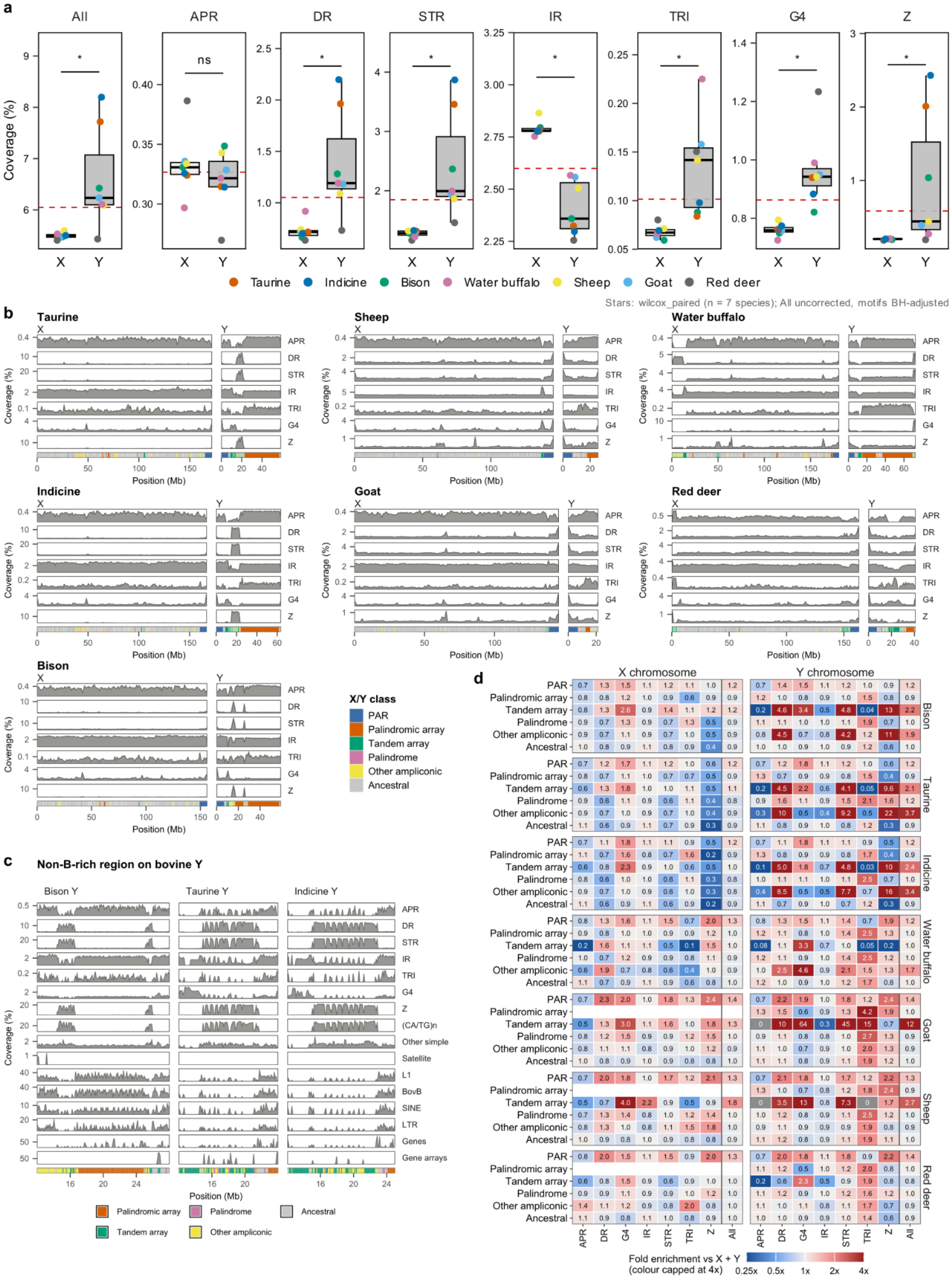

a
Coverage (%)
All: 9 8 7 6; * ; X Y
APR: 0.40 0.35 0.30; ns ; X Y
DR: 2.5 2.0 1.5 1.0; * ; X Y
STR: 4 3 2; * ; X Y
IR: 3.25 3.00 2.75 2.50 2.25; * ; X Y
TRI: 0.25 0.20 0.15 0.10 0.05; * ; X Y
G4: 1.4 1.2 1.0 0.8; * ; X Y
Z: 3 2 1; * ; X Y
Taurine
Indicine
Bison
Water buffalo
Sheep
Goat
Red deer
Stars: wilcox_paired (n = 7 species); All uncorrected, motifs BH-adjusted
b
Taurine
X Y
Coverage (%)
0.4 APR
10 DR
20 STR
2 IR
0.1 TRI
4 G4
10 Z
0 50 100 150
0 20 40
Position (Mb)
Sheep
X Y
Coverage (%)
0.4 APR
2 DR
4 STR
5 IR
0.2 TRI
4 G4
1 Z
0 50 100
0 20
Position (Mb)
Water buffalo
X Y
Coverage (%)
0.4 APR
5 DR
4 STR
4 IR
0.2 TRI
10 G4
1 Z
0 50 100 150
0 20 40 60
Position (Mb)
Indicine
X Y
Coverage (%)
0.4 APR
10 DR
20 STR
2 IR
0.2 TRI
4 G4
10 Z
0 50 100 150
0 20 40 60
Position (Mb)
Goat
X Y
Coverage (%)
0.4 APR
2 DR
4 STR
2 IR
0.2 TRI
4 G4
1 Z
0 50 100
0 20
Position (Mb)
Red deer
X Y
Coverage (%)
0.5 APR
2 DR
4 STR
4 IR
0.4 TRI
4 G4
1 Z
0 50 100 150
0 20 40
Position (Mb)
Bison
X Y
Coverage (%)
0.4 APR
10 DR
10 STR
2 IR
0.1 TRI
4 G4
10 Z
0 50 100 150
0 20 40
Position (Mb)
X/Y class
PAR
Palindromic array
Tandem array
Palindrome
Other ampliconic
Ancestral
c
Non-B-rich region on bovine Y
Bison Y
Taurine Y
Indicine Y
Coverage (%)
0.5 APR
10 DR
20 STR
2 IR
0.2 TRI
2 G4
20 Z
20 (CA/TG)n
2 Other simple
1 Satellite
40 L1
40 BovB
10 SINE
20 LTR
50 Genes
50 Gene arrays
16 20 24
16 20
16 20 24
Position (Mb)
Palindromic array
Palindrome
Ancestral
Tandem array
Other ampliconic
d
X chromosome | Y chromosome
APR DR G4 IR STR TRI Z All | APR DR G4 IR STR TRI Z All
Bison
PAR 0.7 1.3 1.5 1.1 1.2 1.1 1.0 1.2 | 0.7 1.4 1.5 1.1 1.2 1.0 0.9 1.2
Palindromic array 0.8 0.8 1.2 1.0 0.9 0.6 0.9 0.9 | 1.2 1.0 0.8 0.9 1.0 1.5 0.8 0.9
Tandem array 0.8 1.3 2.6 0.9 1.4 1.1 1.2 1.2 | 0.2 4.6 3.4 0.5 4.8 0.04 13 2.2
Palindrome 0.9 0.7 1.3 0.9 0.7 1.3 0.5 0.9 | 1.1 1.1 1.0 1.0 1.1 1.9 0.7 1.0
Other ampliconic 0.9 0.7 1.1 0.9 0.7 1.0 0.5 0.9 | 0.8 4.5 0.7 0.8 4.2 1.2 11 1.9
Ancestral 1.0 0.8 0.9 1.1 0.8 0.9 0.4 0.9 | 1.0 1.0 0.9 1.0 0.9 1.2 0.6 1.0
Taurine
PAR 0.7 1.2 1.7 1.1 1.2 1.0 0.6 1.2 | 0.7 1.2 1.8 1.1 1.2 1.0 0.6 1.2
Palindromic array 0.8 0.7 1.1 1.0 0.7 0.7 0.5 0.9 | 1.3 0.7 0.9 0.9 0.8 1.5 0.4 0.9
Tandem array 0.6 1.3 1.8 1.0 1.0 1.1 0.5 1.1 | 0.2 4.5 2.2 0.6 4.1 0.05 9.6 2.1
Palindrome 0.9 0.6 1.1 0.9 0.6 1.1 0.4 0.8 | 0.9 1.6 1.1 0.9 1.5 2.1 1.6 1.2
Other ampliconic 0.9 0.7 1.0 0.9 0.7 1.0 0.4 0.9 | 0.3 10 0.5 0.4 9.2 0.5 22 3.7
Ancestral 1.1 0.6 0.9 1.1 0.7 0.9 0.3 0.9 | 1.1 0.8 0.9 1.0 0.8 1.2 0.3 0.9
Indicine
PAR 0.7 1.1 1.8 1.1 1.1 0.9 0.5 1.2 | 0.7 1.1 1.8 1.1 1.1 0.9 0.5 1.2
Palindromic array 1.1 0.7 1.6 0.8 0.7 1.6 0.2 0.9 | 1.3 0.8 0.9 0.9 0.8 1.7 0.4 0.9
Tandem array 0.6 0.8 2.3 0.9 1.0 0.6 0.5 1.0 | 0.1 5.0 1.8 0.7 4.8 0.03 10 2.4
Palindrome 0.8 0.6 1.0 1.0 0.6 1.1 0.3 0.8 | 1.0 1.1 1.1 1.0 1.1 2.5 0.7 1.0
Other ampliconic 0.9 0.7 1.0 0.9 0.6 1.0 0.3 0.8 | 0.4 8.5 0.5 0.5 7.7 0.7 16 3.4
Ancestral 1.1 0.6 0.9 1.1 0.6 0.9 0.2 0.9 | 1.1 0.7 0.9 1.0 0.7 1.2 0.3 0.9
Water buffalo
PAR 0.8 1.3 1.6 1.1 1.5 0.7 2.0 1.3 | 0.8 1.3 1.5 1.1 1.4 0.7 1.9 1.2
Palindromic array 0.9 0.8 1.0 1.0 0.9 0.9 1.2 1.0 | 1.2 1.1 0.8 1.0 1.4 2.5 1.3 1.0
Tandem array 0.2 1.6 1.1 1.1 0.5 0.1 1.5 1.0 | 0.08 1.1 3.3 0.7 1.0 0.05 0.2 1.0
Palindrome 1.0 0.7 1.2 0.9 0.9 0.8 1.1 0.9 | 1.2 1.1 0.9 1.0 1.4 2.5 1.2 1.0
Other ampliconic 0.6 1.9 0.7 0.8 0.6 0.4 1.0 0.9 | 1.0 2.5 4.6 0.9 2.1 1.5 1.3 1.7
Ancestral 1.1 0.7 0.9 1.1 0.9 0.6 0.8 1.0 | 1.2 1.0 0.9 1.0 1.2 1.7 0.8 1.0
Goat
PAR 0.7 2.3 2.0 1.0 1.8 1.3 2.4 1.4 | 0.7 2.2 1.9 1.0 1.8 1.2 2.4 1.4
Palindromic array | 1.3 1.5 0.6 0.9 1.3 4.2 1.9 1.0
Tandem array 0.5 1.3 3.0 1.1 1.6 1.0 1.8 1.3 | 0 10 64 0.3 45 15 0.7 12
Palindrome 0.8 1.2 1.5 0.9 0.9 1.2 1.5 1.0 | 0.9 1.1 0.8 0.8 1.0 2.7 1.3 0.9
Other ampliconic 0.8 1.1 1.1 0.8 0.9 1.0 1.2 0.9 | 1.1 1.0 0.7 0.9 1.0 2.0 1.3 0.9
Ancestral 1.0 0.8 0.9 1.0 0.9 0.8 0.8 1.0 | 1.1 1.1 0.8 0.9 1.1 1.9 1.2 1.0
Sheep
PAR 0.7 2.0 1.8 1.0 1.7 1.2 2.1 1.3 | 0.7 2.1 1.8 1.0 1.7 1.2 2.2 1.3
Palindromic array | 1.3 1.0 0.7 0.8 1.2 1.8 2.4 0.9
Tandem array 0.5 0.7 4.0 2.2 0.9 0.5 0.9 1.8 | 0 3.5 13 0.8 7.3 0 1.7 2.7
Palindrome 0.7 1.3 1.4 0.8 1.0 1.2 1.4 1.0 | 1.0 1.2 0.8 0.9 1.1 2.5 1.2 1.0
Other ampliconic 0.8 1.3 1.0 0.8 1.1 1.5 1.8 1.0 | 0.9 1.1 0.9 0.9 0.9 1.9 0.8 0.9
Ancestral 1.0 0.9 0.8 1.0 0.9 0.8 0.8 0.9 | 1.1 1.2 0.8 0.9 1.1 1.9 1.1 1.0
Red deer
PAR 0.8 2.0 1.5 1.1 1.5 0.9 2.0 1.3 | 0.7 2.0 1.8 1.1 1.8 0.9 2.2 1.4
Palindromic array | 1.1 1.2 0.5 1.0 1.2 2.0 0.8 1.0
Tandem array 0.6 0.8 1.5 0.9 0.6 0.9 1.0 1.0 | 0.2 0.6 2.3 0.5 0.9 1.9 0.8 0.8
Palindrome 0.9 0.9 1.1 0.9 0.9 1.0 1.2 1.0 | 1.1 1.2 0.9 1.0 1.2 1.6 1.2 1.0
Other ampliconic 1.4 1.1 1.2 0.9 0.8 2.0 0.8 1.0 | 1.1 1.0 1.1 0.8 1.1 1.7 0.7 0.9
Ancestral 1.1 0.9 0.8 1.1 1.0 0.8 0.9 1.0 | 1.0 1.0 0.9 0.9 1.0 1.4 0.6 0.9
Fold enrichment vs X + Y
(colour capped at 4x)
0.25x 0.5x 1x 2x 4x

**Fig. S6. Repeat proportion by sequence classes.**
DNA, DNA transposons; LINE, long interspersed nuclear elements; LTR, long terminal repeat retrotransposons; PLE, Penelope-like elements; RC, rolling-circle transposons; SINE, short interspersed nuclear elements.

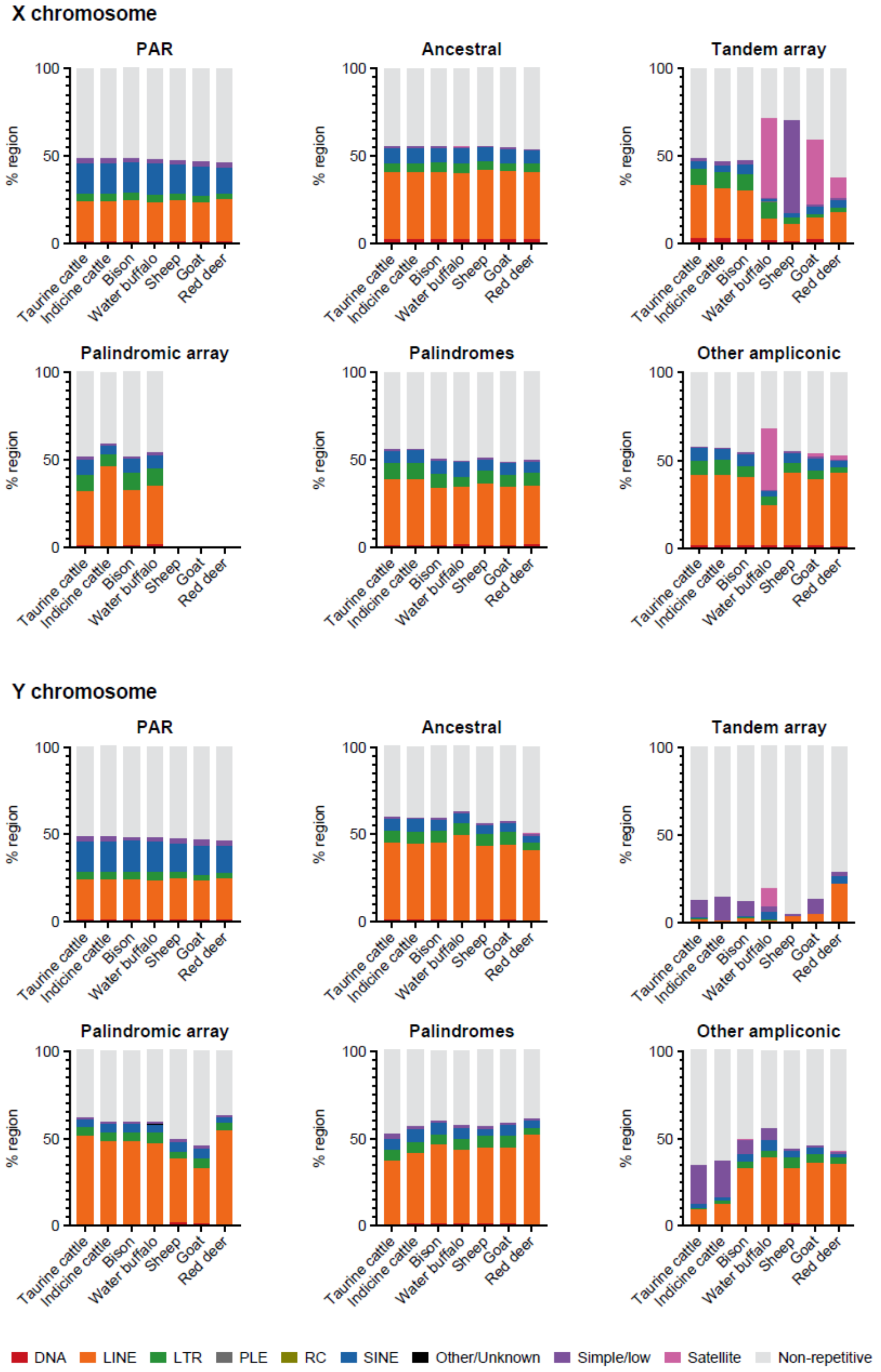

**Fig. S7. Correlations between physical distance and sequence divergence among tandem array units and palindrome arms on the Y chromosome.**

**a**, Each point represents a pair of *TSPY1* tandem array units, with pairwise p-distance (the number of nucleotide differences divided by the number of sites compared) between unit sequences on the y-axis and physical distance between units on the x-axis. **b**, Each point represents a pair of palindrome arms carrying the *TSPY1* anchor (left) or the *HSFY* anchor (right) (**Fig. S9c**), with pairwise p-distance between anchor sequences on the y-axis and physical distance between arms on the x-axis. In both panels, associations were assessed using Spearman's rank correlation test. Blue lines show LOESS fits, and ρ indicates Spearman's rank correlation coefficient.

**a**

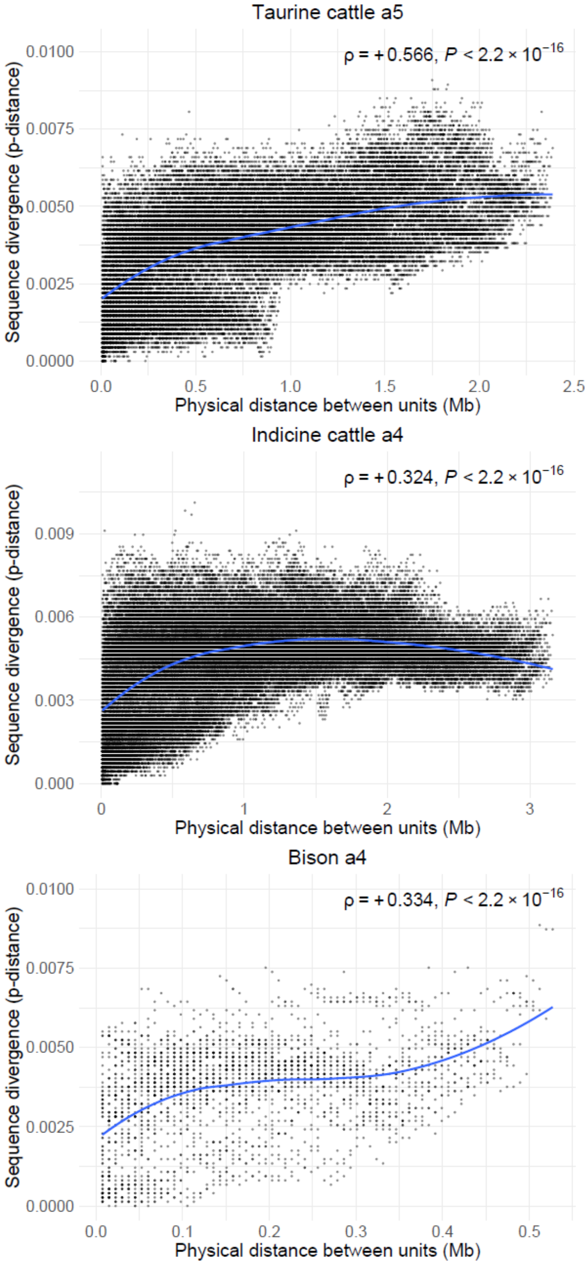

**b**

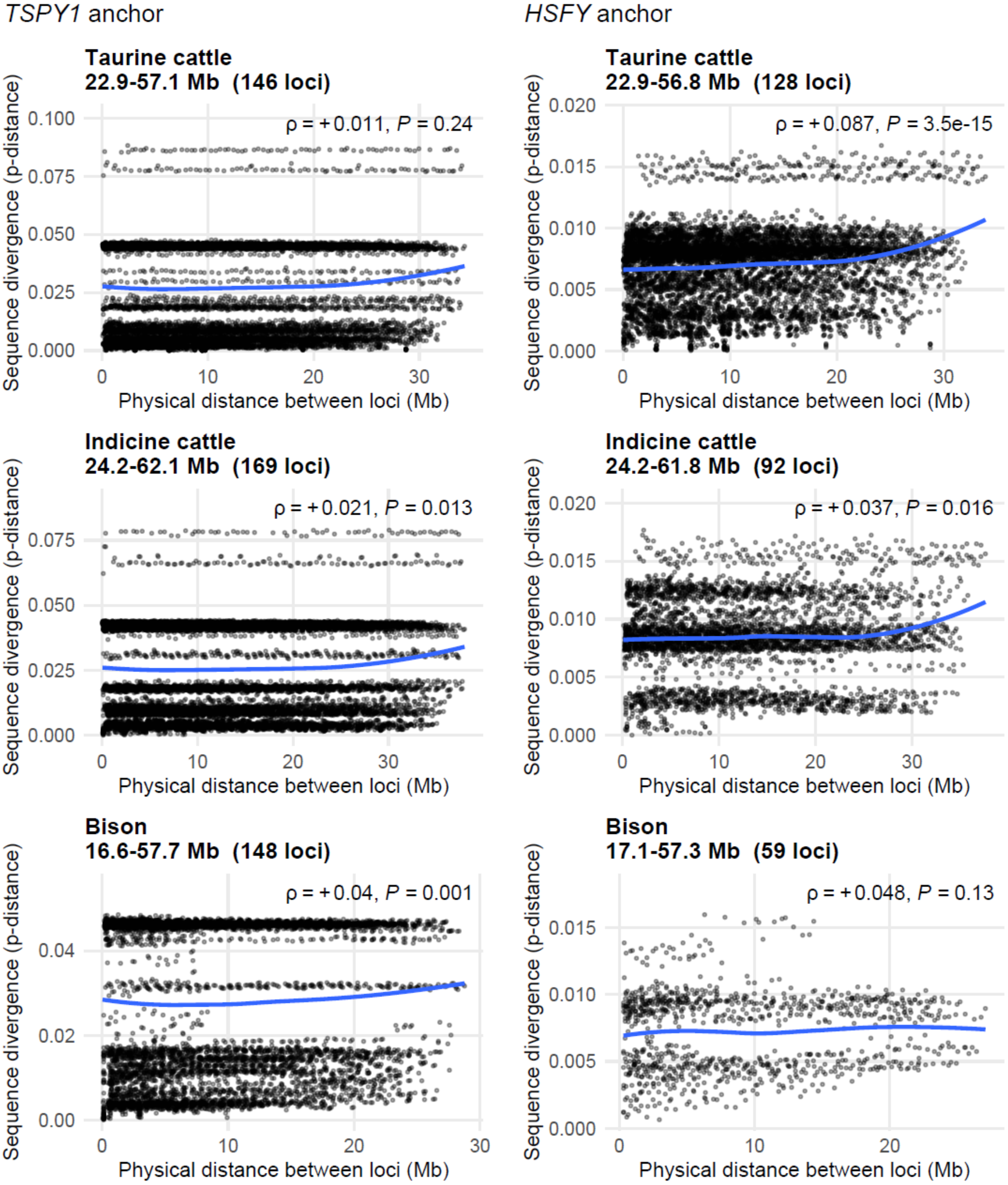


*TSPY1* anchor
Taurine cattle
22.9-57.1 Mb (146 loci)
ρ = +0.011, *P* = 0.24
Sequence divergence (p-distance)
0.100
0.075
0.050
0.025
0.000
0 10 20 30
Physical distance between loci (Mb)
Indicine cattle
24.2-62.1 Mb (169 loci)
ρ = +0.021, *P* = 0.013
Sequence divergence (p-distance)
0.075
0.050
0.025
0.000
0 10 20 30
Physical distance between loci (Mb)
Bison
16.6-57.7 Mb (148 loci)
ρ = +0.04, *P* = 0.001
Sequence divergence (p-distance)
0.04
0.02
0.00
0 10 20 30
Physical distance between loci (Mb)
*HSFY* anchor
Taurine cattle
22.9-56.8 Mb (128 loci)
ρ = +0.087, *P* = 3.5e-15
Sequence divergence (p-distance)
0.020
0.015
0.010
0.005
0.000
0 10 20 30
Physical distance between loci (Mb)
Indicine cattle
24.2-61.8 Mb (92 loci)
ρ = +0.037, *P* = 0.016
Sequence divergence (p-distance)
0.020
0.015
0.010
0.005
0.000
0 10 20 30
Physical distance between loci (Mb)
Bison
17.1-57.3 Mb (59 loci)
ρ = +0.048, *P* = 0.13
Sequence divergence (p-distance)
0.015
0.010
0.005
0.000
0 10 20
Physical distance between loci (Mb)

**Fig. S8. Haplotype networks and pairwise sequence divergence of *TSPY1* tandem array units.**

**a**, Haplotype networks constructed from repeat units ranging from ~6.9 to 7.7 kb across the three species: 319 units in taurine cattle, 423 in indicine cattle, and 71 in the larger bison array. Nodes represent haplotypes, with size indicating the number of units and color indicating the mean genomic midpoint of those units within each array. Edges connect haplotypes inferred to be related through the smallest number of nucleotide changes. Network positions are determined by a graph layout and do not represent genomic positions. **b**, Pairwise p-distances among units ordered by species, array and genomic position. Numbered brackets indicate arrays in taurine cattle (1: n = 318, 8.87-11.26 Mb, 2.40 Mb), indicine cattle (2: n = 422, 8.82-11.98 Mb, 3.17 Mb), and bison (3: n = 70, 8.93-9.47 Mb, 0.53 Mb; 4: n = 23, 9.56-9.74 Mb, 0.18 Mb). One terminal unit per array was excluded after boundary adjustment for cross-species comparison. Colors indicate pairwise p-distance, and black lines separate arrays.

**a**

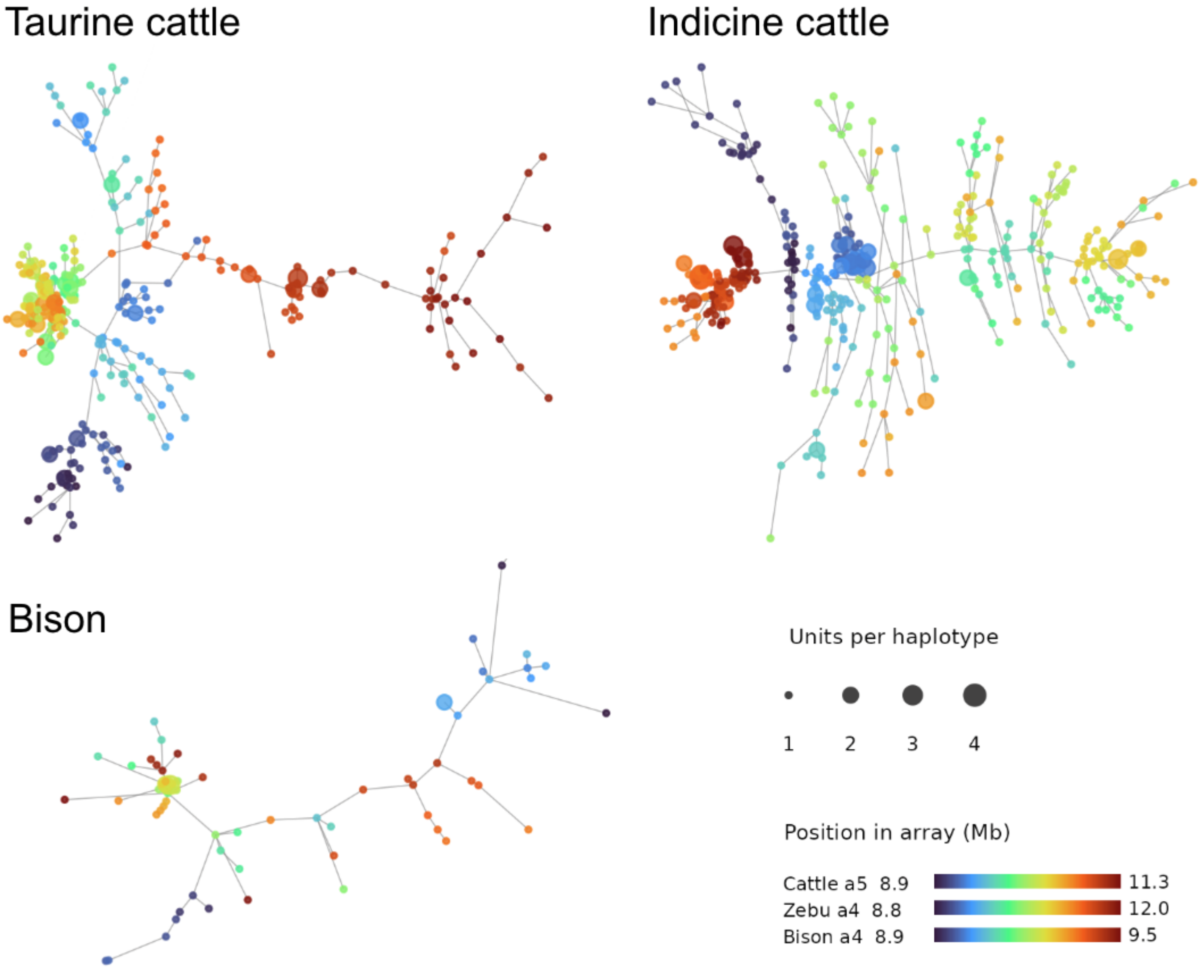

**b**

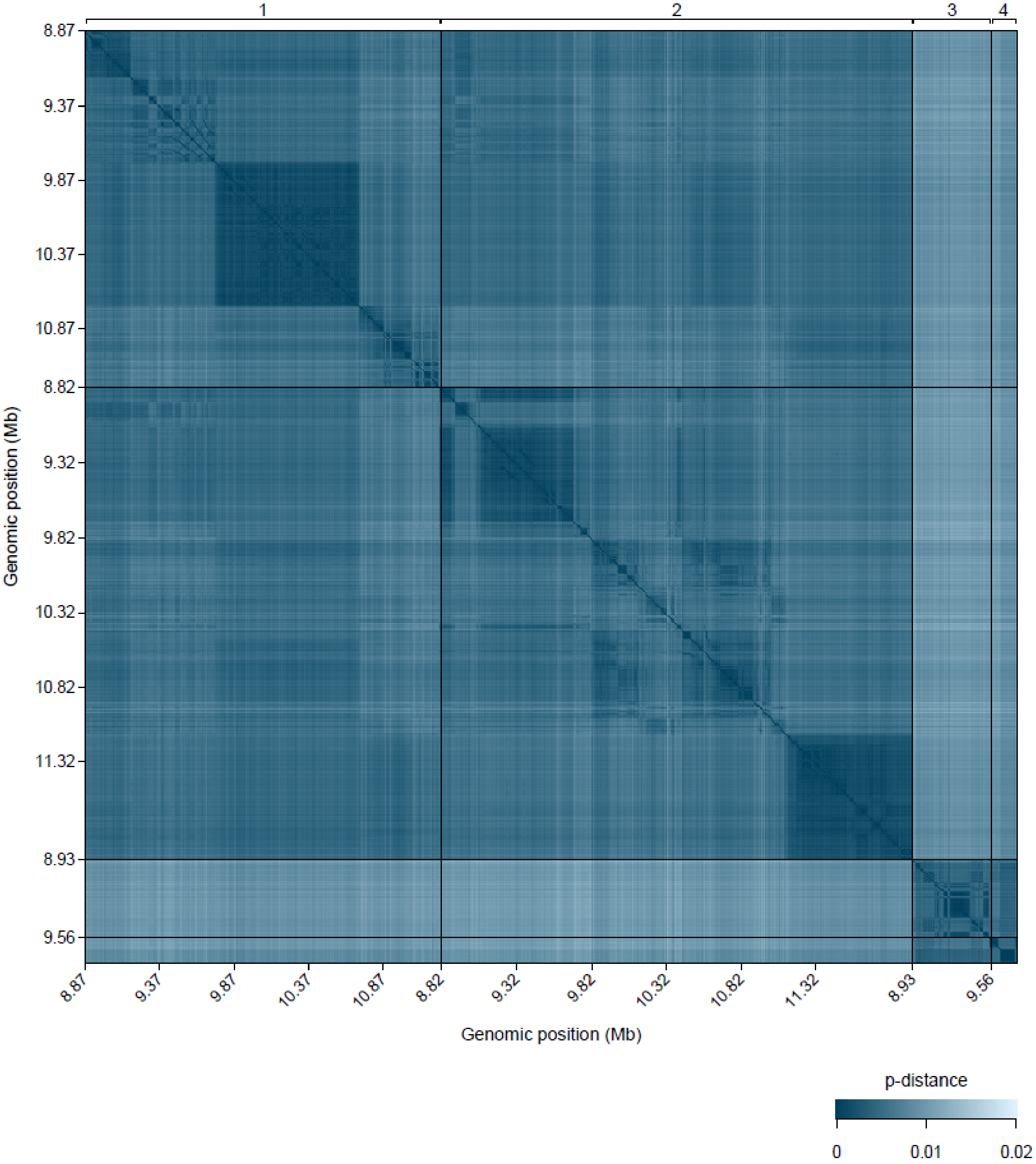

1
2
3
4
Genomic position (Mb)
8.87
9.37
9.87
10.37
10.87
8.82
9.32
9.82
10.32
10.82
11.32
8.93
9.56
8.87
9.37
9.87
10.37
10.87
8.82
9.32
9.82
10.32
10.82
11.32
8.93
9.56
Genomic position (Mb)
p-distance
0
0.01
0.02

**Fig. S9. Structure and sequence similarity of palindrome arms in Y-chromosome palindromic arrays.**

A total of 503 arms from nine palindromic arrays across seven species were analysed. **a**, Sizes of palindrome arms in palindromic arrays. Each point represents one arm. Boxes show the interquartile range with the median indicated, and whiskers extend to the most extreme values within 1.5× the interquartile range. Arm lengths are shown on a logarithmic scale. **b**, Pairwise alignment dot plot of palindromic arms in Y-chromosome palindromic arrays. Arms are concatenated along both axes in species and genomic position order. Labels indicate genomic intervals and the number of arms in each array. Blue and red segments represent forward and reverse alignments, respectively, with color intensity indicating sequence identity. **c**, Homologous sequence-block organization across 127 palindrome arms of the taurine cattle Y ampliconic array. Each row represents one palindrome arm, plotted from the arm start, with its genomic interval on chromosome Y shown at left. Arm lengths ranged from 136.9 to 360.7 kb (median 213.9 kb). Arm sequences were aligned with SibeliaZ [1] and summarized into homologous sequence blocks using maf2synteny [2] by Amplicover. The *TSPY1* anchor was defined as the longest run of consecutive homologous blocks occurring exactly once in at least 90% of arms, comprising eight homologous blocks and spanning a median of 27.1 kb across 123 of 127 arms. Because no comparable run containing *HSFY* reached this threshold, the *HSFY* anchor was defined using a relaxed 85% threshold, comprising six homologous blocks and spanning a median of 26.8 kb across 110 arms. When multiple *HSFY*-anchor occurrences were present within an arm, the occurrence closest to the median span across unambiguous arms was used. Anchors are shown as continuous genomic intervals from the first to the last anchor block, including intervening sequence, and are highlighted in orange for *TSPY1* and blue for *HSFY* with hatching and black outlines. Among the remaining homologous blocks, the eight largest by median length are distinguished by color and all others are shown in gray. Regions not assigned to a homologous block at the 500-bp threshold are shown in light gray. Arrowhead direction indicates block orientation. Rows are ordered by similarity in homologous-block composition and oriented relative to a reference arm selected for having the largest number of block entries, providing the most complete block order for comparison of structural rearrangements. Fifty-two of 127 arms were reverse-complemented for display. The gene track above the first row shows the positions of *HSFY* and *TSPY1* (pseudogene *TSPY*-M2) on the representative arm.

**a**

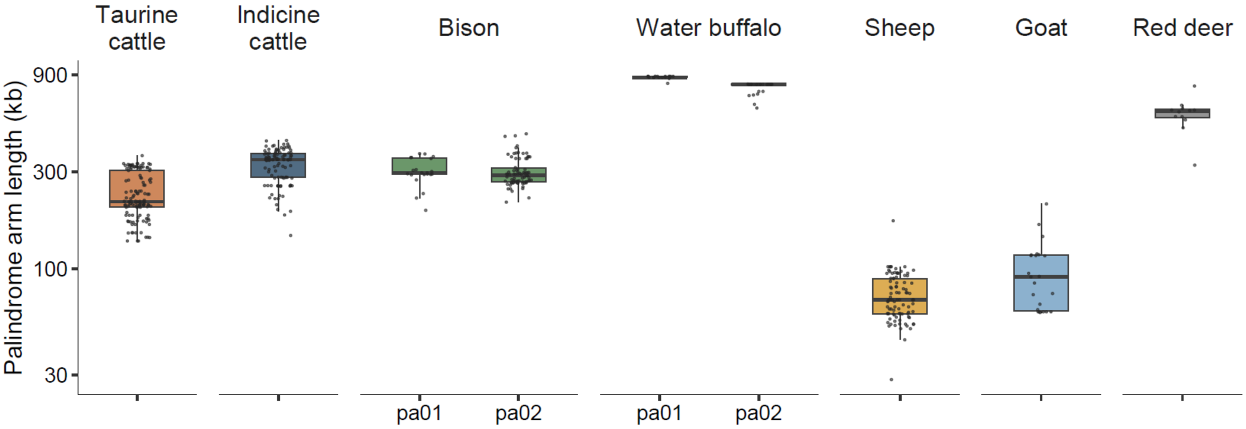

Taurine cattle
Indicine cattle
Bison
Water buffalo
Sheep
Goat
Red deer
Palindrome arm length (kb)
900
300
100
30
pa01
pa02
pa01
pa02


**b**

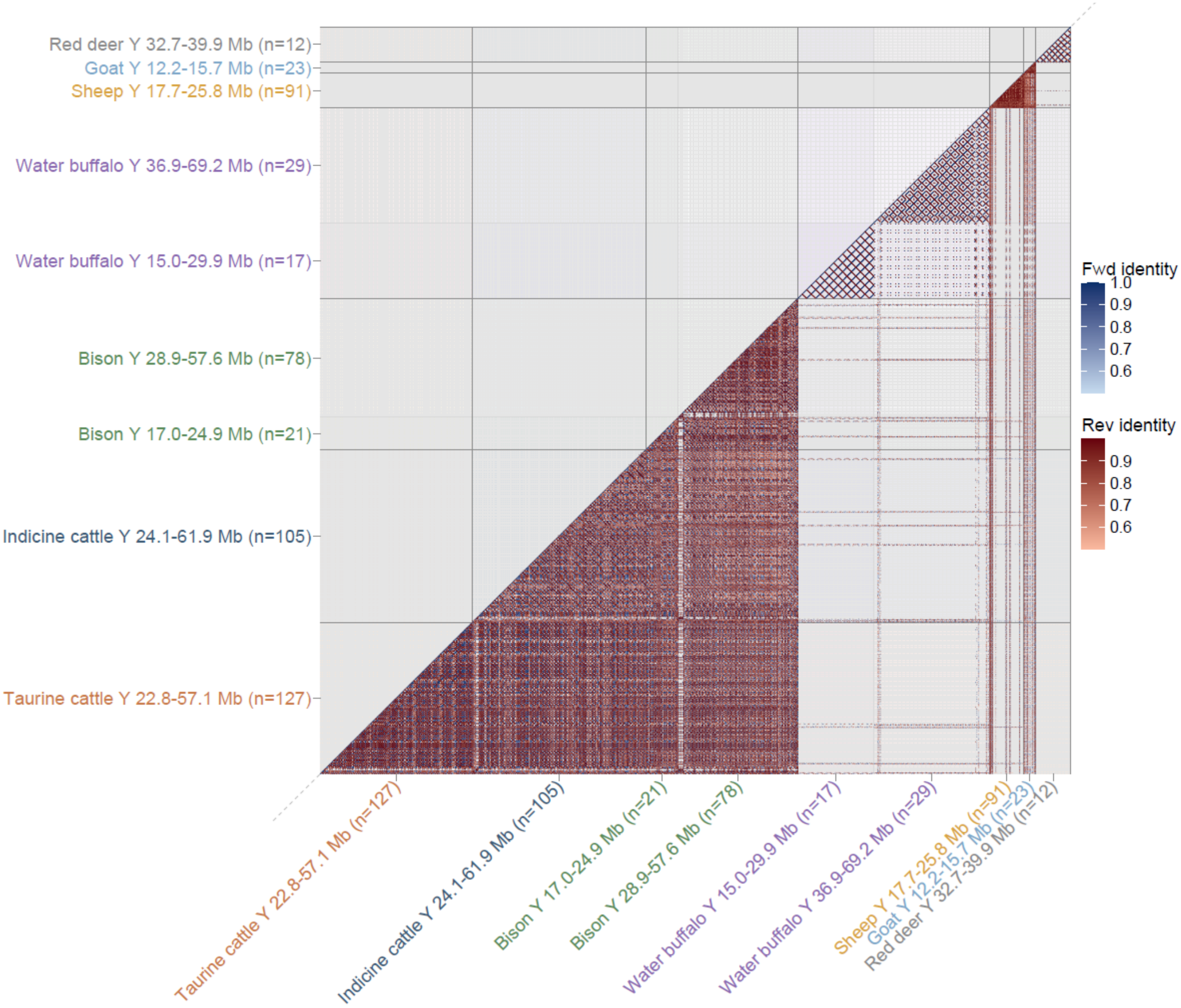

Red deer Y 32.7-39.9 Mb (n=12)
Goat Y 12.2-15.7 Mb (n=23)
Sheep Y 17.7-25.8 Mb (n=91)
Water buffalo Y 36.9-69.2 Mb (n=29)
Water buffalo Y 15.0-29.9 Mb (n=17)
Bison Y 28.9-57.6 Mb (n=78)
Bison Y 17.0-24.9 Mb (n=21)
Indicine cattle Y 24.1-61.9 Mb (n=105)
Taurine cattle Y 22.8-57.1 Mb (n=127)
Fwd identity
1.0
0.9
0.8
0.7
0.6
Rev identity
0.9
0.8
0.7
0.6
Taurine cattle Y 22.8-57.1 Mb (n=127)
Indicine cattle Y 24.1-61.9 Mb (n=105)
Bison Y 17.0-24.9 Mb (n=21)
Bison Y 28.9-57.6 Mb (n=78)
Water buffalo Y 15.0-29.9 Mb (n=17)
Water buffalo Y 36.9-69.2 Mb (n=29)
Sheep Y 17.7-25.8 Mb (n=91)
Goat Y 12.2-15.7 Mb (n=23)
Red deer Y 32.7-39.9 Mb (n=12)

**c**

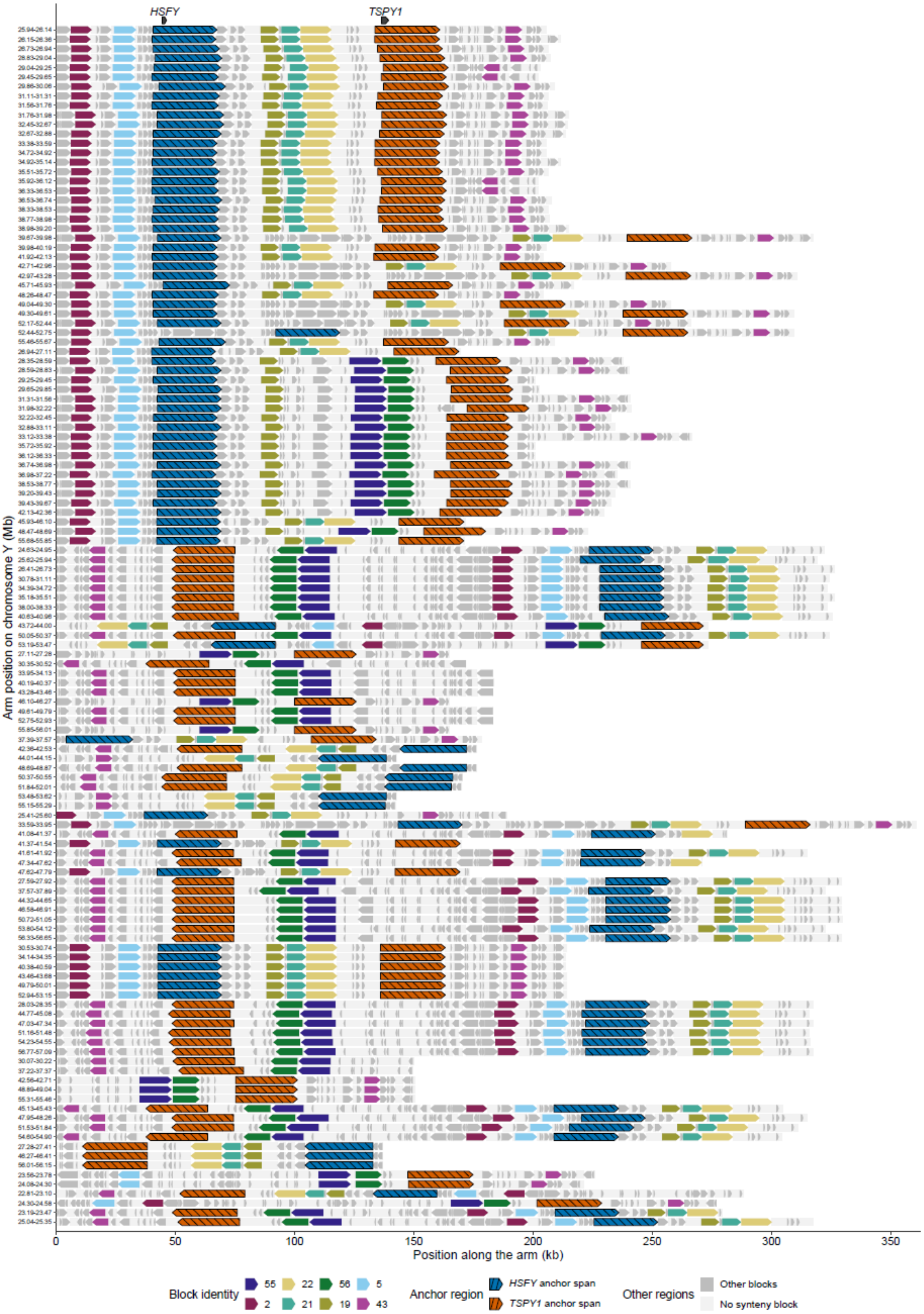

*HSFY*
*TSPY1*
Arm position on chromosome Y (Mb)
25.94-26.14
26.15-26.36
26.73-26.94
28.83-29.04
29.04-29.25
29.45-29.65
29.86-30.06
31.11-31.31
31.56-31.76
31.76-31.98
32.45-32.67
32.67-32.88
33.38-33.59
34.72-34.92
34.92-35.14
35.51-35.72
35.92-36.12
36.33-36.53
36.53-36.74
38.33-38.53
38.77-38.98
38.98-39.20
39.67-39.98
39.98-40.19
41.92-42.13
42.71-42.96
42.97-43.28
45.71-45.93
48.26-48.47
49.04-49.30
49.30-49.61
52.17-52.44
52.44-52.75
55.46-55.67
26.94-27.11
28.35-28.59
28.59-28.83
29.25-29.45
29.65-29.85
31.31-31.56
31.98-32.22
32.22-32.45
32.88-33.11
33.12-33.38
35.72-35.92
36.12-36.33
36.74-36.98
36.98-37.22
38.53-38.77
39.20-39.43
39.43-39.67
42.13-42.36
45.93-46.10
48.47-48.69
55.68-55.85
24.63-24.95
25.62-25.94
26.41-26.73
30.78-31.11
34.39-34.72
35.18-35.51
38.00-38.33
40.63-40.96
43.72-44.00
50.05-50.37
53.19-53.47
27.11-27.28
30.35-30.52
33.95-34.13
40.19-40.37
43.28-43.46
46.10-46.27
49.61-49.79
52.75-52.93
55.85-56.01
37.39-37.57
42.36-42.53
44.01-44.15
48.69-48.87
50.37-50.55
51.84-52.01
53.48-53.62
55.15-55.29
25.41-25.60
33.59-33.95
41.08-41.37
41.37-41.54
41.61-41.92
47.34-47.62
47.62-47.79
27.59-27.92
37.57-37.89
44.32-44.65
46.58-46.91
50.72-51.05
53.80-54.12
56.33-56.65
30.53-30.74
34.14-34.35
40.38-40.59
43.46-43.68
49.79-50.01
52.94-53.15
28.03-28.35
44.77-45.08
47.03-47.34
51.16-51.48
54.23-54.55
56.77-57.09
30.07-30.22
37.22-37.37
42.56-42.71
48.89-49.04
55.31-55.46
45.13-45.43
47.95-48.26
51.53-51.84
54.60-54.90
27.28-27.41
46.27-46.41
56.01-56.15
23.56-23.78
24.08-24.30
22.81-23.10
24.30-24.58
23.19-23.47
25.04-25.35
0
50
100
150
200
250
300
350
Position along the arm (kb)
Block identity
55
22
56
5
2
21
19
43
Anchor region
*HSFY* anchor span
*TSPY1* anchor span
Other regions
Other blocks
No synteny block

**Fig. S10. Pairwise alignment coverage and nucleotide identity among palindrome arms, ancestral regions, and PARs in seven ruminant species.**
Pairwise LASTZ alignments compared 38 representative palindrome arms (20 X-linked and 18 Y-linked), 14 concatenated ancestral sequences and seven Y-chromosomal pseudoautosomal regions. Alignment columns overlapping a RepeatMasker [3] annotation in either sequence were excluded. Coverage (lower triangle) was calculated by merging overlapping alignment intervals on the shorter sequence and expressing their combined length as a percentage of that sequence’s length. Nucleotide identity (upper triangle) was calculated only across aligned bases. Dashes indicate pairs with no alignment or omitted comparisons, including all comparisons between ancestral sequences.

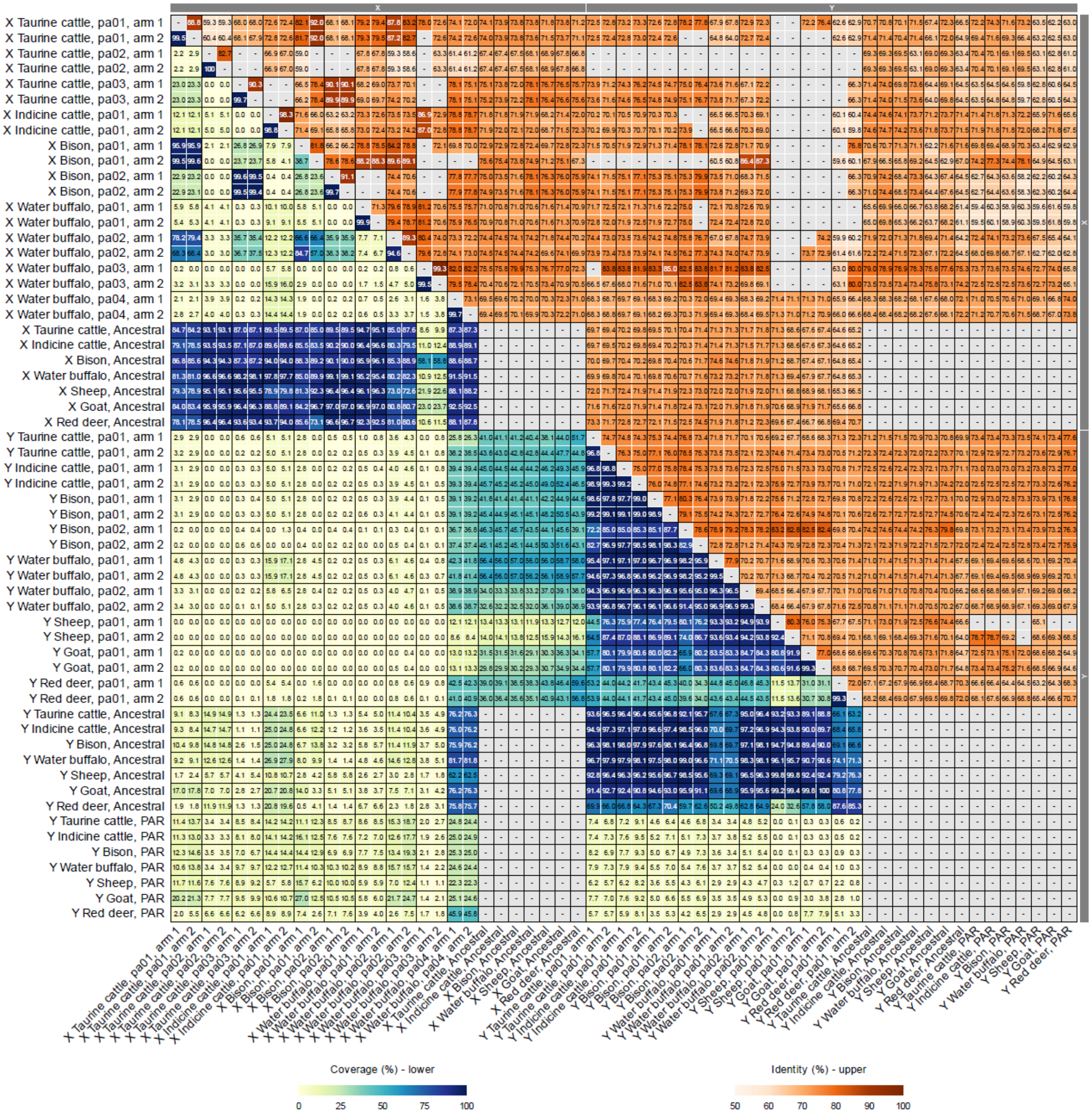

**Fig. S11. Pairwise alignments between Y-linked palindrome arms and Y-ancestral regions in bovines.**
Each LASTZ dot plot compares the same 18 representative Y-linked palindrome arms from all seven species (x axis) with the Y-ancestral regions (y axis) of taurine cattle (**a**), indicine cattle (**b**), bison (**c**), water buffalo (**d**). Grey horizontal lines mark boundaries between ancestral intervals joined by 100-N spacers. Background colours indicate the original positions of these intervals on the Y chromosome, with genomic coordinates (Mb) on the left and genes on the right. Blue and red segments indicate alignments in the same and opposite orientations, respectively. Both axes use the same scale.

**a**

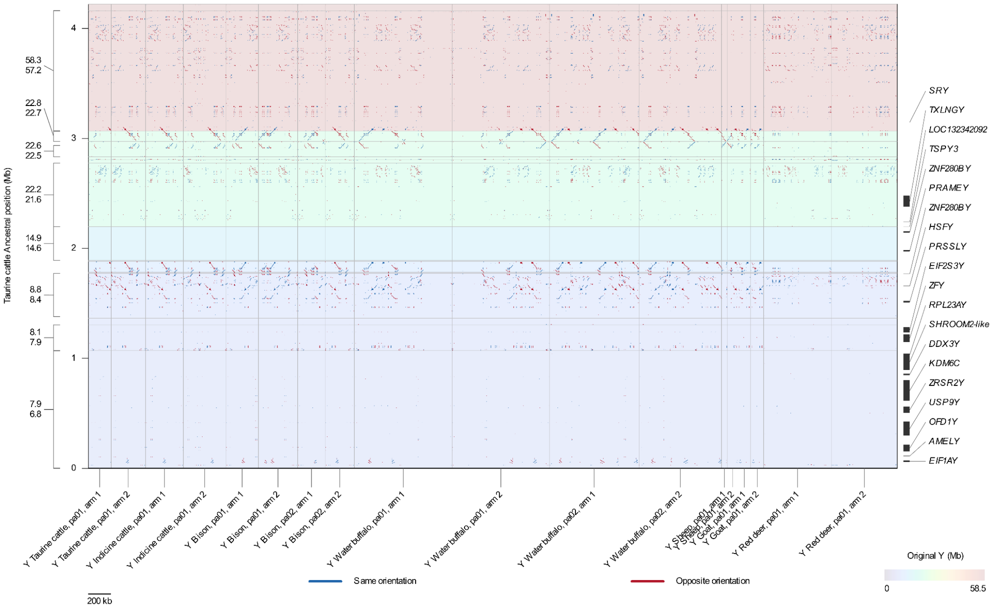


**b**

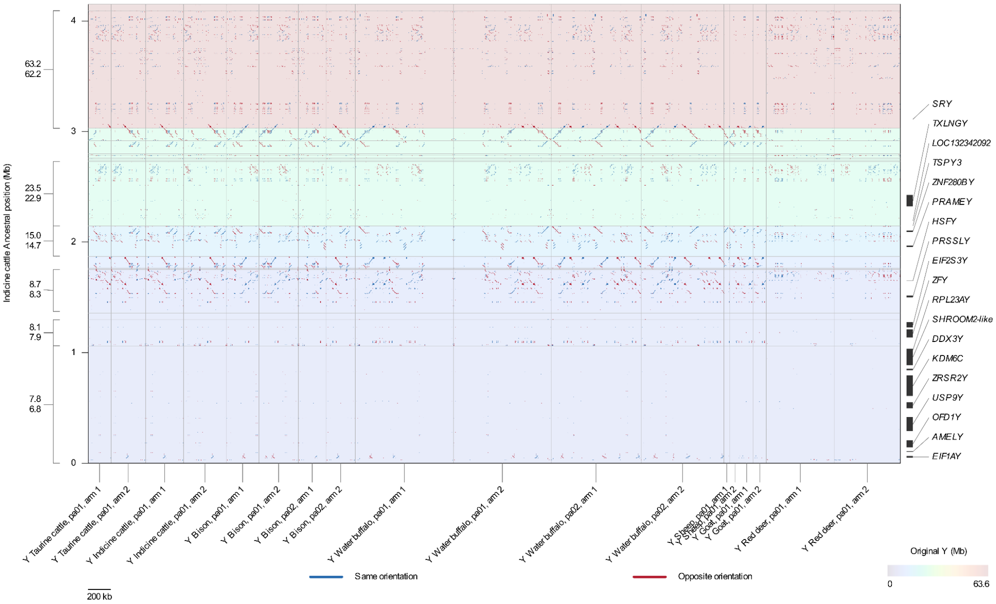

**c**

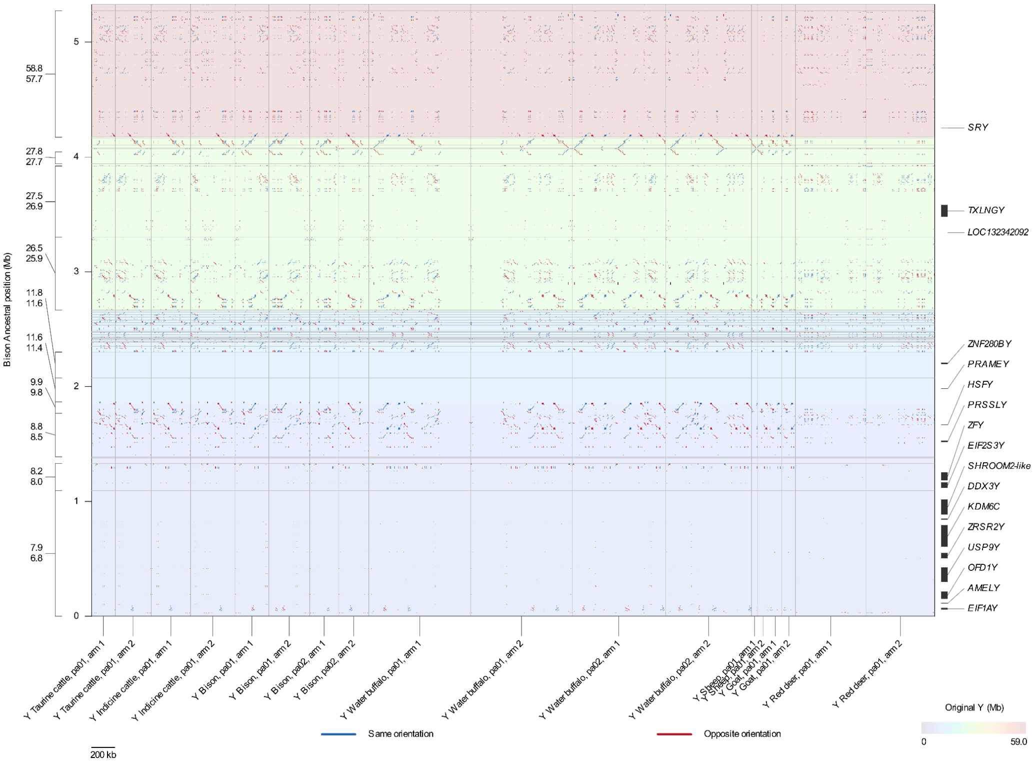


Bison Ancestral position (Mb)
5
4
3
2
1
0
58.8
57.7
27.8
27.7
27.5
26.9
26.5
25.9
11.8
11.6
11.6
11.4
9.9
9.8
8.8
8.5
8.2
8.0
7.9
6.8
SRY
TXLNGY
LOC132342092
ZNF280BY
PRAMEY
HSFY
PRSSLY
ZFY
EIF2S3Y
SHROOM2-like
DDX3Y
KDM6C
ZRSR2Y
USP9Y
OFD1Y
AMELY
EIF1AY
Y Taurine cattle, pa01, arm 1
Y Taurine cattle, pa01, arm 2
Y Indicine cattle, pa01, arm 1
Y Indicine cattle, pa01, arm 2
Y Bison, pa01, arm 1
Y Bison, pa01, arm 2
Y Bison, pa02, arm 1
Y Bison, pa02, arm 2
Y Water buffalo, pa01, arm 1
Y Water buffalo, pa01, arm 2
Y Water buffalo, pa02, arm 1
Y Water buffalo, pa02, arm 2
Y Sheep, pa01, arm 1
Y Sheep, pa01, arm 2
Y Goat, pa01, arm 1
Y Goat, pa01, arm 2
Y Red deer, pa01, arm 1
Y Red deer, pa01, arm 2
200 kb
Same orientation
Opposite orientation
Original Y (Mb)
0
59.0


**d**

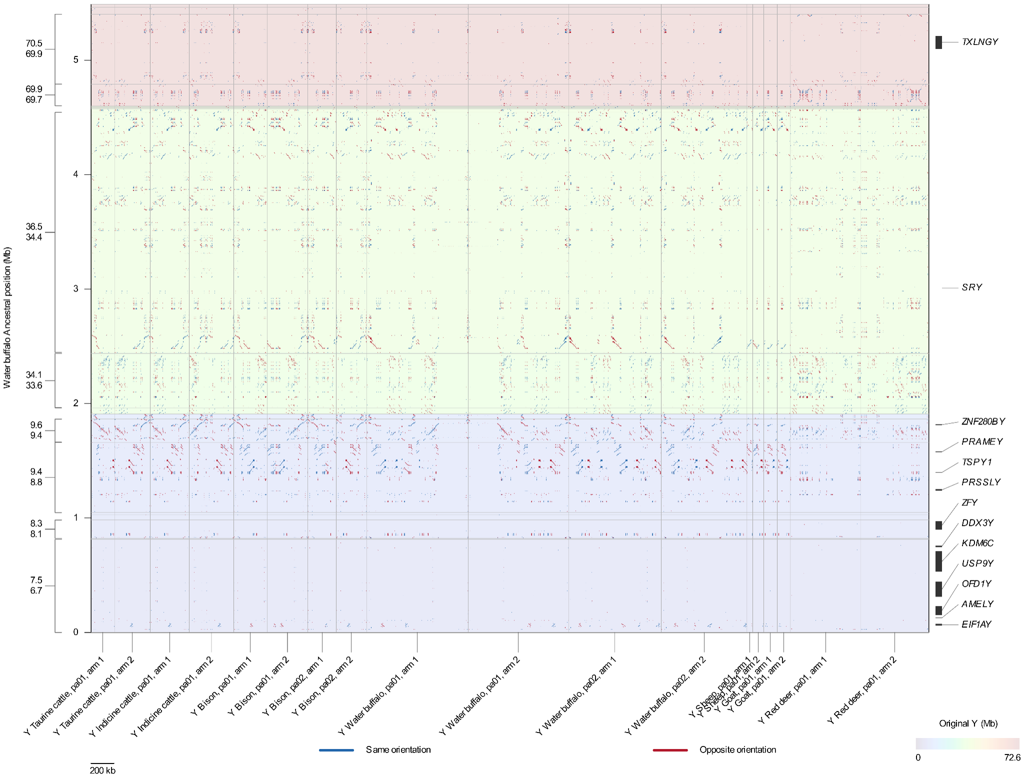


Water buffalo Ancestral position (Mb)
5
4
3
2
1
0
70.5
69.9
69.9
69.7
36.5
34.4
34.1
33.6
9.6
9.4
9.4
8.8
8.3
8.1
7.5
6.7
TXLNGY
SRY
ZNF280BY
PRAMEY
TSPY1
PRSSLY
ZFY
DDX3Y
KDM6C
USP9Y
OFD1Y
AMELY
EIF1AY
Y Taurine cattle, pa01, arm 1
Y Taurine cattle, pa01, arm 2
Y Indicine cattle, pa01, arm 1
Y Indicine cattle, pa01, arm 2
Y Bison, pa01, arm 1
Y Bison, pa01, arm 2
Y Bison, pa02, arm 1
Y Bison, pa02, arm 2
Y Water buffalo, pa01, arm 1
Y Water buffalo, pa01, arm 2
Y Water buffalo, pa02, arm 1
Y Water buffalo, pa02, arm 2
Y Sheep, pa01, arm 1
Y Sheep, pa01, arm 2
Y Goat, pa01, arm 1
Y Goat, pa01, arm 2
Y Red deer, pa01, arm 1
Y Red deer, pa01, arm 2
200 kb
Same orientation
Opposite orientation
Original Y (Mb)
0
72.6

**Fig. S12. Pairwise alignments of palindrome arms and phylogeny of Y-linked arms in seven ruminant species.**
**a**, LASTZ dot plot of 20 representative X-linked palindrome arms from the four bovine species. **b**, Corresponding dot plot of 18 representative Y-linked palindrome arms from all seven species. Both X and Y axes use the same scale. Grey lines separate arms. Blue and red segments indicate alignments in the same and opposite orientations, respectively. Alignments are mirrored across the diagonal, with self-comparisons omitted. **c**, Maximum-likelihood phylogeny of the 18 representative Y-linked palindrome arms shown in b. Node labels indicate ultrafast bootstrap support (%) based on 10,000 replicates. **d**, Maximum-likelihood phylogeny of all 503 Y-linked palindrome arms, with red deer arms as the outgroup. Branches with ultrafast bootstrap support ≤95% (1,000 replicates) were collapsed; black dots indicate support >95%. The inner colored ring indicates species, outer indicates relative positions within each array, and tip labels give the array identifier and genomic coordinates. For cattle and bison arms, squares, triangles, diamonds and crosses indicate assignment to *TSPY1*-anchor lineage TA1 only, TA2 only, both lineages (**Fig. S15**) or neither lineage, respectively.

**a**

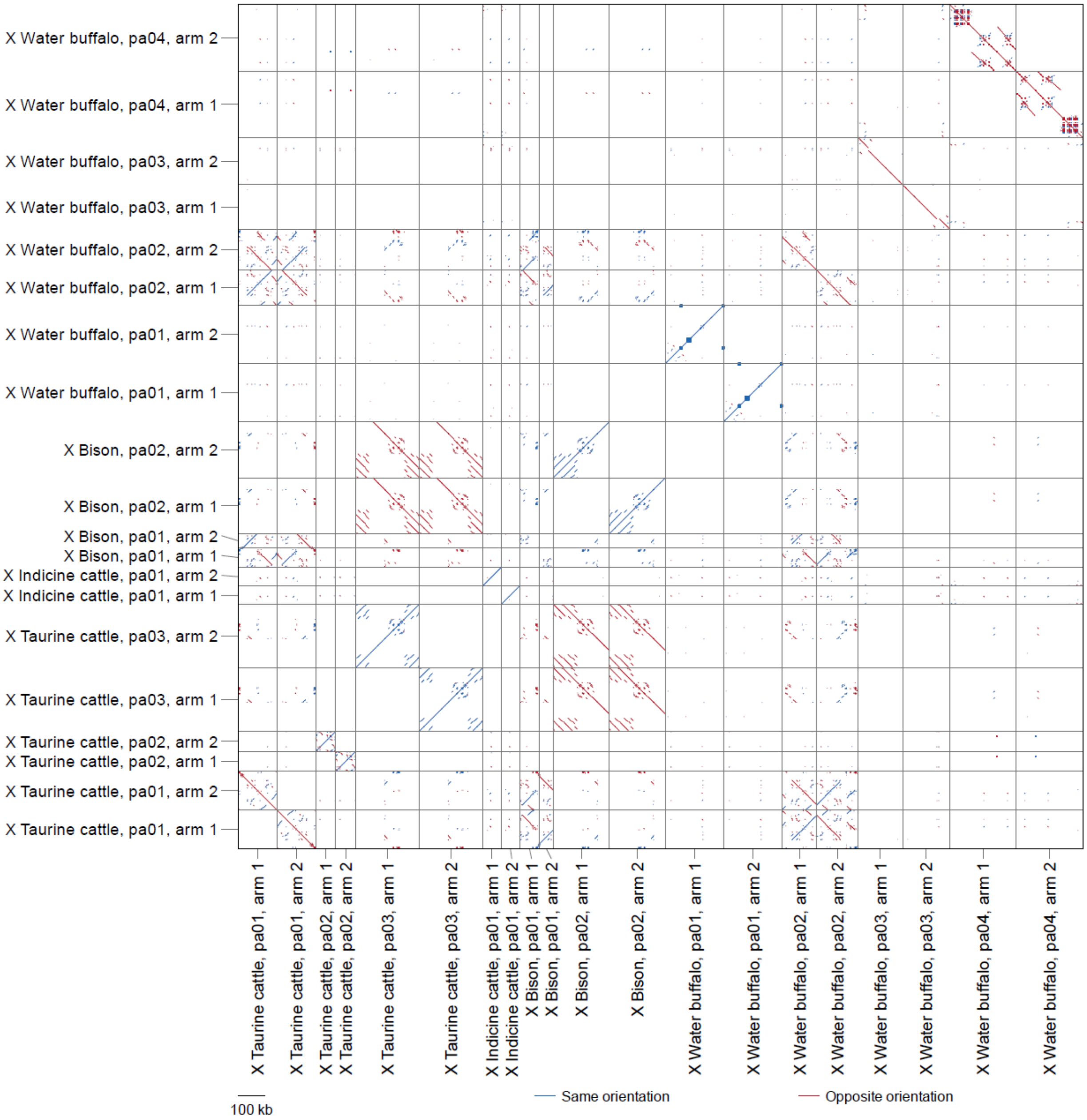

X Water buffalo, pa04, arm 2
X Water buffalo, pa04, arm 1
X Water buffalo, pa03, arm 2
X Water buffalo, pa03, arm 1
X Water buffalo, pa02, arm 2
X Water buffalo, pa02, arm 1
X Water buffalo, pa01, arm 2
X Water buffalo, pa01, arm 1
X Bison, pa02, arm 2
X Bison, pa02, arm 1
X Bison, pa01, arm 2
X Bison, pa01, arm 1
X Indicine cattle, pa01, arm 2
X Indicine cattle, pa01, arm 1
X Taurine cattle, pa03, arm 2
X Taurine cattle, pa03, arm 1
X Taurine cattle, pa02, arm 2
X Taurine cattle, pa02, arm 1
X Taurine cattle, pa01, arm 2
X Taurine cattle, pa01, arm 1
X Taurine cattle, pa01, arm 1
X Taurine cattle, pa01, arm 2
X Taurine cattle, pa02, arm 1
X Taurine cattle, pa02, arm 2
X Taurine cattle, pa03, arm 1
X Taurine cattle, pa03, arm 2
X Indicine cattle, pa01, arm 1
X Indicine cattle, pa01, arm 2
X Bison, pa01, arm 1
X Bison, pa01, arm 2
X Bison, pa02, arm 1
X Bison, pa02, arm 2
X Water buffalo, pa01, arm 1
X Water buffalo, pa01, arm 2
X Water buffalo, pa02, arm 1
X Water buffalo, pa02, arm 2
X Water buffalo, pa03, arm 1
X Water buffalo, pa03, arm 2
X Water buffalo, pa04, arm 1
X Water buffalo, pa04, arm 2
100 kb
Same orientation
Opposite orientation

**b**

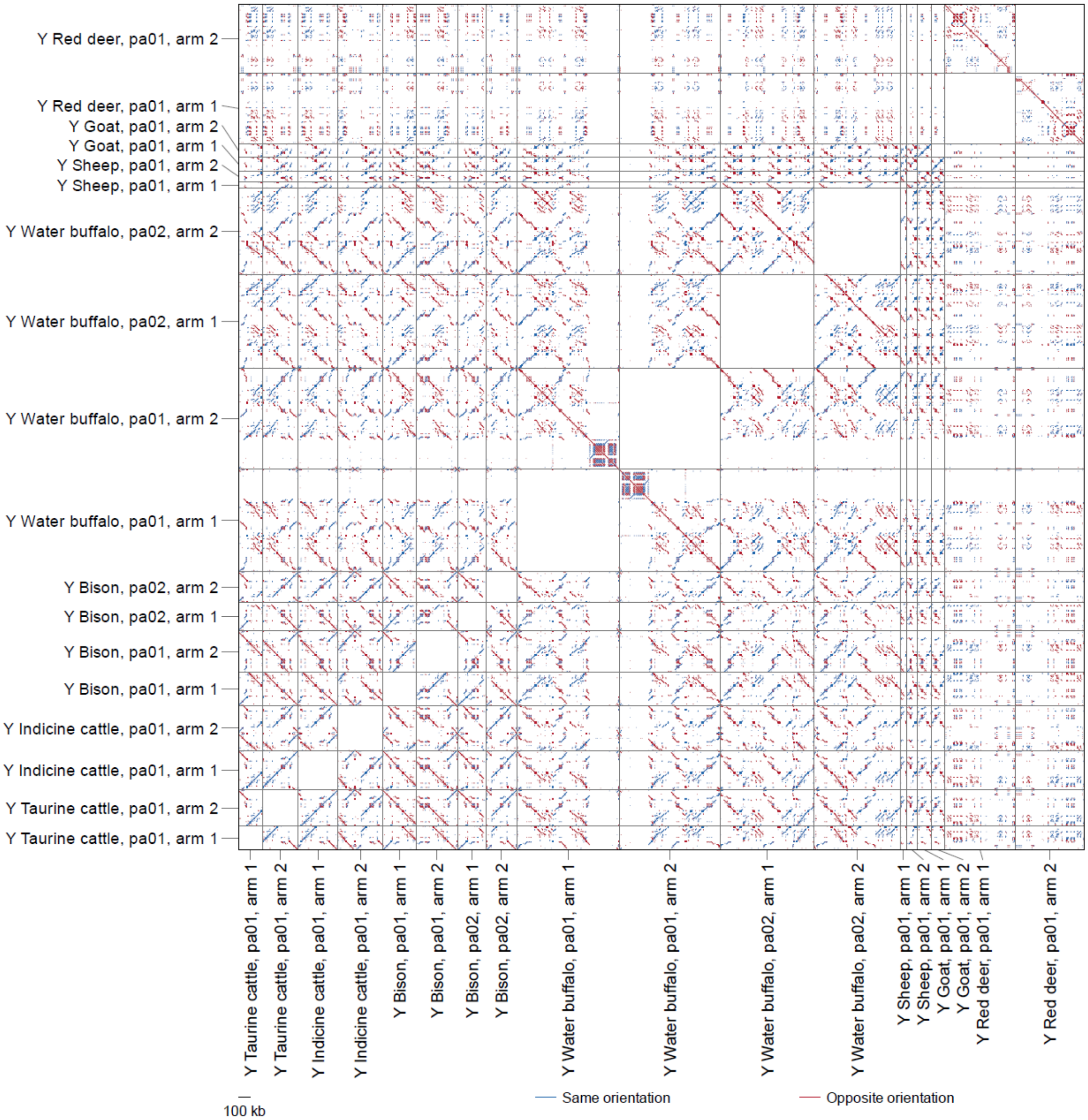

Y Red deer, pa01, arm 2
Y Red deer, pa01, arm 1
Y Goat, pa01, arm 2
Y Goat, pa01, arm 1
Y Sheep, pa01, arm 2
Y Sheep, pa01, arm 1
Y Water buffalo, pa02, arm 2
Y Water buffalo, pa02, arm 1
Y Water buffalo, pa01, arm 2
Y Water buffalo, pa01, arm 1
Y Bison, pa02, arm 2
Y Bison, pa02, arm 1
Y Bison, pa01, arm 2
Y Bison, pa01, arm 1
Y Indicine cattle, pa01, arm 2
Y Indicine cattle, pa01, arm 1
Y Taurine cattle, pa01, arm 2
Y Taurine cattle, pa01, arm 1
Y Taurine cattle, pa01, arm 1
Y Taurine cattle, pa01, arm 2
Y Indicine cattle, pa01, arm 1
Y Indicine cattle, pa01, arm 2
Y Bison, pa01, arm 1
Y Bison, pa01, arm 2
Y Bison, pa02, arm 1
Y Bison, pa02, arm 2
Y Water buffalo, pa01, arm 1
Y Water buffalo, pa01, arm 2
Y Water buffalo, pa02, arm 1
Y Water buffalo, pa02, arm 2
Y Sheep, pa01, arm 1
Y Sheep, pa01, arm 2
Y Goat, pa01, arm 1
Y Goat, pa01, arm 2
Y Red deer, pa01, arm 1
Y Red deer, pa01, arm 2
100 kb
Same orientation
Opposite orientation

**c**

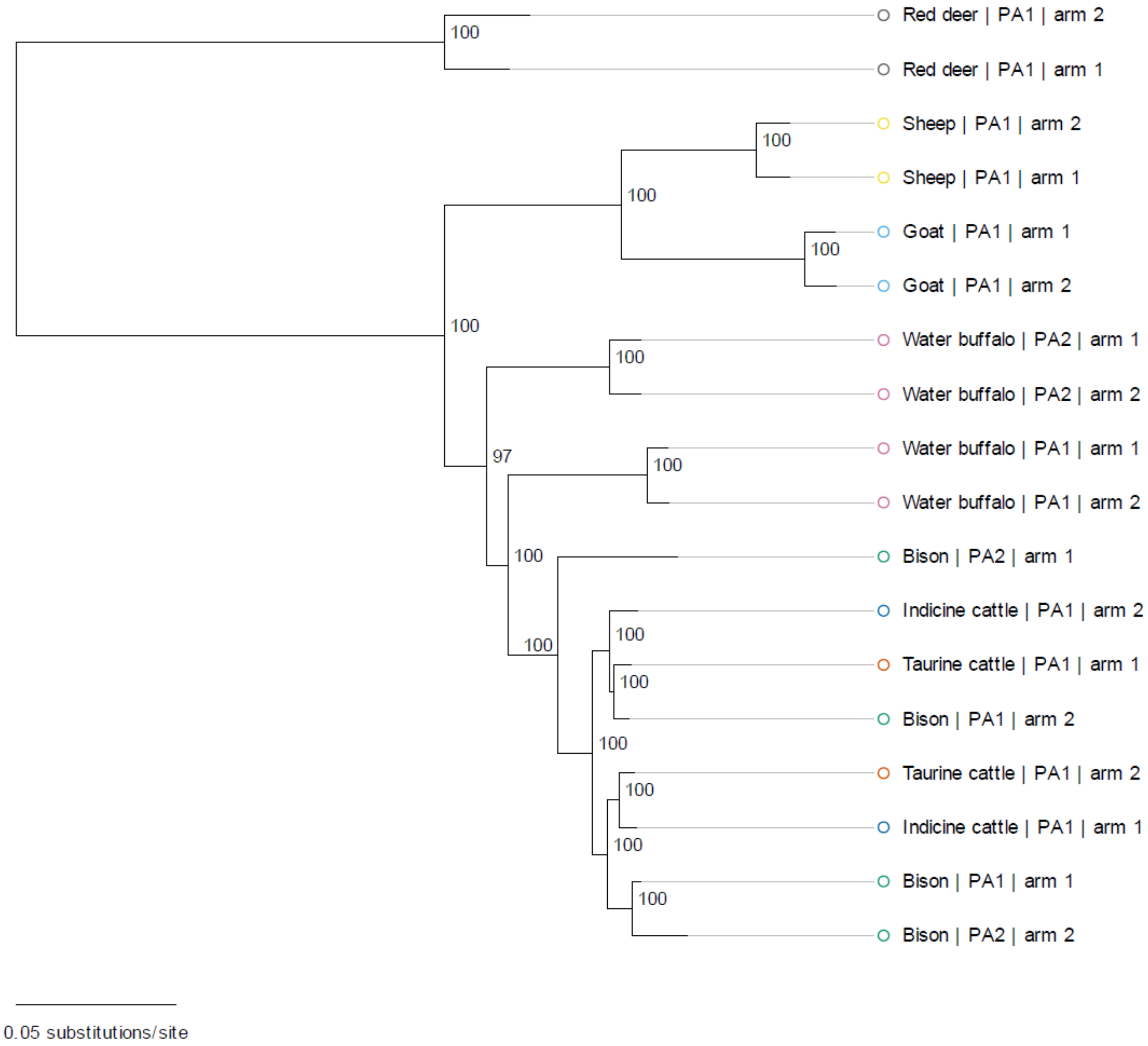

Red deer | PA1 | arm 2
100
Red deer | PA1 | arm 1
Sheep | PA1 | arm 2
100
Sheep | PA1 | arm 1
100
Goat | PA1 | arm 1
100
Goat | PA1 | arm 2
100
Water buffalo | PA2 | arm 1
100
Water buffalo | PA2 | arm 2
97
Water buffalo | PA1 | arm 1
100
Water buffalo | PA1 | arm 2
100
Bison | PA2 | arm 1
100
Indicine cattle | PA1 | arm 2
100
Taurine cattle | PA1 | arm 1
100
Bison | PA1 | arm 2
100
Taurine cattle | PA1 | arm 2
100
Indicine cattle | PA1 | arm 1
100
Bison | PA1 | arm 1
100
Bison | PA2 | arm 2
0.05 substitutions/site

**d**

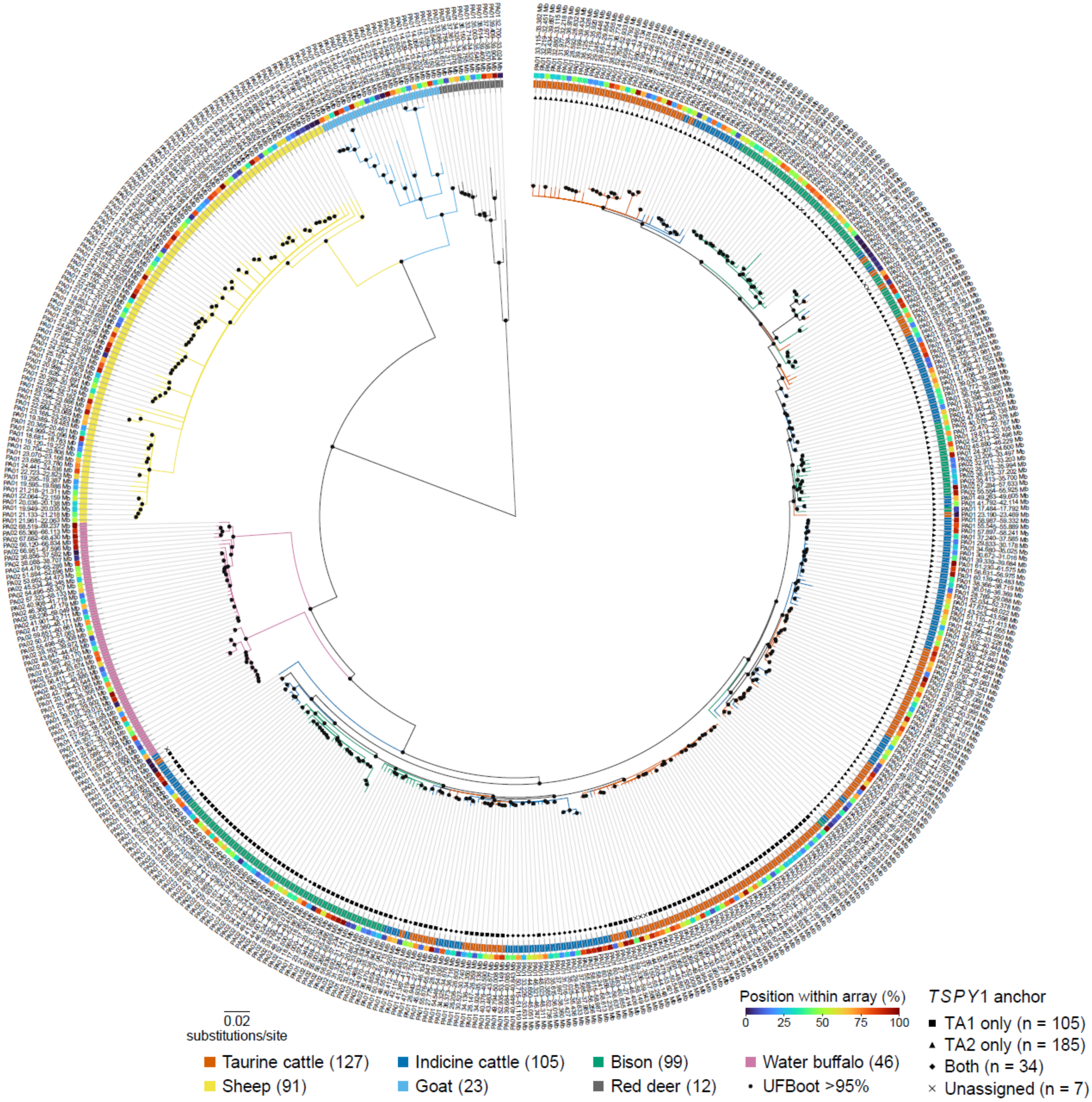

PA01 28.464–28.720 Mb
PA01 28.205–28.462 Mb
PA01 51.725–51.981 Mb
PA01 47.366–47.622 Mb
PA01 51.466–51.723 Mb
PA01 47.108–47.364 Mb
PA01 39.030–39.286 Mb
PA01 38.772–39.028 Mb
PA01 36.764–36.986 Mb
PA01 30.398–30.620 Mb
PA01 48.315–48.507 Mb
PA01 42.845–43.205 Mb
PA02 47.834–48.138 Mb
PA02 40.078–40.376 Mb
PA01 22.470–22.767 Mb
PA01 19.814–20.105 Mb
PA02 52.213–52.496 Mb
PA02 45.880–46.229 Mb
PA01 24.307–24.600 Mb
PA02 33.206–33.497 Mb
PA02 32.911–33.203 Mb
PA02 35.702–35.994 Mb
PA02 36.915–37.202 Mb
PA02 35.413–35.700 Mb
PA02 57.284–57.633 Mb
PA02 55.554–55.925 Mb
PA01 49.263–49.605 Mb
PA01 41.792–42.114 Mb
PA01 17.484–17.792 Mb
PA01 23.190–23.469 Mb
PA01 58.987–59.332 Mb
PA01 55.545–55.889 Mb
PA01 57.897–58.241 Mb
PA01 37.240–37.585 Mb
PA01 29.833–30.178 Mb
PA01 34.680–35.025 Mb
PA01 30.672–31.016 Mb
PA01 39.339–39.684 Mb
PA01 61.230–61.575 Mb
PA01 56.631–56.975 Mb
PA01 60.139–60.483 Mb
PA01 38.366–38.719 Mb
PA01 36.016–36.369 Mb
PA01 28.769–29.088 Mb
PA01 52.034–52.378 Mb
PA01 47.675–48.022 Mb
PA01 43.253–43.598 Mb
PA01 51.110–51.413 Mb
PA01 46.747–47.055 Mb
PA01 44.296–44.650 Mb
PA01 32.872–33.226 Mb
PA01 40.102–40.448 Mb
PA01 48.939–49.281 Mb
PA01 42.502–42.843 Mb
PA01 54.202–54.546 Mb
PA01 54.233–54.549 Mb
PA01 51.165–51.481 Mb
PA01 44.767–45.083 Mb
PA01 47.026–47.343 Mb
PA01 28.033–28.351 Mb
PA01 23.168–23.263 Mb
PA01 19.389–19.483 Mb
PA01 20.365–20.461 Mb
PA01 24.999–25.096 Mb
PA01 18.681–18.783 Mb
PA01 19.120–19.222 Mb
PA01 20.704–20.806 Mb
PA01 23.070–23.166 Mb
PA01 23.685–23.780 Mb
PA01 24.441–24.536 Mb
PA01 22.723–22.823 Mb
PA01 19.295–19.387 Mb
PA01 19.595–19.686 Mb
PA01 21.218–21.311 Mb
PA01 22.064–22.159 Mb
PA01 20.036–20.138 Mb
PA01 19.949–20.035 Mb
PA01 21.133–21.218 Mb
PA01 21.961–22.063 Mb
PA02 68.519–69.237 Mb
PA02 65.366–66.113 Mb
PA02 67.682–68.430 Mb
PA02 66.120–66.834 Mb
PA02 66.951–67.596 Mb
PA02 36.856–37.582 Mb
PA02 38.088–38.707 Mb
PA02 64.476–65.286 Mb
PA02 51.884–52.696 Mb
PA02 53.662–54.473 Mb
PA02 45.534–46.345 Mb
PA02 54.496–55.307 Mb
PA02 57.323–58.133 Mb
PA02 40.908–41.719 Mb
PA02 46.368–47.179 Mb
PA02 58.236–59.049 Mb
PA02 41.901–42.711 Mb
PA02 47.360–48.171 Mb
PA02 59.851–60.661 Mb
PA02 50.273–51.083 Mb
PA02 55.498–56.308 Mb
PA02 39.162–39.972 Mb
PA02 43.647–44.457 Mb
PA02 49.362–50.170 Mb
PA02 61.951–62.760 Mb
PA02 62.864–63.674 Mb
PA02 56.411–57.221 Mb
PA02 40.075–40.885 Mb
PA02 42.734–43.544 Mb
0.02
substitutions/site
Position within array (%)
0
25
50
75
100
*TSPY1* anchor
TA1 only (n = 105)
TA2 only (n = 185)
Both (n = 34)
Unassigned (n = 7)
Taurine cattle (127)
Indicine cattle (105)
Bison (99)
Water buffalo (46)
Sheep (91)
Goat (23)
Red deer (12)
UFBoot >95%

**Fig. S13. Phylogeny-guided reconstruction of ancestral Y-linked palindrome-arm organization.**
We used DESCHRAMBLER to infer ancestral block order from LASTZ alignments of 18 representative Y-linked palindrome arms from seven ruminant species, guided by their maximum-likelihood phylogeny (**Fig. S12c**). Terminal tracks show extant arms and internal tracks show reconstructed fragments. Separate fragments indicate unresolved joins. Matching colors and ribbons identify homologous blocks, and arrowheads indicate orientation. Colored blocks share a linear scale, and grey intervals are square-root compressed. Gene arrows show extant annotations (burgundy) or projections supported by at least two descendant arms (grey). Filled and open arrows denote protein-coding genes and pseudogenes, respectively. Labels beside *TSPY* indicate clades (See **Fig. S20**).

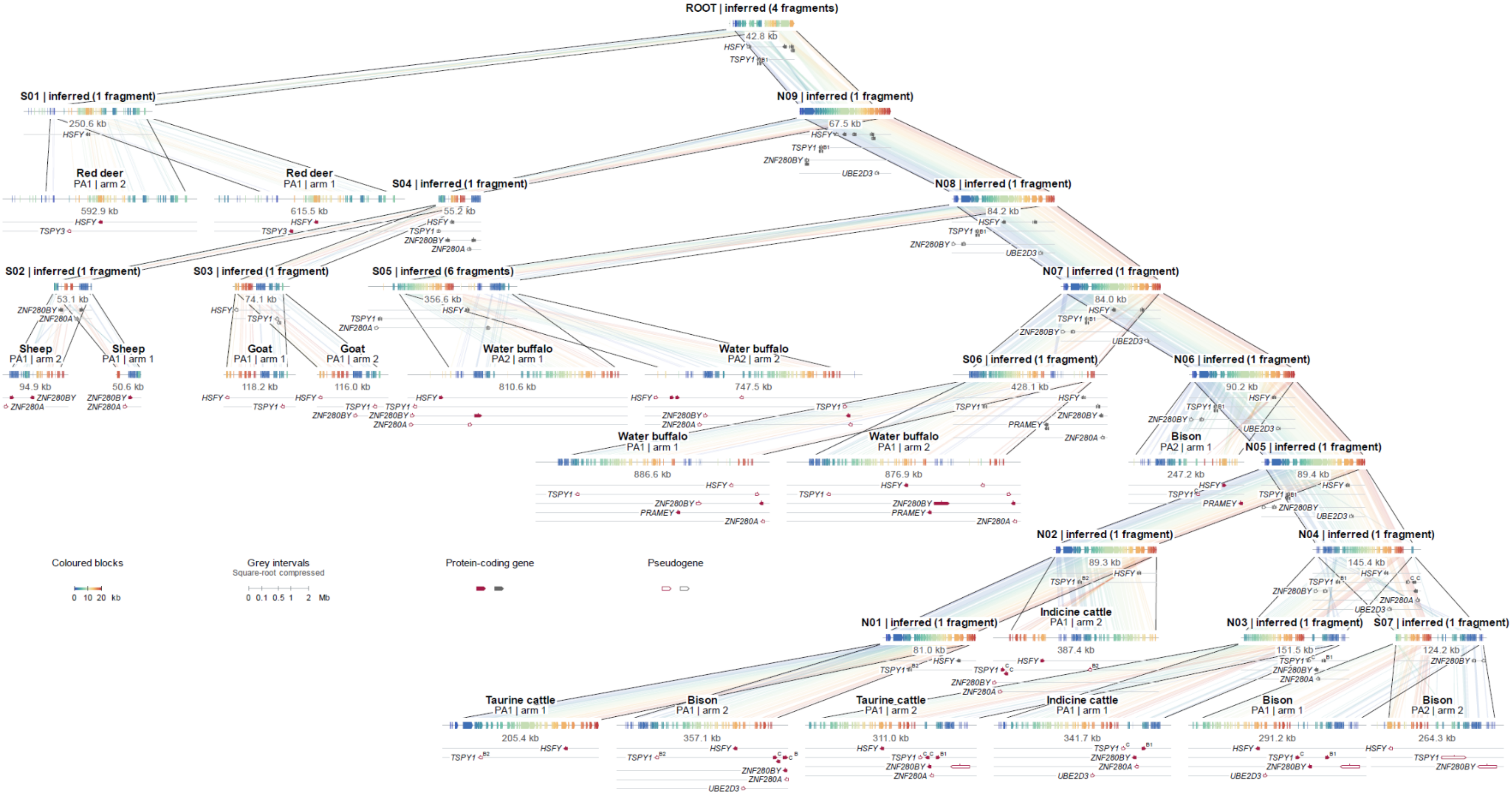

ROOT | inferred (4 fragments)
42.8 kb
HSFY
TSPY1 B1
S01 | inferred (1 fragment)
250.6 kb
HSFY
N09 | inferred (1 fragment)
67.5 kb
HSFY
TSPY1 B1
ZNF280BY
UBE2D3
Red deer
PA1 | arm 2
592.9 kb
HSFY
TSPY3
Red deer
PA1 | arm 1
615.5 kb
HSFY
TSPY3
S04 | inferred (1 fragment)
55.2 kb
HSFY
TSPY1
ZNF280BY
ZNF280A
N08 | inferred (1 fragment)
84.2 kb
HSFY
TSPY1 B1
ZNF280BY
UBE2D3
S02 | inferred (1 fragment)
53.1 kb
ZNF280BY
ZNF280A
S03 | inferred (1 fragment)
74.1 kb
HSFY
TSPY1
S05 | inferred (6 fragments)
356.6 kb
HSFY
TSPY1
ZNF280A
N07 | inferred (1 fragment)
84.0 kb
HSFY
TSPY1 B1
ZNF280BY
UBE2D3
Sheep
PA1 | arm 2
94.9 kb
ZNF280BY
ZNF280A
Sheep
PA1 | arm 1
50.6 kb
ZNF280BY
ZNF280A
Goat
PA1 | arm 1
118.2 kb
HSFY
TSPY1
Goat
PA1 | arm 2
116.0 kb
HSFY
TSPY1
ZNF280BY
Water buffalo
PA2 | arm 1
810.6 kb
HSFY
TSPY1
ZNF280BY
ZNF280A
Water buffalo
PA2 | arm 2
747.5 kb
HSFY
TSPY1
ZNF280BY
ZNF280A
S06 | inferred (1 fragment)
428.1 kb
HSFY
TSPY1
ZNF280BY
PRAMEY
ZNF280A
N06 | inferred (1 fragment)
90.2 kb
HSFY
TSPY1 B1
ZNF280BY
UBE2D3
Water buffalo
PA1 | arm 1
886.6 kb
HSFY
TSPY1
ZNF280BY
PRAMEY
ZNF280A
Water buffalo
PA1 | arm 2
876.9 kb
HSFY
TSPY1
ZNF280BY
PRAMEY
ZNF280A
Bison
PA2 | arm 1
247.2 kb
HSFY
TSPY1 C
PRAMEY
N05 | inferred (1 fragment)
89.4 kb
HSFY
TSPY1 B1
ZNF280BY
UBE2D3
N02 | inferred (1 fragment)
89.3 kb
HSFY
TSPY1 B2
N04 | inferred (1 fragment)
145.4 kb
HSFY
TSPY1 B1 C C
ZNF280BY
ZNF280A
UBE2D3
N01 | inferred (1 fragment)
81.0 kb
HSFY
TSPY1 B2
Indicine cattle
PA1 | arm 2
387.4 kb
HSFY
TSPY1 C C B2
ZNF280BY
ZNF280A
N03 | inferred (1 fragment)
151.5 kb
TSPY1 C B1
ZNF280BY
ZNF280A
S07 | inferred (1 fragment)
124.2 kb
ZNF280BY
Taurine cattle
PA1 | arm 1
205.4 kb
HSFY
TSPY1 B2
Bison
PA1 | arm 2
357.1 kb
HSFY
TSPY1 B2 C C B
ZNF280BY
ZNF280A
UBE2D3
Taurine cattle
PA1 | arm 2
311.0 kb
HSFY
TSPY1 C C B1
ZNF280BY
ZNF280A
Indicine cattle
PA1 | arm 1
341.7 kb
TSPY1 C B1
ZNF280BY
ZNF280A
UBE2D3
Bison
PA1 | arm 1
291.2 kb
HSFY
TSPY1 C B1
ZNF280BY
UBE2D3
Bison
PA2 | arm 2
264.3 kb
HSFY
TSPY1
ZNF280BY
Coloured blocks
0 10 20 kb
Grey intervals
Square-root compressed
0 0.1 0.5 1 2 Mb
Protein-coding gene
Pseudogene

**Fig. S14. Pairwise divergence among *TSPY1* and *HSFY* anchor loci in cattle and bison.**
**a**, Pairwise divergence among *TSPY1* and *HSFY* anchor loci ordered by chromosomal position. The *TSPY1* (left) and *HSFY* (right) anchors, defined in **Fig. S9c**, were mapped with Minimap2 [4] to the palindromic arrays of taurine cattle, indicine cattle, and bison. Overlapping alignments were collapsed into single loci, and loci recovering at least 80% of the query were retained, yielding 463 *TSPY1* loci (taurine, 146; indicine, 169; bison pa01, 36; bison pa02, 112) and 279 *HSFY* loci (taurine, 128; indicine, 92; bison pa01, 17; bison pa02, 42). Cell values show pairwise maximum-likelihood distances estimated under GTR+F+I+R5 from a 91,268-column MAFFT [5] alignment for *TSPY1* and under GTR+F+R4 from a 38,541-column MAFFT alignment for *HSFY*. The strip above each matrix indicates species. Rows and columns are ordered by array and, within each array, by chromosomal position. Axis labels indicate the number of loci, with the number located within called palindrome arms shown in parentheses. **b**, Sequence divergence within and between major clades of the *TSPY1* and *HSFY* anchors. Pairwise sequence divergence within and between the two major clades identified from the midpoint-rooted maximum-likelihood tree of each anchor, shown for all three species pooled and for each species separately. Minor branches containing fewer than 20 tips were disregarded when defining the two major clades. Distances are uncorrected p-distances calculated with pairwise deletion. Boxplots summarize all pairwise distances, whereas points show a random sample of up to 2,000 pairs per category. Between-clade divergence was substantially greater than within-clade divergence for *TSPY1*, whereas *HSFY* showed similar within- and between-clade divergence. Bison contained only one major *HSFY* clade and therefore for bison we show only within-clade comparisons.

**a**

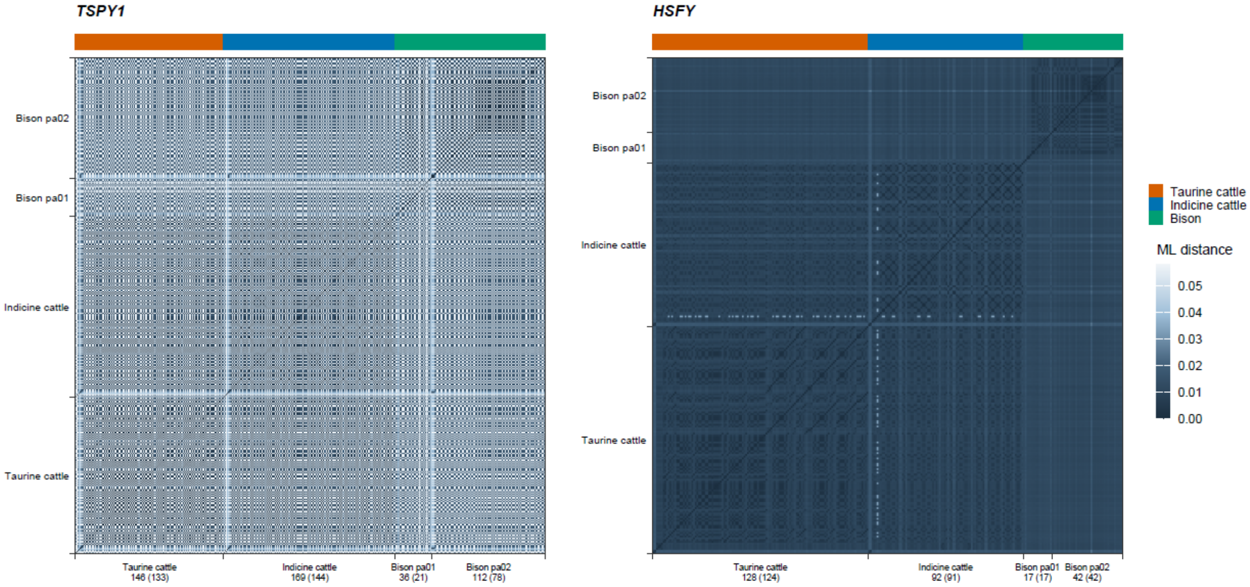

**b**

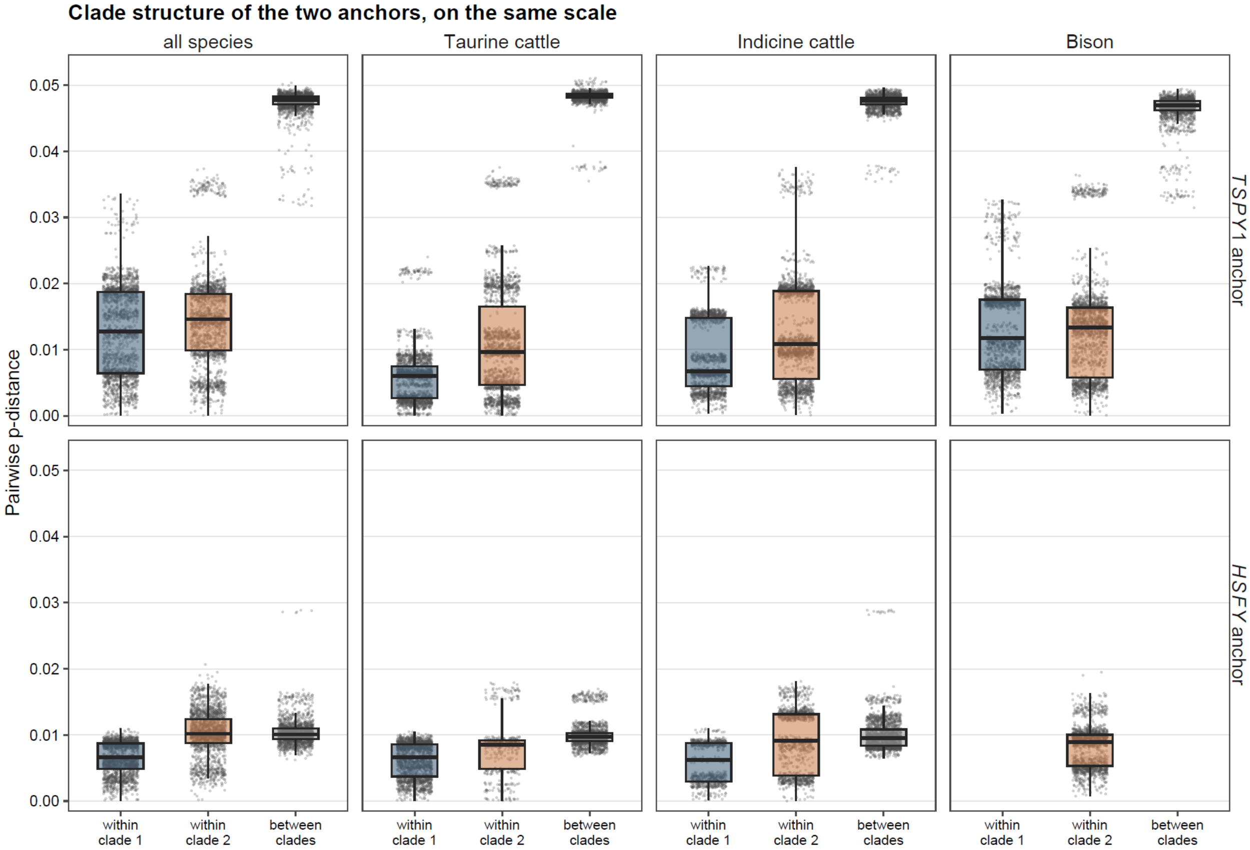

Clade structure of the two anchors, on the same scale
all species
Taurine cattle
Indicine cattle
Bison
Pairwise p-distance
0.05
0.04
0.03
0.02
0.01
0.00
*TSPY1* anchor
0.05
0.04
0.03
0.02
0.01
0.00
*HSFY* anchor
within clade 1
within clade 2
between clades
within clade 1
within clade 2
between clades
within clade 1
within clade 2
between clades
within clade 1
within clade 2
between clades

**Fig. S15. Maximum-likelihood phylogenies of *TSPY1* and *HSFY* anchor loci in cattle and bison.**

The *TSPY1* (left) and *HSFY* (right) anchor loci and alignments described in **Fig. S14** were used to infer the maximum-likelihood trees. Trees were midpoint-rooted, with 1,000 ultrafast bootstrap replicates. Filled and open circles indicate bootstrap support of ≥95% and 80-94%, respectively. Tips are colored by species. Scale bars, substitutions per site. Brackets indicate the two major *TSPY1* anchor clades (TA1 and TA2; five anchors unassigned), and the color strip indicates *TSPY1* gene lineages (**Fig. S21**).

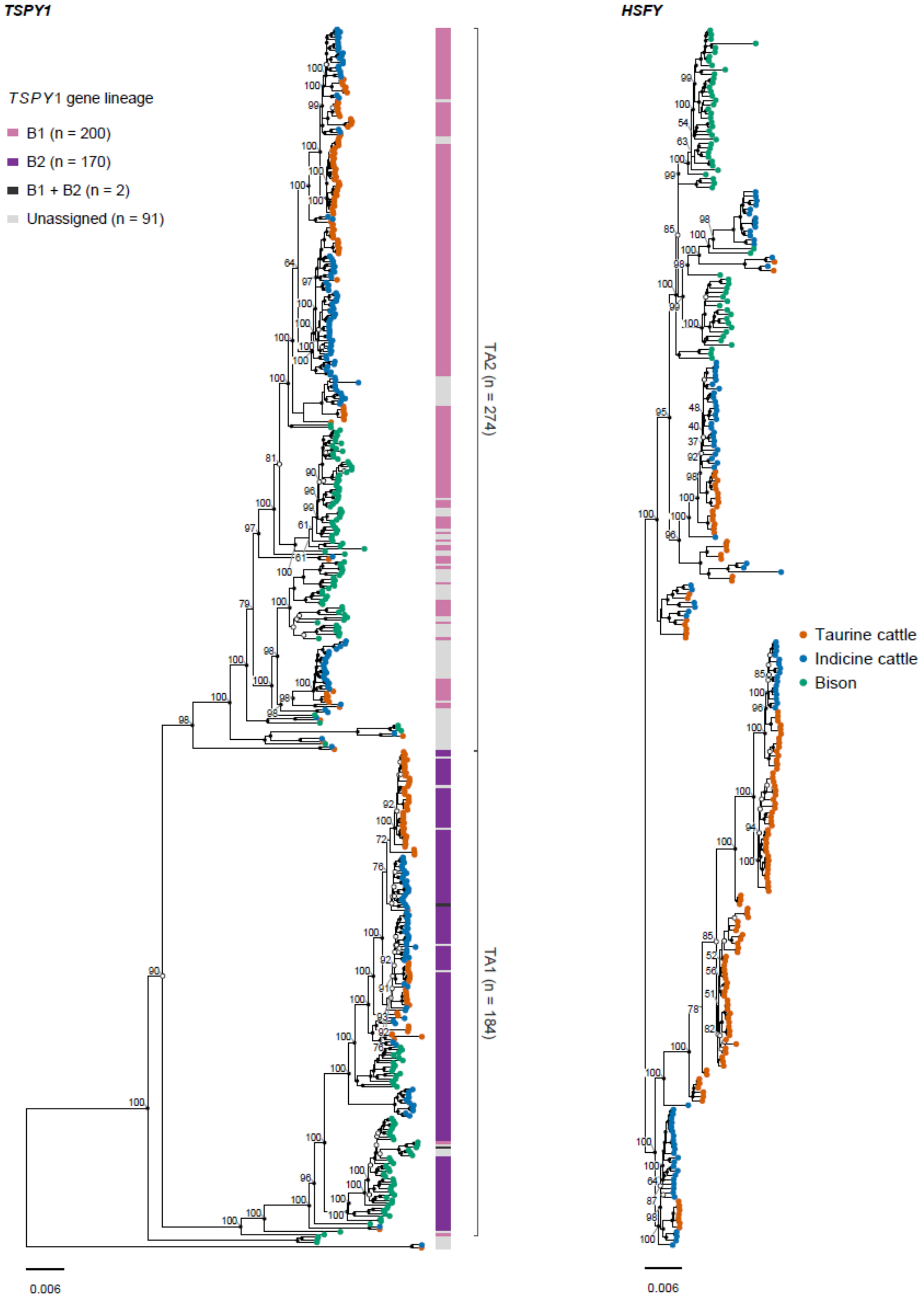

**Fig. S16. Copy numbers and densities of protein-coding genes and pseudogenes across sex-chromosome sequence classes.**
**a,** Copy numbers of protein-coding genes (left) and pseudogenes (right). Within each panel, X-linked and Y-linked copies are shown separately for each species. Colors indicate sequence classes. **b**, Densities of protein-coding genes and pseudogenes on the X (left) and Y (right) chromosomes. Filled and open circles indicate protein-coding genes and pseudogenes, respectively. Colors indicate species. Density is the number of copies per Mb of each sequence class. Horizontal lines indicate medians across species. The y-axis uses a log10(density + 1) scale, with tick labels showing the original density values.

**a**

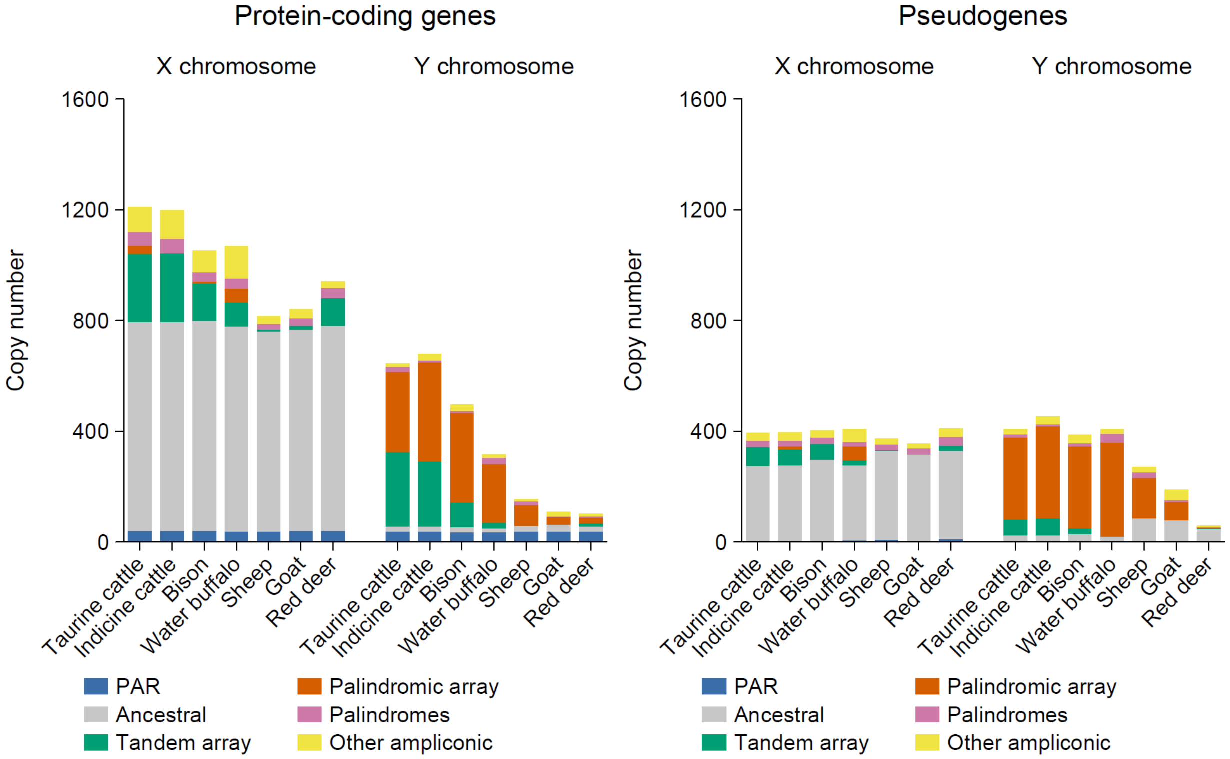

**b**

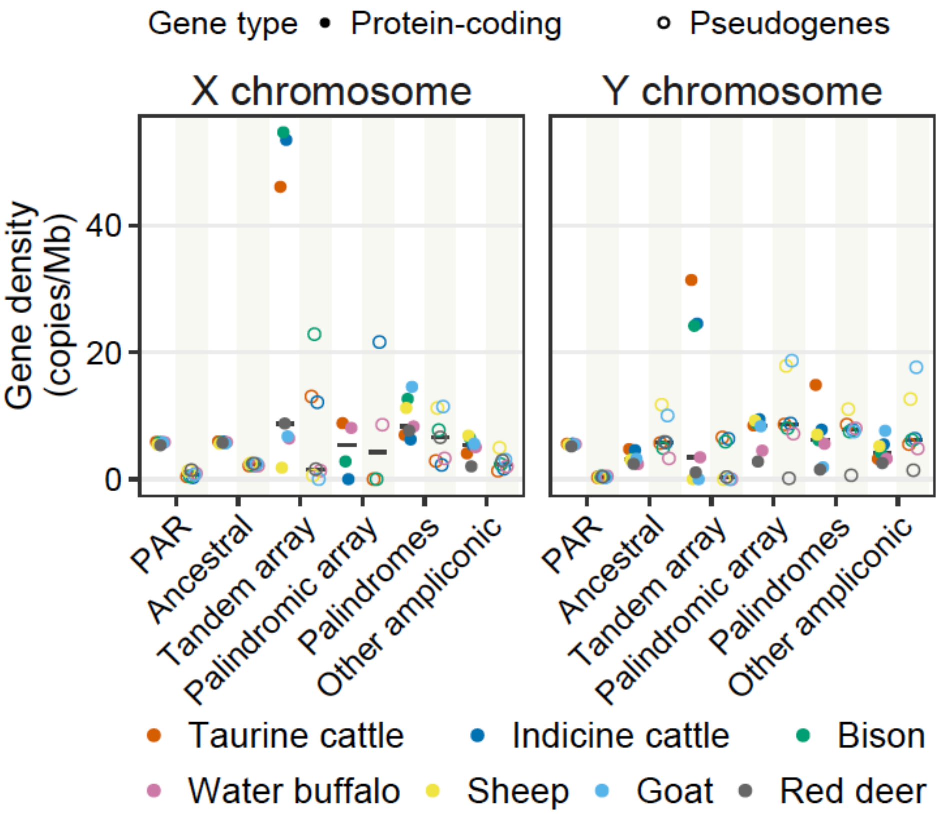

Gene type
Protein-coding
Pseudogenes
X chromosome
Y chromosome
Gene density (copies/Mb)
40
20
0
PAR
Ancestral
Tandem array
Palindromic array
Palindromes
Other ampliconic
PAR
Ancestral
Tandem array
Palindromic array
Palindromes
Other ampliconic
Taurine cattle
Indicine cattle
Bison
Water buffalo
Sheep
Goat
Red deer

**Fig. S17. Evolutionary strata and chromosomal distribution of Y-linked gametologs.**
**a**, Evolutionary strata. X-Y synonymous divergence ($d_S$) is plotted against X-chromosome position normalized by chromosome length. Six ruminant species: including taurine cattle, indicine cattle, bison, sheep, goat and red deer (left) and water buffalo (right). Points show median normalized positions and median $d_S$ values across species for each ancestral gametolog. Horizontal and vertical whiskers show the corresponding minimum to maximum ranges. PAR genes in the left panel are shown for taurine cattle only. Colors indicate PAR genes and strata 1 and 3. For gametologs with multiple Y copies, the median $d_S$ within each species was used. Saturated *SOX3–SRY* estimates are displayed as open diamonds at $d_S = 1.5$, with median $d_S$ values in parentheses. **b**, Chromosomal positions of Y-linked gametologs across seven ruminant species. Gray lines connect copies belonging to the same family between adjacent species. Chromosome bars are colored by sequence class (PAR, Ancestral, Tandem array, Palindromic array, Palindromes and Other ampliconic). *SRY* is shown in bold.

**a**

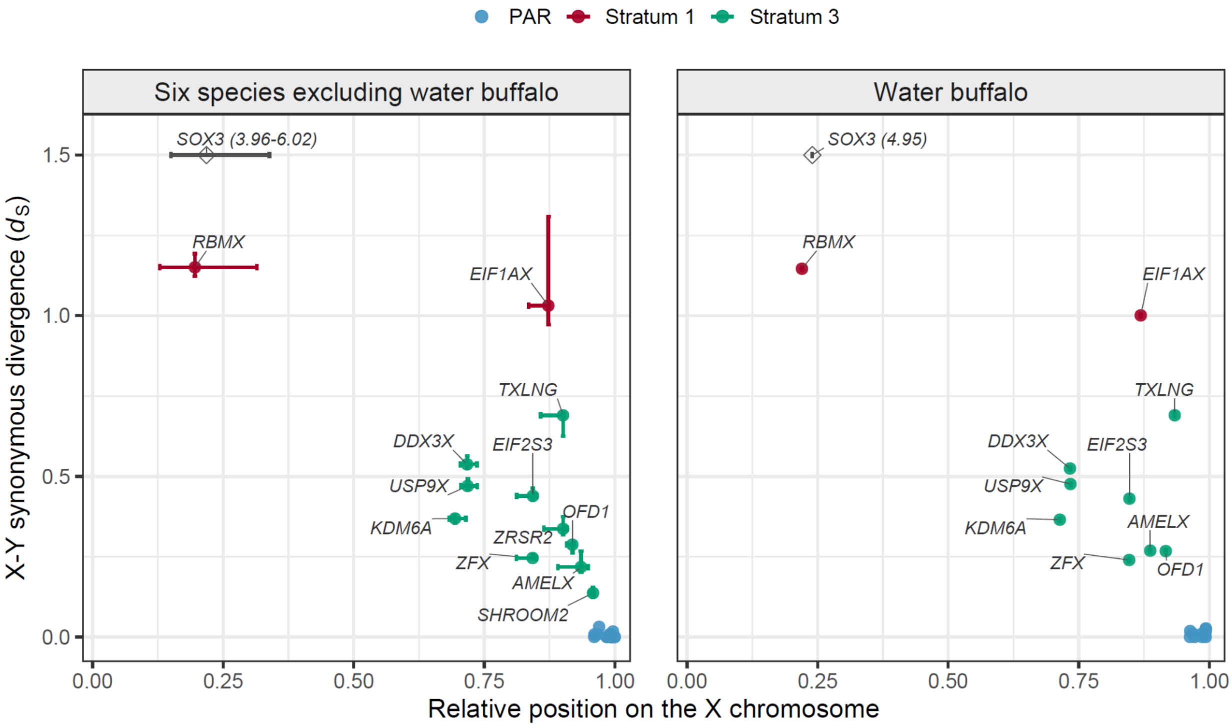

**b**

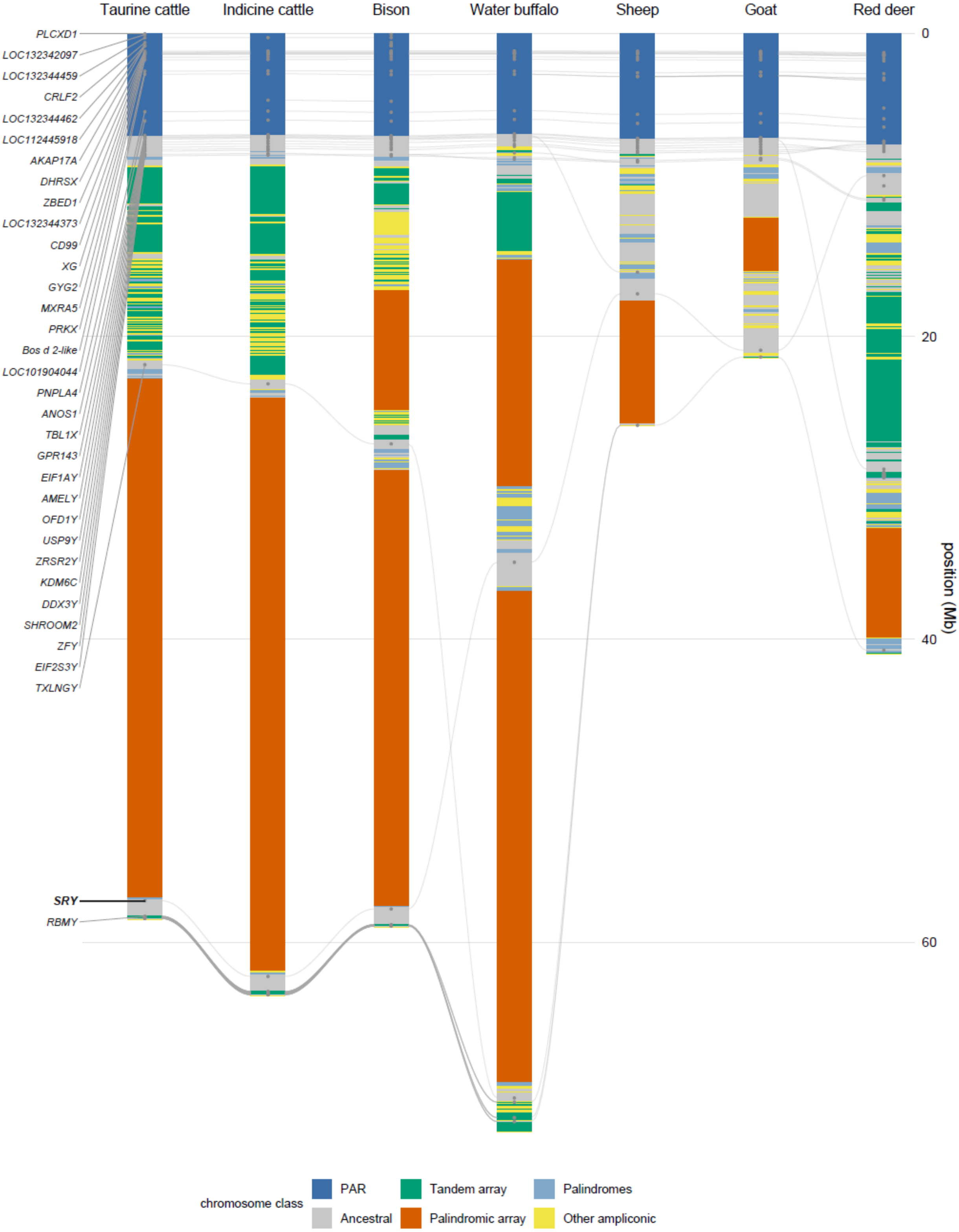

Taurine cattle
Indicine cattle
Bison
Water buffalo
Sheep
Goat
Red deer
PLCXD1
LOC132342097
LOC132344459
CRLF2
LOC132344462
LOC112445918
AKAP17A
DHRSX
ZBED1
LOC132344373
CD99
XG
GYG2
MXRA5
PRKX
Bos d 2-like
LOC101904044
PNPLA4
ANOS1
TBL1X
GPR143
EIF1AY
AMELY
OFD1Y
USP9Y
ZRSR2Y
KDM6C
DDX3Y
SHROOM2
ZFY
EIF2S3Y
TXLNGY
SRY
RBMY
0
20
40
60
position (Mb)
chromosome class
PAR
Ancestral
Tandem array
Palindromic array
Palindromes
Other ampliconic

**Fig. S18. Maximum-likelihood phylogenies of X-linked multicopy gene families.**
**a**, *LOC112445065* (*GMCL1*-like). **b**, *MAGE*. **c**, *LOC781841* (*TNP3*-like). **d**, *LOC132344368*. **e**, *PRDM7*/*PRDM9*-like and *ZNF75D*. Tip colors indicate species, and tip shapes indicate the sequence class containing each copy (as shown in Sequence class). Shaded clades indicate groups selected for selection analyses (Selected clade) for *MAGE*, *PRDM7*/*PRDM9*-like and *ZNF75D* families. Bootstrap support (1,000 replicates) is shown for clades containing at least 30 sequences and having support of at least 95%. Scale bars indicate substitutions per site.

**a**

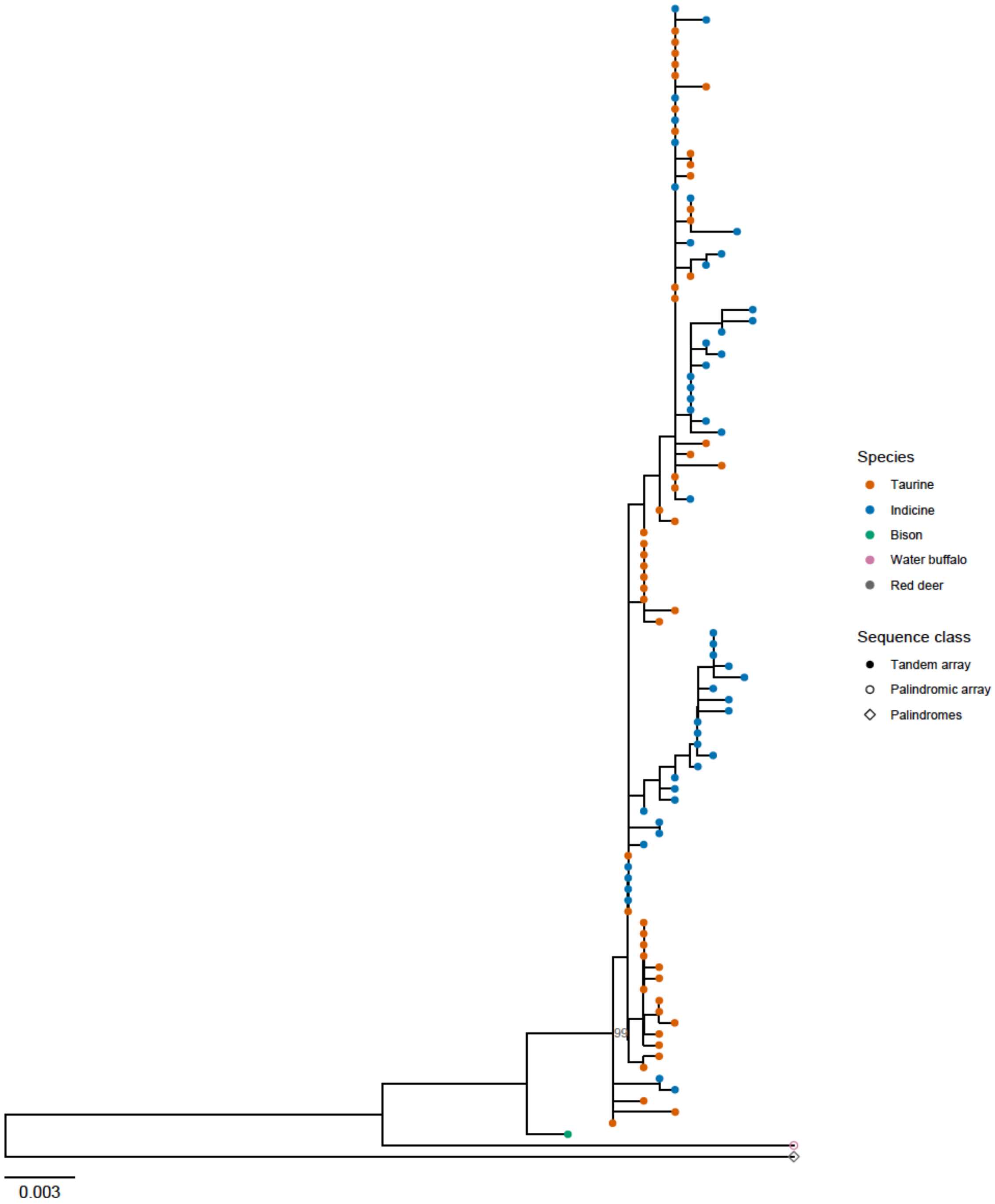

**b**

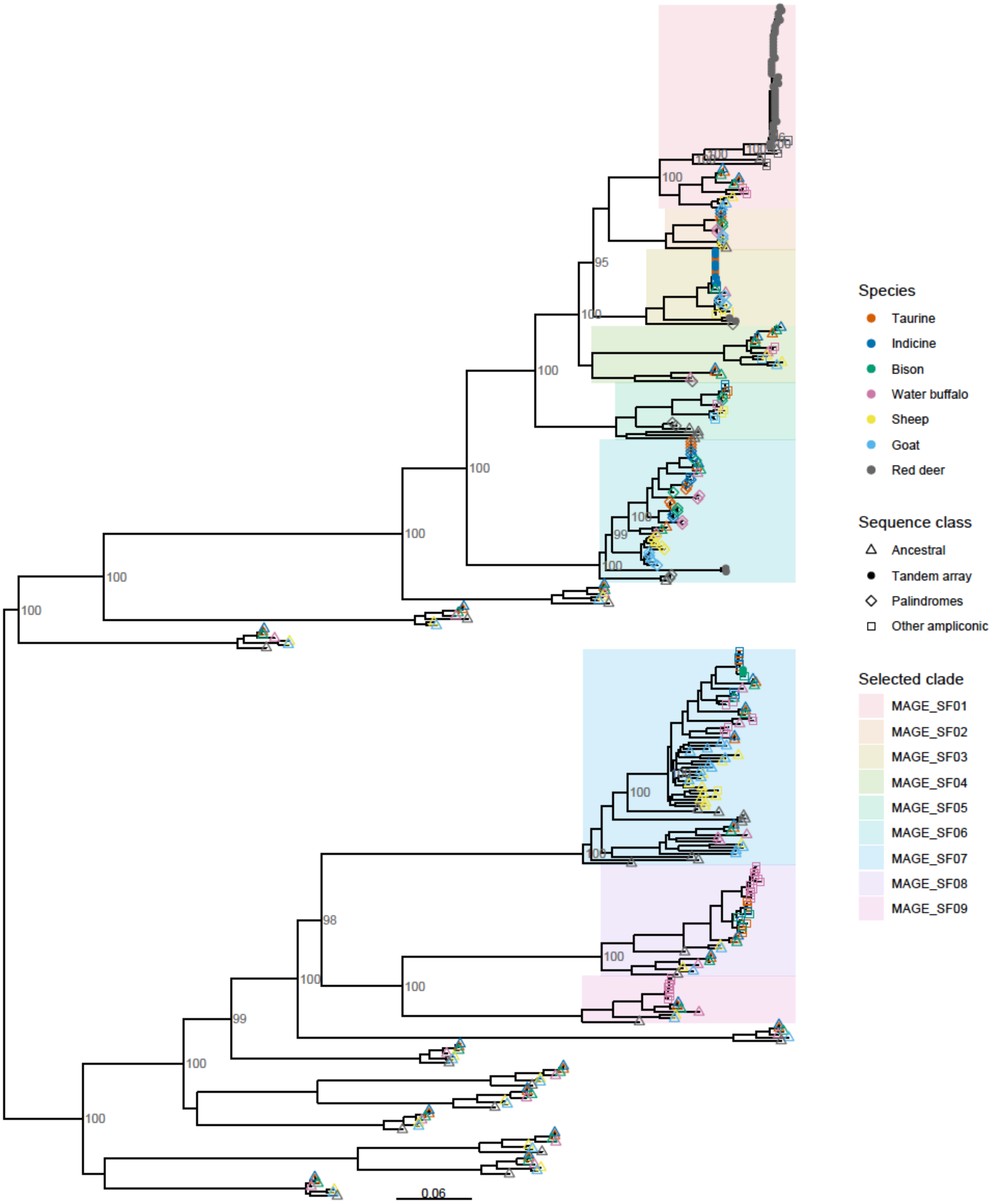

100
100
100
100
95
100
100
100
100
99
100
100
100
100
100
100
100
98
100
100
100
99
100
100
0.06
Species
Taurine
Indicine
Bison
Water buffalo
Sheep
Goat
Red deer
Sequence class
Ancestral
Tandem array
Palindromes
Other ampliconic
Selected clade
MAGE_SF01
MAGE_SF02
MAGE_SF03
MAGE_SF04
MAGE_SF05
MAGE_SF06
MAGE_SF07
MAGE_SF08
MAGE_SF09

**c**

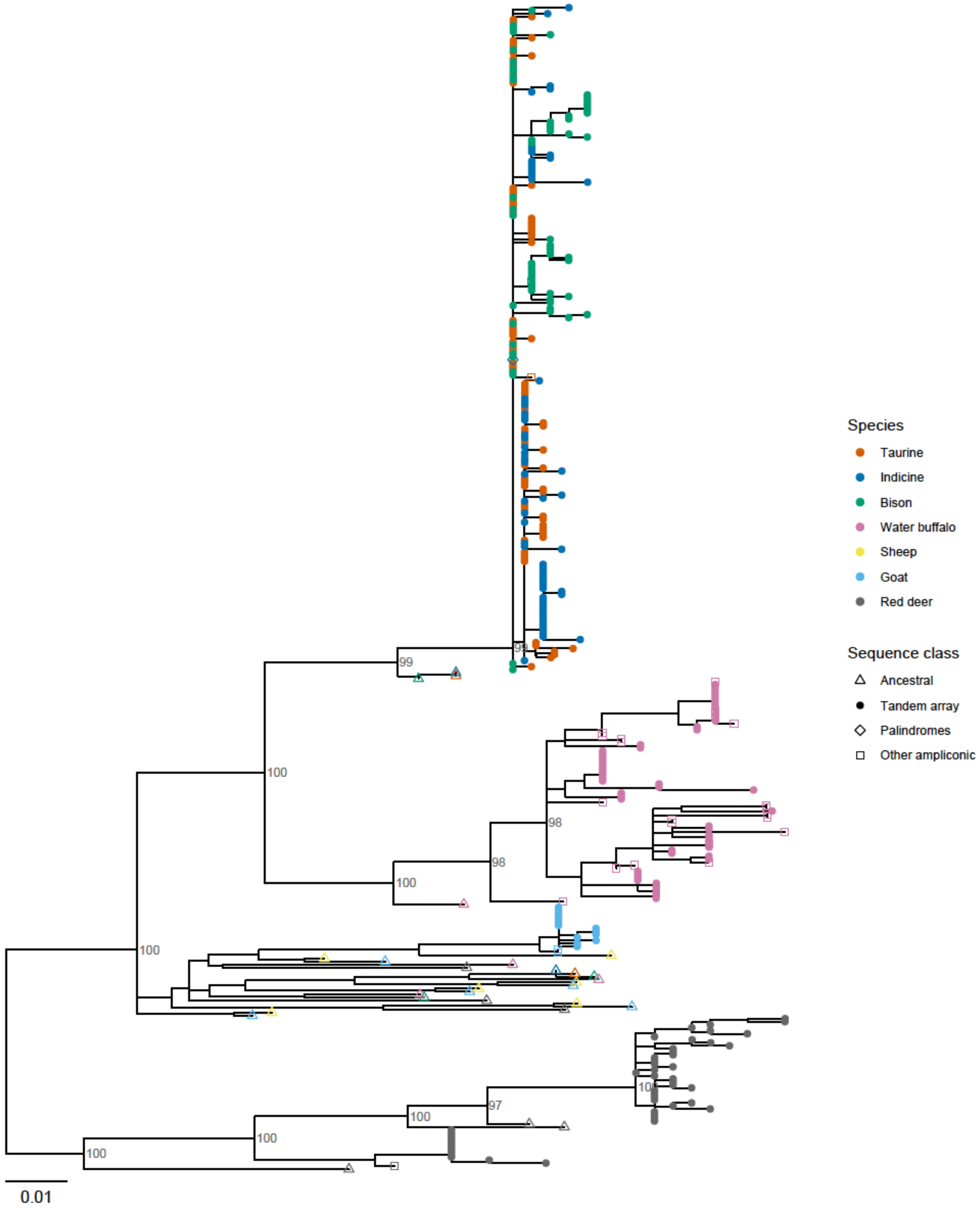

99
99
100
98
98
100
100
100
97
100
100
100
0.01
Species
Taurine
Indicine
Bison
Water buffalo
Sheep
Goat
Red deer
Sequence class
Ancestral
Tandem array
Palindromes
Other ampliconic

**d**

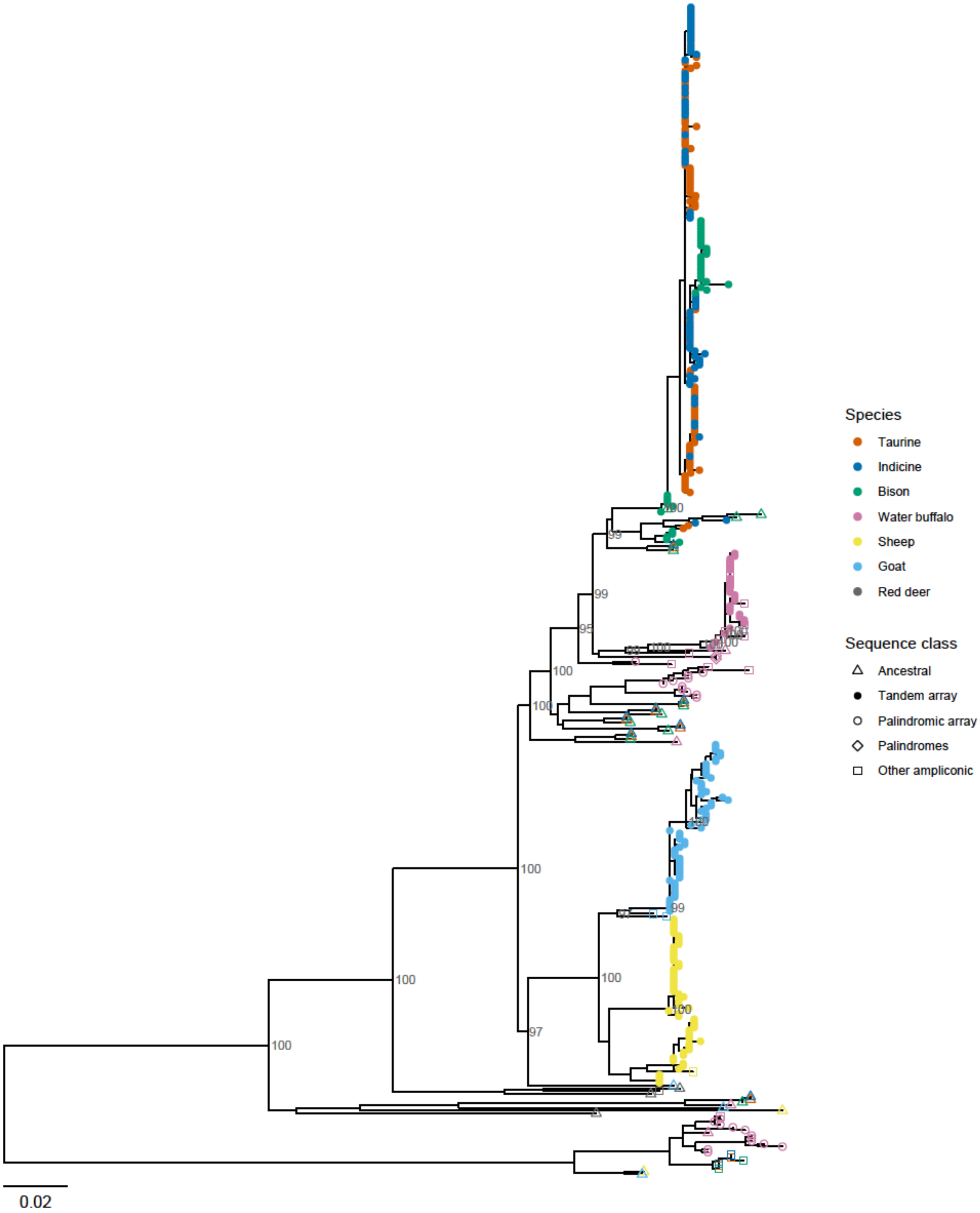

100
99
99
95
99
100
100
100
100
100
100
99
97
100
100
97
100
100
0.02
Species
Taurine
Indicine
Bison
Water buffalo
Sheep
Goat
Red deer
Sequence class
Ancestral
Tandem array
Palindromic array
Palindromes
Other ampliconic

**e**

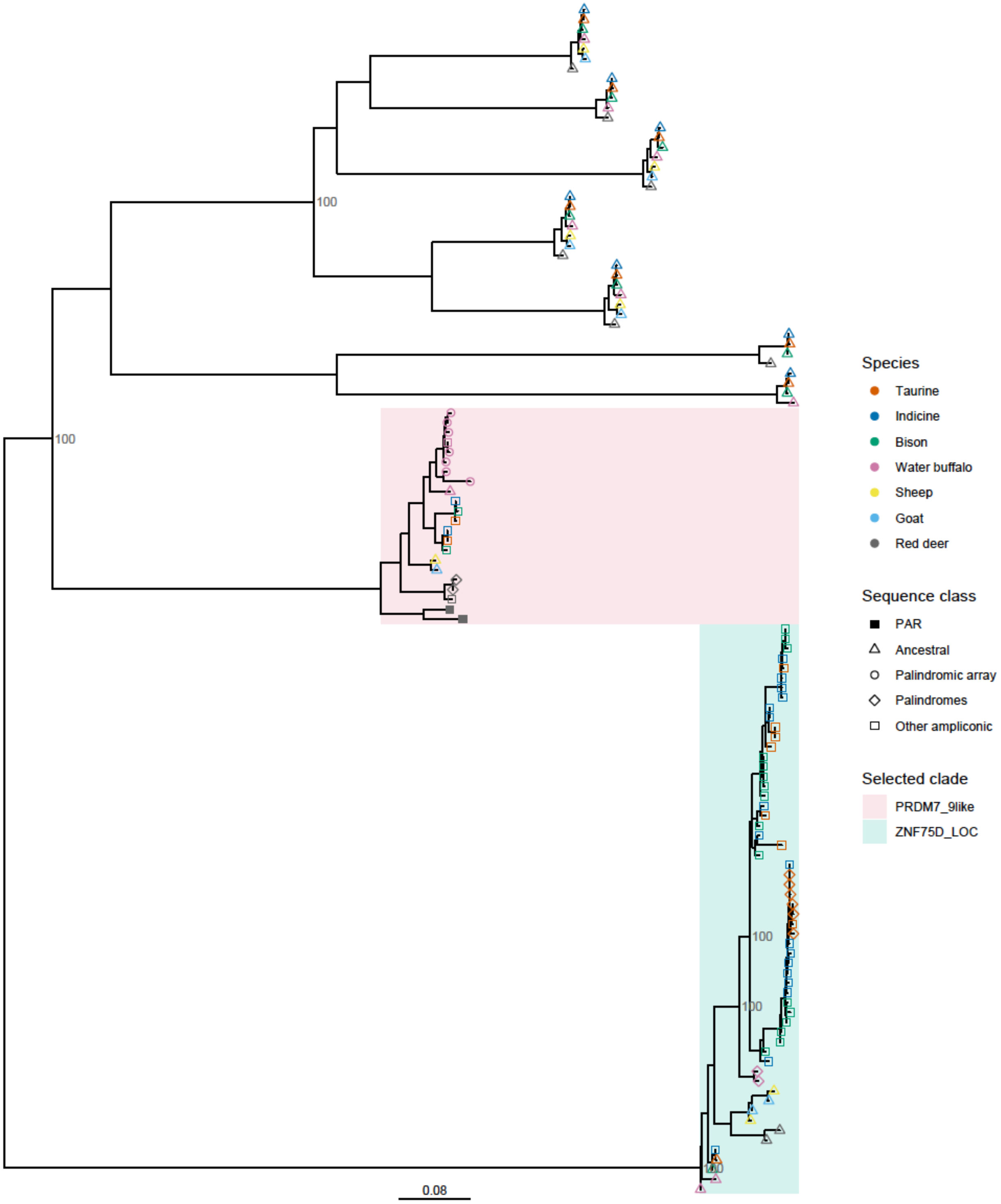

100
100
100
100
100
0.08
Species
Taurine
Indicine
Bison
Water buffalo
Sheep
Goat
Red deer
Sequence class
PAR
Ancestral
Palindromic array
Palindromes
Other ampliconic
Selected clade
PRDM7_9like
ZNF75D_LOC

**Fig. S19. Distribution, phylogenetic relationships and exon structure of Y-transposed *TSPY* and *HSFY* sequences on ruminant X chromosomes.**

**a**, X-chromosome locations of *HSFX*, *TSPX* and Y-transposed sequences identified through exon-based BLAST searches. Colors indicate sequence classes, and ribbons connect syntenic blocks. Open triangles mark *HSFX* and *TSPX*. Filled triangles mark *TSPY*-transposed (red) and *HSFY*-transposed (purple) sequences. Numbers indicate transposed copy counts. **b**,**c**, Nucleotide phylogenies of *TSPX*/*TSPY* (**b**) and *HSFX*/*HSFY* (**c**). Triangles represent collapsed clades, and labels indicate copy counts. Sequences comprise annotated CDSs or, for pseudogenes and Y-transposed copies, concatenated exon-homologous segments recovered by BLAST. Stacked bars show species composition for each node. Branches with FastTree SH-like support $<0.95$ were collapsed into polytomies. Scale bars, 0.1 substitutions per site. **d**, Exon homology in *TSPY*-transposed regions. Colors indicate reference exons 2–6. Brackets show spacing between exon 2 matches. Scale bar, 5 kb. For bison and water buffalo, representative regions showing preserved exon homology and repeated structure were manually selected for visualization from multiple *TSPY*-homologous regions.

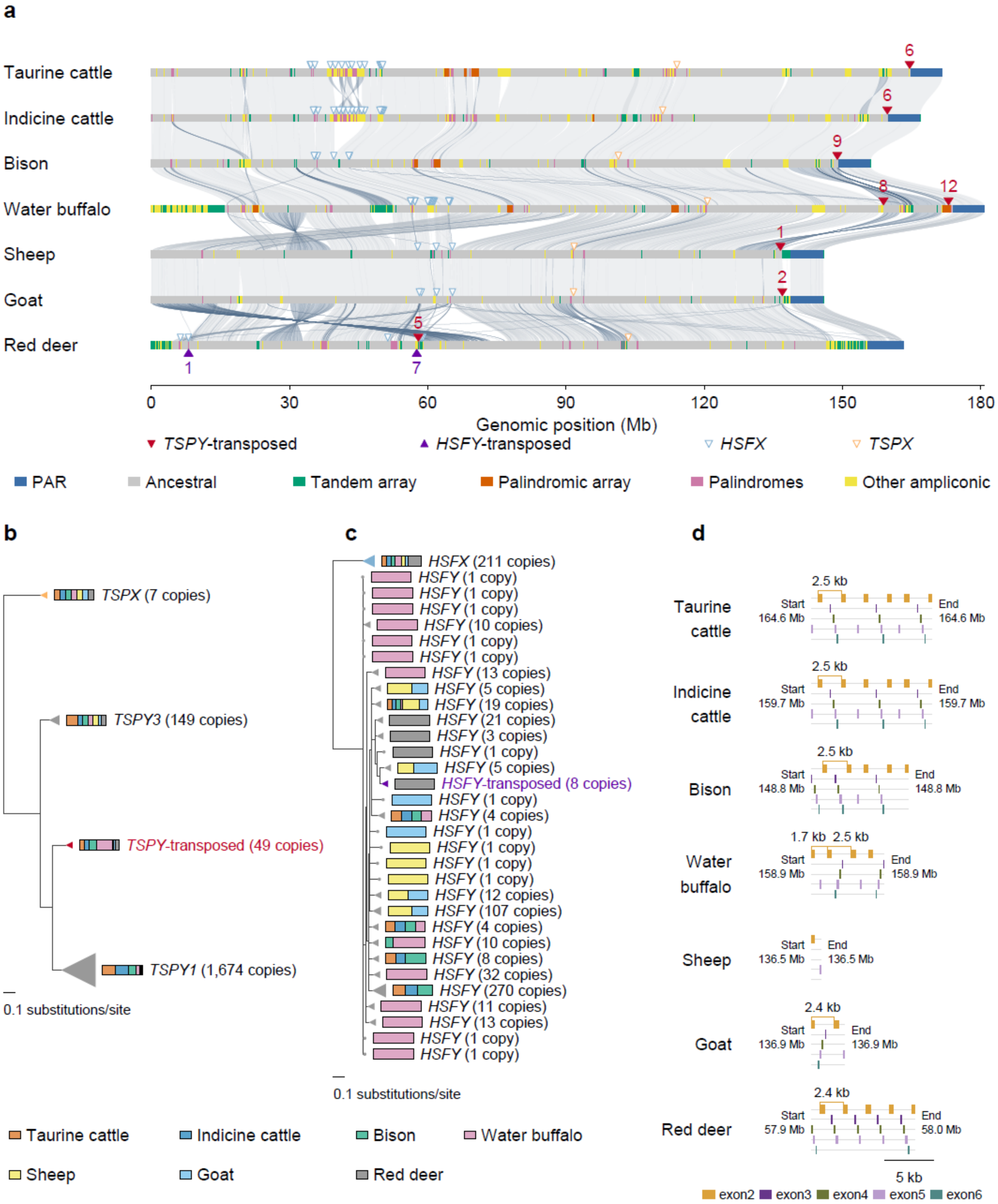

a
Taurine cattle
Indicine cattle
Bison
Water buffalo
Sheep
Goat
Red deer
6
6
9
8
12
1
2
5
1
7
0
30
60
90
120
150
180
Genomic position (Mb)
*TSPY*-transposed
*HSFY*-transposed
*HSFX*
*TSPX*
PAR
Ancestral
Tandem array
Palindromic array
Palindromes
Other ampliconic
b
*TSPX* (7 copies)
*TSPY3* (149 copies)
*TSPY*-transposed (49 copies)
*TSPY1* (1,674 copies)
0.1 substitutions/site
c
*HSFX* (211 copies)
*HSFY* (1 copy)
*HSFY* (1 copy)
*HSFY* (1 copy)
*HSFY* (10 copies)
*HSFY* (1 copy)
*HSFY* (1 copy)
*HSFY* (13 copies)
*HSFY* (5 copies)
*HSFY* (19 copies)
*HSFY* (21 copies)
*HSFY* (3 copies)
*HSFY* (1 copy)
*HSFY* (5 copies)
*HSFY*-transposed (8 copies)
*HSFY* (1 copy)
*HSFY* (4 copies)
*HSFY* (1 copy)
*HSFY* (1 copy)
*HSFY* (1 copy)
*HSFY* (1 copy)
*HSFY* (12 copies)
*HSFY* (107 copies)
*HSFY* (4 copies)
*HSFY* (10 copies)
*HSFY* (8 copies)
*HSFY* (32 copies)
*HSFY* (270 copies)
*HSFY* (11 copies)
*HSFY* (13 copies)
*HSFY* (1 copy)
*HSFY* (1 copy)
0.1 substitutions/site
Taurine cattle
Indicine cattle
Bison
Water buffalo
Sheep
Goat
Red deer
d
Taurine cattle
2.5 kb
Start 164.6 Mb
End 164.6 Mb
Indicine cattle
2.5 kb
Start 159.7 Mb
End 159.7 Mb
Bison
2.5 kb
Start 148.8 Mb
End 148.8 Mb
Water buffalo
1.7 kb
2.5 kb
Start 158.9 Mb
End 158.9 Mb
Sheep
Start 136.5 Mb
End 136.5 Mb
Goat
2.4 kb
Start 136.9 Mb
End 136.9 Mb
Red deer
2.4 kb
Start 57.9 Mb
End 58.0 Mb
5 kb
exon2
exon3
exon4
exon5
exon6

**Fig. S20. Maximum-likelihood phylogeny of ruminant *TSPY1* copies across Y-chromosome sequence classes.**
Bootstrap support (1,000 replicates) is shown for the labeled clades and their ancestral nodes; internal nodes within clades and branches leading to unassigned copies are not labeled. Only clade B had support below 95 (Bootstrap: 55, shown in red). Full-length copies contain 5–6 coding exons and truncated copies 2–3. Clades A and B expanded independently in cattle and bison. Clade B was resolved into two arm-segment-associated sublineages (B1 and B2) using full gene-body sequences (Fig. S21; see also Figs. S9c, S14, S15). Clade E copies are located between the centromere and the palindromic arrays. Clade C copies occupy different positions from clade B copies on the same palindrome arms. This arrangement suggests that a truncated *TSPY1* sequence derived from the common ancestor of clades C–F inserted into an ancestral palindrome arm and subsequently co-amplified with the surrounding arm sequences, giving rise to clades C and D.

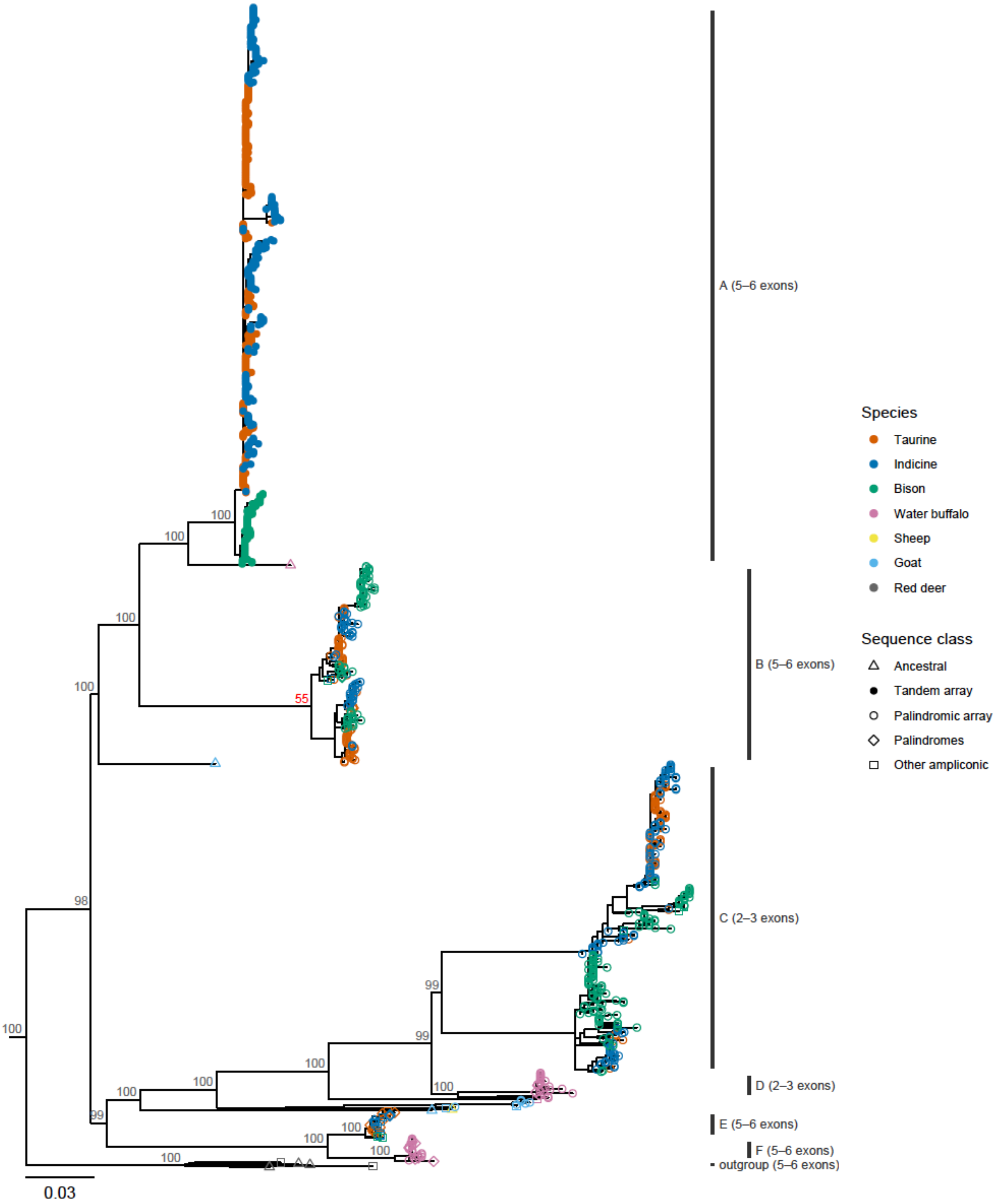

A (5–6 exons)
B (5–6 exons)
C (2–3 exons)
D (2–3 exons)
E (5–6 exons)
F (5–6 exons)
outgroup (5–6 exons)
100
100
100
100
55
98
100
99
99
100
100
100
100
99
100
100
100
100
0.03
Species
Taurine
Indicine
Bison
Water buffalo
Sheep
Goat
Red deer
Sequence class
Ancestral
Tandem array
Palindromic array
Palindromes
Other ampliconic

**Fig. S21. Phylogeny of Y-linked *TSPY1* copies in taurine cattle, indicine cattle, and bison based on gene-body sequences.**
Maximum-likelihood phylogeny of nucleotide gene-body sequences, including pseudogenized copies absent from the CDS-based phylogeny. Of 1,476 annotated *TSPY1* copies (530 in taurine cattle, 581 in indicine cattle, and 365 in bison), 62 with gene bodies >10 kb were excluded because of intronic expansion (10, 19 and 33 copies, respectively). For visualization, we represented tandem-array copies among the remaining 1,414 as 10 evenly sampled copies per species from arrays containing 267, 262, and 80 copies, yielding 835 *TSPY1* copies. We rooted the tree using the same outgroup as the taurine-only phylogeny. The final alignment comprised 836 sequences and 5,867 columns and was analyzed under HKY+F+R3 with 1,000 ultrafast bootstrap replicates. Symbols indicate sequence class and biotype, and colors indicate species. Clade labels follow the taurine-only phylogeny, with identical taurine membership in all six clades. Clade sizes were A, 30; B1, 208; B2, 183; C2, 194; C1, 169; and E, 31 copies.

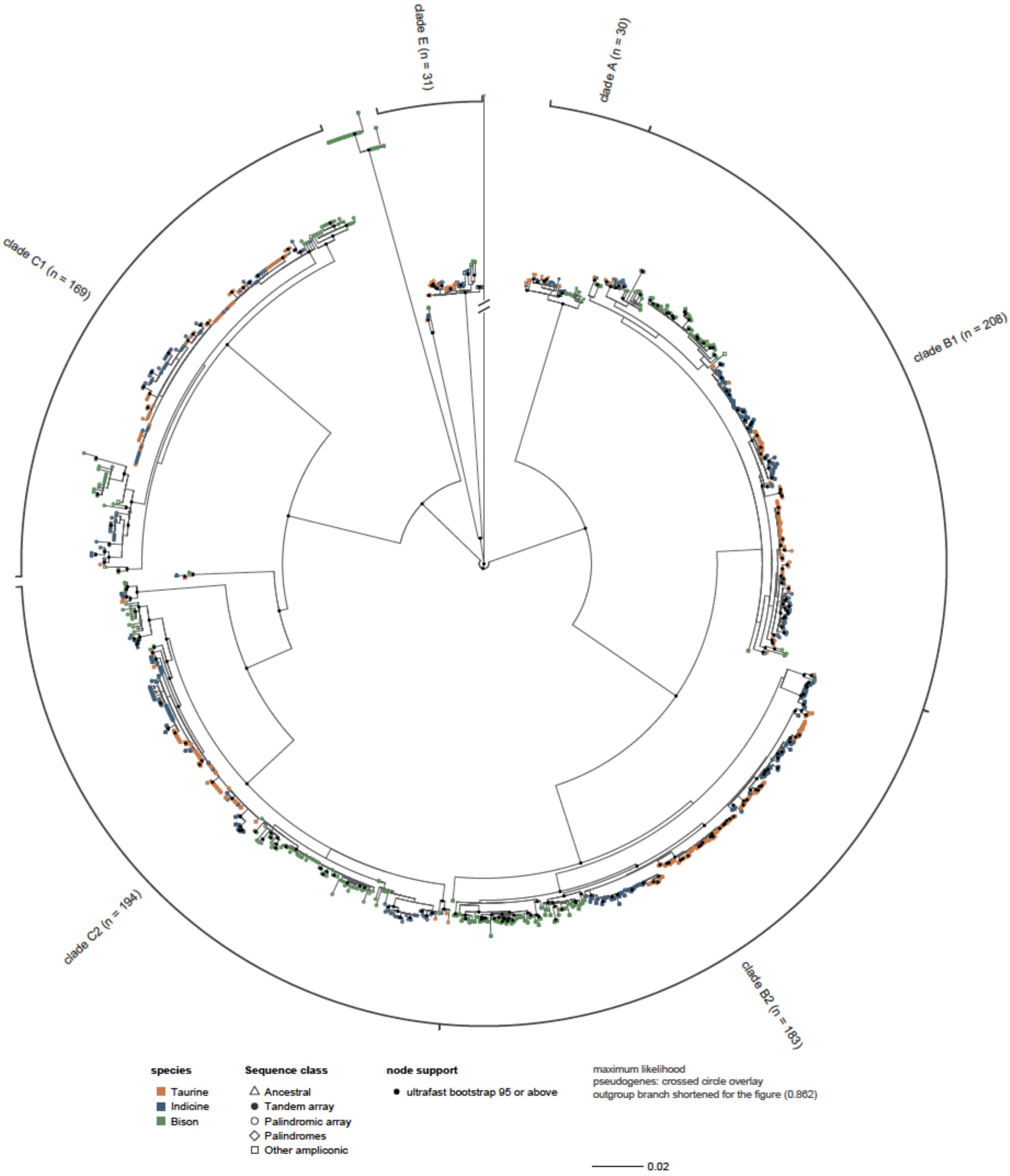

clade E (n = 31)
clade A (n = 30)
clade B1 (n = 208)
clade B2 (n = 183)
clade C2 (n = 194)
clade C1 (n = 169)
species
Taurine
Indicine
Bison
Sequence class
Ancestral
Tandem array
Palindromic array
Palindromes
Other ampliconic
node support
ultrafast bootstrap 95 or above
maximum likelihood
pseudogenes: crossed circle overlay
outgroup branch shortened for the figure (0.862)
0.02

**Fig. S22. Maximum-likelihood phylogenies of Y-linked multicopy gene families.**
**a**, *TSPY3*. **b**, *PRAMEY*. **c**, *RBMY*. **d**, *ZNF280BY*. **e**, *HSFY*. **f**, *EIF1AY*. Tip colors indicate species, and tip shapes indicate sequence classes. Bootstrap support (1,000 replicates) is shown for clades containing at least 30 sequences and having support of at least 95%. Scale bars indicate substitutions per site. The *HSFY* phylogeny was inferred from sequences corresponding to columns 1-580 of the original alignment (**Note S7**).

**a *TSPY3***

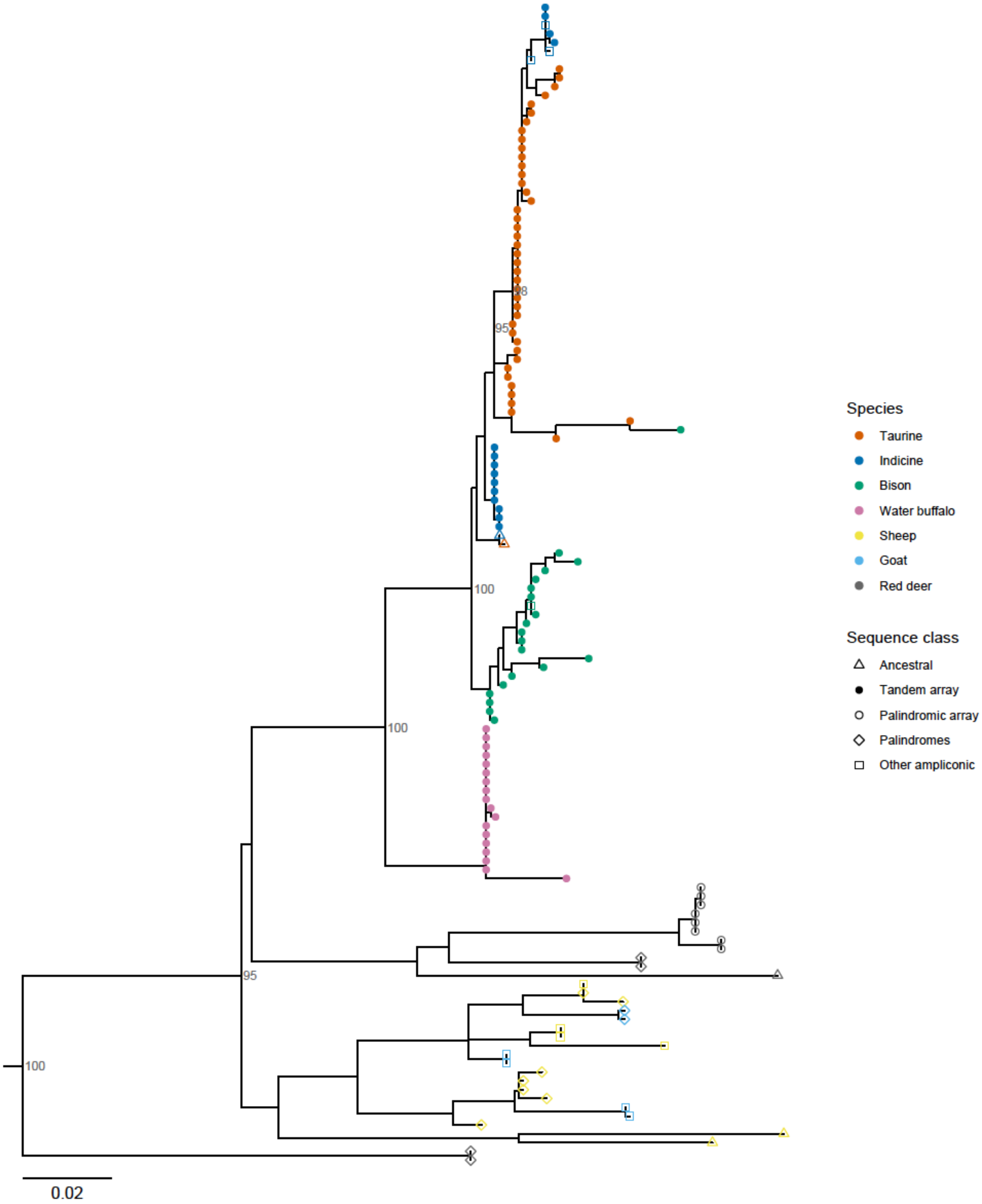

**b *PRAMEY***

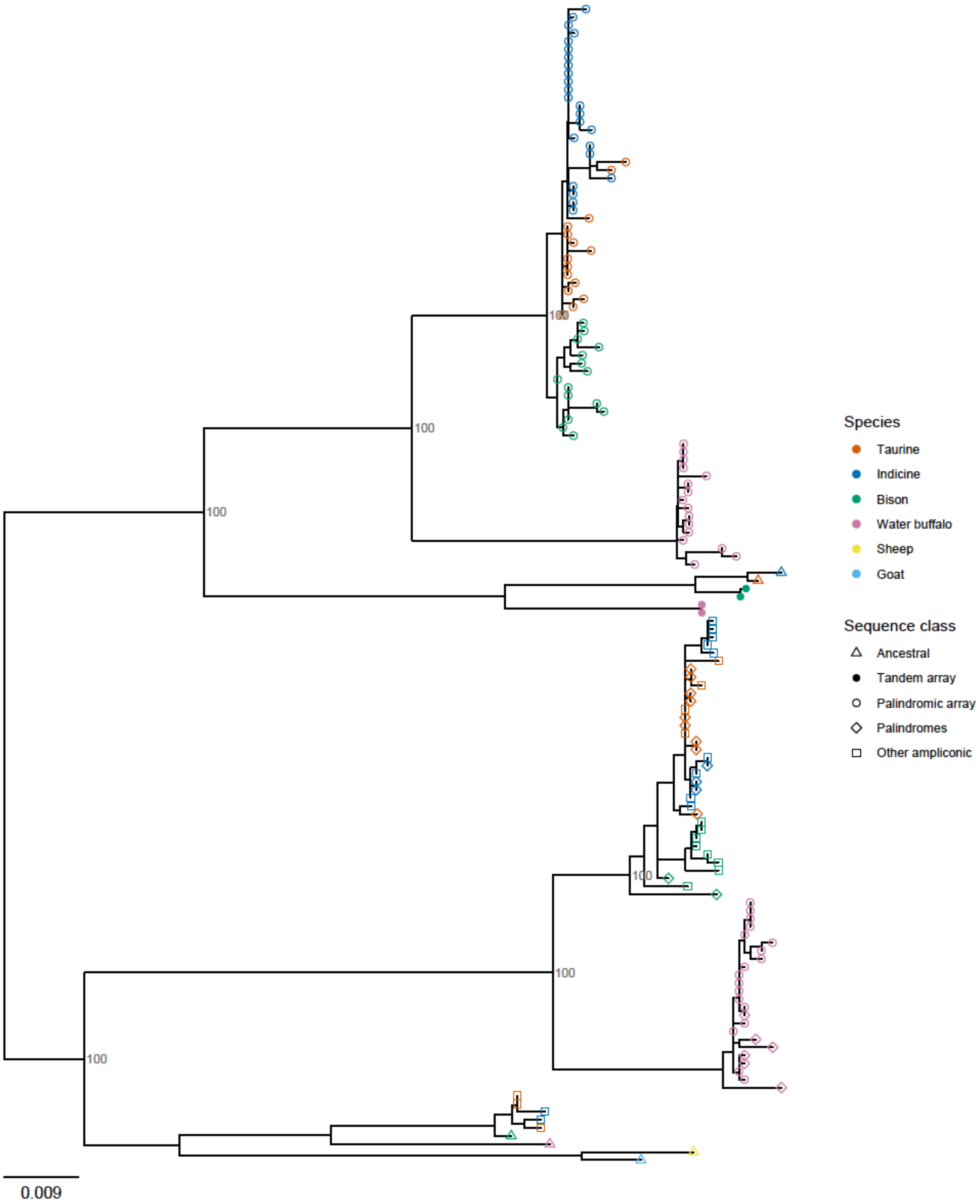

100
100
100
100
100
100
Species
Taurine
Indicine
Bison
Water buffalo
Sheep
Goat
Sequence class
Ancestral
Tandem array
Palindromic array
Palindromes
Other ampliconic
0.009

#### c *RBMY*

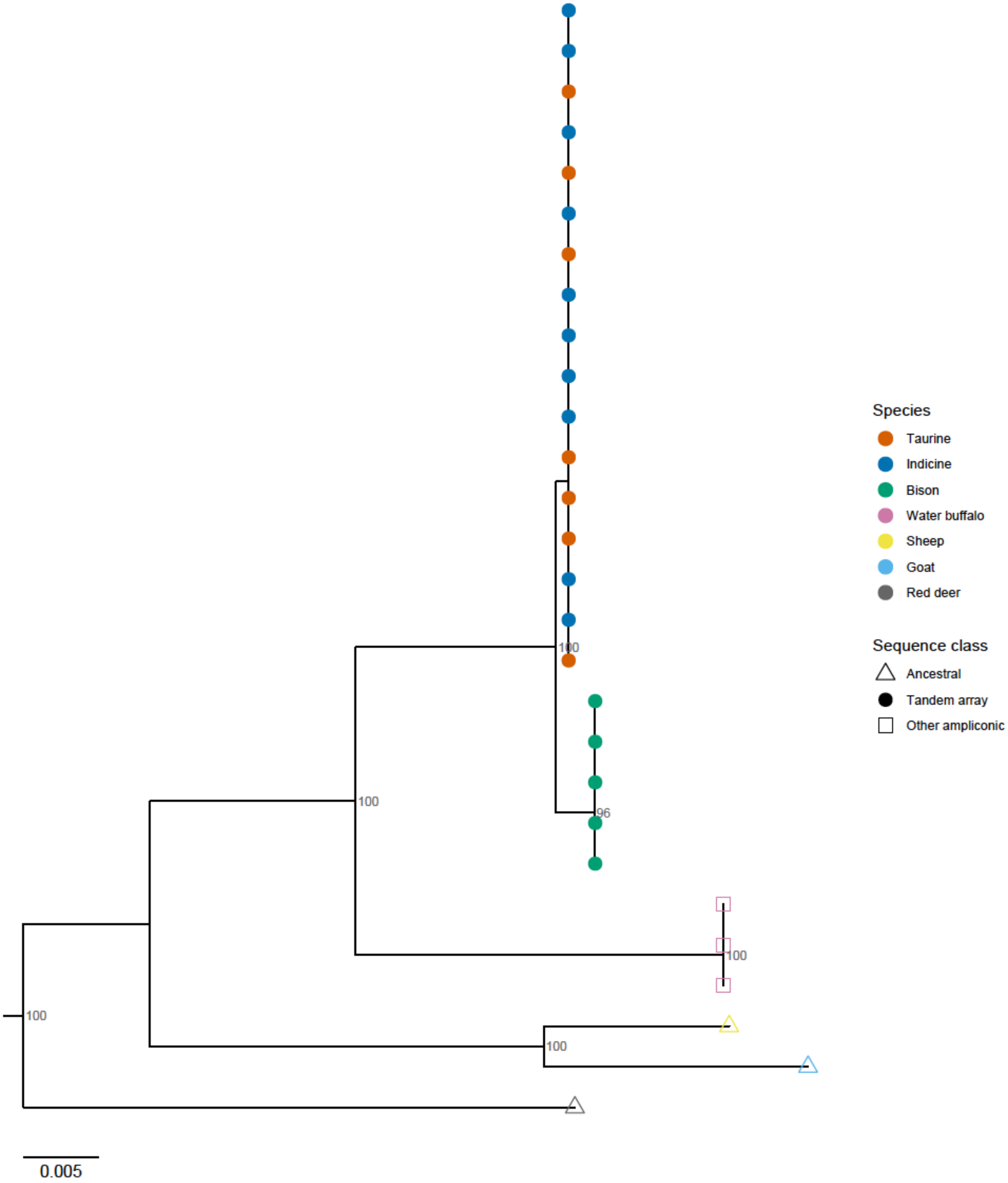

100
96
100
100
100
100
0.005
Species
Taurine
Indicine
Bison
Water buffalo
Sheep
Goat
Red deer
Sequence class
Ancestral
Tandem array
Other ampliconic

**d *ZNF280BY***

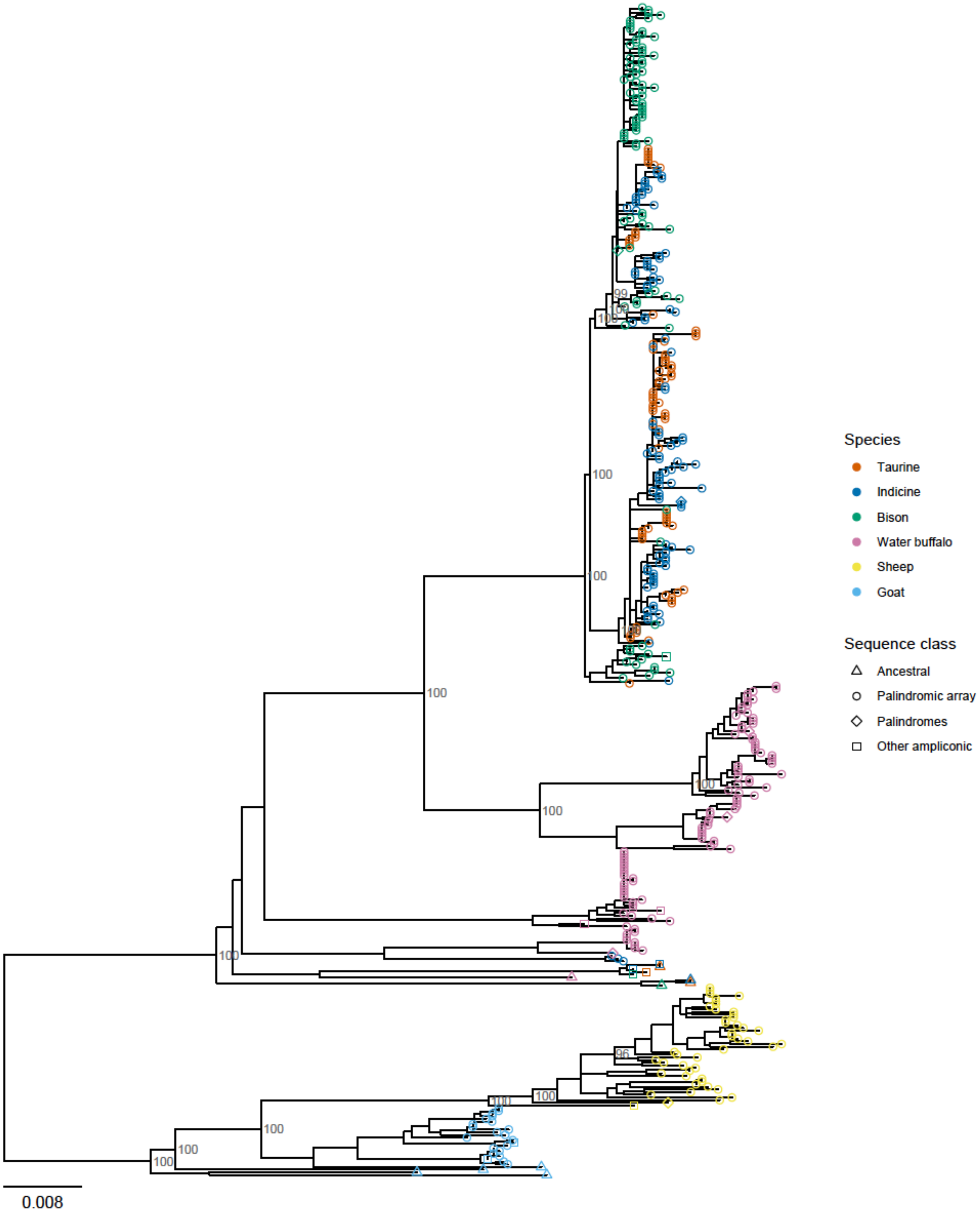

99
100
100
100
100
100
100
100
100
100
96
100
100
100
100
100
0.008
Species
Taurine
Indicine
Bison
Water buffalo
Sheep
Goat
Sequence class
Ancestral
Palindromic array
Palindromes
Other ampliconic

**e *HSFY***

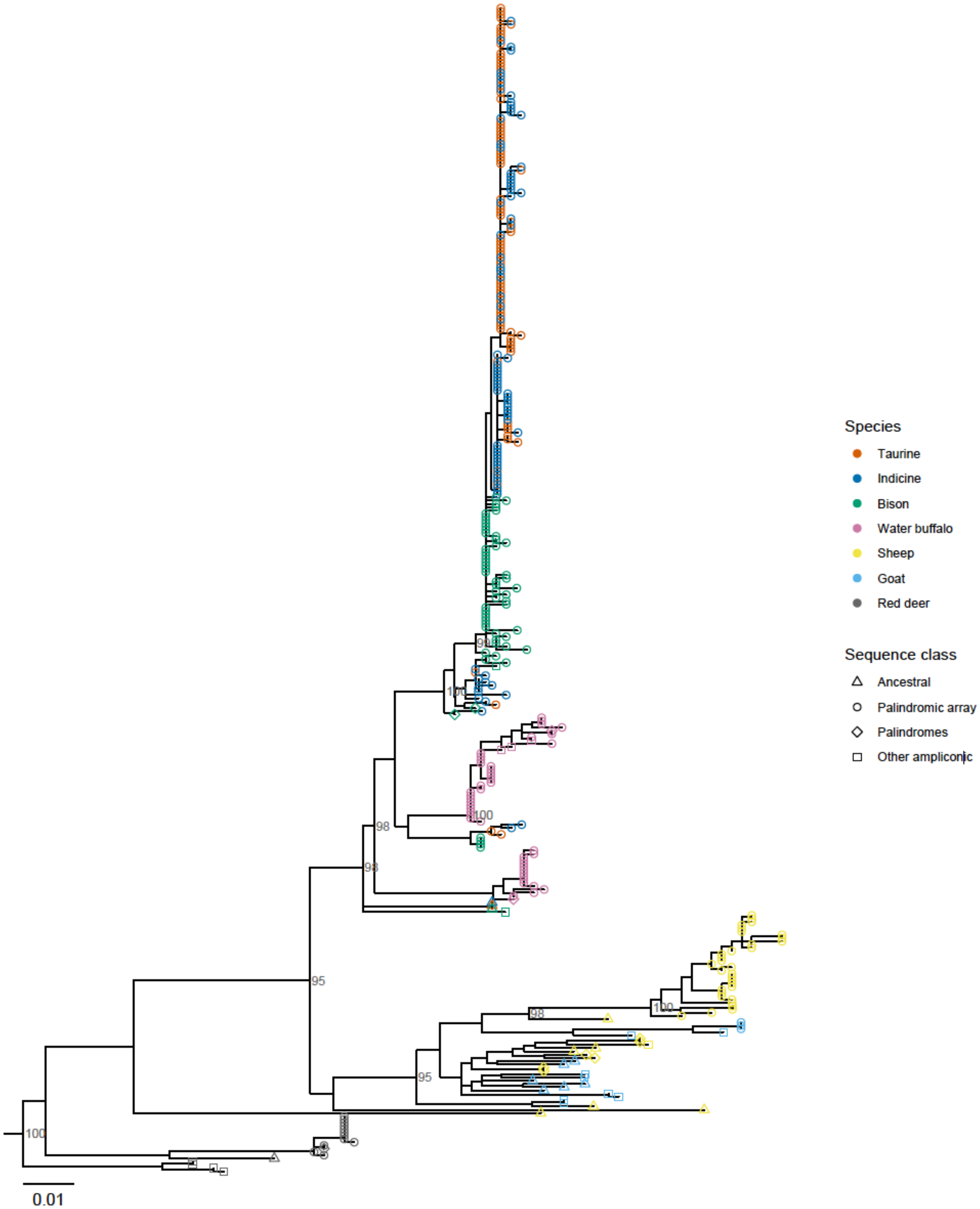

99
100
100
98
98
95
98
100
95
100
0.01
Species
Taurine
Indicine
Bison
Water buffalo
Sheep
Goat
Red deer
Sequence class
Ancestral
Palindromic array
Palindromes
Other ampliconic

**f *EIF1AY***

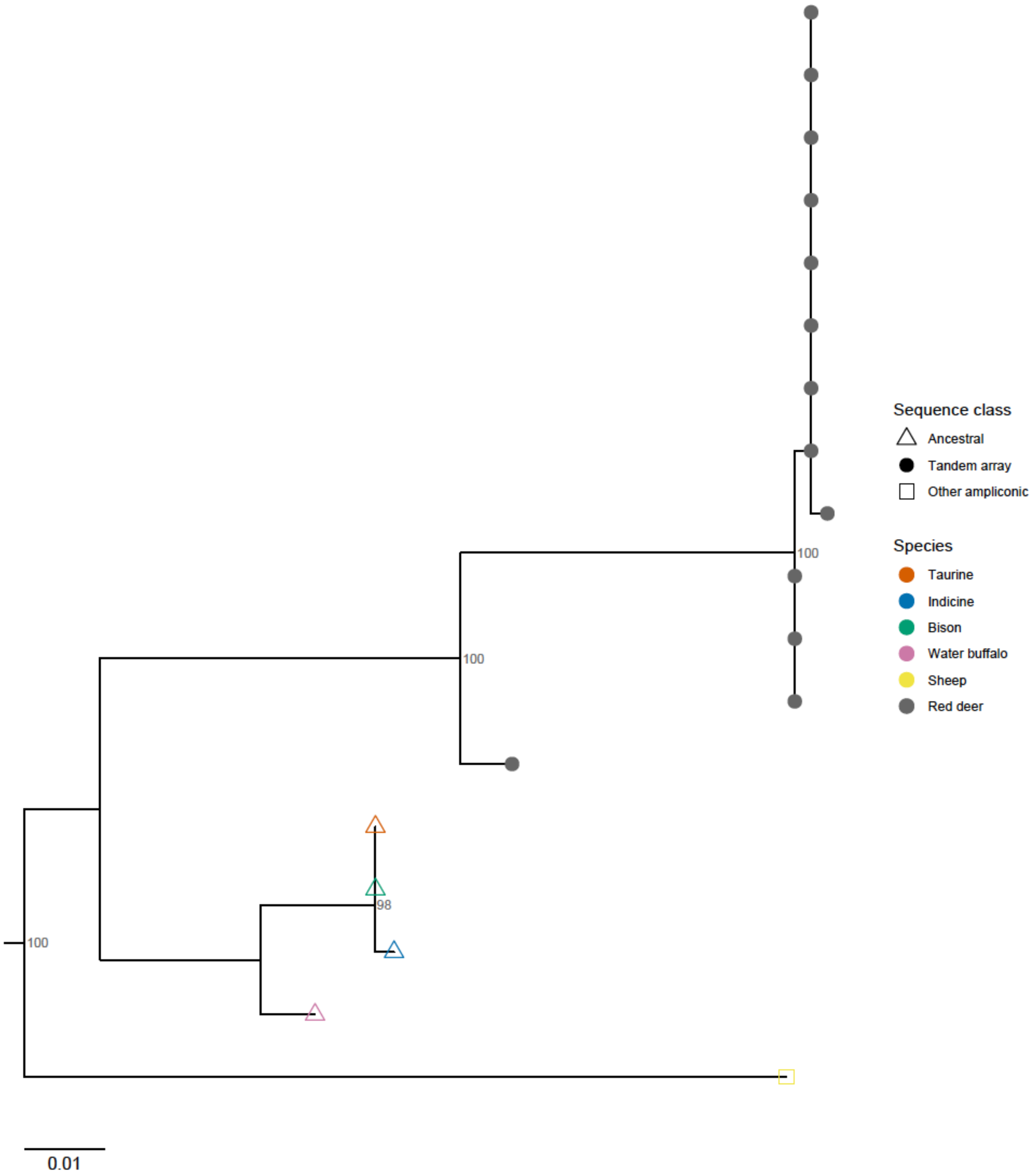

100
100
98
100
0.01
Sequence class
Ancestral
Tandem array
Other ampliconic
Species
Taurine
Indicine
Bison
Water buffalo
Sheep
Red deer

**Fig. S23. Selection operating on X- and Y-linked gametologs.**
Points and horizontal bars indicate $d_N/d_S$ estimates and 95% confidence intervals for the X and Y clades of 13 gene families. The dashed line indicates $d_N/d_S = 1$. Estimates not significantly different from 1 are labeled “ns”; all remaining estimates are significantly below 1. The right-hand column shows Y/X $d_N/d_S$ ratios, with asterisks to their right indicating significant X-Y differences (*Adjusted $P < 0.05$; **Adjusted $P < 0.01$; ***Adjusted $P < 0.001$). “X = 0” indicates an undefined ratio because the X estimate is zero. Significance was assessed using likelihood-ratio tests with Benjamini-Hochberg correction across 13 families, separately to test for deviations from neutral evolution ($d_N/d_S=1$) in X-linked genes, in Y-linked genes, and for a comparison of $d_N/d_S$ between X- and Y-linked genes (**Table S20**).

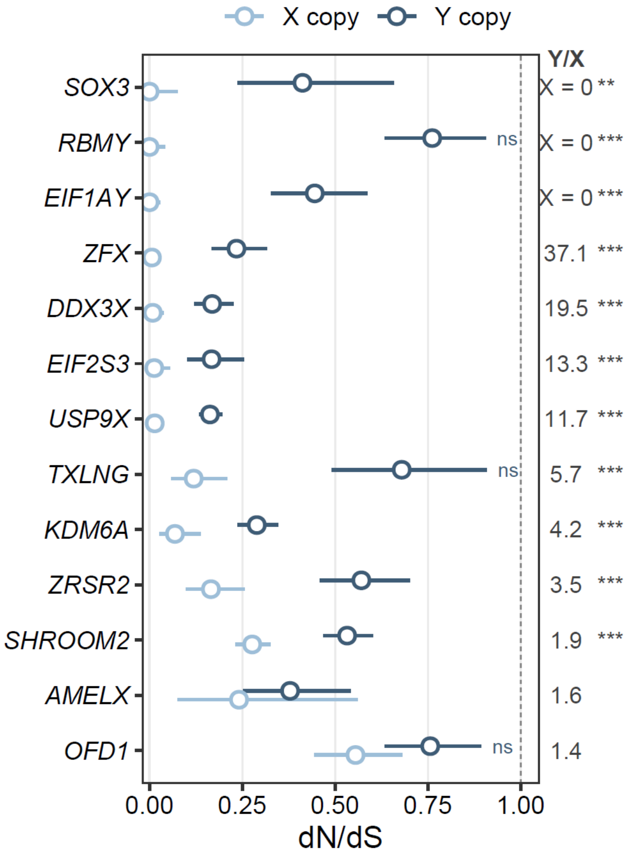

**Fig. S24. Recurrent candidate X-linked genes—i.e., genes identified as candidates by multiple selection statistics or/and across multiple species.**

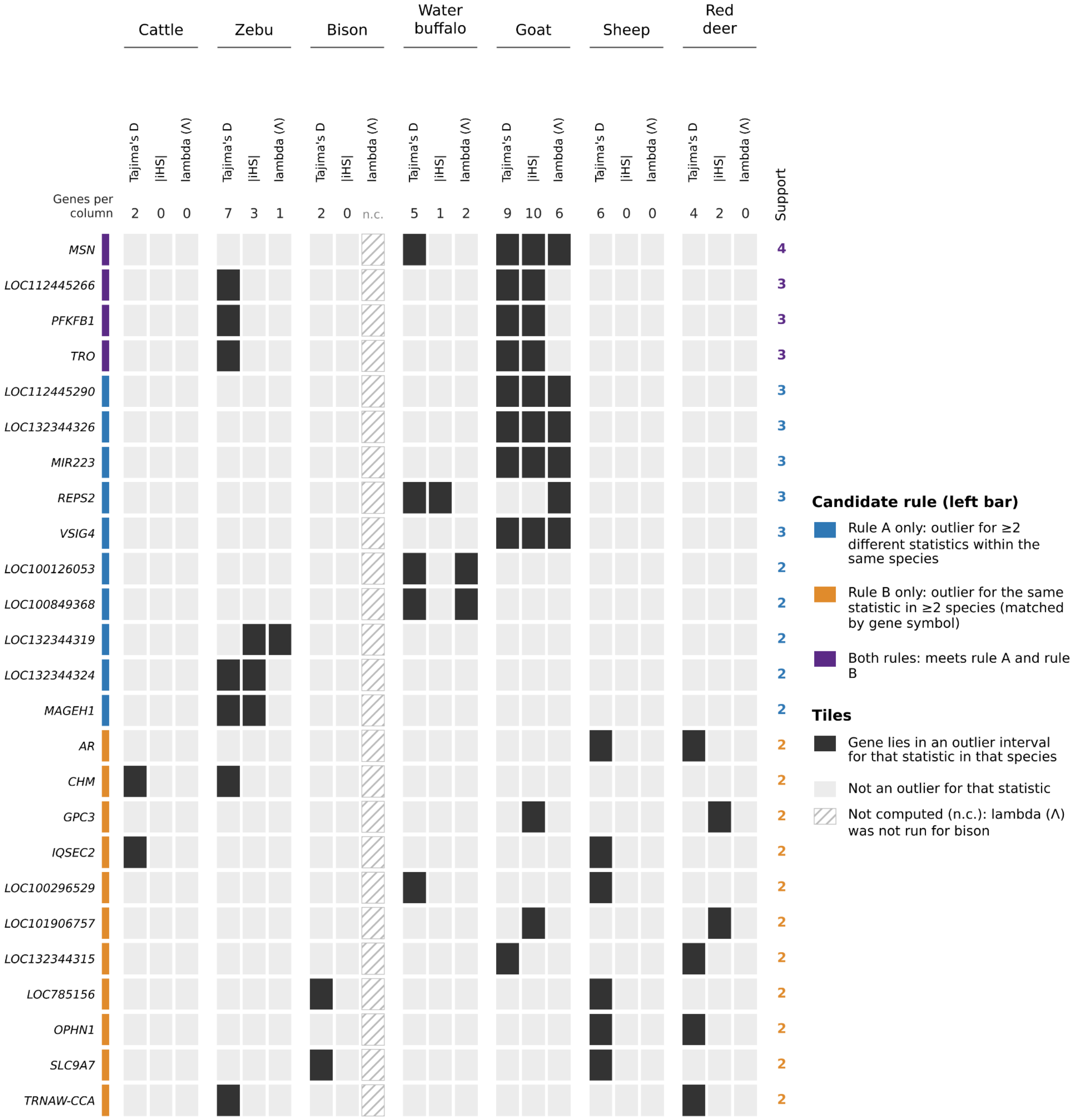

**Fig. S25. Expression of single-copy genes and multi-copy families in mature testis in taurine cattle and goat.**
TPM values were averaged across three individuals and summed across copies for multi-copy families. Boxes indicate medians and interquartile ranges. $P$ values are from two-sided Wilcoxon rank-sum tests. Cattle Y *LOC132344467* was excluded because one replicate showed disproportionately high expression (149 TPM versus 2.1 and 0.6 TPM in the other two)

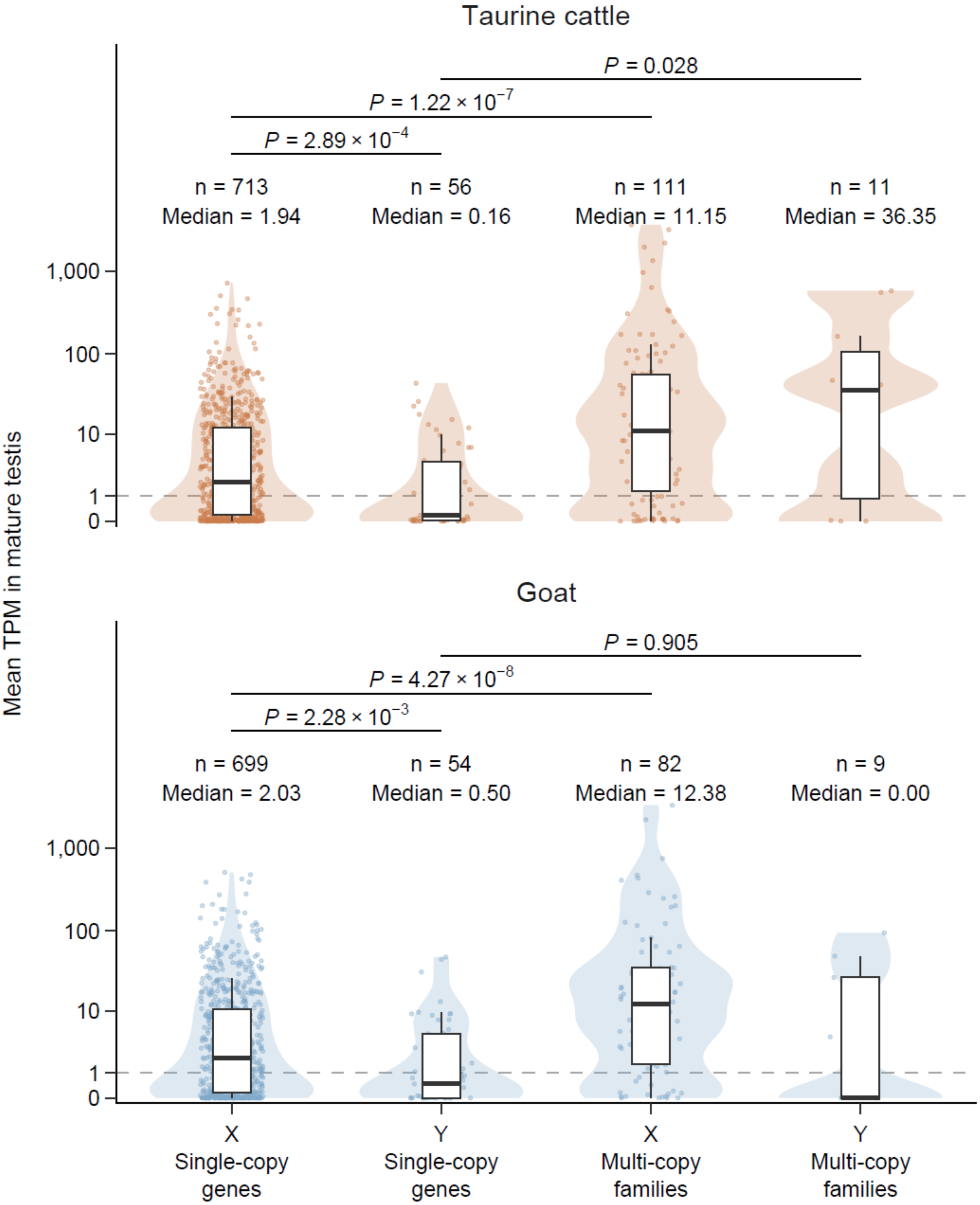

Mean TPM in mature testis
Taurine cattle
$P = 0.028$
$P = 1.22 \times 10^{-7}$
$P = 2.89 \times 10^{-4}$
n = 713
Median = 1.94
n = 56
Median = 0.16
n = 111
Median = 11.15
n = 11
Median = 36.35
1,000
100
10
1
0
Goat
$P = 0.905$
$P = 4.27 \times 10^{-8}$
$P = 2.28 \times 10^{-3}$
n = 699
Median = 2.03
n = 54
Median = 0.50
n = 82
Median = 12.38
n = 9
Median = 0.00
1,000
100
10
1
0
X
Single-copy genes
Y
Single-copy genes
X
Multi-copy families
Y
Multi-copy families

**Fig. S26. Correlations between testis gene expression and promoter epigenetic marks in taurine cattle.**
**a**, DNA methylation. **b**, H3K4me3. **c**, H3K27me3. X- and Y-linked genes are shown separately for PAR, non-PAR single-copy, and non-PAR multicopy genes. Associations were assessed using Spearman’s rank correlation test. Black lines show linear fits.

**a**

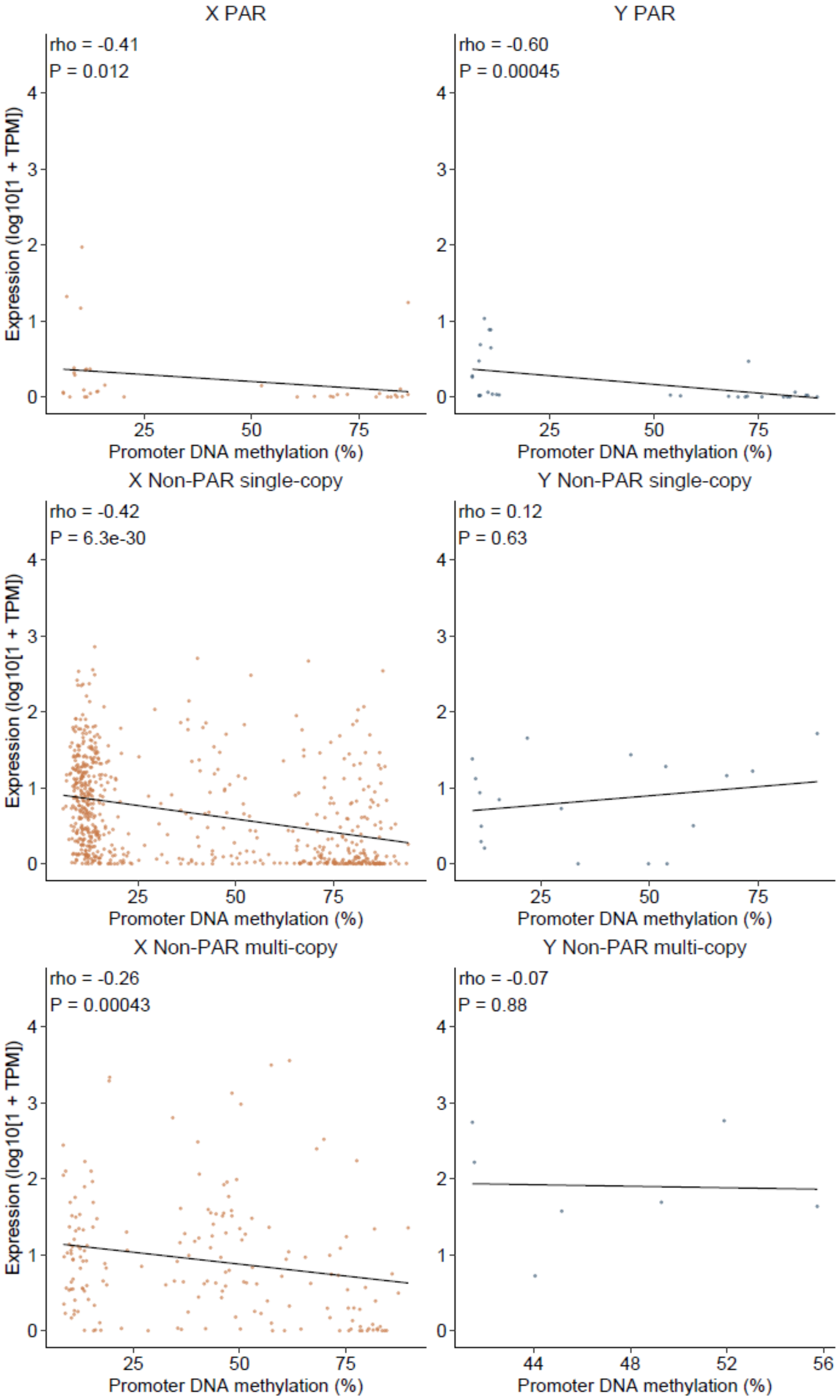


**b**

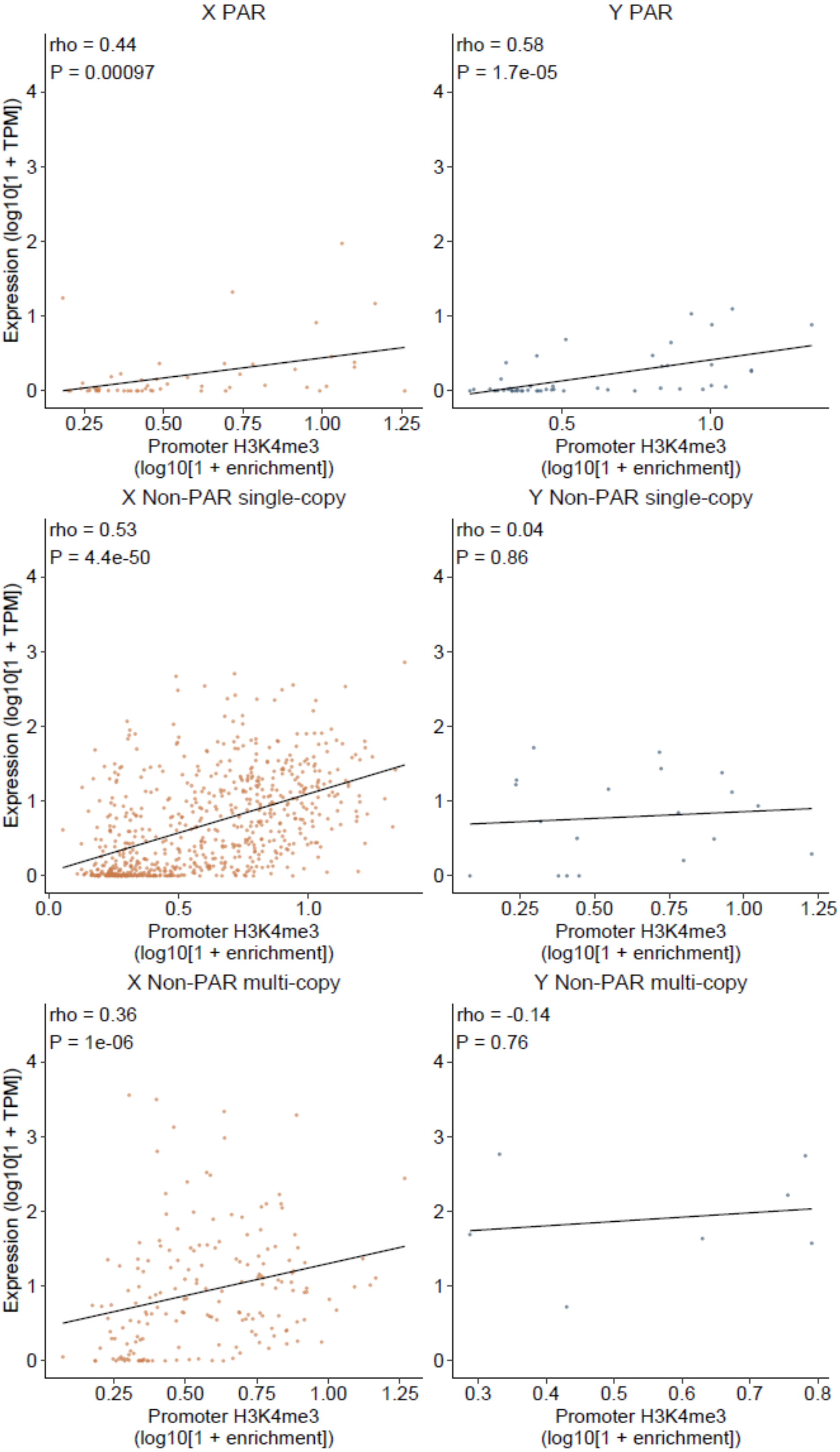

X PAR
rho = 0.44
P = 0.00097
Expression (log10[1 + TPM])
0 1 2 3 4
0.25 0.50 0.75 1.00 1.25
Promoter H3K4me3
(log10[1 + enrichment])
Y PAR
rho = 0.58
P = 1.7e-05
0 1 2 3 4
0.5 1.0
Promoter H3K4me3
(log10[1 + enrichment])
X Non-PAR single-copy
rho = 0.53
P = 4.4e-50
Expression (log10[1 + TPM])
0 1 2 3 4
0.0 0.5 1.0
Promoter H3K4me3
(log10[1 + enrichment])
Y Non-PAR single-copy
rho = 0.04
P = 0.86
0 1 2 3 4
0.25 0.50 0.75 1.00 1.25
Promoter H3K4me3
(log10[1 + enrichment])
X Non-PAR multi-copy
rho = 0.36
P = 1e-06
Expression (log10[1 + TPM])
0 1 2 3 4
0.25 0.50 0.75 1.00 1.25
Promoter H3K4me3
(log10[1 + enrichment])
Y Non-PAR multi-copy
rho = -0.14
P = 0.76
0 1 2 3 4
0.3 0.4 0.5 0.6 0.7 0.8
Promoter H3K4me3
(log10[1 + enrichment])

**c**

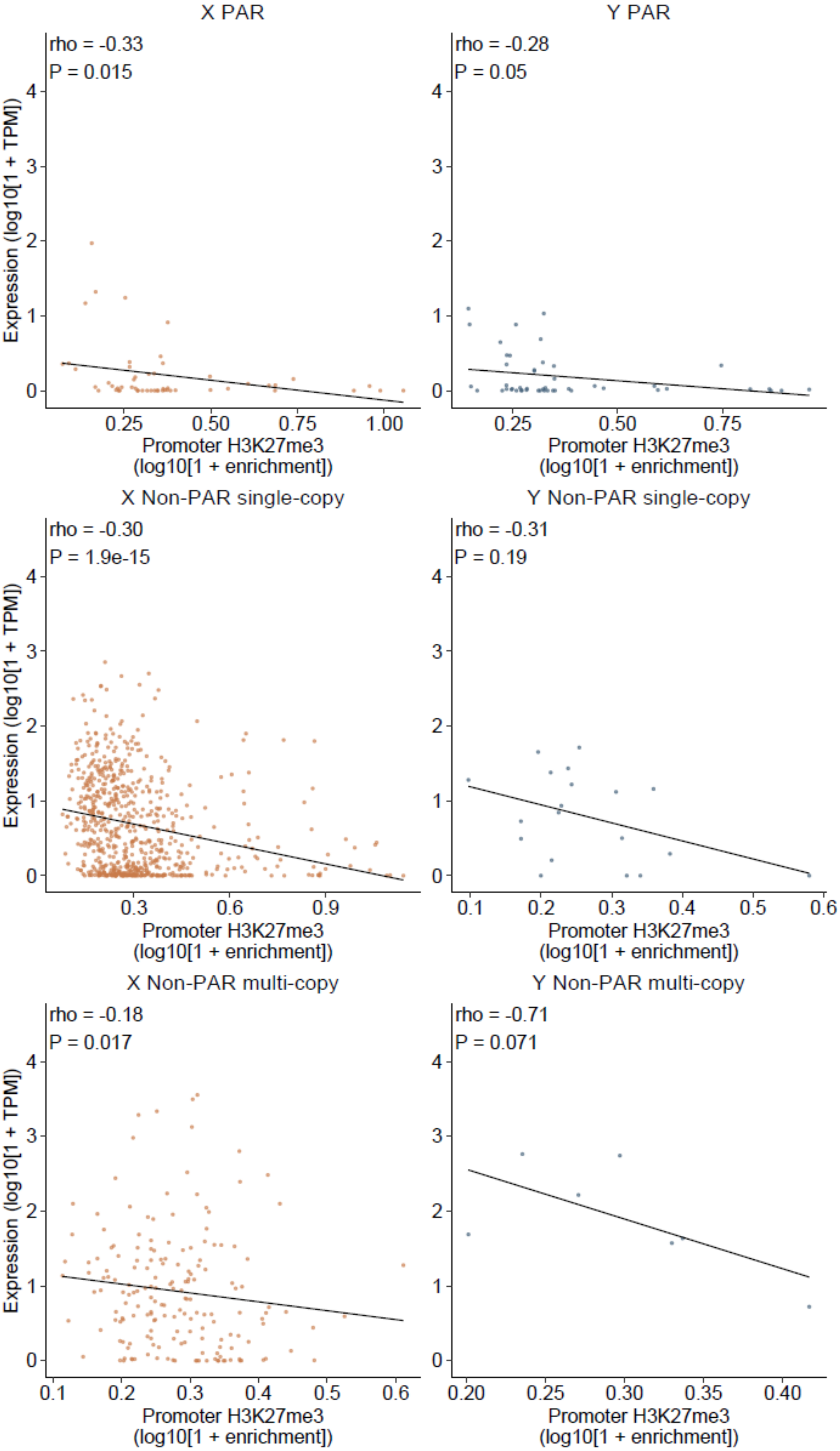

X PAR
rho = -0.33
P = 0.015
Expression (log10[1 + TPM])
4
3
2
1
0
0.25 0.50 0.75 1.00
Promoter H3K27me3 (log10[1 + enrichment])
Y PAR
rho = -0.28
P = 0.05
4
3
2
1
0
0.25 0.50 0.75
Promoter H3K27me3 (log10[1 + enrichment])
X Non-PAR single-copy
rho = -0.30
P = 1.9e-15
Expression (log10[1 + TPM])
4
3
2
1
0
0.3 0.6 0.9
Promoter H3K27me3 (log10[1 + enrichment])
Y Non-PAR single-copy
rho = -0.31
P = 0.19
4
3
2
1
0
0.1 0.2 0.3 0.4 0.5 0.6
Promoter H3K27me3 (log10[1 + enrichment])
X Non-PAR multi-copy
rho = -0.18
P = 0.017
Expression (log10[1 + TPM])
4
3
2
1
0
0.1 0.2 0.3 0.4 0.5 0.6
Promoter H3K27me3 (log10[1 + enrichment])
Y Non-PAR multi-copy
rho = -0.71
P = 0.071
4
3
2
1
0
0.20 0.25 0.30 0.35 0.40
Promoter H3K27me3 (log10[1 + enrichment])

**Fig. S27. Gene-body and promoter DNA methylation differences in blood and testis.** Promoter and gene-body methylation levels and their differences (gene body minus promoter) for X- and Y-linked protein-coding genes and lncRNAs in taurine cattle, grouped by expression in mature testis: expressed (TPM $\geq 1$) or low/undetectable expression (TPM $< 1$). These expression groups apply to both testis and blood methylation data. Promoter and gene-body methylation levels were averaged across three testis samples; blood data were from one sample used to generate T2T genome in this study. Promoters span 500 bp upstream and downstream of the transcription start site and are excluded from gene bodies. **a**, Promoter and gene-body methylation levels within each tissue and expression group. Lines connect the promoter and gene body of the same gene. *P* values are from two-sided paired Wilcoxon tests with Benjamini–Hochberg correction across eight comparisons. **b**, Methylation differences compared between expression groups within each tissue and chromosome. *P* values are from two-sided Wilcoxon tests with Benjamini–Hochberg correction across four comparisons. All displayed *P* values are adjusted. In **a**, n denotes the number of genes with paired promoter and gene-body measurements. In **b**, n denotes the number of genes in each expression group. In testis, median differences for expressed genes were 0.274 on the X (range, −0.689 to 0.765) and 0.114 on the Y (range, −0.219 to 0.729), compared with 0.020 and 0.043, respectively, for genes with low or undetectable expression. The only expressed *TSPY1* copy had a difference of −0.037; *GMCL1*-like copies, all with TPM $< 1$, had a median difference of −0.060. In blood, median differences among genes expressed in testis were 0.178 on the X and −0.030 on the Y.

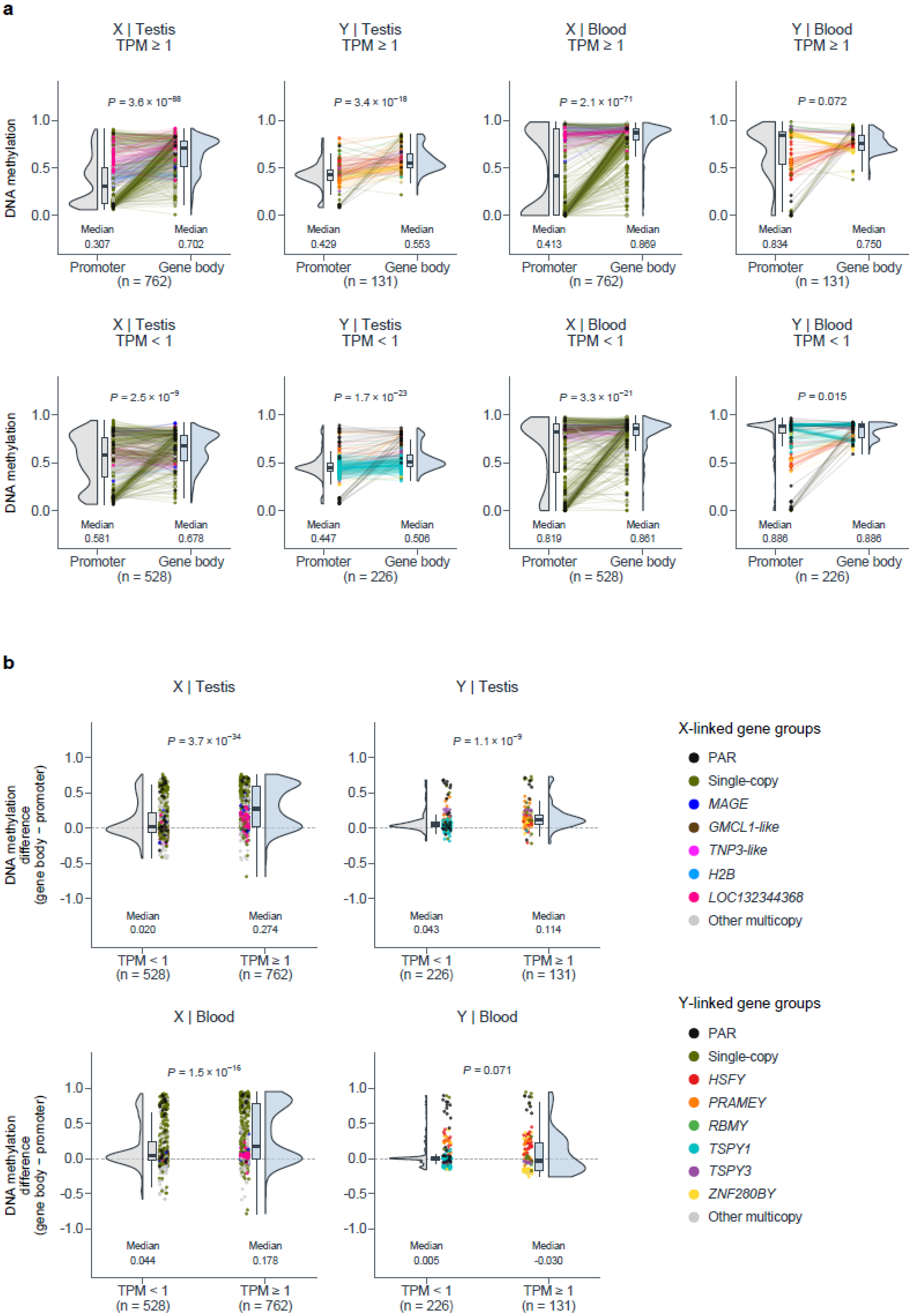

a
DNA methylation
X | Testis
TPM ≥ 1
$P = 3.6 \times 10^{-88}$
1.0
0.5
0.0
Median 0.307
Median 0.702
Promoter
Gene body
(n = 762)
Y | Testis
TPM ≥ 1
$P = 3.4 \times 10^{-18}$
1.0
0.5
0.0
Median 0.429
Median 0.553
Promoter
Gene body
(n = 131)
X | Blood
TPM ≥ 1
$P = 2.1 \times 10^{-71}$
1.0
0.5
0.0
Median 0.413
Median 0.869
Promoter
Gene body
(n = 762)
Y | Blood
TPM ≥ 1
$P = 0.072$
1.0
0.5
0.0
Median 0.834
Median 0.750
Promoter
Gene body
(n = 131)
DNA methylation
X | Testis
TPM < 1
$P = 2.5 \times 10^{-9}$
1.0
0.5
0.0
Median 0.581
Median 0.678
Promoter
Gene body
(n = 528)
Y | Testis
TPM < 1
$P = 1.7 \times 10^{-23}$
1.0
0.5
0.0
Median 0.447
Median 0.506
Promoter
Gene body
(n = 226)
X | Blood
TPM < 1
$P = 3.3 \times 10^{-21}$
1.0
0.5
0.0
Median 0.819
Median 0.861
Promoter
Gene body
(n = 528)
Y | Blood
TPM < 1
$P = 0.015$
1.0
0.5
0.0
Median 0.886
Median 0.886
Promoter
Gene body
(n = 226)
b
DNA methylation difference (gene body − promoter)
X | Testis
$P = 3.7 \times 10^{-34}$
1.0
0.5
0.0
-0.5
-1.0
Median 0.020
Median 0.274
TPM < 1 (n = 528)
TPM ≥ 1 (n = 762)
Y | Testis
$P = 1.1 \times 10^{-9}$
1.0
0.5
0.0
-0.5
-1.0
Median 0.043
Median 0.114
TPM < 1 (n = 226)
TPM ≥ 1 (n = 131)
DNA methylation difference (gene body − promoter)
X | Blood
$P = 1.5 \times 10^{-16}$
1.0
0.5
0.0
-0.5
-1.0
Median 0.044
Median 0.178
TPM < 1 (n = 528)
TPM ≥ 1 (n = 762)
Y | Blood
$P = 0.071$
1.0
0.5
0.0
-0.5
-1.0
Median 0.005
Median -0.030
TPM < 1 (n = 226)
TPM ≥ 1 (n = 131)
X-linked gene groups
PAR
Single-copy
*MAGE*
*GMCL1-like*
*TNP3-like*
*H2B*
*LOC132344368*
Other multicopy
Y-linked gene groups
PAR
Single-copy
*HSFY*
*PRAMEY*
*RBMY*
*TSPY1*
*TSPY3*
*ZNF280BY*
Other multicopy

**Fig. S28. DNA methylation across ruminant sex chromosomes and sequence classes.** Distributions of mean DNA methylation in 10-kb bins. **a**, X- and Y-chromosome sequence classes in blood and three testis samples from taurine cattle. **b**, PAR and non-PAR X and Y regions in somatic tissues across seven ruminant species. PAR bins from the X and Y are pooled. X and Y denote non-PAR regions. **c**, Six sequence classes on the X and Y chromosomes in somatic tissues across seven ruminant species. Horizontal lines indicate significant comparisons with ancestral regions (**a**, **c**) or pairwise comparisons among the three groups (**b**). *P* values are from two-sided Wilcoxon tests with Benjamini-Hochberg correction across 32 (**a**), 21 (**b**), and 53 (**c**) comparisons, separately. Asterisks indicate adjusted $P < 0.05$ (*), $< 0.001$ (**) or $< 0.000001$ (***).

**a**

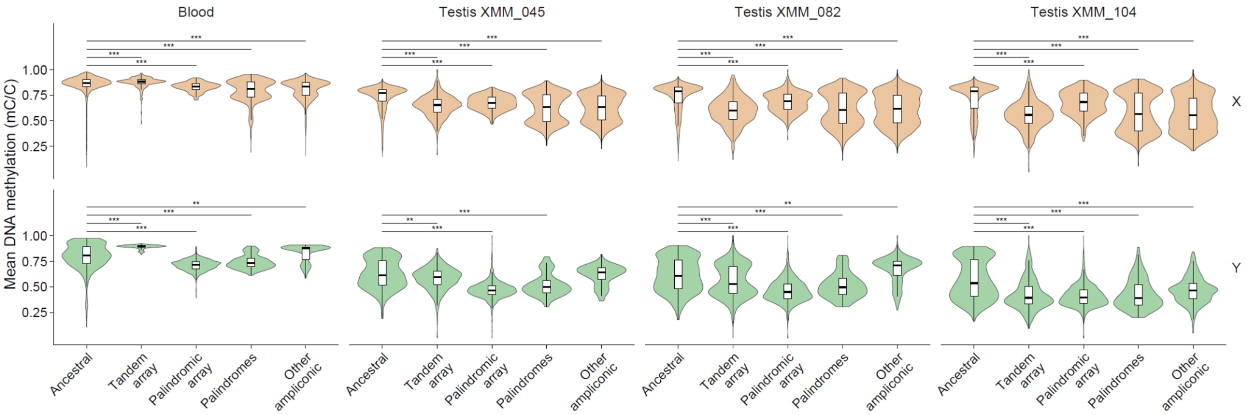


**b**

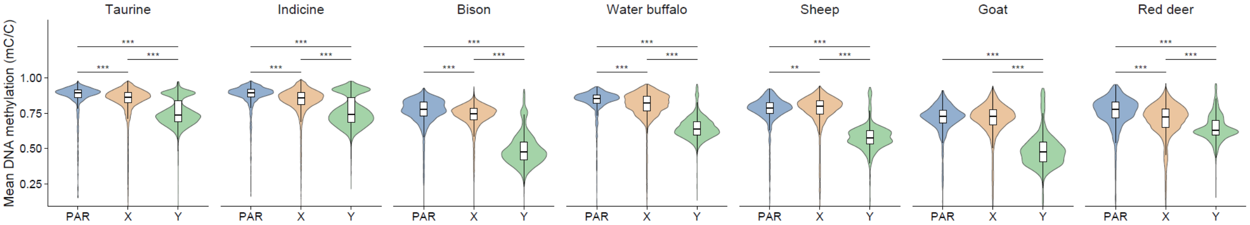

**c**

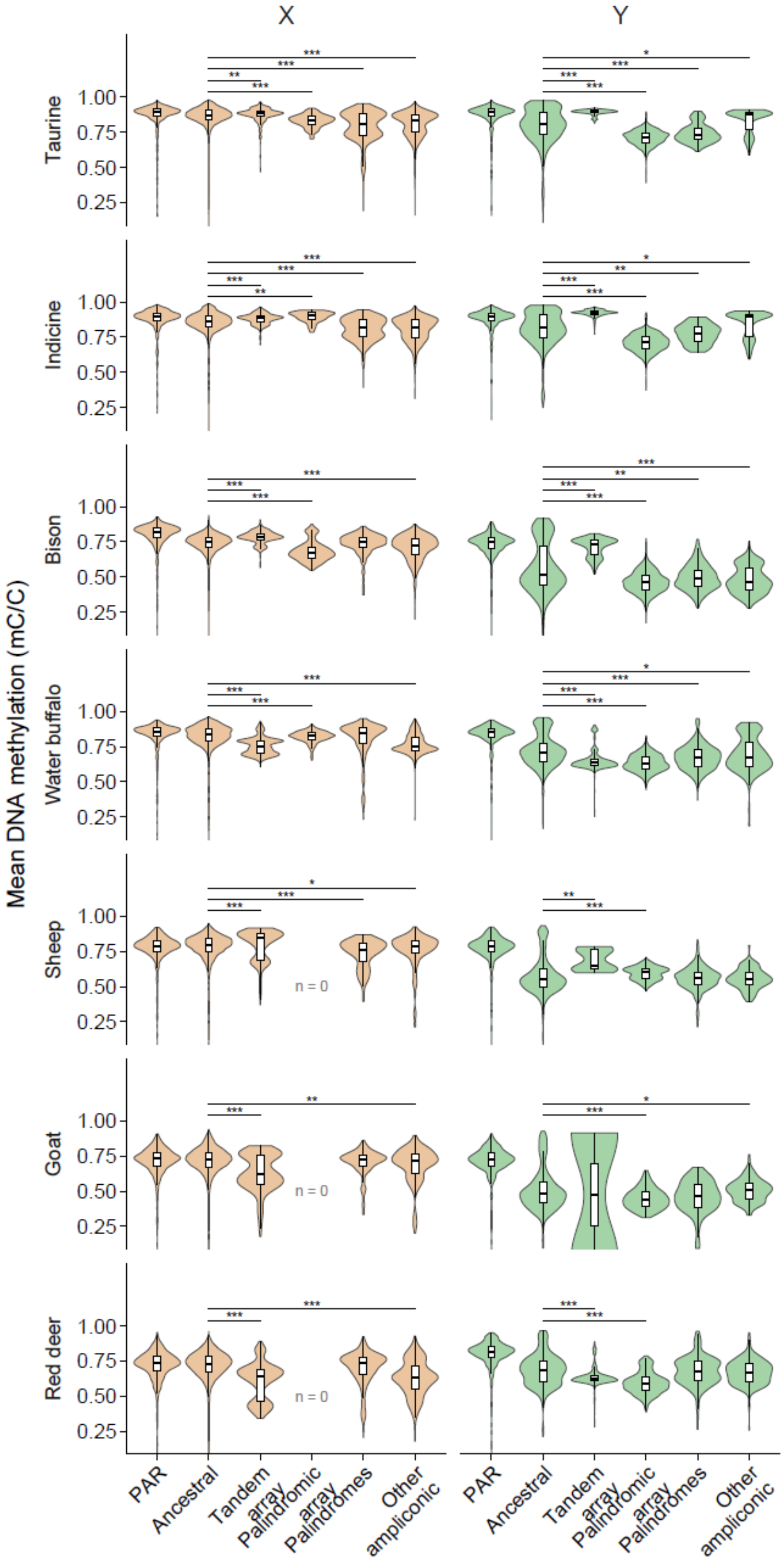

X
Y
Mean DNA methylation (mC/C)
Taurine
1.00
0.75
0.50
0.25
*** *** ** ***
* *** *** ***
Indicine
1.00
0.75
0.50
0.25
*** *** *** **
* ** *** ***
Bison
1.00
0.75
0.50
0.25
*** *** ***
*** ** *** ***
Water buffalo
1.00
0.75
0.50
0.25
*** *** ***
* *** *** ***
Sheep
1.00
0.75
0.50
0.25
* *** ***
n = 0
** ***
Goat
1.00
0.75
0.50
0.25
** ***
n = 0
* ***
Red deer
1.00
0.75
0.50
0.25
*** ***
n = 0
*** ***
PAR
Ancestral
Tandem array
Palindromic array
Palindromes
Other ampliconic
PAR
Ancestral
Tandem array
Palindromic array
Palindromes
Other ampliconic

**Fig. S29. Mean DNA methylation profiles across genes in testis and somatic tissues**
Mean DNA methylation across protein-coding genes in each sequence class. Gene bodies were scaled to a common length with 3-kb upstream and downstream flanks. Dashed lines indicate transcription start sites (TSS) and transcription end sites (TES). **a**, Three taurine cattle testis samples. Each line shows the mean methylation level across genes for one sample. **b**, Somatic tissues of seven ruminant species. Gene bodies were scaled to 10 kb. Colors indicate species. Curves show seven-bin running means. Tissues were blood for taurine cattle, indicine cattle, and water buffalo, lung for sheep, and lung/liver/muscle for goat. For bison, tissues were lung for X and lung/spleen/liver/muscle for Y. For red deer, tissues were lung/liver/spleen for X and blood for Y.

**a**

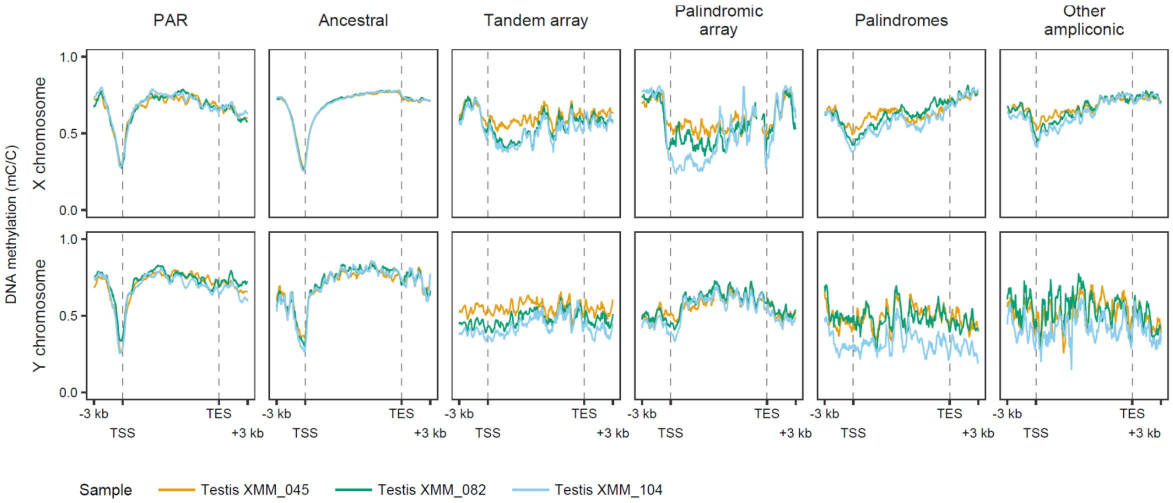


**b**

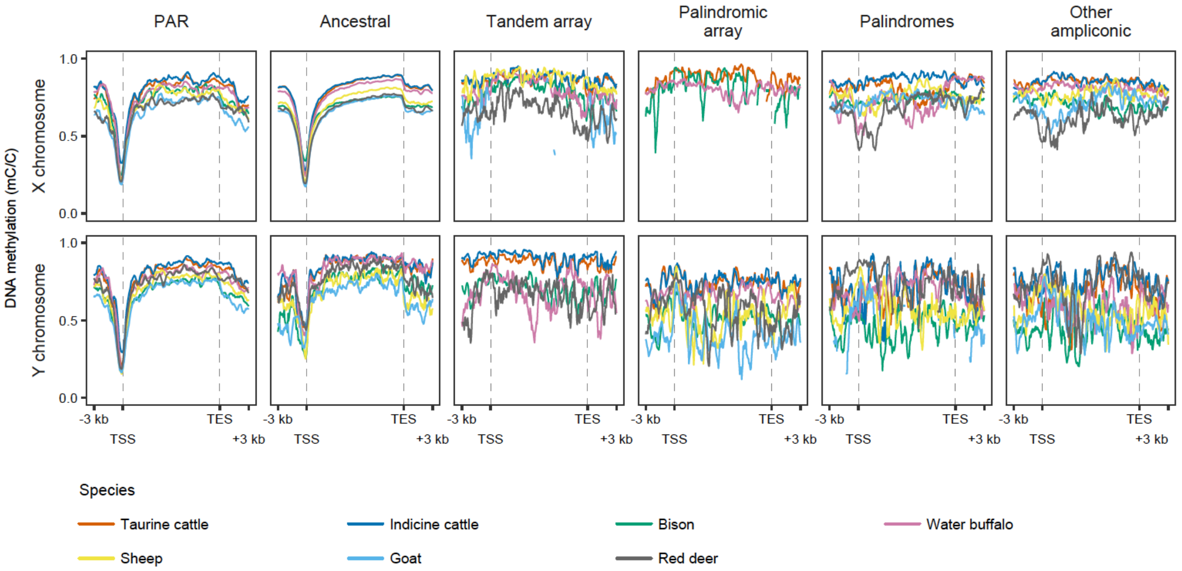

**Fig. S30. Histone methylation at gene promoters across sex-chromosome sequence classes.**
Normalized histone-mark enrichment at promoters (500 bp upstream and downstream of the transcription start site) across six sequence classes on the X (**a**) and Y (**b**) chromosomes of taurine cattle. Somatic data are from fibroblasts; testis data are from pachytene spermatocytes and round spermatids. Violins show distributions; boxplots indicate medians and interquartile ranges, with whiskers extending to the most extreme values within 1.5 times the interquartile range. Horizontal lines indicate significant pairwise comparisons within each chromosome and histone dataset. *P* values are from two-sided Wilcoxon tests with Benjamini–Hochberg correction across 150 comparisons (15 class pairs × five histone datasets × two chromosomes). Asterisks indicate adjusted $P < 0.05$ (*), $P < 0.001$ (*), and $P < 0.000001$ (*).

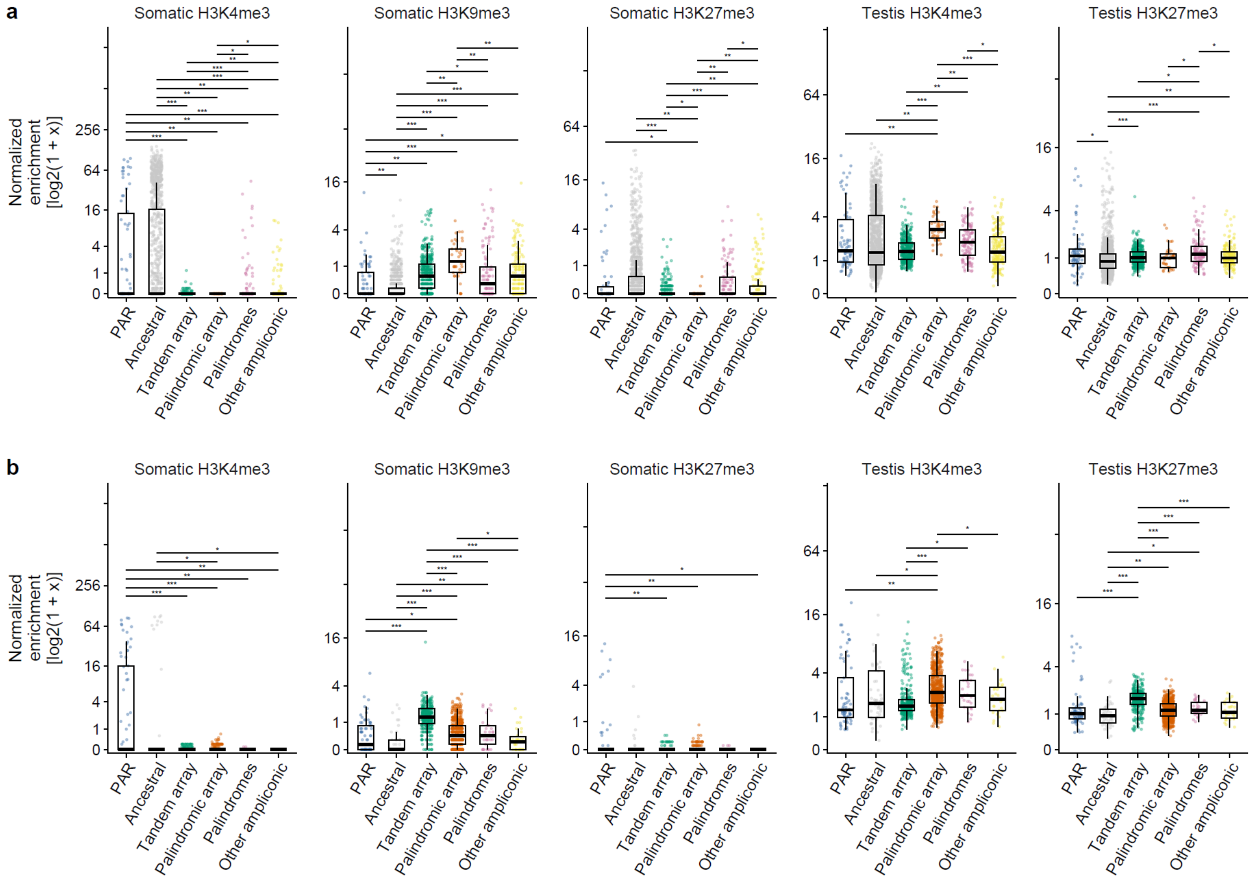

**Fig. S31. Structural differences between palindrome arms carrying distinct *TSPY1* anchor lineages in cattle and bison**

**a-c**, Minimap2 self-alignment dot plots of four adjacent palindrome arms on the Y chromosomes of taurine cattle (**a**), indicine cattle (**b**), and bison (**c**). Arrows indicate arm orientation and anchor lineage (**Fig. 3**). Dashed lines mark arm boundaries. Alignment colors indicate nucleotide identity. Burgundy and green bars mark *TSPY* and *HSFY*, respectively. Filled bars denote protein-coding genes and open bars denote pseudogenes (see **Note S8** for evidence of splicing in a B2 pseudogene) . B1, B2, C1, and C2 denote *TSPY* clades (**Fig. S21**). Shaded regions indicate the TA1-enriched (29.3 kb) and TA2-enriched (54.8 kb) segments identified in taurine cattle and mapped to indicine cattle and bison, the TA2-associated core (6.0 kb), and the *TSPY1* anchors. Across the three species, the 6-kb core was detected adjacent to 258/270 (95.6%) TA2 anchors but only 4/181 (2.2%) TA1 anchors.

**a**

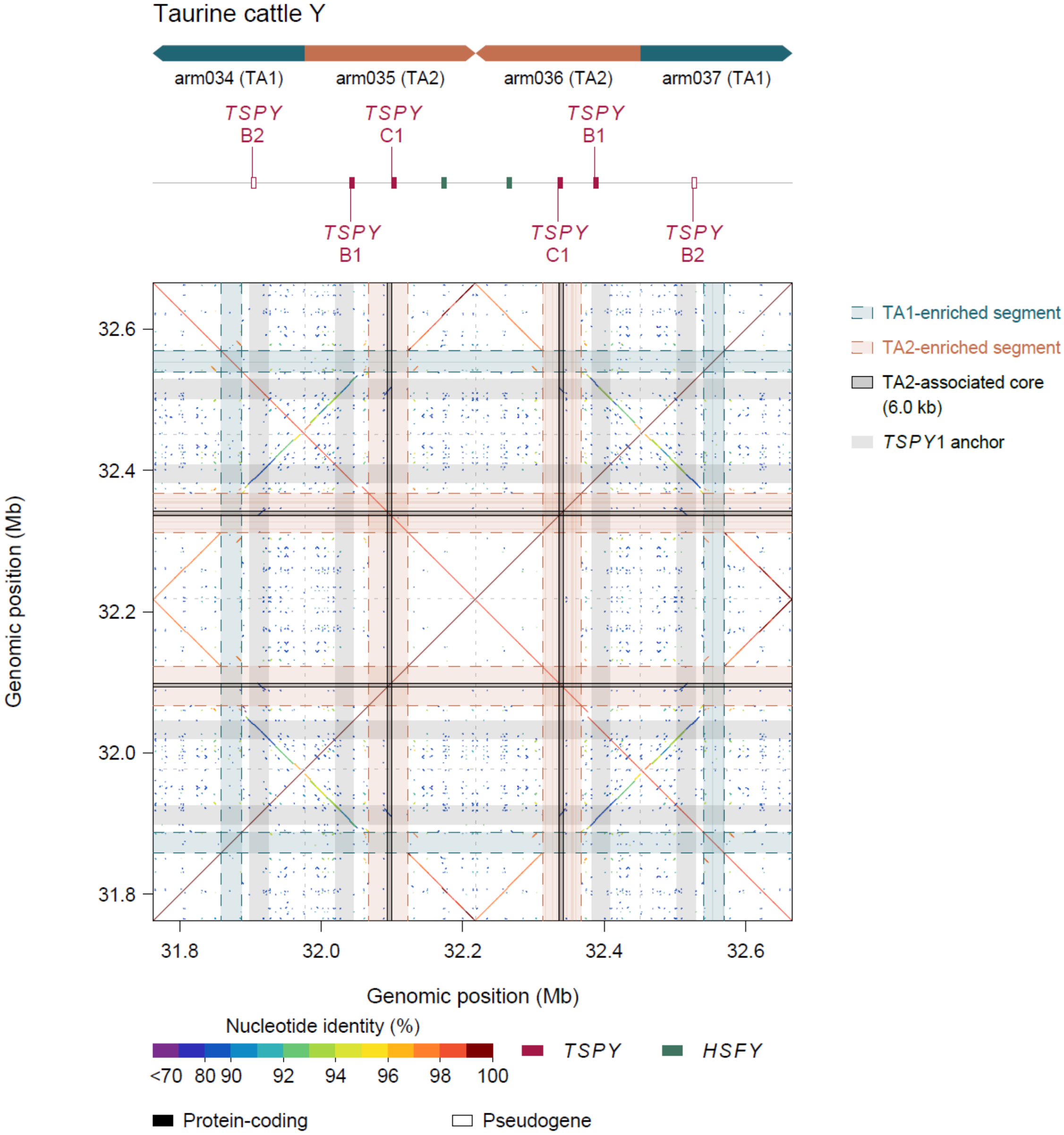

**b**

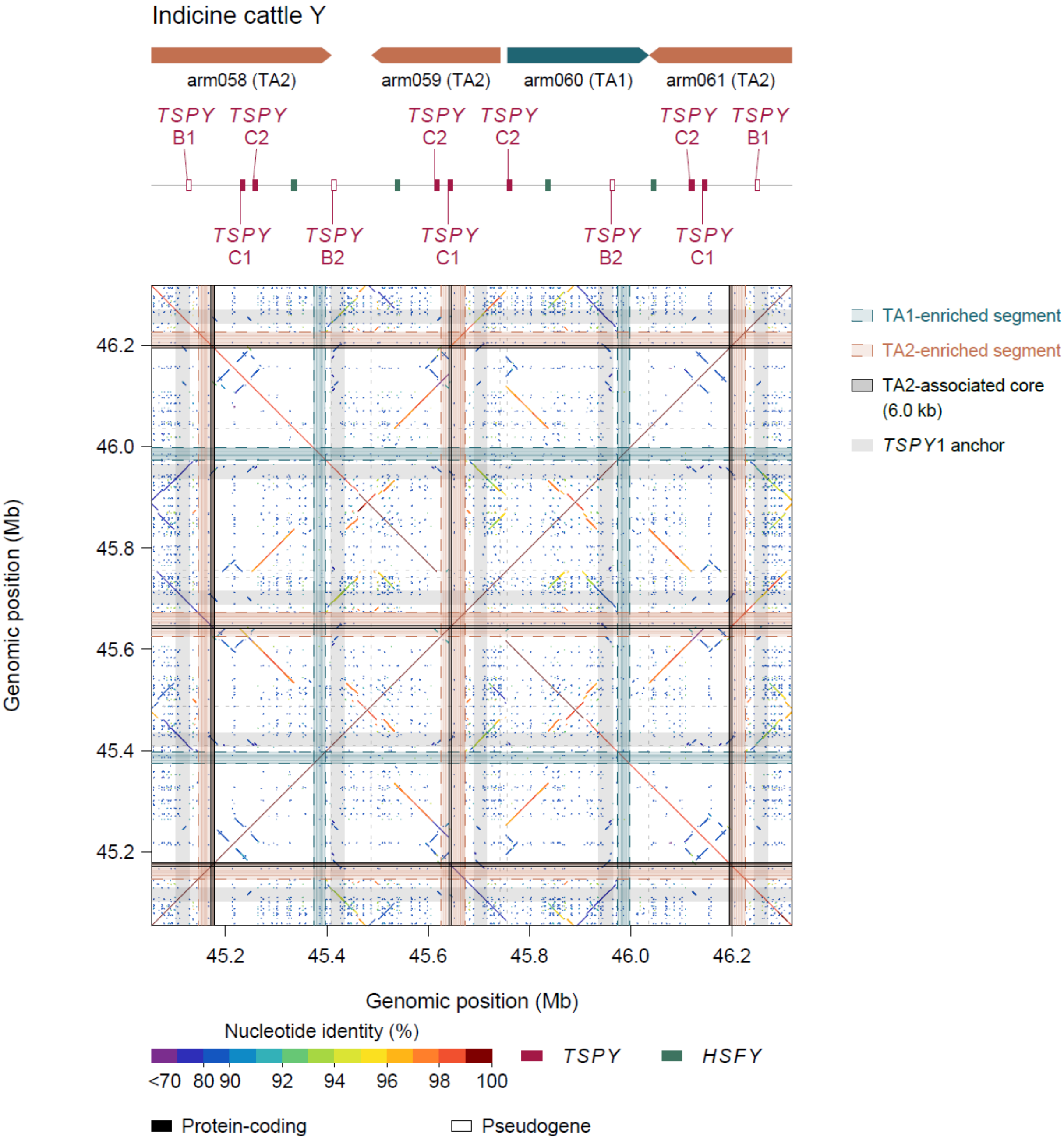

Indicine cattle Y
arm058 (TA2)
arm059 (TA2)
arm060 (TA1)
arm061 (TA2)
*TSPY* B1
*TSPY* C2
*TSPY* C2
*TSPY* C2
*TSPY* C2
*TSPY* B1
*TSPY* C1
*TSPY* B2
*TSPY* C1
*TSPY* B2
*TSPY* C1
Genomic position (Mb)
46.2
46.0
45.8
45.6
45.4
45.2
45.2
45.4
45.6
45.8
46.0
46.2
Genomic position (Mb)
TA1-enriched segment
TA2-enriched segment
TA2-associated core (6.0 kb)
*TSPY1* anchor
Nucleotide identity (%)
<70 80 90 92 94 96 98 100
*TSPY*
*HSFY*
Protein-coding
Pseudogene

**c**

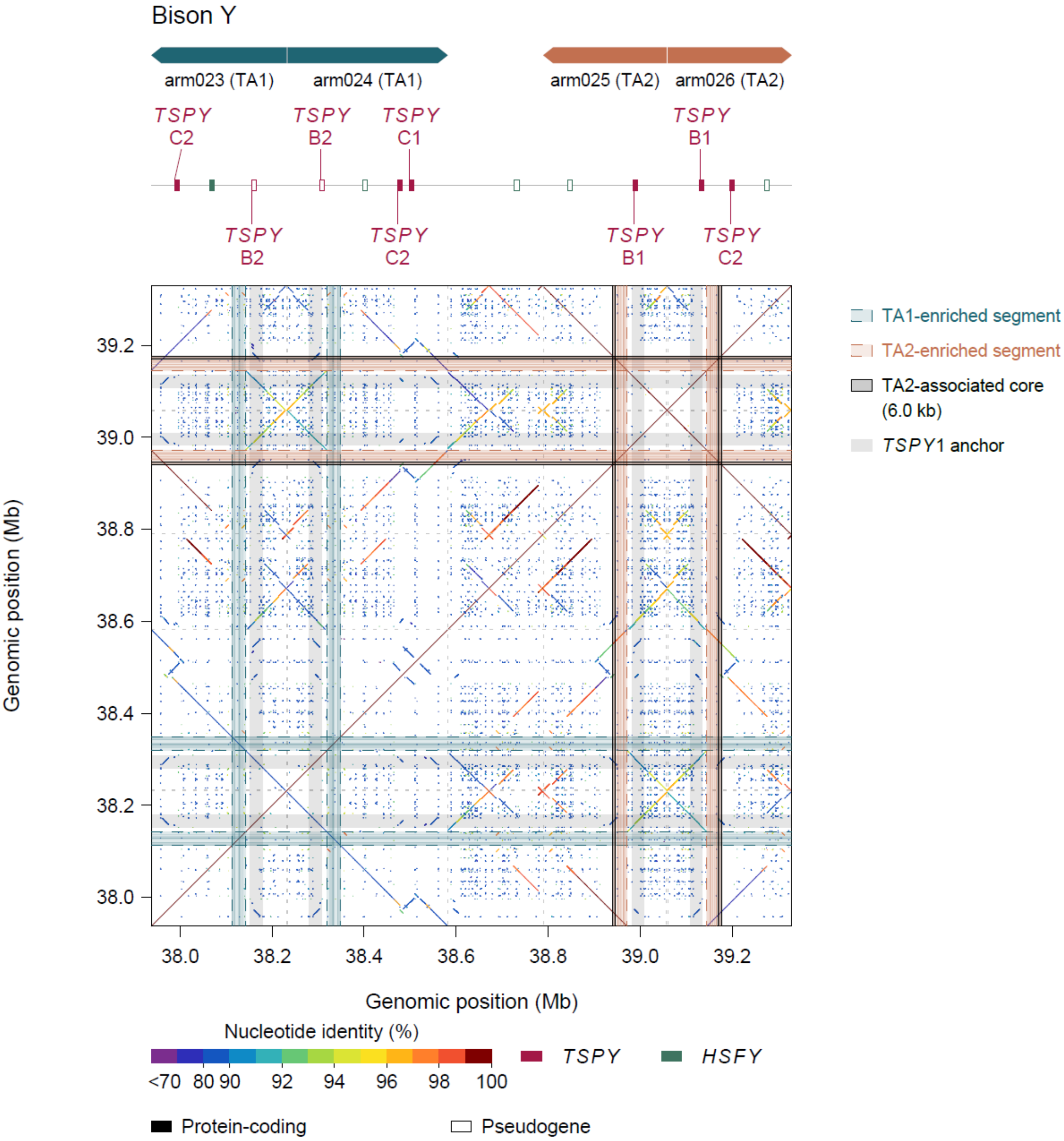

Bison Y
arm023 (TA1)
arm024 (TA1)
arm025 (TA2)
arm026 (TA2)
TSPY C2
TSPY B2
TSPY C1
TSPY B1
TSPY B2
TSPY C2
TSPY B1
TSPY C2
TA1-enriched segment
TA2-enriched segment
TA2-associated core (6.0 kb)
TSPY1 anchor
Genomic position (Mb)
39.2
39.0
38.8
38.6
38.4
38.2
38.0
38.0
38.2
38.4
38.6
38.8
39.0
39.2
Genomic position (Mb)
Nucleotide identity (%)
<70
80
90
92
94
96
98
100
TSPY
HSFY
Protein-coding
Pseudogene

### SUPPLEMENTARY NOTES

#### Note S1. Manual resolution of assembly issues on the water buffalo X chromosome

**Resolution of a gap in the PAR (left).** The PAR gap resulted from two potential paths through the assembly graph.

Path A: utig4-6938-, utig4-6937+, utig4-6940+, utig4-2703-, utig4-6315+, utig4-6937+, utig4-6940+, utig4-6939-, utig4-6937+, utig4-2702-, utig4-2699-

Path B: utig4-6938-, utig4-6937+, utig4-6940+, utig4-6939-, utig4-6937+, utig4-6940+, utig4-2703-, utig4-6315+, utig4-6937+, utig4-2702-, utig4-2699-

Path A traverses utig4-2703 first, whereas path B traverses utig4-6939 first. Because nodes utig4-6937 and utig4-6940 are short, we identified ONT reads spanning node combinations unique to each path.

- Path A: utig4-6938 to utig4-2703 (8 reads) and utig4-6939 to utig4-2702 (8 reads).
- Path B: utig4-6938 to utig4-6939 (28 reads) and utig4-2703 to utig4-2702 (15 reads).

We selected path B based on the greater alignment support (43 vs. 16 reads).

**Correction of a false duplication (right).** The duplication resulted from the assembler placing nodes utig1-7995 and utig1-7994 (99.96% identical) in series rather than in parallel, causing the path through nodes utig1-7994, utig1-7740, and utig1-4536 to be traversed three times rather than twice. Removal of node utig1-7995 (yellow) restored the correct path with two passes through the region, one shown in blue and the other in green. Nodes traversed twice are shown in red.

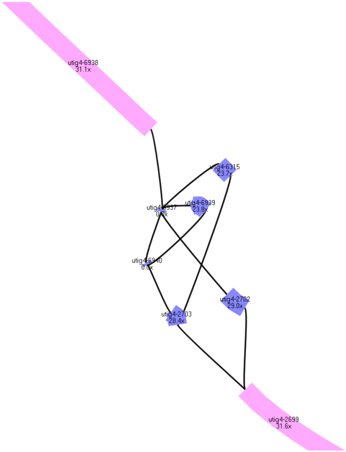


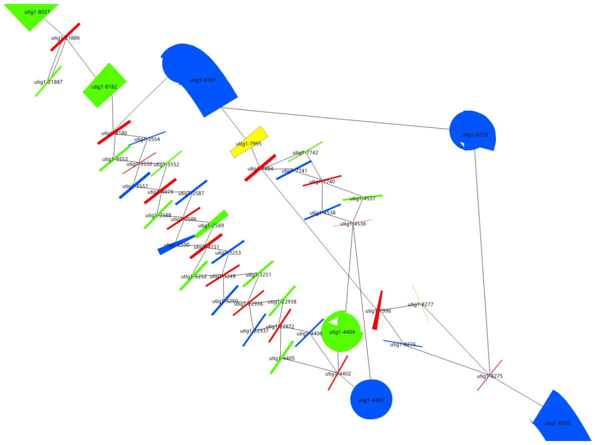

#### Note S2. Potential under-annotation of the *LOC132344368* lncRNA family in red deer

The red deer X chromosome contained only four annotated members of the LOC132344368 lncRNA family, compared with 49-89 in the other six species. We searched the complete red deer X chromosome using 202 distinct transcript sequences from this family across all seven species with BLASTn v2.14.1 (word size 7, E-value ≤ 0.001, DUST and soft masking enabled). High-scoring segment pairs (HSPs) with ≥50% identity were chained in query order, requiring ≥80% nonredundant query coverage. Genomic spans were limited to 1.5 times the longest annotated transcript span represented by each query, and overlapping qualifying chains were merged into candidate loci.

We recovered all four annotated loci and identified 831 additional unannotated candidate loci (median sequence identity 83.56%), all located within a 10.56-Mb interval on the red deer X chromosome (144.51-155.07 Mb), outside the PAR, which begins at 155.48 Mb. Assigning each candidate to the sequence class with the greatest overlap placed 793 (95.4%) in ampliconic regions, including 732 (88.1%) in 33 tandem arrays.

To assess whether the large candidate count depended on the number of query variants, we separately searched these 33 arrays and their 5-kb flanks using two taurine cattle transcripts (562 and 672 nt). We required ≥75% identity per HSP, ≥80% nonredundant query coverage, and collinear chains spanning ≤1,500 bp with inter-HSP gaps ≤500 bp. This search identified 737 candidate loci overlapping the arrays, 720 of which were supported by both queries.

These results suggest that members of the *LOC132344368* family may have been under-annotated in X-linked tandem arrays in red deer. Because sequence similarity alone does not establish transcription or function, we retained the original annotation-derived gene counts.

#### Note S3. PAR boundary genes

*GPR143* was the last gene within the PAR (just before the PAR boundary) on both chromosomes in the six species, whereas red deer carried *SHROOM2* at this position on the X. Immediately proximal to the PAR, the X chromosome harbored *SHROOM2*, while the Y chromosome harbored *EIF1AY* in Bovini and *LOC132344423* (*AMELY*-like) in sheep and goat. Red deer showed a distinct organization, with its PAR extending through *SHROOM2* and *DDX3Y* flanking the Y boundary. Notably, the red deer X had a much longer 2.7 Mb interval between *SHROOM2* and *LOC132344315*, the first non-PAR protein-coding gene, than the corresponding intervals on the red deer Y and on both sex chromosomes of the other species (19-83 kb; **Table S15**; **Data S4**).

#### Note S4. Synonymous-site saturation between *SOX3* and *SRY*

Despite restricting the alignment to the conserved HMG domain (88 codons), pairwise *dS* estimates between *SOX3* and *SRY* ranged from 3.96 to 6.02. The 95% profile-likelihood confidence intervals for *dS* were unbounded above in five of the seven species and extended beyond 20 in the remaining two. These results indicate synonymous-site saturation, consistent with the ancient divergence of these gametologs. We therefore considered the $dS$ estimates unreliable and excluded them from one-dimensional optimal $k$-means clustering for evolutionary strata inference (**Fig. S17**).

#### Note S5. Additional selection analyses of *PRSSLY* and *PRDM7/PRDM9*-like genes

We further investigated the initial signals of positive selection in *PRSSLY* and *PRDM7/PRDM9*-like genes using WALRUS in HyPhy 3 [6].

For *PRSSLY*, the water buffalo branch, which initially showed evidence of episodic positive selection in the aBSREL analysis (adjusted $P < 0.0001$), no longer showed a significant signal after realignment of sequences from all seven species (Holm-adjusted $P = 0.117$). This suggests that the initial signal may have resulted from misalignment of repetitive sequences.

For the *PRDM7/PRDM9*-like family, the initial analysis using one representative copy from each sublineage detected episodic positive selection on two terminal branches each in water buffalo and red deer and on two internal branches (aBSREL). None of the terminal branches remained significant when all 22 copies were included (all Holm-adjusted $P = 1.00$), suggesting that the initial signals were sensitive to paralog sampling in this family. The N-terminal region of the 18 intact copies showed no significant evidence of positive selection (BUSTED, $P = 0.235$). However, analysis of 203 intact zinc fingers suggested diversifying selection at DNA-contacting position +6 of the recognition helix (FEL, $P = 0.0269$, MEME, $P = 0.0397$), suggesting adaptive diversification of DNA-binding specificity.

#### Note S6. Promoter and gene-body DNA methylation in taurine cattle testis and blood.

To evaluate methylation patterns of taurine cattle sex-chromosome genes in more detail, we extended our analysis to gene bodies and included methylation levels in somatic tissue (blood, using ONT methylation calls from the Ayrshire individual sequenced here) for comparison (**Fig. S27**). Active genes typically show low promoter methylation but high gene-body methylation [7], a pattern we usually observed for X- and Y-linked genes expressed in testis (TPM≥1). For them, promoters were less methylated than gene bodies on the X and Y, with median differences of 0.274 and 0.114, respectively (both adjusted $P < 0.001$, two-sided paired Wilcoxon tests; **Fig. S27**). In blood, promoters of testis-expressed genes were less methylated than their gene bodies on the X (median difference of 0.178; adjusted $P < 0.001$, two-sided paired Wilcoxon test), whereas this difference was not significant on the Y (median difference of -0.030; adjusted $P = 0.072$, two-sided paired Wilcoxon test; **Fig. S27a**). This pattern is consistent with the expression of many X- and Y-linked genes in testis.

#### Note S7. Alignment of *HSFY* copies for phylogenetic analysis

The 367 Y-linked *HSFY* copies comprised 206 single-exon and 161 multi-exon copies. Pairwise p-distances were substantially higher in alignment columns 581-1,685 than in columns 1-580, suggesting potential misalignment of the 3′ ends (**panels a and b**). In the phylogeny inferred from the full CDS alignment, 134 of 149 single-exon bovine copies clustered on a long, poorly supported branch (bootstrap support of 48%; **panel c**). This clustering disappeared when we restricted the alignment to columns 1-580 (**Fig. S22e**), consistent with an alignment artifact.

**a. Pairwise p-distances across two alignment blocks.**

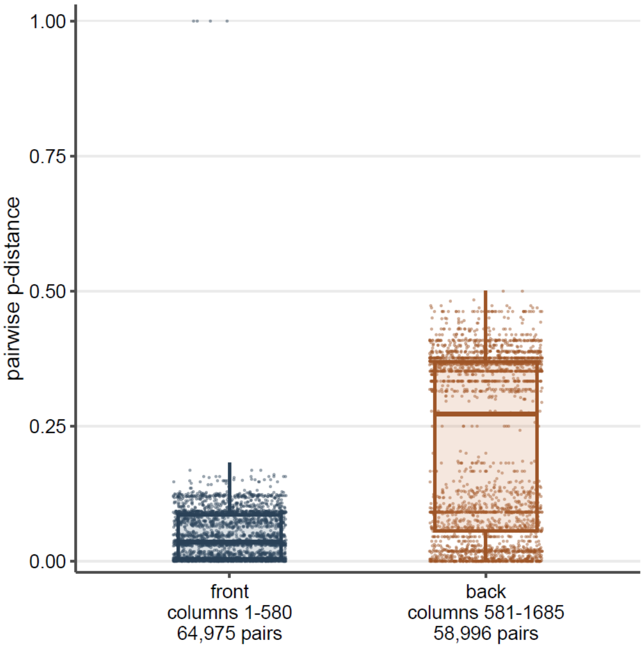


**b. Potential misalignment of the 3′ ends of *HSFY* copies.**

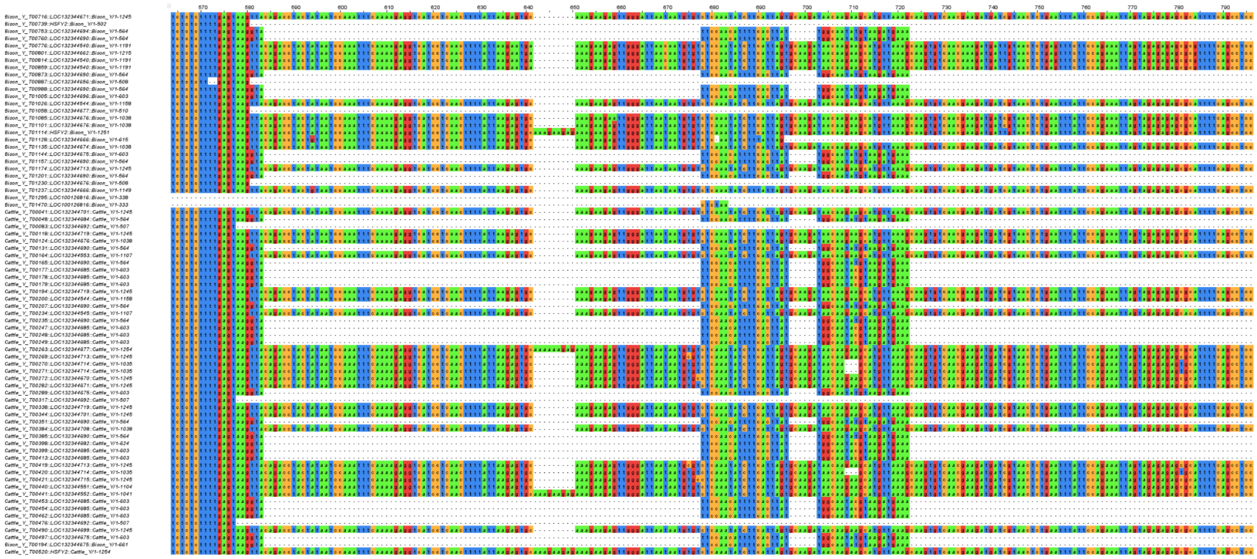

#### c. Maximum-likelihood phylogeny inferred from the full *HSFY* CDS alignment.

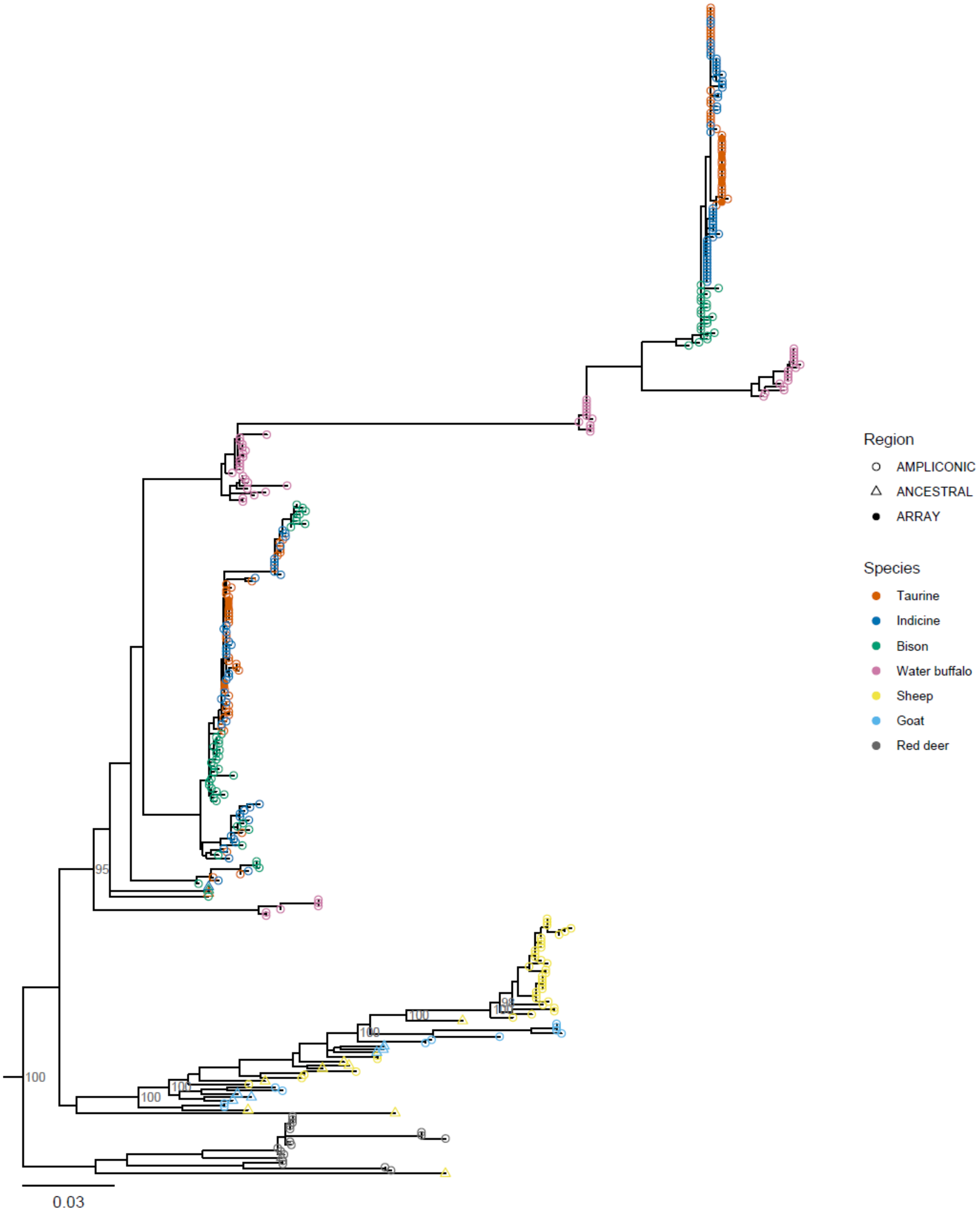

### Note S8. Splice junction in a pseudogenized *TSPY1* copy

We detected splice-junction-supporting RNA-seq reads at the distal region of a pseudogenized *TSPY1* copy (**Fig. S21**). These reads were enriched in mature relative to immature testis in one sublineage (**B2; Fig. S21**), whereas the corresponding intact *TSPY1* copy in the other sublineage (**B1**) showed no comparable splice junction.

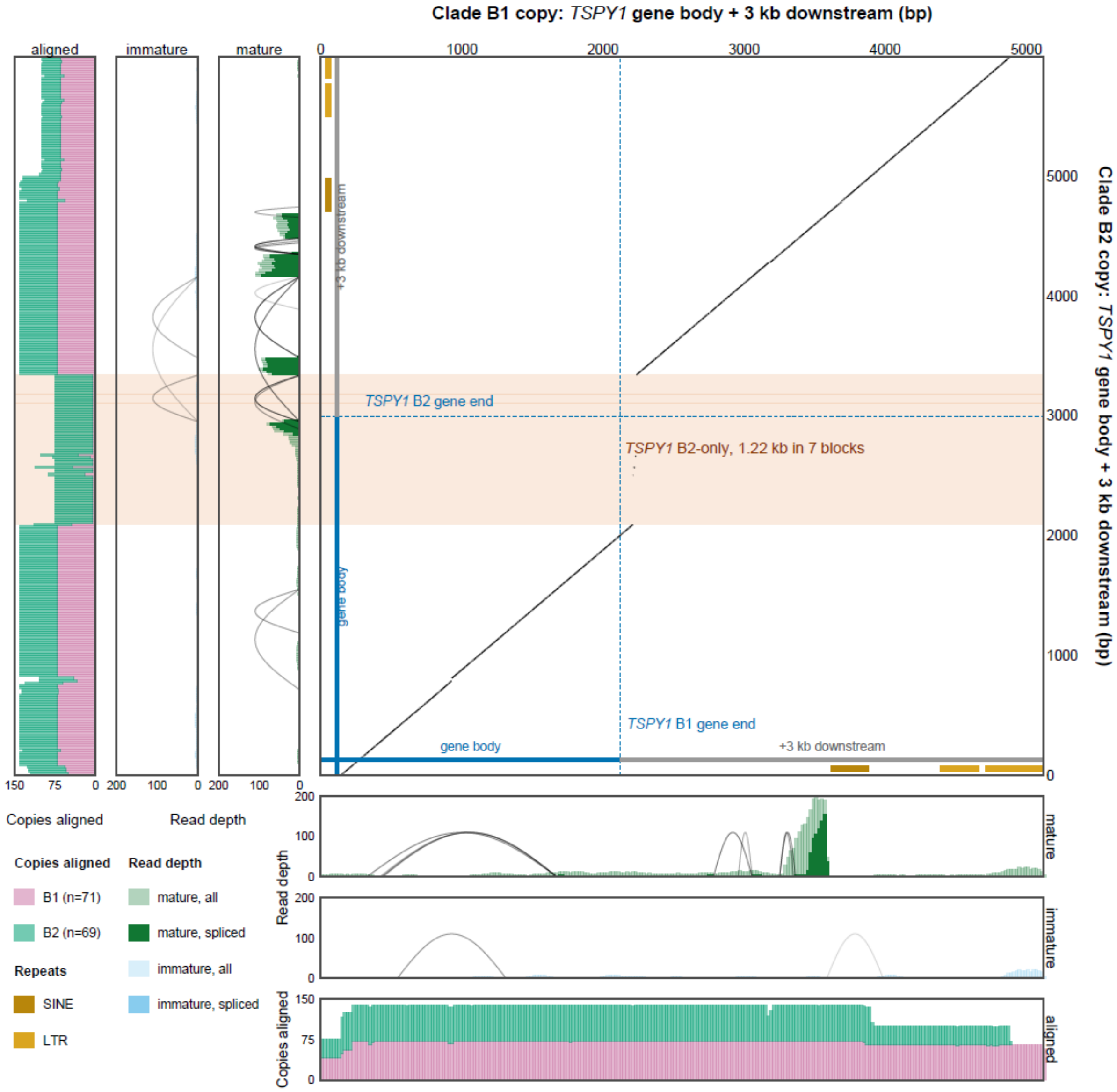

### REFERENCES


1. Minkin, I. & Medvedev, P. Scalable multiple whole-genome alignment and locally collinear block construction with SibeliaZ. *Nat. Commun.* **11**, 6327 (2020).
2. Kolmogorov, M. *et al.* Chromosome assembly of large and complex genomes using multiple references. *Genome Res.* **28**, 1720–1732 (2018).
3. Smit, A. F. A., Hubley, R. & Green, P. RepeatMasker Open-4.0. (2013).
4. Li, H. Minimap2: pairwise alignment for nucleotide sequences. *Bioinformatics* **34**, 3094–3100 (2018).
5. Katoh, K. & Standley, D. M. MAFFT multiple sequence alignment software version 7: improvements in performance and usability. *Mol. Biol. Evol.* **30**, 772–780 (2013).
6. Pond, S. L. K. *et al.* All together now: Joint Codon alignment, Ohmic networks, and error-controlled selection inference in HyPhy 3. *bioRxivorg* Preprint at https://doi.org/10.64898/2026.11.06.764988 (2026).
7. Ball, M. P. *et al.* Targeted and genome-scale strategies reveal gene-body methylation signatures in human cells. *Nat. Biotechnol.* **27**, 361–368 (2009).
